# The society flagship journal share as an indicator of national publication presence in clinical medicine, 1996–2025

**DOI:** 10.64898/2026.12.11.773386

**Authors:** Atsushi Yoshida, Kiyohiro Houkin

## Abstract

Citations reflect later attention, need years to accumulate, and differ in level between specialties. We evaluate a complementary indicator based on publication after specialist assessment. The Society Flagship Journal (SFJ) share is a country’s share of the original articles in a fixed set of specialty journals, most designated as official by core specialty societies, counted by first-author affiliation. We analyzed 560,159 articles from 69 journal lineages in 24 specialties (1996–2025), 555,030 assigned to a country. With all specialties combined, national ranks were similar between adjacent 5-year periods and under alternative journal sets and counting methods. Specialty-level estimates depended on the journal set and the definition of original articles. In 1996–2021, the 15 major countries’ shares of articles in the top tenth by Relative Citation Ratio ranged from 0.58 (Japan) to 1.20 (United States) times their SFJ shares. Between 1996–2000 and 2021–2025, Japan’s SFJ share fell from 7.4% to 3.1%, and China’s rose from 0.13% to 9.7%. The number of country-assigned articles, the share’s denominator, fell by 18% under the main definition and by 1% when records without abstracts were kept. The SFJ share describes each country’s position within these journals and should be read with article counts and citation-based indicators.

## 1. Introduction

National comparisons of research performance rely heavily on citation-based indicators. A widely used indicator is the number or share of top-10% cited articles, that is, the 10% most cited articles of the same field and publication year (Bornmann et al., 2013; Waltman, 2016). Citation-based indicators are also used in national policy, in university funding systems (Hicks, 2012), and in criteria for academic promotion (McKiernan et al., 2019; Rice et al., 2020). For example, the Seventh Science, Technology and Innovation Basic Plan of Japan aims to raise the country’s world rank in the adjusted number of top-10% cited articles from 13th to third by 2035 (Cabinet Office, Government of Japan, 2026).

However, a target to increase top-10% cited articles gives researchers and institutions little guidance on what they should do. Whether an article enters the top 10% depends on how often other researchers cite it in the years after publication, so authors cannot know the outcome when they plan or submit their work. In addition, indicators based on citations over a short period tend to undervalue highly novel research (J. Wang et al., 2017). The indicators used in evaluation can also change how researchers work (de Rijcke et al., 2016), including how life scientists plan projects and decide when they are complete (Müller & de Rijcke, 2017). One concern is that researchers may read such a target as an incentive to follow topics that already attract attention. Guidance on research assessment recommends using quantitative indicators to support expert judgment (Coalition for Advancing Research Assessment, 2022; Hicks et al., 2015; Wilsdon et al., 2015).

Citation-based comparisons also have three limitations of measurement that matter in clinical medicine. The first limitation is that the results depend on how fields are defined. Because citation levels differ widely between fields (Waltman, 2016), the top-10% indicator is computed within each field. The fields are often taken from classifications such as the Web of Science subject categories, which were designed for information retrieval (Leydesdorff & Bornmann, 2016) and do not always assign journals accurately (Q. Wang & Waltman, 2016). When the granularity of the classification changes, the set of top-10% articles changes (Zitt et al., 2005), and so do the results for individual institutions (Ruiz-Castillo & Waltman, 2015). Moreover, these classifications do not necessarily match the clinical specialties.

Differences between fields also matter for journal-level indicators. The Journal Impact Factor (JIF) is not normalized for field. Its level differs widely between fields (Althouse et al., 2009), and citation levels also differ between research areas within medicine (van Eck et al., 2013). Nevertheless, evaluators who are not specialists in a field may rely on secondary criteria such as journal prestige (Seglen, 1997), and the JIF appears in criteria for promotion and tenure (McKiernan et al., 2019). When journals are compared by JIF across specialties, the main journals of specialties with low citation levels can rank low regardless of their standing within the specialty.

The second limitation is that citations also depend on the type of research and the pattern of collaboration. Within medical fields, research areas focused on clinical intervention tend to have lower citation levels than areas focused on basic or diagnostic research (van Eck et al., 2013). In addition, internationally coauthored articles tend to receive more citations than purely domestic articles (Glänzel, 2001; J. S. Katz & Hicks, 1997; Narin et al., 1991). For most countries, these articles have higher citation impact when the corresponding author is from another country (Chinchilla-Rodríguez et al., 2019). Citation-based national indicators therefore also reflect each country’s mix of research types and pattern of collaboration.

The third limitation is that citation-based assessment takes time. In a 31-year follow-up, short-term and long-term citations corresponded less well for the articles that ultimately became highly cited (J. Wang, 2013), and some articles receive many citations after a long delay (Ke et al., 2015; J. Wang et al., 2017). For recent articles, short citation windows therefore give an incomplete picture of long-term citation impact.

Citation-based indicators assess research after publication. Peer review, by contrast, has become institutionalized as the means by which experts in a field judge the validity and importance of a manuscript before publication (Burnham, 1990; Csiszar, 2016). The specialty community is one of the main settings in which research quality is defined and recognized (Langfeldt et al., 2020; Polanyi, 1962). In clinical medicine, this community is organized into specialty societies, which designate official journals. The designation documents the link between a journal and its specialty. In the official journals, editors and reviewers from the same specialty generally assess manuscripts before publication, so the articles published there have generally passed this assessment. They can be counted at publication without citation data, and the count requires no normalization for differences in citation levels between specialties. This study takes the position that specialists are best placed to assess research in their field. We therefore select journals by society designation and not by citation data, and we use publication in these journals as a complementary basis for comparing countries.

Several indicators and studies already measure national publication presence by publication venue. The Nature Index counts articles in journals selected by expert panels (Nature, 2023; Nature Index, 2023; Nogrady, 2023).

However, its journals are not selected through the specialty societies, and its health sciences journals cover articles from 2022 onward. The Nordic publication-channel lists also assign journals to levels through expert panels (Pölönen et al., 2021; Sivertsen, 2018). Without selecting journals, one study followed the top publishing countries in PubMed from 1995 to 2015 (Fontelo & Liu, 2018). Other studies have reported national shares in the leading or society journals of urology, medical oncology, and diagnostic radiology (Lim et al., 2012; Rahman et al., 2003; Tas, 2008) and Japan’s share in leading general medical journals (Fukui et al., 2013). Another study compared ten countries across ten medical specialties, but for 2017–2019 and with journals taken from a journal ranking (Kim & Lee, 2022). To our knowledge, no study has used journals designated by the specialty societies to compare countries specialty by specialty over several decades. It is also unknown how far shares in such journals depend on the journal set and the counting rules.

To fill this gap, we define and evaluate the Society Flagship Journal (SFJ) share. For each clinical specialty, we take a fixed set of journals and call them flagship journals. Most of the flagship journals are designated as official by core specialty societies. We assign the original articles in these journals to countries by the first listed affiliation of the first author. The SFJ share of a country is its number of articles divided by the number assigned to any country. For individual manuscripts, however, editorial decisions and later citations can disagree. In a study of submissions to three leading medical journals, the 14 articles that were later most cited had all been rejected, 12 of them without external review (Siler et al., 2015). We therefore follow the declarations that reject journal-based metrics as proxies for the quality of individual articles or researchers (Coalition for Advancing Research Assessment, 2022; DORA, 2012). We use the SFJ share to describe countries and specialties. We do not use it to assess individual articles, researchers, or institutions, or to set policy targets (Section 2).

We ask four questions about the properties and interpretation of this indicator. First, how similar are national ranks between adjacent 5-year periods, and how far do ranks and shares depend on the definition of an original article, the journal set, and author position (RQ1)? Second, within the same journal set, how does a country’s SFJ share compare with its share of the articles in the top tenth by Relative Citation Ratio (RQ2)? Third, how did the shares and ranks of major countries change over 30 years, in each of the 24 specialties and in all combined (RQ3)? Fourth, how do changes in a country’s article count and in the total count of the journal set contribute to changes in its share (RQ4)?

## 2. Interpretation and scope of the indicator

The SFJ share describes a country’s position within a fixed set of journals. It counts articles in the flagship journals, which generally use peer review by specialists from the same specialty (Section 1). We therefore interpret publication in a flagship journal as an operational proxy for recognition within the specialty community. By recognition, we mean that the specialists and researchers of a specialty consider a study valid and important to their field. However, publication records an editor’s decision to accept the article. The bibliographic data do not reveal individual reviewers’ judgments or the wider community’s assessment. What the SFJ share measures directly is therefore publication, not recognition itself. The interpretation of publication as recognition is an untested assumption (Sections 5.6 and 5.7).

We selected the journal set, hereafter the basket, retrospectively in 2026 from journal lineages that existed in 1996 and applied the same set to all 30 years. What is fixed is the set of journal lineages, not the number of articles they publish. A change in the SFJ share therefore depends on two quantities, the number of articles from the country and the total number of country-assigned articles in the basket. A country’s share and its article count move in opposite directions when the total changes in the same direction as the count but by a larger proportion. In our data, the total fell overall, by an amount that depended on which records were counted as original articles (Section 4.1).

For the second question (RQ2), we compare the SFJ share with a share based on citations, to see where national positions agree and where they differ. So that differences in journal coverage, period, or country assignment do not affect the comparison, we compute both shares from the same country-assigned basket articles, published in 1996–2021 (Fig. 1A). The SFJ share counts all of these articles, and the other share counts top-RCR articles, those in the top tenth by Relative Citation Ratio (RCR) within each specialty and publication year. If a country’s share of top-RCR articles is smaller than its SFJ share, the proportion of its articles that are top-RCR articles is lower than that among all these articles. Because both shares are computed from the same articles, they correlate strongly through each country’s number of articles, so we compare their correlation and ratio with the values expected from that number (Section 3.7).

**Fig. 1.**
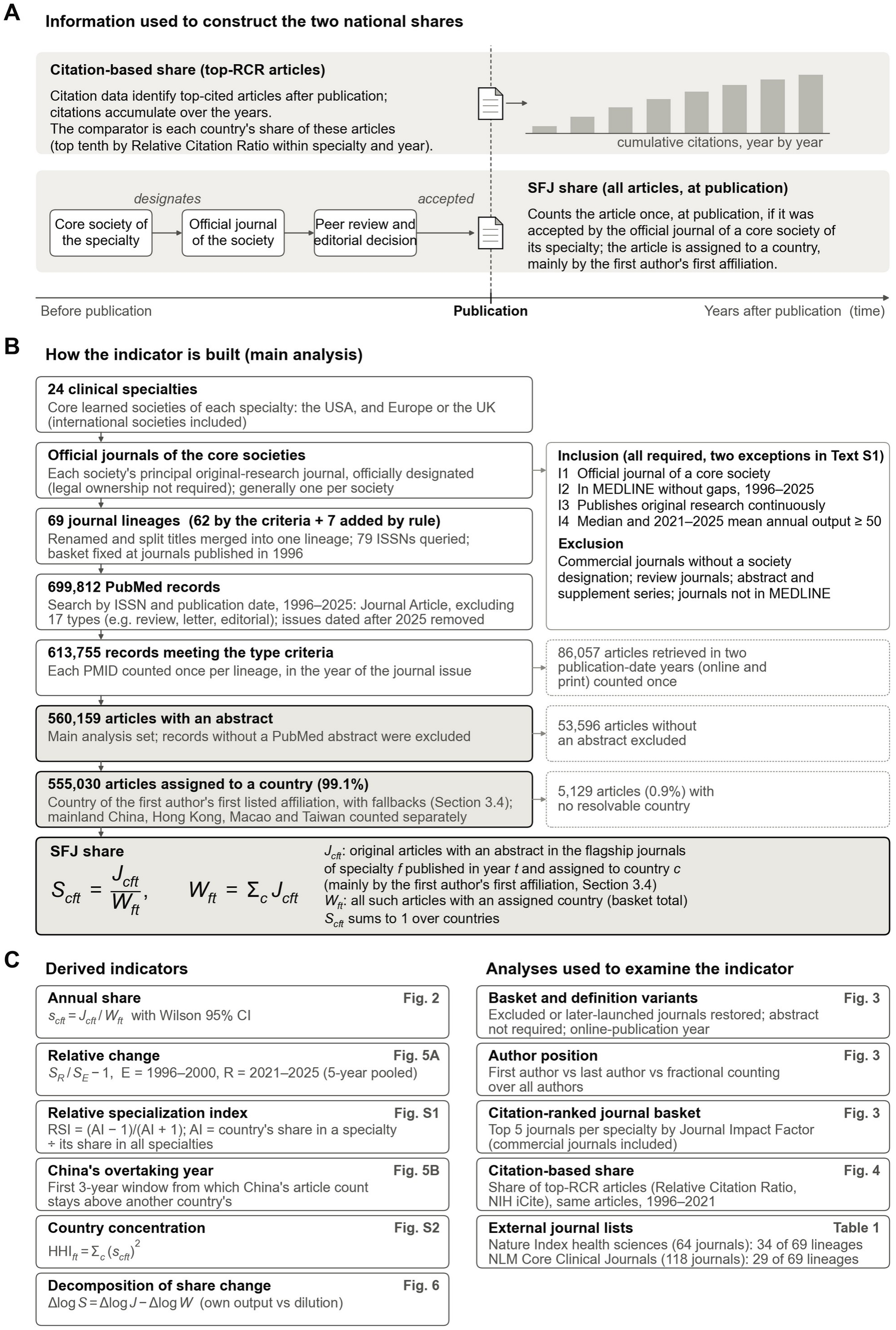
What the SFJ share counts, how it is built, and how it is examined. (A) Information used to construct the two national shares compared in this study. Both shares aggregate original articles from the same selected journals and publication years. The Society Flagship Journal (SFJ) share counts every eligible country-assigned article once, at publication in a basket journal, and needs no citation window. With one exception, Brain (Section 3.2, Supplementary Text S1), a basket journal is one that a core learned society of the specialty designates as its official journal. The citation-based share additionally selects articles by citation standing after publication. These top-RCR articles are in the top tenth by Relative Citation Ratio within the basket, by specialty and publication year. (B) Construction of the main analysis. For each of 24 clinical specialties, the candidates were the official journals of the core societies in the United States and in Europe or the United Kingdom (and international societies). Journals were selected by the inclusion and exclusion criteria shown in the panel (Supplementary Text S1). Renamed journals and specified split-off journals were consolidated into 69 lineages (7 of them added by rule), and the basket was fixed retrospectively at the lineages that existed in 1996. PubMed was searched by ISSN and publication date for 1996–2025 for records with the publication type Journal Article, excluding 17 publication types. After records in a journal issue dated after 2025 were removed, 699,812 records remained. This number counts an article twice when it was retrieved in two years. Counting each article once, in the year of the journal issue, left 613,755 records. Records without an abstract were excluded (560,159 remained). Of these, 555,030 (99.1%) were assigned to a country by the procedure of Section 3.4 (the first author’s first affiliation, with fallbacks). The SFJ share S of country c in specialty f and year t is the number of these articles from the country, J, divided by the number assigned to a country, W (the basket total). (C) Derived indicators and the figures that show them (left), and the analyses used to examine the indicator (right). Relative change compares the pooled shares of 2021–2025 and 1996–2000. AI denotes the activity index, RSI the relative specialization index, and HHI the Herfindahl-Hirschman index. In the panel, own output means the country’s own article count, and dilution means the part of the change in share that comes from the change in the basket total (Fig. 6). The external reference lists are the Nature Index health sciences journals (2023) and the NLM Core Clinical Journals (final version of 2020). They include 34 and 29 of the 69 lineages of the main basket.

This share of top-RCR articles differs from the indicator in the Japanese plan cited in Section 1. The plan’s indicator is an adjusted count of top-10% cited articles and reviews in a citation database, with coauthored papers divided among countries by fractional counting (Cabinet Office, Government of Japan, 2026). We report each country’s share of the top-RCR articles in the basket, not a count, and assign each article to the country of its first author. Our results therefore do not reproduce the values of the plan’s indicator.

Three limits apply to the interpretation and use of the SFJ share. First, it does not measure the quality of individual articles, researchers, or institutions. Publication in a flagship journal shows that an article passed assessment before publication, but not its quality relative to other articles. Second, it does not capture research published outside the basket. The basket is built mainly from journals of US and European or UK societies and is limited to journal lineages that existed in 1996. Research in the journals of other national societies, in national-language journals, or in independent journals launched after 1996 is therefore not counted. A low or falling SFJ share does not by itself mean that a country produces little clinical research or less of it than before (Section 5.6). Third, when an indicator becomes a target, behavior aimed at raising its value can make it less informative about what it was intended to measure (Campbell, 1979; Goodhart, 1984; Rodamar, 2018; Strathern, 1997). For example, publishing a larger proportion of the same work in flagship journals can raise a country’s SFJ share (Section 5.5).

## 3. Data and methods

### 3.1 Overview

We constructed national publication shares from original articles in PubMed published during 1996–2025 in the basket journals of 24 clinical specialties (Fig. 1B). Sections 3.2 to 3.4 describe the data, Sections 3.5 to 3.7 describe the analyses for the four questions, and Fig. 1C shows which figure presents each analysis. The plan for the inferential statistics and for the derived analyses, such as the decomposition of share changes, was fixed in a written document (Supplementary Text S3). It was fixed after descriptive results had been inspected and before the other planned analyses were computed. The inspected results included the list of the 15 major countries, Japan’s shares by specialty, and the years in which China overtook other countries. Analyses that were not in the plan are labeled post hoc.

### 3.2 Selection of the journal basket

The basket journals (Table 1) were selected by a documented procedure (Supplementary Text S1, Table S2). The 24 clinical specialties (Table 2) comprise 10 medical, 6 surgical, and 8 imaging and other specialties. The list follows the clinical departments of Japanese medical schools because the analysis began as a study for a Japanese university (Section 5.6).

**Table 1.** Society flagship journals by clinical specialty and the societies that designate them as official journals.

| **Specialty** | **Journal** | **Society** | **Region** | **Articles** | **NI** | **CCJ** | **Note** |
|---|---|---|---|---|---|---|---|
| Allergy, immunol-ogy & rheumatology | Journal of Allergy and Clinical Im-munology | American Academy of Allergy, Asthma & Immunology | USA | 7,278 | Y | Y |  |
|  | Allergy | European Academy of Allergy and Clini-cal Immunology | Europe | 4,342 |  |  |  |
|  | Arthritis & Rheumatology (formerly Arthritis & Rheumatism, to 2013; incl. Arthritis Care & Research, family aggregation) | American College of Rheumatology | USA | 12,639 | Y | Y |  |
|  | Annals of the Rheumatic Diseases § | European Alliance of Associations for Rheumatology (EULAR) | Europe | 6,007 | Y |  |  |
| Anesthesiology | Anesthesiology | American Society of Anesthesiologists | USA | 6,257 | Y | Y |  |
|  | British Journal of Anaesthesia | Royal College of Anaesthetists, College of Anaesthesiologists of Ireland, Hong Kong College of Anaesthesiologists (affiliated) | UK | 5,363 |  |  | a |
| Cardiology | Circulation | American Heart Association | USA | 14,922 | Y | Y |  |
|  | European Heart Journal | European Society of Cardiology | Europe | 5,951 | Y |  |  |
|  | Journal of the American College of Cardiology | American College of Cardiology | USA | 10,260 | Y | Y |  |
| Dermatology | Journal of the American Academy of Dermatology | American Academy of Dermatology | USA | 4,498 | Y |  |  |
|  | Journal of Investigative Dermatology | Society for Investigative Dermatology | USA | 7,401 |  |  |  |
|  | British Journal of Dermatology | British Association of Dermatologists | UK | 6,399 |  |  |  |
| Diabetes & en-docrinology | Diabetes Care | American Diabetes Association | USA | 9,642 | Y |  |  |
|  | Diabetologia | European Association for the Study of Diabetes | Europe | 6,535 |  |  |  |
|  | Journal of Clinical Endocrinology & Metabolism | Endocrine Society | USA (inter-national) | 18,867 | Y | Y |  |
|  | European Journal of Endocrinology (formerly Acta Endocrinologica, to 1993) § | European Society of Endocrinology | Europe | 4,944 |  |  |  |
| Diagnostic radiology | Radiology | Radiological Society of North America | North Amer-ica | 10,476 | Y | Y |  |
|  | European Radiology | European Society of Radiology | Europe | 11,338 |  |  |  |
|  | American Journal of Roentgenology | American Roentgen Ray Society | USA | 9,811 |  | Y |  |
| Emergency medicine | Annals of Emergency Medicine | American College of Emergency Physi-cians | USA | 3,020 | Y | Y |  |
|  | Emergency Medicine Journal (for-merly Journal of Accident & Emer-gency Medicine, to 2000) | Royal College of Emergency Medicine (formerly British Association for Acci-dent and Emergency Medicine) | UK | 3,242 |  |  |  |
| Gastroenterology & hepatology | Gastroenterology | American Gastroenterological Associa-tion | USA | 7,180 | Y | Y |  |
|  | Gut | British Society of Gastroenterology | UK | 5,473 | Y | Y |  |
|  | Hepatology | American Association for the Study of Liver Diseases | USA | 9,209 | Y |  |  |
|  | Journal of Hepatology | European Association for the Study of the Liver | Europe | 5,904 | Y |  |  |
|  | Gastrointestinal Endoscopy | American Society for Gastrointestinal Endoscopy | USA | 5,364 |  |  |  |
|  | Endoscopy | European Society of Gastrointestinal Endoscopy | Europe | 2,848 |  |  | b |
| General & gastroin-testinal surgery | Annals of Surgery | American Surgical Association, Euro-pean Surgical Association, and other surgical associations | USA | 7,632 | Y | Y | c |
|  | British Journal of Surgery | European Society for Surgical Research, with a special relationship to national surgical societies | UK (Europe) | 5,125 | Y | Y | d |
| Hematology | Blood | American Society of Hematology | USA | 25,387 | Y | Y |  |
|  | British Journal of Haematology § | British Society for Haematology | UK | 9,122 |  |  |  |
| Infectious diseases | Clinical Microbiology and Infection | European Society of Clinical Microbiol-ogy and Infectious Diseases | Europe | 4,653 |  |  |  |
|  | Clinical Infectious Diseases § | Infectious Diseases Society of America | USA | 12,976 | Y |  |  |
|  | Journal of Infectious Diseases § | Infectious Diseases Society of America | USA | 15,119 | Y | Y |  |
| Medical oncology | Journal of Clinical Oncology | American Society of Clinical Oncology | USA | 12,579 | Y |  |  |
|  | Annals of Oncology | European Society for Medical Oncology | Europe | 6,013 |  |  | e |
| Nephrology | Journal of the American Society of Nephrology | American Society of Nephrology | USA | 6,756 | Y |  |  |
|  | Kidney International | International Society of Nephrology | International | 8,336 | Y |  |  |
|  | Nephrology Dialysis Transplantation | European Renal Association (formerly ERA-EDTA) | Europe | 8,292 |  |  |  |
| Neurology | Brain | Guarantors of Brain | UK | 6,656 | Y | Y | f |
|  | Neurology | American Academy of Neurology | USA | 14,715 |  | Y |  |
|  | Annals of Neurology | American Neurological Association, Child Neurology Society | USA | 4,973 | Y |  |  |
| Neurosurgery | Journal of Neurosurgery (incl. split-off Journal of Neurosurgery: Spine 2004– and Pediatrics 2008–) | American Association of Neurological Surgeons | USA | 14,009 |  | Y |  |
|  | Neurosurgery (incl. Operative Neuro-surgery 2014–, family aggregation) | Congress of Neurological Surgeons | USA | 9,091 |  |  |  |
|  | Acta Neurochirurgica § | European Association of Neurosurgical Societies | Europe | 5,203 |  |  | g |
| Nuclear medicine | Journal of Nuclear Medicine | Society of Nuclear Medicine and Molec-ular Imaging | USA | 7,527 |  |  |  |
|  | European Journal of Nuclear Medicine and Molecular Imaging (formerly European Journal of Nu-clear Medicine, to 2001) | European Association of Nuclear Medicine | Europe | 6,059 |  |  |  |
| Obstetrics & gyne-cology | American Journal of Obstetrics & Gynecology | American Gynecological and Obstetrical Society, Society for Maternal-Fetal Medicine, and other societies | USA | 11,354 | Y | Y | h |
|  | BJOG: An International Journal of Obstetrics and Gynaecology (for-merly British Journal of Obstetrics and Gynaecology, to 1999) | Royal College of Obstetricians and Gy-naecologists | UK | 5,032 |  | Y |  |
|  | Obstetrics & Gynecology | American College of Obstetricians and Gynecologists | USA | 7,982 |  | Y |  |
| Ophthalmology | Ophthalmology | American Academy of Ophthalmology | USA | 6,877 | Y |  |  |
|  | Eye § | Royal College of Ophthalmologists | UK | 5,135 |  |  |  |
| Orthopaedics | Journal of Bone and Joint Surgery, American Volume | American Orthopaedic Association | USA | 7,067 | Y | Y | i |
|  | The Bone & Joint Journal (formerly Journal of Bone and Joint Surgery, British Volume, to 2012) | British Orthopaedic Association and other orthopaedic associations | UK | 6,206 |  | Y | j |
|  | Journal of Orthopaedic Research | Orthopaedic Research Society | USA (inter-national) | 6,473 |  |  |  |
|  | American Journal of Sports Medicine | American Orthopaedic Society for Sports Medicine | USA | 7,328 |  |  |  |
| Pediatrics | Pediatrics | American Academy of Pediatrics | USA | 13,397 | Y | Y |  |
|  | Archives of Disease in Childhood | Royal College of Paediatrics and Child Health | UK | 4,147 |  | Y |  |
| Psychiatry | American Journal of Psychiatry | American Psychiatric Association | USA | 4,162 |  | Y |  |
|  | British Journal of Psychiatry | Royal College of Psychiatrists | UK | 3,300 |  |  |  |
|  | Biological Psychiatry | Society of Biological Psychiatry | USA | 6,093 |  |  |  |
| Radiation oncology | International Journal of Radiation Oncology, Biology, Physics | American Society for Radiation Oncol-ogy | USA | 13,654 |  |  |  |
|  | Radiotherapy and Oncology | European Society for Radiotherapy and Oncology | Europe | 6,974 |  |  |  |
| Respiratory medicine | American Journal of Respiratory and Critical Care Medicine | American Thoracic Society | USA | 8,864 | Y | Y |  |
|  | European Respiratory Journal | European Respiratory Society | Europe | 7,228 |  |  |  |
|  | Chest | American College of Chest Physicians | USA | 9,345 | Y | Y |  |
|  | Thorax | British Thoracic Society | UK | 3,739 | Y |  |  |
| Urology | European Urology | European Association of Urology | Europe | 4,604 | Y |  |  |
|  | Journal of Urology | American Urological Association | USA | 15,805 |  | Y |  |

*a* Owner not confirmed. *b* Owner not confirmed (published by Thieme). *c* Owner not confirmed (published by Wolters Kluwer). *d* Owned by BJS Foundation Ltd (charity). *e* Also official journal of the Japanese Society of Medical Oncology (from 2007). *f* Run by a UK charity of neurologists and included as an exception to designation by a membership society (Text S1). *g* Official organ, owner not confirmed (published by Springer). *h* Owner not confirmed (published by Elsevier). *i* Owned by The Journal of Bone and Joint Surgery, Inc. (independent non-profit). *j* Owned by the British Editorial Society of Bone & Joint Surgery (charity).
*Notes.* Journals are listed by lineage. A renamed journal and its predecessor, and split-off or family titles, are counted as one lineage. Society gives the core learned society (or societies) that designates the journal as its official journal, according to the NLM Catalog (National Library of Medicine, 2026a), with the journal or society website also checked for 12 journals (Supplementary Text S1). Inclusion depended on this designation and not on legal ownership, with the exception of Brain (Note column). The Note column also flags lineages owned by a body other than a society or whose owner could not be confirmed. Region gives the base of the designating society. Articles gives the original articles with an abstract, 1996–2025, in the main analysis (see Table 2 for totals by specialty). NI marks lineages on the Nature Index health sciences journal list (2023). CCJ marks lineages on the NLM Core Clinical Journals list (final version, 2020). A lineage is marked if any of its titles is on a list. § Added under the protocol rule that supplies a missing US or European society journal (Section 3.2). A pre-specified sensitivity scenario excludes these lineages (Table S10). Journals used only in sensitivity analyses are listed in Table S1. Bibliographic details for every ISSN (NLM ID, MEDLINE coverage, title history, publisher and basket assignment) are given in Table S2.

**Table 2.** Journal lineages and original articles by clinical specialty, 1996–2025.

| **Specialty** | **Journal lineages** | **Original arti-cles** | **Assigned to a coun-try, n (%)** | **Articles 1996–2000** | **Articles 2021–2025** | **Change (%)** |
|---|---|---|---|---|---|---|
| Allergy, immunology & rheumatology | 4 (1) | 30,266 | 30,110 (99.5) | 3,803 | 4,177 | +10 |
| Anesthesiology | 2 | 11,620 | 11,478 (98.8) | 2,686 | 1,109 | −59 |
| Cardiology | 3 | 31,133 | 30,918 (99.3) | 7,014 | 2,844 | −59 |
| Dermatology | 3 | 18,298 | 18,229 (99.6) | 3,128 | 2,202 | −30 |
| Diabetes & endocrinology | 4 (1) | 39,988 | 39,721 (99.3) | 6,171 | 5,524 | −10 |
| Diagnostic radiology | 3 | 31,625 | 31,608 (99.9) | 4,617 | 5,364 | +16 |
| Emergency medicine | 2 | 6,262 | 6,144 (98.1) | 896 | 858 | −4 |
| Gastroenterology & hepatology | 6 | 35,978 | 35,863 (99.7) | 7,008 | 4,325 | −38 |
| General & gastrointestinal surgery | 2 | 12,757 | 12,667 (99.3) | 2,052 | 2,481 | +21 |
| Hematology | 2 (1) | 34,509 | 34,329 (99.5) | 7,230 | 3,546 | −51 |
| Infectious diseases | 3 (2) | 32,748 | 32,342 (98.8) | 4,122 | 6,705 | +63 |
| Medical oncology | 2 | 18,592 | 18,489 (99.4) | 2,718 | 1,857 | −32 |
| Nephrology | 3 | 23,384 | 23,272 (99.5) | 4,370 | 2,219 | −49 |
| Neurology | 3 | 26,344 | 26,203 (99.5) | 4,102 | 4,573 | +11 |
| Neurosurgery | 3 (1) | 28,303 | 27,196 (96.1) | 2,760 | 6,493 | +135 |
| Nuclear medicine | 2 | 13,586 | 13,576 (99.9) | 2,256 | 2,728 | +21 |
| Obstetrics & gynecology | 3 | 24,368 | 23,826 (97.8) | 4,848 | 2,855 | −41 |
| Ophthalmology | 2 (1) | 12,012 | 11,926 (99.3) | 1,687 | 2,039 | +21 |
| Orthopaedics | 4 | 27,074 | 26,953 (99.6) | 2,688 | 4,924 | +83 |
| Pediatrics | 2 | 17,544 | 16,974 (96.8) | 2,398 | 2,186 | −9 |
| Psychiatry | 3 | 13,555 | 13,367 (98.6) | 3,073 | 1,213 | −61 |
| Radiation oncology | 2 | 20,628 | 20,620 (100.0) | 2,800 | 3,078 | +10 |
| Respiratory medicine | 4 | 29,176 | 28,866 (98.9) | 7,243 | 3,000 | −59 |
| Urology | 2 | 20,409 | 20,353 (99.7) | 4,304 | 1,193 | −72 |
| **Total** | **69 (7)** | **560,159** | **555,030 (99.1)** | **93,974** | **77,493** | **−18** |

*Notes.* Journal lineages gives the number of society flagship journal lineages in the main analysis, with the lineages added by rule (Section 3.2) in parentheses as part of the total. The journals and their societies are listed in Table 1. Original articles are PubMed records of original articles with an abstract, counted once by issue year. Assigned to a country gives the articles assigned by the first-author affiliation rule and the fallback procedures of Section 3.4. Articles 1996–2000 and 2021–2025 are the articles assigned to a country in each 5-year period, which are the denominators of the shares. Change is the relative change between the two periods.

For each of the 24 specialties, we identified the core societies in the United States and in Europe or the United Kingdom and included international societies where applicable. A core society has mainly specialists and researchers of the specialty, or of one of its major subfields, as members and represents its country or region as a whole (Supplementary Text S1). We chose the United States and Europe or the United Kingdom because they have large core societies whose official journals publish research from many countries. We used societies from two regions so that the basket would depend less on the societies of one country. The main journal of original research that each society designates as official was taken as the flagship journal of that society. Legal ownership of the journal by the society was not required.

Journals had to be indexed in MEDLINE without interruption since 1996 or earlier. They also had to publish at least 50 original articles per year, counted at selection without requiring an abstract, both as the median over the covered years and as the mean of 2021–2025. There were two exceptions to the rules above. Brain is the journal of a UK charity, the Guarantors of Brain, and is not designated by a membership society. It was included as an exception because specialists in neurology run it. Clinical Microbiology and Infection was an exception to continuous indexing, and PubMed records were used before its MEDLINE indexing began in 2000 (Supplementary Text S1). General medical journals were not included because they are not specialty journals. The specialty journals of the JAMA Network were also excluded as a group because their publisher, the American Medical Association, is a general medical association and not a specialty society. We did not check whether the individual JAMA Network journals are designated as official by specialty societies.

To maintain continuity over the study period, renamed journals and specified split-off journals were treated as one lineage with their predecessor or parent journal. The basket of the main analysis consists of the 69 lineages that existed in 1996. It was selected retrospectively from society designations confirmed in 2026 and applied to the 30 years. Seven of these lineages were added by a rule that supplies a US or a European society journal where a specialty lacked one (Table 1). New independent lineages launched after 1996 were added only in a sensitivity analysis, which covers three journals (Table S1).

### 3.3 Article retrieval and definition of original articles

Articles in the basket journals were retrieved with the PubMed E-utilities by the ISSNs of each lineage and by year (National Library of Medicine, 2026b). The records were retrieved from April to October 2026. On October 4, 2026, the number of records for each journal and year was checked against PubMed, and the journal-years with a different number were retrieved again. Articles were counted by publication year, defined as the year of the journal issue (issue year). Because the publication-date search of PubMed also matches the date of online publication, some articles were retrieved in two years. Each article was counted once, in its issue year, and records with an issue year of 2026 or later were removed (Table S24).

We defined original articles as records with the publication type Journal Article that carried none of 17 publication types, such as reviews, letters, editorials, and case reports, and that had an abstract (Supplementary Text S1). We required an abstract because Journal Article records without one include short research reports but also images and videos of cases, replies, and corrections, and publication types alone cannot separate these. The 560,159 records that met this definition form the main article set (Fig. 1B). Among records that met the publication-type criteria, the proportion with an abstract fell from 93.0% in 1996–2000 to 77.5% in 2021–2025, so the abstract requirement affects how the basket total changes over time. A definition that kept all records without an abstract was therefore a pre-specified sensitivity analysis. The abstract requirement was chosen after an audit of publication types had shown its effect on the shares of Japan (Supplementary Text S3). In a post hoc analysis, two large language models judged whether each record in a stratified random sample of 595 of these records was a report of original research (Table S21).

### 3.4 Country assignment

Articles were counted by the country of the first author. Counting all authors and fractional counting are common in national comparisons (Waltman & van Eck, 2015), but PubMed records from before 2014 usually contain the affiliation of the first author only (National Library of Medicine, 2013). The country of each article was the country of the first listed affiliation of the first author, assigned by rules applied to the affiliation string. When the first affiliation did not identify a country, fallback rules were applied in a fixed order. Later affiliations of the first author decided 0.9% of the articles and affiliations of other authors 1.1% (Supplementary Text S2). The country is that of the institution and not the nationality of the author or the place where the study was done. No individuals were identified from author names or external identifiers. Hong Kong, Macao, and Taiwan were counted separately from mainland China, as recorded in PubMed.

We evaluated the accuracy of the assignment in two stratified random samples of 1,000 records each (Supplementary Text S2). The reference was produced by two large language models from different providers (OpenAI and Anthropic). One of the authors (A.Y.) adjudicated the disagreements between the models, in the first sample after reviewing proposals prepared with Claude Code. Among records for which both the program and the reference identified a country, the design-weighted agreement was 99.3% (95% confidence interval 98.1 to 99.9%) in the first sample, after correction of an error found there. In a second, held-out sample (post hoc) it was 99.88% (99.77 to 99.97%). Errors shared by the two models would not be detected in this way. To check for such errors, A.Y. blindly reviewed 100 records on which the models agreed (post hoc) and found no country that contradicted the affiliation.

### 3.5 Definition of the indicator

Let W be the number of original articles in the basket journals of specialty f in year t that were assigned to a country, and J the number from country c. The share S of country c is J divided by W (Fig. 1B). The main results, which answer the third question (RQ3), are the shares pooled over the five years of 1996–2000 (early) and of 2021–2025 (recent) and their relative change. Pooled shares were computed as the ratio of the summed numerators to the summed denominators. The 95% confidence interval of the relative change was obtained by the Katz method for the ratio of the two shares (D. Katz et al., 1978). A change was classified as an increase or a decrease when the interval excluded zero and as no clear change when it included zero. These intervals express model-based uncertainty conditional on the basket and the country assignment, and are similar in purpose to the stability intervals used for complete bibliographic data (Waltman et al., 2012). For countries with many articles, even small changes give intervals that exclude zero, so we read the classification together with the size of the change.

The major countries were the 15 countries with the most country-assigned articles in the 24 specialties pooled over 1996–2025 (Table S4). Country-specialty pairs with fewer than 10 articles in either period were treated as sparse and were not interpreted. The annual trend from a negative binomial regression, the activity index, the relative specialization index, the Herfindahl-Hirschman index, and articles per million population (World Bank, 2026) are defined in Supplementary Text S3.

To answer the fourth question (RQ4), we separated the change in log share into the change in the country’s own article count and the change in the basket total. That is, Δlog S = Δlog J − Δlog W, where W includes the country’s own articles. This is an arithmetic identity and does not identify causes. For the other countries, we repeated the calculation after removing China’s articles from the basket total. Supplementary Text S3 defines the decomposition classes, the year in which China’s article count overtook that of another country (overtaking year), and the other derived measures.

### 3.6 Assessment of robustness

For the first question (RQ1), we recomputed the results under 13 pre-specified alternatives and counted where the classifications of the main analysis changed (Table S10). Nine data scenarios concern the journal set, article eligibility (including the definition of Section 3.3 that keeps all records without an abstract), publication year, and country assignment. Four definition variants change the recent window, the pooling of years or specialties, and the handling of unassigned articles. We also removed one lineage at a time (post hoc, Table S11). To assess stability over time, we pre-specified rank comparisons between adjacent 5-year periods (Table S9). Comparisons of all pairs of periods among the 15 major countries, and recent shares standardized to the specialty composition of 1996–2000, were added later (post hoc, Table S24).

The effect of author position was examined in a common set of 160,792 articles from 2015–2025, restricted to journal-years in which at least 80% of last authors had an affiliation (Table S3). We compared the country ranks by first author with those by last author and by fractional counting (Kendall τ within each specialty), and added a table of pooled shares post hoc (Table S23). In fractional counting, each article was divided equally among the individual authors to whom a country could be assigned.

The effect of journal selection was examined with a second basket (hereafter, the JIF-top basket), which holds the five journals with the highest JIF in each specialty, selected by rule (Clarivate, 2026; Waltman, 2016). This basket consists of 117 journals, of which 46 are also in the basket of the main analysis (Supplementary Text S5, Table S13). Because journals selected by the 2025 JIF are applied retrospectively to the 30 years, this is a comparison with a different operational basket and not the effect of the selection criterion alone.

Three further post hoc comparisons concern the journal set. First, we computed national shares in five general medical journals outside the basket (Table S19). Second, we grouped the basket journals by the region of the designating society (Table S14). Third, we added to ophthalmology one official journal of a research society that had not been a candidate (Table S24).

As an external check (post hoc), we compared our counts of original articles and first-author national shares in American Journal of Roentgenology (AJR) and Radiology for 2001–2010 with values reported in a previous survey (Lim et al., 2012).

Details of the statistical methods, the handling of multiplicity, and the list of post hoc analyses added after the plan was fixed are given in Supplementary Text S3. The study is descriptive, and intervals in parentheses in the Results are 95% confidence intervals unless stated otherwise.

### 3.7 Comparison with citation-based indicators

To answer the second question (RQ2), we retrieved the RCR of the articles of the main analysis from NIH iCite on October 4, 2026 (iCite & Hutchins, 2026). The RCR is an article-level indicator that divides the citation rate of an article by the rate expected in its field, defined by its co-citation network (Hutchins et al., 2016). To allow time for citations to accumulate, the comparison used the 499,966 articles published in 1996–2021, of which 495,312 were assigned to a country. Top-RCR articles were defined as those in the top tenth by RCR within the basket, by specialty and publication year, with ties counted fractionally (Waltman & Schreiber, 2013).

For each country-specialty pair and for the 24 specialties pooled, we computed the SFJ share and the share of top-RCR articles (top-RCR share), and divided the latter by the former. This ratio equals the proportion of the country’s articles that are top-RCR articles divided by that proportion among all country-assigned articles. To show the values expected from each country’s number of articles (Section 2), we ran a post hoc permutation analysis. Each article has a weight of 1 if it is a top-RCR article and 0 otherwise, with fractional weights for ties at the threshold. We permuted these weights at random among the country-assigned articles within specialty and publication year (1,000 replicates) and recomputed the same correlation and ratios (Table S22). Each observed ratio was compared with the central 95% of its permuted values. We also correlated the relative changes of the two shares from 1996–2000 to 2016–2020 (post hoc, Table S16). Details of the definitions, the confidence interval of the ratio, a secondary definition, and a pre-specified article-level analysis are given in Supplementary Text S4.

### 3.8 Reproducibility

The journal ledger, the retrieval and analysis code, the article-level derived data, the statistical analysis plan, and the result tables are made available at Zenodo (Yoshida, 2026). The derived data give the PMID, journal, publication year, and assigned country of each article, the countries of its authors where available, and the iCite values as retrieved, without affiliation strings. JIF values are not released because of the provider’s terms of use. Because the study uses only publicly available bibliographic data, it did not require ethics review.

## 4. Results

### 4.1 The basket and the composition of its articles

From the 69 journal lineages of the 24 specialties, we obtained 560,159 original articles with an abstract published in 1996–2025, of which 555,030 (99.1%) were assigned to a country (Table 2).

The basket total, the number of country-assigned articles, changed across periods and specialties. It fell by 18%, from 93,974 in 1996–2000 to 77,493 in 2021–2025. Counts fell in 14 specialties (most in urology, −72%) and rose in 10 (most in neurosurgery, +135%, Table 2). The size of the overall decrease depends on the definition of an original article, because the proportion of records with an abstract fell from 93.0% to 77.5% (post hoc). In the pre-specified scenario that kept all records without an abstract, the number of country-assigned records fell by 1% (Table S21).

From a post hoc sample classified by two language models (Section 3.3), however, most records without an abstract were estimated not to be reports of original research. Weighted to all records without an abstract, the estimated proportion of such reports was 16.1% by the judgment of both models and 19.5% by that of either (Table S21). Among all records, whether or not a country was assigned, the number with an abstract fell by 17%, and adding these reports gave an estimated decrease of about 15%, close to the main-analysis value.

The most recent counts and shares are provisional because PubMed records can change after retrieval (post hoc, Table S18). At retrieval, 7,592 of the 7,593 records of 2025 without an abstract had not been indexed for MEDLINE (post hoc, Table S24). Among the main-analysis articles of the same year (records with an abstract), 4% had not been indexed (Table S18). Publication types can come from publishers or from MEDLINE indexing, so later updates of these records may change their eligibility to an unknown extent.

Annual national shares differed across specialties in both direction and timing (Fig. 2). The United States remained in first place in most specialties, and China rose rapidly in many specialties from around 2010. Before reading the long-term changes, we examine the robustness of national shares and their relation to citation-based shares.

**Fig. 2.**
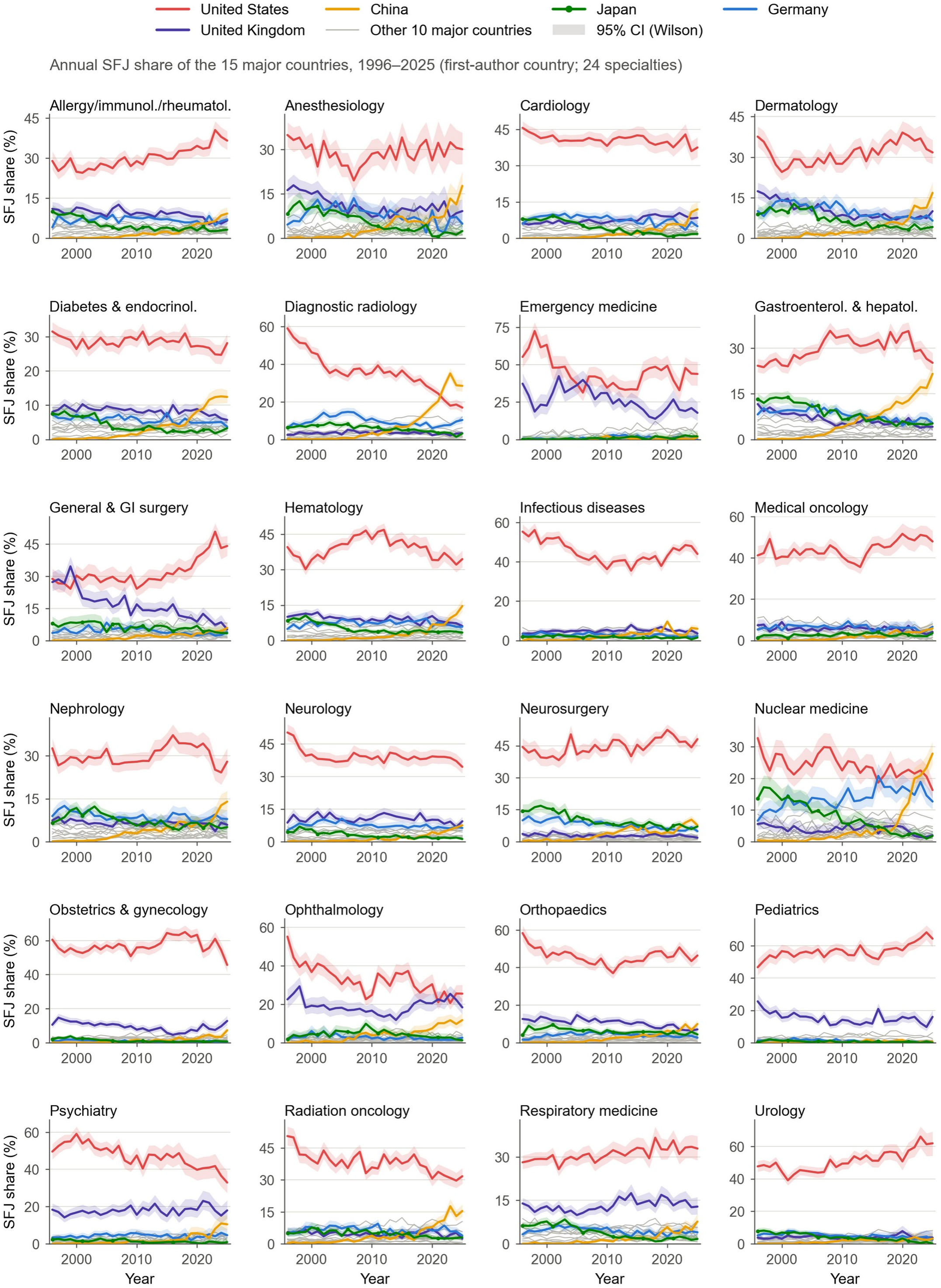
Annual SFJ share of the 15 major countries in 24 clinical specialties, 1996–2025. Each panel shows one specialty. Lines give each country’s annual share of the country-assigned original articles in the specialty’s society flagship journals (main analysis, 560,159 articles with an abstract, 555,030 assigned to a country). Assignment followed the procedure of Section 3.4, that is, the first author’s first affiliation with its fallbacks. The United States (red), China (yellow), Japan (green, with circles every 5 years), Germany (blue), and the United Kingdom (violet) are highlighted with 95% Wilson confidence bands. The other 10 major countries are thin gray lines. Major countries are the 15 countries with the most articles summed over the 24 specialties in 1996–2025. Mainland China, Hong Kong, Macao, and Taiwan are counted separately. The year is the issue year, and each PMID is counted once per journal lineage. Panels are in alphabetical order, and the y axes differ between panels.

### 4.2 Robustness of national shares (RQ1)

The ranks of the 15 major countries for the 24 specialties pooled were similar between adjacent 5-year periods, with Spearman correlations from 0.925 to 0.986 (Table S9, Table S24). Other measures of agreement across periods are given in Table S17 (post hoc). Over the full 30 years, however, ranks changed substantially. The correlation between the first and the last 5-year period was 0.51, with Japan moving from third to eighth and China from fifteenth to second (post hoc, Table S24).

National ranks were also similar under alternative counting methods and journal sets. For articles from 2015– 2025, ranks within specialties by the country of the last author or by fractional counting agreed closely with those by first author (median Kendall τ 0.96 and 0.97, Fig. 3A, Table S23). Across the 15 major countries, pooled shares by last author or by fractional counting differed from first-author shares by −5.6% to +7.1% in relative terms (post hoc, Fig. 3A, Table S23). When the basket of the main analysis was replaced with the JIF-top basket, the pooled rank correlation in 2021–2025 was 0.99 and the top five countries were the same (Fig. 3D, Table S13). However, large differences in article counts between countries can by themselves make rank agreement high. These results show the stability of ranks and do not show the validity of what the indicator measures.

**Fig. 3.**
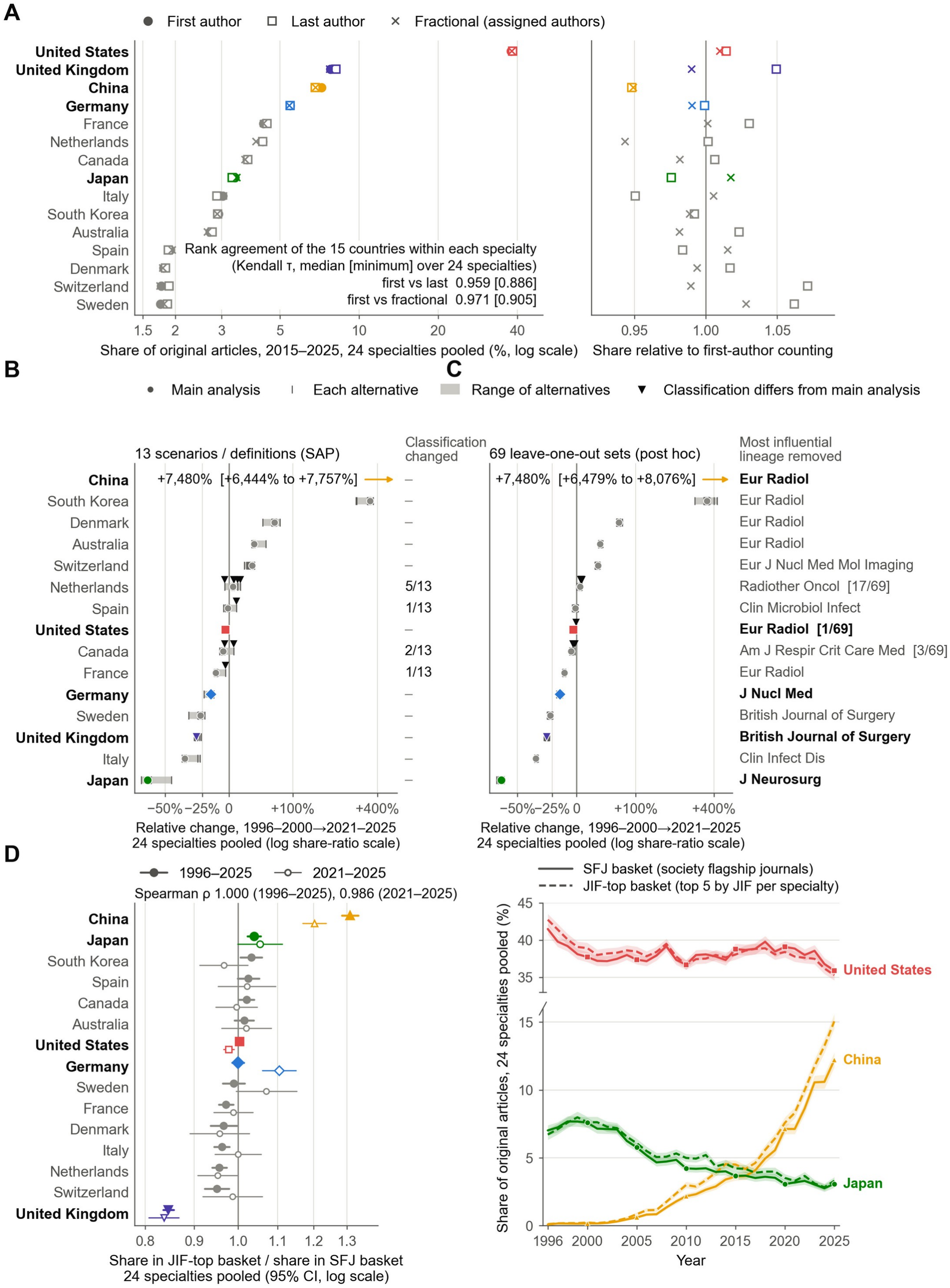
Robustness of the SFJ share to author position, journal basket and article definition, single journals, and replacement of the basket by the JIF-top basket. In panels B to D, the United States (red squares), China (yellow triangles), Japan (green circles), Germany (blue diamonds), and the United Kingdom (violet inverted triangles) are highlighted. The other 10 major countries are gray. In panel A, the symbol shapes denote the counting method. (A) Share of original articles in 2015–2025, 24 specialties pooled, counted by the first author (filled circles), the last author (open squares), or fractionally over the authors with an assigned country (crosses). The comparison set is the 160,792 articles in which all three counts are defined. The right panel shows the share relative to first-author counting. The values printed in the panel are the median and the minimum over the 24 specialties of the rank agreement of the 15 major countries between counting methods within each specialty (Kendall τ). (B) Relative change of the pooled share from 1996–2000 to 2021–2025 in the main analysis (symbols) and the corresponding values under the 13 pre-specified alternatives (nine data scenarios and four definition variants). The axis is a logarithmic share-ratio scale with ticks labeled as percentage change. Ticks show each alternative and the gray bar their range. Black downward-pointing triangles in B and C mark alternatives or removals in which the classification (decrease, increase, or no clear change by the Katz 95% CI) differs from the main analysis. The column at the right gives the number of the 13 alternatives in which the classification differed from the main analysis (SAP in the panel title stands for statistical analysis plan). (C) Post hoc leave-one-journal-out analysis over the 69 journal lineages. The label at the right names the lineage whose removal moved the value most. The count in square brackets after the lineage name is the number of the 69 removals in which the classification differed from the main analysis. China lies beyond the axis in B and C, and its values are printed in the panels. The values in square brackets after China’s values are the range over the 13 alternatives or the 69 removals, not a confidence interval. (D) The left panel shows the ratio of the pooled share in the JIF-top basket to the share in the SFJ basket. The JIF-top basket holds the five journals with the highest Journal Impact Factor in each specialty that passed fixed exclusion rules (Supplementary Text S5). The SFJ basket is the basket of the main analysis. Points give the ratio with 95% CI for 1996–2025 (filled) and 2021–2025 (open). The Spearman ρ values printed above the panel, for 1996–2025 and 2021–2025, are the rank correlations of the pooled shares of the 15 major countries between the two baskets. The right panel shows the annual pooled shares of the United States, China, and Japan in the SFJ basket (solid) and the JIF-top basket (dashed). Bands are 95% Wilson confidence bands, and the y axis is broken. Specialty-level results are in Fig. S4.

For the change in the pooled share from 1996–2000 to 2021–2025, the classification changed under at least one of the 13 alternatives for four countries, Canada, France, the Netherlands, and Spain (Fig. 3B, Table S10). Removing one lineage at a time (post hoc) changed the log ratio of the recent to the early pooled share by at most 0.02 to 0.05 for 13 of the 15 major countries. For China and South Korea, the largest change was 0.14 and 0.15 (Fig. 3C, Table S11).

In contrast, specialty-level estimates depended more on the journal set than the pooled estimates did. For Japan, China, and the United States, chosen by rule (Fig. S4B), we took the largest change in the same log ratio in each specialty when one lineage was removed. Its median across the 48 non-sparse pairs was 0.31, and the classification changed in 22 of these pairs (Table S11, Fig. S4B). Adding Investigative Ophthalmology & Visual Science to ophthalmology (post hoc) moved Japan’s recent share in that specialty from 2.2% to 3.8% and its pooled relative change from −59% to −58% (Table S24).

In post hoc analyses, national shares also depended on the type of journal and on the region of the designating society. In five general medical journals outside the basket, the 15 major countries’ shares in 1996–2025 ranged from 0.15 (South Korea) to 2.21 (United Kingdom) times their SFJ shares for the 24 specialties pooled. For Japan, the value was 0.16 (Table S19). Within the basket, the United States accounted for 49.6% of the articles in journals of US societies and for 11.7% in journals of European or UK societies (Table S14).

Among the nine data scenarios, the definition of an original article changed the most classifications. Across these scenarios, the classification changed for 3 to 40 (0.8% to 10.7%) of the 375 comparison units, which are the 360 pairs and the 15 pooled values (Table S10). The maximum of 40 occurred under the definition that keeps records without an abstract (39 pairs and one pooled value). For the 24 specialties pooled, the direction of change was preserved for 13 of the 15 major countries, but the magnitude changed. The direction reversed for the Netherlands and Spain, whose main estimates were close to zero. The relative change in Japan’s share was −46% compared with −59% in the main analysis, and that of the United States was −5% compared with −4% (Table S21). The difference for Japan came almost entirely from the records without an abstract of one gastroenterology journal, Endoscopy, which publishes many case videos. When these records were left out, Japan’s change was −58% (post hoc, Table S21).

The previous survey used for the external check (post hoc, Section 3.6) covered 6,542 original articles published in AJR and Radiology in 2001–2010. It reported that the country of the first author was the United States for 45.5%, Japan for 8.0%, Germany for 7.4%, and South Korea for 7.0% (Lim et al., 2012). Our values for the same two journals and period were 47.3%, 7.6%, 7.2%, and 7.2%. We counted 7,830 records as original articles, 20% more than the previous survey, but the shares of these four countries agreed with the reported values within 2 percentage points.

### 4.3 Relation to citation-based shares (RQ2)

The levels of the two shares were highly correlated. Across the 360 country-specialty pairs, computed from 495,312 country-assigned articles, the Spearman correlation between the SFJ share and the top-RCR share was 0.93 (Fig. 4A). When the top-RCR weights were permuted at random, the mean correlation over 1,000 permutations was 0.99, and the observed value was lower (post hoc, Table S22). A high correlation can therefore arise from differences in article counts between countries and is not by itself evidence for the validity of the indicator.

**Fig. 4.**
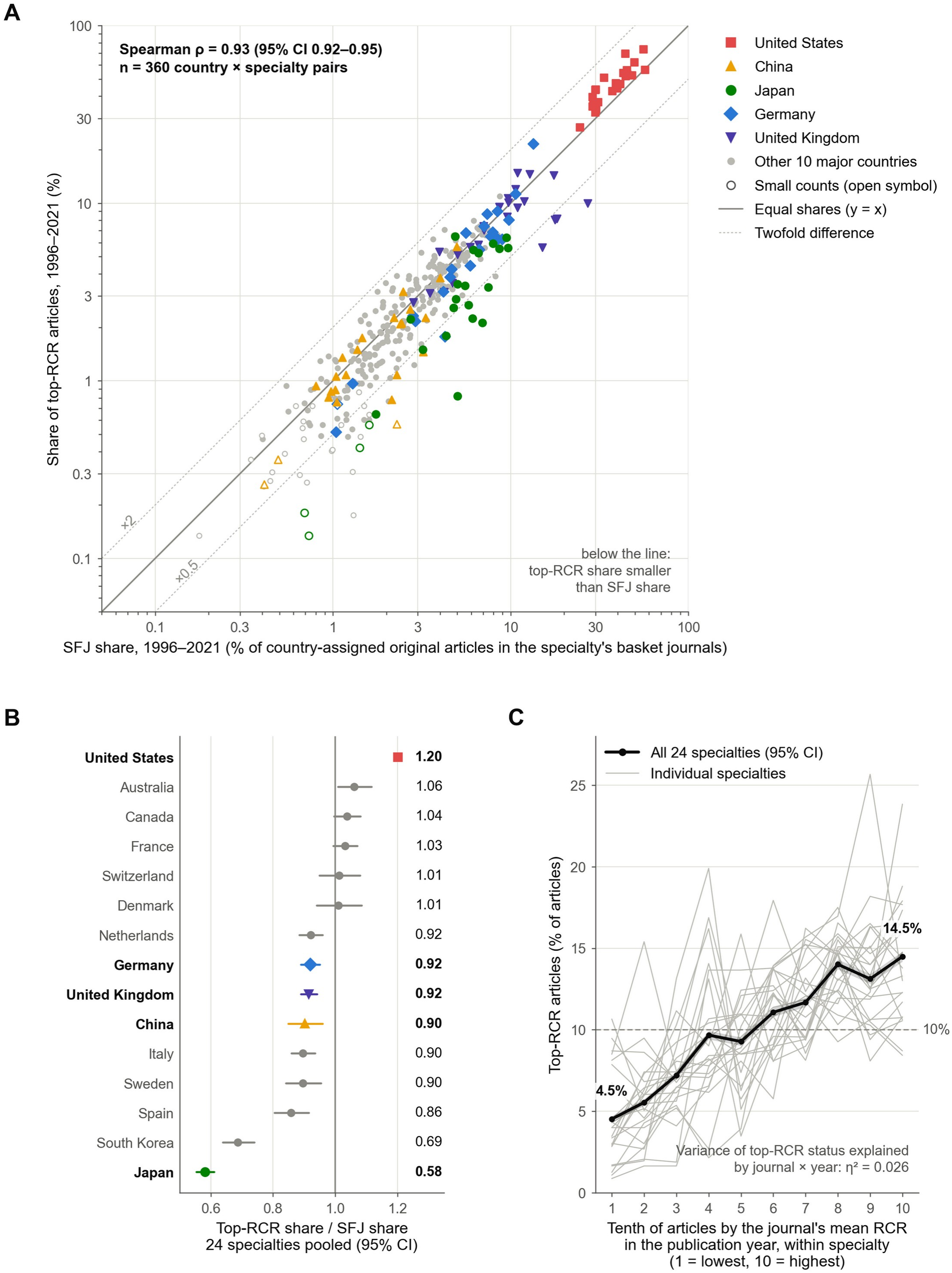
SFJ share and the share of top-RCR articles computed from the same articles. Original articles of the main analysis published in 1996– 2021 (499,966 articles) were linked by PMID to NIH iCite. Top-RCR articles were defined among all of these articles, and the country shares in A and B use the 495,312 articles assigned to a country. An article is a top-RCR article if its Relative Citation Ratio (RCR) is in the top tenth of the articles of the same specialty and publication year within this set, with ties counted fractionally. These articles are ranked among flagship-journal articles. They are not the top 10% among all journals. Top-RCR country shares (A, B) use fractional weights for ties at the cutoff, whereas the proportions by group and η^2^ (C) use a binary indicator that includes every article tied at the cutoff. (A) Share of top-RCR articles against SFJ share for the 360 pairs of the 15 major countries and the 24 specialties (log scales). Two pairs are not drawn. South Korea in psychiatry has no top-RCR article and cannot be placed on the log scale, and Denmark in diagnostic radiology lies outside the range of the axes. Symbols are as in Fig. 3, and open symbols mark pairs with small counts (fewer than 10 top-RCR articles or fewer than 30 articles). This criterion differs from the definition of sparse pairs in Section 3.5 (fewer than 10 articles in 1996–2000 or in 2021–2025). The solid line marks equal shares and the dotted lines a twofold difference. Pairs below the solid line have a smaller share of top-RCR articles than their SFJ share. Spearman ρ = 0.93 for all 360 pairs (95% CI 0.92–0.95, a nominal interval by Fisher z under an independence approximation). (B) Ratio of the top-RCR share to the SFJ share for the 15 major countries, 24 specialties pooled, with approximate 95% confidence intervals (delta method, fractional weights treated as counts). The vertical line marks equal shares. Table S22 gives the central 95% of the permuted ratios for each country. (C) Proportion of top-RCR articles in each of 10 equal-sized groups of the articles of a specialty, ordered by the mean RCR of their journal and year. On the x axis, 1 is the group with the lowest mean RCR and 10 the group with the highest. The mean is computed for each article with the article itself left out, so articles of one journal and year can fall into different groups. The black line shows the 24 specialties pooled with a 95% Wilson band, the gray lines the individual specialties, and the dashed line 10%. Journal × year explained 2.6% of the variance of top-RCR status (η^2^). The journal metric is derived from RCR and is not the Journal Impact Factor.

The ratio of the top-RCR share to the SFJ share differed widely across countries (Fig. 4B). For articles from 1996 –2021 in the 24 specialties pooled, it ranged from 0.58 for Japan (0.55–0.61) to 1.20 for the United States (1.19 –1.21). Five countries lay between 1.01 and 1.06 and seven between 0.86 and 0.92, and South Korea (0.69) and Japan were the lowest. For comparison, the central 95% of the permuted ratios was 0.99 to 1.01 for the United States and 0.93 to 1.08 for Denmark, the narrowest and the widest ranges (Table S22). For 11 of the 15 countries, the observed ratio lay outside the range for that country. The ordering of countries was similar under the secondary definition of top-RCR articles (Table S12) and in the JIF-top basket (post hoc, Table S20).

Ranks for the 24 specialties pooled differed by three or more places between the two shares for one of the 15 major countries, Japan (fourth by SFJ share, eighth by top-RCR share, Table S12). Agreement in changes over time was moderate. The Spearman correlation of relative changes from 1996–2000 to 2016–2020 was 0.54 in the 124 pairs that were non-sparse in both periods (post hoc, Table S16).

We also examined how closely the journal is associated with an article’s citation standing. When articles in each specialty were split into 10 equal-sized groups by the mean RCR of their journal and year, top-RCR articles were 4.5% of the lowest group and 14.5% of the highest. Grouping by journal and publication year nevertheless accounted for 2.6% of the variance in binary top-RCR status, and grouping by journal for 1.9% (Fig. 4C, Supplementary Text S4).

Citation levels also differed between specialties within the basket, from a mean of 2.3 citations per article per year in emergency medicine to 10.3 in medical oncology (post hoc, Table S25).

### 4.4 Changes over 30 years and how to read them (RQ3 and RQ4)

National shares changed substantially and unevenly over the 30 years (Fig. 2, Fig. 5A, Table 3). For the 24 specialties pooled, China’s share rose the most among the 15 major countries, from 0.13% in 1996–2000 to 9.7% in 2021–2025, and Japan’s fell the most, from 7.4% to 3.1% (−59%). The change was −30% for the United Kingdom, −38% for Italy, and −18% for Germany. The United States kept the largest share, with a change of −4%. Changes also differed across specialties within the same country. Among the 313 non-sparse pairs, Japan decreased in 20 specialties, whereas South Korea and Australia each increased in 14 (Table S5). Japan’s decline persisted when the specialty composition was fixed at that of 1996–2000, with a relative change of −63% (post hoc, Table S24).

**Table 3.** SFJ share of the 15 major countries, 1996–2025 (main analysis)

| **Country** | **Articles, 1996–2025 (rank)** | **SFJ share 1996–2000, % [95% CI]** | **SFJ share 2021–2025, % [95% CI]** | **Relative change, % [95% CI]** | **Annual change, %/y (NB) [95% CI]** | **Special-ties ↑/↓/≈ (n.e., sparse)** | **Median specialty rank, 1996–2000 → 2021–2025** | **Top-3 specialization, 2021–2025 (AI)** | **Articles per million per year, 2021–2025** |
|---|---|---|---|---|---|---|---|---|---|
| United States | 211,597 (#1) | 39.2 [38.9, 39.5] | 37.7 [37.3, 38.0] | −4 [−5, −3] | −0.06 [−0.18, +0.05] | 9/11/4 | 1 → 1 | Pediatrics (1.70), Urology (1.61), Obstetrics & gynecol-ogy (1.43) | 17.3 |
| United King-dom | 47,877 (#2) | 10.2 [10.0, 10.4] | 7.2 [7.0, 7.4] | −30 [−32, −27] | −1.28 [−1.45, −1.11] | 2/16/6 | 2 → 3 | Ophthalmology (3.08), Emer-gency medicine (2.95), Psychi-atry (2.69) | 16.3 |
| Germany | 35,128 (#3) | 6.4 [6.2, 6.5] | 5.2 [5.1, 5.4] | −18 [−21, −14] | −1.11 [−1.49, −0.73] | 1/13/10 (0, 1) | 4 → 5 | Nuclear medicine (2.92), Nephrology (1.57), Diagnostic radiology (1.56) | 9.7 |
| Japan | 27,772 (#4) | 7.4 [7.3, 7.6] | 3.1 [3.0, 3.2] | −59 [−61, −57] | −3.69 [−4.00, −3.38] | 1/22/1 (0, 3) | 3 → 10.5 | Neurosurgery (2.30), Nephrol-ogy (1.72), Gastroenterology & hepatology (1.66) | 3.8 |
| France | 24,684 (#5) | 4.7 [4.6, 4.9] | 4.1 [3.9, 4.2] | −14 [−17, −10] | −0.41 [−0.61, −0.21] | 4/4/16 (0, 1) | 6 → 6 | Nephrology (1.79), Hematol-ogy (1.68), Medical oncology (1.66) | 9.3 |
| Netherlands | 24,325 (#6) | 3.9 [3.7, 4.0] | 4.0 [3.9, 4.2] | +4 [−1, +9] | +0.27 [−0.15, +0.70] | 10/5/9 (0, 1) | 6.5 → 7 | Radiation oncology (2.34), Nuclear medicine (2.04), Gen-eral & GI surgery (1.95) | 34.9 |
| Italy | 22,603 (#7) | 4.8 [4.6, 4.9] | 3.0 [2.8, 3.1] | −38 [−41, −35] | −2.24 [−2.59, −1.90] | 3/14/7 (0, 2) | 6 → 8.5 | Hematology (1.99), Medical oncology (1.62), Diabetes & endocrinology (1.60) | 7.8 |
| Canada | 21,218 (#8) | 3.9 [3.7, 4.0] | 3.6 [3.5, 3.7] | −6 [−11, −2] | −0.02 [−0.21, +0.17] | 5/7/12 | 7 → 6 | Respiratory medicine (1.93), Urology (1.81), Radiation oncology (1.69) | 14.0 |
| China | 16,320 (#9) | 0.1 [0.1, 0.2] | 9.7 [9.5, 9.9] | +7480 [+6231, +8976] | +19.00 [+17.36, +20.67] | 21/0/0 (3, 21) | 31 → 2.5 | Diagnostic radiology (2.89), Nuclear medicine (2.17), Gas-troenterology & hepatology (1.69) | 1.1 |
| Australia | 13,553 (#10) | 1.9 [1.9, 2.0] | 2.5 [2.4, 2.7] | +31 [+23, +40] | +1.21 [+0.84, +1.58] | 14/0/10 | 10.5 → 8 | Emergency medicine (2.97), Pediatrics (1.81), Anesthesiol-ogy (1.77) | 14.8 |
| South Korea | 11,020 (#11) | 0.6 [0.5, 0.6] | 2.7 [2.6, 2.9] | +361 [+320, +406] | +6.68 [+5.22, +8.15] | 19/0/4 (1, 8) | 21.5 → 11 | Diagnostic radiology (3.81), Orthopaedics (1.52), Gastroen-terology & hepatology (1.26) | 8.2 |
| Spain | 10,939 (#12) | 1.9 [1.8, 2.0] | 1.9 [1.8, 2.0] | −1 [−8, +6] | −0.21 [−0.49, +0.06] | 8/4/11 (1, 2) | 13 → 12 | Gastroenterology & hepatol-ogy (1.75), Medical oncology (1.67), Hematology (1.63) | 6.1 |
| Sweden | 10,677 (#13) | 2.3 [2.2, 2.4] | 1.7 [1.6, 1.8] | −27 [−31, −21] | −1.09 [−1.37, −0.80] | 1/13/9 (1, 1) | 9 → 14 | General & GI surgery (2.37), Diabetes & endocrinology (2.08), Psychiatry (1.61) | 24.8 |
| Switzerland | 9,123 (#14) | 1.4 [1.3, 1.5] | 1.8 [1.7, 1.9] | +29 [+19, +39] | +0.92 [+0.63, +1.22] | 7/3/14 (0, 3) | 12.5 → 13 | Nuclear medicine (2.38), Anesthesiology (1.72), Infec-tious diseases (1.36) | 31.1 |
| Denmark | 7,717 (#15) | 1.1 [1.1, 1.2] | 1.8 [1.7, 1.9] | +64 [+51, +77] | +2.36 [+2.01, +2.72] | 11/1/11 (1, 4) | 14.5 → 12.5 | Diabetes & endocrinology (2.93), Cardiology (2.71), Radiation oncology (1.52) | 47.8 |

The main analysis covers 560,159 original articles with an abstract in the main basket of 24 clinical specialties (555,030 assigned to a country under the rules in Section 3.4). The major countries are the 15 countries with the most articles summed over the 24 specialties in 1996–2025 (rule fixed in the statistical analysis plan). The SFJ share is pooled over each 5-year period by dividing the country's article count by the total count of country-assigned articles in the basket, with Wilson 95% CIs. The relative change is the share of 2021–2025 divided by the share of 1996–2000, minus 1, with Katz log CIs. The annual change comes from a negative binomial regression of annual counts on year with offset log(basket total), 24 specialties pooled. Specialties ↑/↓/≈ gives the number of the 24 specialties in which the relative change was an increase, a decrease (95% CI excluding no change), or no clear change. The parentheses give the number not estimable (n.e.) because the early share was 0, and the number of sparse pairs with fewer than 10 articles in a period. Sparse pairs are counted in the three categories or as n.e. and are not interpreted. Specialty ranks are competition ranks among all countries in each specialty and period. AI is the activity index, the country's share of the specialty divided by its share of all 24 specialties. Per-capita output uses World Bank population (SP.POP.TOTL). CIs are not adjusted for multiplicity.

**Fig. 5.**
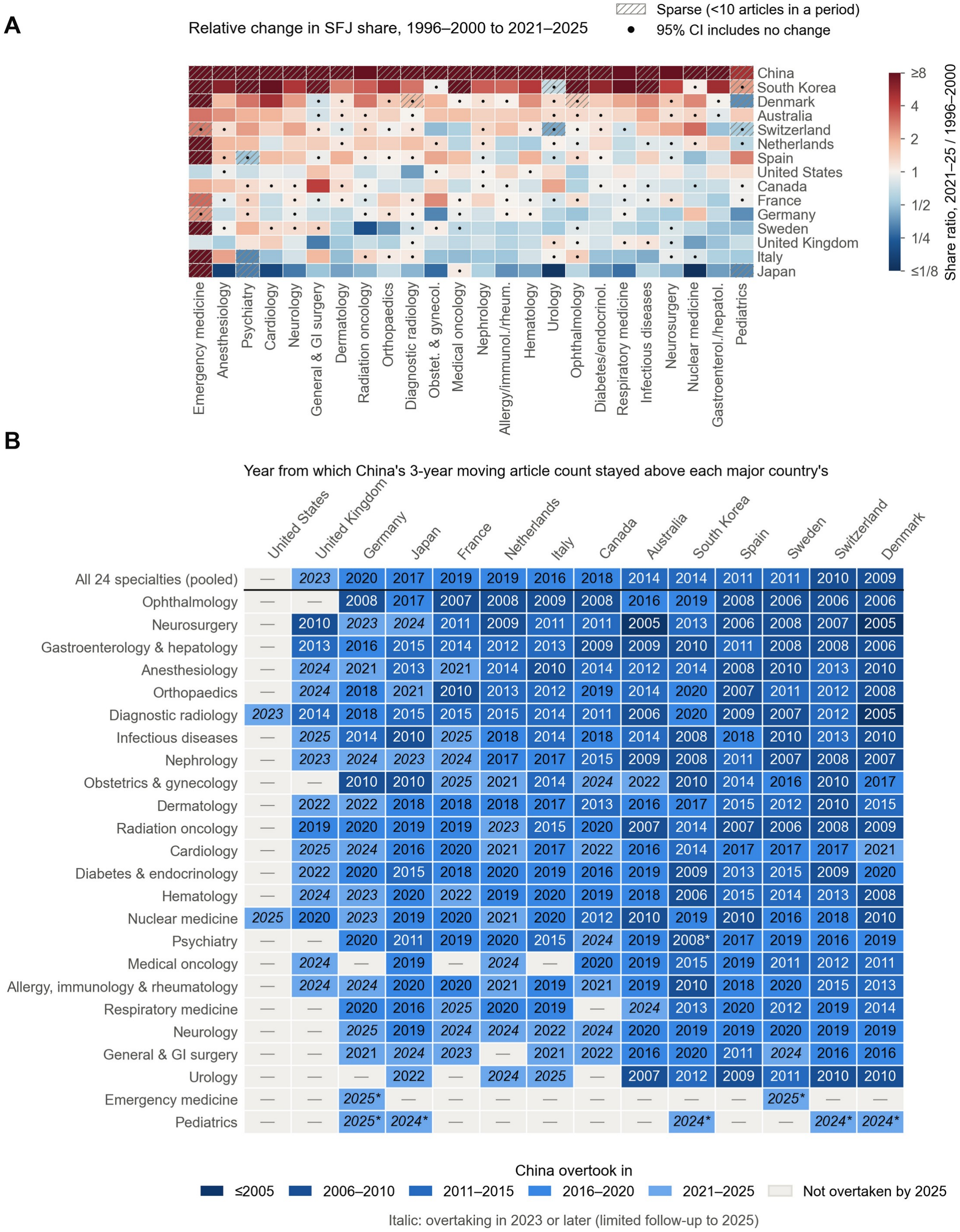
Thirty-year change in SFJ share and the timing of China’s overtaking. (A) Ratio of the pooled share in 2021–2025 to that in 1996–2000 for each pair of the 15 major countries and the 24 specialties. Rows are countries, ordered by the ratio for the 24 specialties pooled. Columns are specialties, ordered by the median ratio over the 15 countries. Colors encode log2 share ratios, with the color scale truncated at −3 and +3 (ratios of 1/8 and 8). Hatching marks sparse pairs (fewer than 10 articles in either period, Section 3.5), which are 47 of the 360 pairs. Pairs with no article in 1996–2000 are drawn with the Haldane-Anscombe correction. Dots mark pairs whose Katz 95% confidence interval includes no change. (B) For each specialty (rows, with the pooled series at the top) and major country (columns), the year from which China’s 3-year moving count of articles exceeded that of the country in every later window. Windows are labeled by their last year, and observation ends in 2025, so a lead that began in 2023 or later (italic) had limited follow-up. A dash means not overtaken by 2025, and an asterisk means that both counts were below 10 in the window. Specialties are ordered by the median overtaking year. Confidence intervals and all values are in Tables S5 and S7.

The rise of China appeared as changes in rank relative to the other major countries. For the 24 specialties pooled, the overtaking year (3-year moving counts, Supplementary Text S3) was 2017 for Japan, 2020 for Germany, and 2023 for the United Kingdom (Fig. 5B, Table S7). The overtaking year requires China’s count to stay higher in every later window through 2025, so the most recent years leave few windows to confirm the lead. China overtook the United States in two specialties, diagnostic radiology in 2023 and nuclear medicine in 2025, the last year of the study period. The other derived measures of Section 3.5 are given in Table S6 and Fig. S1 to S3.

Changes in share need to be read alongside the change in a country’s own article count and the change in the basket total (Δlog S = Δlog J − Δlog W, Section 3.5). Under the main definition, the article count of the United States fell by 21% and the basket total by 18%, so its share fell by 4%. Japan’s count fell by 66% (6,991 to 2,379) and its share by 59%. Neurosurgery in Japan shows the opposite case. Japan’s count rose from 427 to 459, but the total of the specialty rose from 2,760 to 6,493, so Japan’s share fell from 15.5% to 7.1% (Table 2, Table S8). By point estimates, the share fell in 162 of the 313 non-sparse pairs (Fig. 6A, Table S8). The fall came mainly from a decrease in the country’s own count in 118 pairs and mainly or wholly from growth of the basket total in 44. The share rose in the other 151 pairs, and in 58 of these the country’s own article count fell (Fig. 6D, Table S8). A rise in share therefore does not necessarily mean an increase in the country’s article count in the basket.

**Fig. 6.**
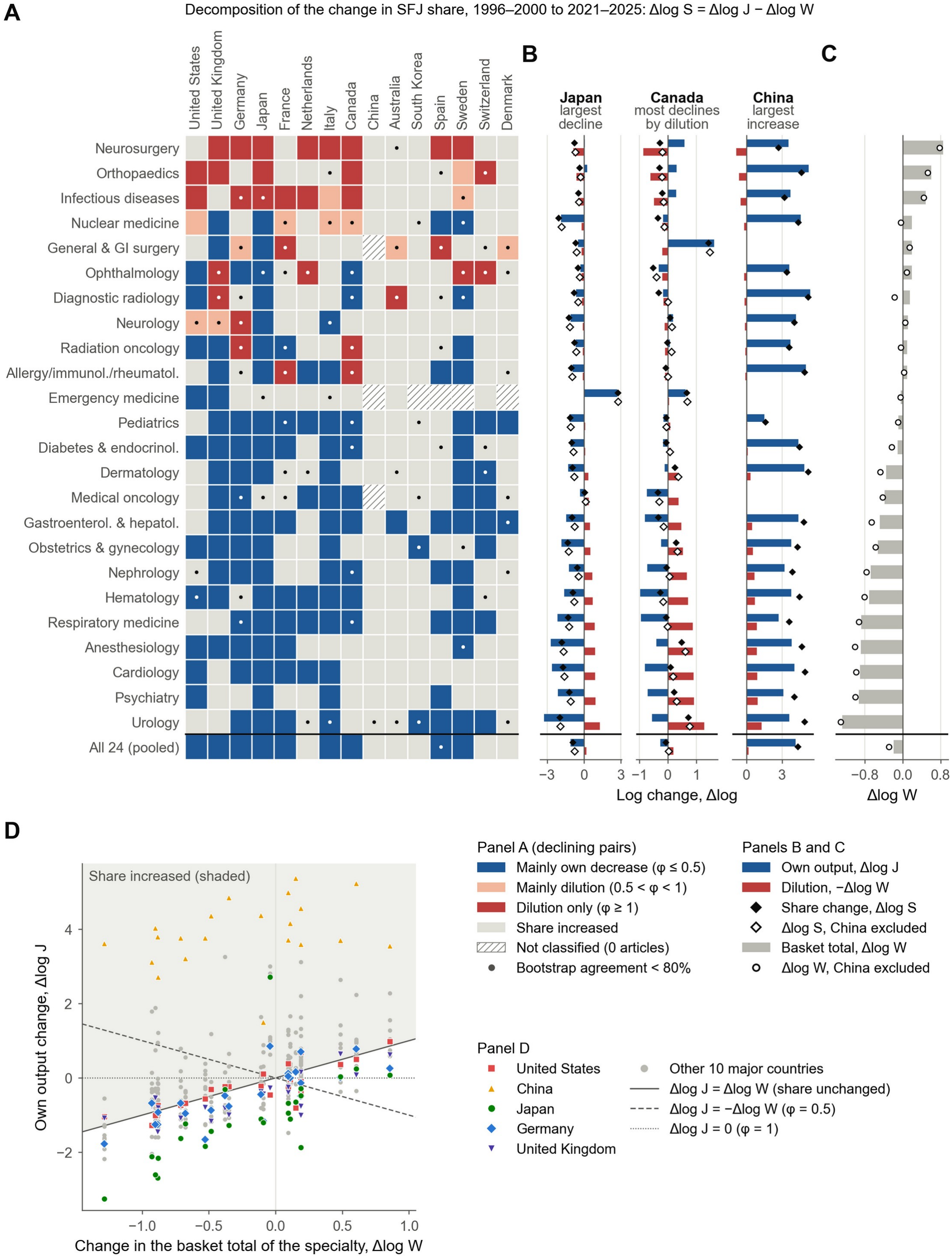
Decomposition of the change in SFJ share into the changes in the country’s own article count and in the basket total, 1996–2000 to 2021–2025. The decomposition is the arithmetic identity Δlog S = Δlog J − Δlog W. J is the country’s article count, and W is the basket total of the specialty, that is, the number of country-assigned articles including the country’s own. In the figure, own output means the country’s own article count, and dilution means the part of the change in share that comes from the change in the basket total, −Δlog W. (A) Classification of the decline in share for each country-specialty pair. φ = Δlog W/(−Δlog S) is the log change in the basket total divided by the size of the decline in log share, and it can be negative or exceed 1. The classes are based on point estimates. Dark blue marks a decline that came mainly from a decrease in the country’s own article count (φ ≤ 0.5). Salmon marks a decline that came mainly from growth of the basket total (0.5 < φ < 1, labeled “Mainly dilution” in the figure). Red marks a decline that came wholly from growth of the basket total (φ ≥ 1, when the country’s own article count did not fall, labeled “Dilution only” in the figure). Light gray marks an increase in share, and hatching a pair that could not be classified because a period had no article. Sparse pairs are also colored in this panel. The counts in Section 4.4 (162 declines, divided into 118 and 44) refer to the 313 non-sparse pairs (Table S8). Dots mark pairs whose class was reproduced in fewer than 80% of bootstrap replicates. Rows are ordered by the growth of the basket total, and the bottom row is the 24 specialties pooled. (B) Change in the country’s own article count Δlog J (blue), the term −Δlog W (red), and share change Δlog S (filled diamond) for Japan, Canada, and China. The red bars are negative where the basket total grew and positive where it fell. These countries were selected by a fixed rule. Japan had the largest decrease in pooled share, and China the largest increase. Canada had the most specialties with declines classified as coming mainly or wholly from growth of the basket total. Open diamonds show share changes after excluding China’s articles from the denominator and are omitted for China. (C) Change in the basket total, Δlog W (bars), and the same change after excluding China’s articles (open circles). (D) Change in the country’s own article count Δlog J against the change in the basket total Δlog W for the country-specialty pairs with articles in both periods. Symbols are as in Fig. 3. Points above the solid line (Δlog J = Δlog W), in the shaded area, gained share. Among these, points below the dotted line (Δlog J = 0) gained share although the country’s own article count fell. Among the points below the solid line, those above the dashed line (Δlog J = −Δlog W) lost share mainly or wholly through growth of the basket total. Of these, the points on or above the dotted line lost share wholly through growth of the basket total. The remaining points below the solid line lost share mainly through a decrease in the country’s own article count. Summary results and Japan’s specialty-level decomposition are in Table S8.

We also recomputed the shares after removing China’s articles from the denominator (Section 3.5). This is an arithmetic re-expression, not a counterfactual. Under this denominator, the relative change in the share of the United States moved from −4% to +6%, and the point estimates of Canada and Spain also turned from negative to positive. In contrast, Japan’s change remained strongly negative, moving from −59% to −54%, and the declines of the United Kingdom, Germany, France, Italy, and Sweden became smaller but remained (Fig. 6B and C, Table S8).

## 5. Discussion

### 5.1 Main findings

The main findings for the four research questions are as follows. First, national ranks for the 24 specialties pooled were similar between adjacent periods and under alternative journal sets and counting methods, but specialty-level estimates and the magnitude of change depended on the choices made. Among the nine data scenarios, the definition of an original article changed the most classifications, and the decrease in the basket total ranged from 1% to 18% across definitions. Second, within the same basket, the proportion of a country’s articles that were top-RCR articles ranged from 0.58 times the overall proportion for Japan to 1.20 times for the United States. The high correlation between the SFJ share and the top-RCR share was below the value expected from each country’s number of articles. Third, over the full 30 years national ranks changed substantially. Japan’s share fell from 7.4% to 3.1% and China’s rose from 0.13% to 9.7%. The declines of Japan, the United Kingdom, Germany, France, Italy, and Sweden remained under all four definitions of an original article (Table S21) and after China’s articles were removed from the denominator. Fourth, changes in share depended on changes in the basket total as well as on changes in the country’s own article count. Among the 313 non-sparse country-specialty pairs, the share fell in 162, mainly from a decrease in the country’s own count in 118 and mainly or wholly from growth of the basket total in 44. The share rose in 151 pairs, and in 58 of these the country’s own article count fell.

### 5.2 Comparison with previous studies and external indicators

Previous studies of national shares in the journals of a single specialty can serve as external checks of our values. Our national shares agreed closely with those of a previous survey of two radiology journals (Lim et al., 2012), although this check covers one specialty and four countries (Section 4.2).

For Japan, a small proportion of articles in seven leading general medical journals has been reported, 0.66% in 1991–2000 and 0.74% in 2001–2010, identified by a search of PubMed affiliations (Fukui et al., 2013). In our data for 1996–2025, counted by first author, Japan’s share in five general medical journals was likewise small, 0.16 times its share in the SFJ basket (Table S19). By SFJ share, in contrast, Japan ranked third in 1996– 2000, after the United States and the United Kingdom (Table 3), although its share declined over the study period (Table S6). The SFJ share can thus show national positions that comparisons based on general medical journals do not show, as for Japan and South Korea (Section 4.2).

In the health sciences category of the Nature Index, the Share of the United States was 4.0 times that of China for January 2022 to July 2023 (Crew, 2024; Nature, 2024). In our data, the share of the United States in 2021 –2025 was 3.9 times that of China (Table 3). The values themselves cannot be compared directly, however, because the Nature Index includes multidisciplinary journals and uses fractional counting based on affiliations.

### 5.3 Differences from citation-based shares

The ratio of the top-RCR share to the SFJ share, both computed from the same basket articles, differed widely across countries. For 11 of the 15 major countries, it lay outside the central 95% of the ratios obtained by permutation (Section 4.3, Table S22). However, the ratio compares a country’s two shares and does not establish why they differ. Possible contributors include collaboration patterns, the types of articles that a country publishes (post hoc, Table S15), citation practices, and other characteristics of the selected journals. For example, internationally coauthored articles have on average been associated with higher citation rates, although the extent differs between countries and fields (Glänzel, 2001; Narin et al., 1991). For Japan, data from the 1990s showed that domestic articles had a relative citation rate below the world standard and that internationally coauthored articles had a higher rate than domestic ones (Glänzel, 2001). Japan’s low position in citation-based indicators has continued to be discussed (Pendlebury, 2020). Our analyses do not separate these explanations. Reporting the two shares side by side nevertheless makes their divergence visible and gives a starting point for examining it.

### 5.4 Interpreting changes in share

The journal lineages in the basket are fixed, but the number of original articles they publish rose or fell substantially by specialty (Section 4.1). A country could therefore nearly keep its share while publishing fewer articles, as the United States did, or lose share while publishing more, as Japan did in neurosurgery (Section 4.4). Comparing national counts with the basket total shows how each contributed arithmetically to a change in share. Distinguishing changes in submissions, acceptance, and publication venue, however, would require additional data.

Several processes may also contribute to the change in the basket total itself. One is which records are counted as original articles. The proportion of records without an abstract increased, and the decrease in the basket total ranged from 1% to 18% depending on whether all of them were counted (Section 4.1). However, from a sample classified by two language models, most of these records were estimated not to be reports of original research. When the records estimated to be such reports were added, the decrease among all records, with or without an assigned country, changed little, from 17% to about 15% (Section 4.1). We did not examine why records without an abstract increased. Another process is the possible movement of articles to journals newly launched by the same societies. Because the main analysis does not include sister journals or other independent lineages launched after 1996 (Section 3.2, Supplementary Text S1), this movement cannot be measured. Our data do not distinguish whether fewer original articles in a flagship journal mean less research or a move to another journal of the same society.

### 5.5 Use and misuse in research evaluation

It has repeatedly been recommended that research evaluation should not rely on a single indicator but should combine multiple indicators suited to the context with expert judgment (Curry et al., 2022; Hicks et al., 2015; Ràfols, 2019; Wilsdon et al., 2015). The SFJ share can be one such candidate, and it has five practical features. First, because it requires no citation window, the recent situation can be described without waiting for citations to mature. Second, because it can be computed from free open data and published rules alone, universities and government agencies can reproduce and verify it themselves. Third, most of the journals are designated by specialty societies and generally use peer review by specialists. Because it counts publications and not citations, it requires no adjustment for citation levels, which differ between specialties (Table S25). Fourth, it can show how each country’s share varies across specialties. Fifth, what it counts is publication in a flagship journal, which authors can aim for when they submit, and the outcome is known at publication.

Our results give three examples of how the SFJ share can be used. First, the change in share for each country-specialty pair (Fig. 5A, Table S5) shows in which specialties a country’s position has changed and helps to select specialties for closer study. Second, separating a decline in share into the changes in the country’s own article count and in the basket total (Fig. 6A) shows which of the two contributed more. Third, the ratio of the top-RCR share to the SFJ share (Fig. 4B) shows the countries whose share of top-RCR articles is smaller or larger than their SFJ share. These are descriptions that help to decide what to examine next, and none of them identifies a cause.

At the same time, the SFJ share counts where an article was published. The San Francisco Declaration on Research Assessment and the Agreement on Reforming Research Assessment reject the use of journal-based metrics as proxies for the quality of individual articles or researchers (Coalition for Advancing Research Assessment, 2022; DORA, 2012). In our data as well, the journal of publication accounted for little of the variation in top-RCR status (Section 4.3). The present evidence concerns countries and specialties. It does not support using the SFJ share as a proxy for the quality of individual articles, researchers, research groups, or institutions.

Use as an evaluation target may alter submission and publication behavior. Publication behavior was reported to change after a funding formula based on publication counts was introduced (Butler, 2003), and another study examined whether an indicator based on the level of publication channels had similar effects (Aagaard et al., 2015). If the SFJ share became a target, societies could expand their journals or launch sister journals, and authors could shift their submissions. Because shares sum to one, a gain by one country is a loss for the other countries combined, and not all countries can raise their shares at the same time. Individual countries may nevertheless try to raise their own shares.

These points define how the indicator should be used. The evidence presented here covers country-specialty pairs in 5-year periods, and the estimates for the two most recent years are provisional because PubMed records can change after retrieval. The SFJ share should be reported and read alongside the country’s own article count, the basket total, and citation-based indicators. Neither the share nor the article count should be used as a performance target.

### 5.6 Limitations

The first limitation is the scope of the basket, the specialties, and the countries. The basket is anchored in journals designated by US and European or UK societies. The indicator therefore measures publication presence in the journals of the international specialty communities led by these societies and not locally relevant research in the journals of other national societies or in national-language journals (Hicks et al., 2015). The share of the United States was 49.6% in the journals of US societies, far from its 11.7% in the journals of European or UK societies. These data do not distinguish the composition of submissions from editorial selection. In addition, the specialties follow the clinical departments of Japanese medical schools, and other divisions of clinical medicine are possible. Individual articles were not classified as clinical or basic research. Moreover, the 15 major countries include no low-income or lower-middle-income country.

Second, the basket was selected retrospectively and by rule. It was not reviewed by an external panel of specialists, and eligibility rests on society designations in 2026. Judgment is involved in deciding which societies are core and which of several official journals is the main one (boundary cases are described in Supplementary Text S1). Society designation is also not necessarily a purely scholarly signal, because official journals may be produced by commercial publishers and societies can derive income from them (Fyfe et al., 2017; Larivière et al., 2015). The analyses that removed the lineages added by rule, or one lineage at a time, measure dependence on the journals that were selected. They do not measure sensitivity to societies or journals that were never candidates. The one such journal that we added post hoc, in ophthalmology, moved Japan’s recent share in that specialty from 2.2% to 3.8% and left Japan’s pooled relative change almost unchanged (Section 4.2).

Third, there is the definition of an original article. Identification by publication type and the presence of an abstract excludes short research reports without an abstract and includes some records that are not original articles. This definition affected the change in the basket total and the magnitude of specialty-level changes (Sections 4.1 and 4.2).

Fourth, there is country attribution. The 30-year change can be measured only by first author, but the meaning of author position differs between countries and specialties. In general medicine and surgery journals, for example, the usual position of the corresponding author differed between countries (Hashimoto et al., 2025; Sekine et al., 2023). Counts by first author or by last author therefore may not capture the same role in every country. Like the classification of records without an abstract, the reference used to measure the accuracy of the assignments rests on judgments by two language models. One of the authors (A.Y.) adjudicated the model disagreements on country and checked a sample of agreements (Section 3.4), but no human checked the classification of records without an abstract. Errors common to both models may remain.

Fifth, the comparison with citations is conditional on how the article set and the observation window were defined. The citations in iCite are limited to citations from the literature indexed in PubMed, and the algorithm of the RCR has been criticized (Janssens et al., 2017). The period of citation accrual differs by publication year, and ranking within publication year only partly corrects this difference.

Finally, these descriptive analyses do not test the interpretation of publication as recognition or identify the causes of national publication trends.

### 5.7 Future work

One priority is to examine whether changes in the SFJ share are associated with shifts in publication venue between society flagship journals, their sister journals, general medical journals, and the journals of other national societies. Another is to test, with independent information such as expert assessment, how far publication in a flagship journal represents recognition by the specialty community. Future work could also examine why the SFJ share and the top-RCR share diverge across countries and whether the indicator applies to basic medical sciences and other fields.

## 6. Conclusion

The SFJ share describes national positions within a set of journals selected mainly by the official designation of the core societies of each clinical specialty, without waiting for citations to accumulate. National ranks for the 24 specialties pooled were similar between adjacent periods and under alternative journal sets and counting methods. Specialty-level estimates and the magnitude of change, however, depended on the journal set and the definition of an original article. Among the 15 major countries, the proportion of a country’s articles that were top-RCR articles in the same basket ranged from 0.58 times the overall proportion for Japan to 1.20 times for the United States. Over the 30 years, national ranks changed substantially. Japan’s share fell from 7.4% to 3.1% and China’s rose from 0.13% to 9.7%. Changes in share depended on changes in the basket total as well as on changes in the country’s own article count. Among the 313 non-sparse country-specialty pairs, the share rose in 151, and in 58 of these the country’s own article count fell. The SFJ share is a relative position within a fixed set of journals and needs to be read together with article counts, the basket total, and citation-based indicators. It does not establish the quality of individual articles, researchers, or institutions, or the causes of change.

## Author contributions (CRediT)

Atsushi Yoshida: Conceptualization, Methodology, Software, Formal analysis, Data curation, Visualization, Writing – original draft, Writing – review & editing. Kiyohiro Houkin: Conceptualization, Supervision.

## Use of generative AI and AI-assisted technologies

During this study, the authors used Claude (Anthropic) through Claude Code under the direction of A.Y. The models were Claude Fable 5.1, Claude Fable 5.2, and Claude Opus 5.5, and Claude Sonnet 5.5 was used in the initial literature search. A.Y. planned the analyses and wrote the initial version of the analysis code. Building on these, Claude drafted the statistical analysis plan, developed the retrieval and analysis code and ran it, and drafted and revised parts of the text. The figures and tables were produced by this code, and no generative AI tool was used to create or alter images. A.Y. made every methodological decision and checked the code, its outputs, and the text. ChatGPT 6 (OpenAI), Gemini 4 (Google), and Grok (xAI) were used to check and improve the language of the text and to review drafts of the manuscript. Grok was used in November and December 2026, and its version was not recorded. Analyses added in response to these reviews, or to a simulated review by Claude agents, are labeled post hoc. Large language models also served as coders in the validation of the country assignment and in the classification of records without an abstract, as described in Sections 3.3 and 3.4. The versions of these models are given in Supplementary Text S2 and Table S21. A.Y. checked every reference against the original source. The terms of use of these tools permit publication of the resulting content. The authors take full responsibility for the content of the manuscript.

## Data availability

The journal ledger, the retrieval and analysis code, the article-level derived data, the statistical analysis plan, and the result tables are available at Zenodo (https://doi.org/10.5281/zenodo.25078296). The derived data give the PMID, journal, publication year, and assigned country of each article, the countries of its authors where available, and the iCite values as retrieved, without affiliation strings. Affiliation strings are not redistributed but can be retrieved again from PubMed with the deposited retrieval code. Journal Impact Factor values from Journal Citation Reports are not released because of the provider’s terms of use.

## Acknowledgments

We thank S. Omote, M. Tomita, and M. Owaki (Division of AI Support for Medical Research) and Y. Kawabata and N. Sato (Department of Diagnostic Imaging), Hokkaido University, for their administrative support.

Supplementary Material (Supplementary Text S1 to S5, Tables S1 to S25, and Figs. S1 to S4) is provided as a separate file.

