## Supplemental materials for "The society flagship journal share as an indicator of national publication presence in clinical medicine, 1996–2025"

Corresponding author: Atsushi Yoshida, MD, PhD, Graduate School of Medicine, Hokkaido University, Kita 15, Nishi 7, Kita-ku, Sapporo 060-8638, Japan. Email: atsushi.yoshida@oeic.hokudai.ac.jp


Contents: Supplementary Text S1 to S5 (Validation Tables 1 to 3 in Text S2), Tables S1 to S25, and Figs. S1 to S4. The main text is provided as a separate file. All analysis plans, journal ledgers, code, article-level derived data, and result tables are deposited at Zenodo (https://doi.org/10.5281/zenodo.25078296).

#### Supplementary Text S1. Journal selection protocol

This document records the terminology, evidence, criteria, and decisions of the journal selection so that the journal basket of Section 3.2 of the main text can be reproduced. It corresponds to the journal ledger (Table S2); the full selection protocol, the ledger, and the code that generates it are deposited at Zenodo (https://doi.org/10.5281/zenodo.25078296).

##### *1. Terminology*

1. Clinical specialties. The 24 clinical specialties (Table 2). The grouping follows the division of clinical departments in Japan, and each journal is assigned to only one specialty.

2. Core societies. Societies whose main members are the specialists and researchers of the specialty and that represent the United States, Europe as a whole, or the United Kingdom, or are international. We chose the United States and Europe or the United Kingdom because their large societies represent a country or region as a whole and their official journals publish research from many countries. We used societies from two regions so that the basket would depend less on the societies of one country. Core societies include the general society of a specialty (for example, the American Gastroenterological Association) and the societies of its major constituent subfields (for example, the societies for hepatology and endoscopy in gastroenterology). They also include the research society of a specialty (for example, the Society for Investigative Dermatology). Because the choice of subfields involves the authors' classification, we check its influence through the scenario that excludes the journals added by rule (s_confirmed_only in Table S10) and the leave-one-journal-out sensitivity analysis (Section 7, Fig. 3C, Fig. S4B, Table S11).

3. Society official journals. Journals that a core society designates as its official journal. The legal owner may be the society, a nonprofit corporation established by the society, a society-affiliated foundation, or a contracted publisher (Section 5).

4. Flagship journals. The principal original-article journal held by a core society, in principle one journal per society (the exception is the two journals in infectious diseases, Section 5). Additional journals of the same society, such as sister journals, open access companion journals, and subsidiary journals, are not flagship journals. Open access status itself was not an exclusion criterion.

5. Journal lineages. Sequences of journals of the same society connected by the relationships of the NLM Catalog (Preceding, Succeeding, PrecedingInPart, SucceedingInPart, SplitFrom, and Absorbed). A lineage is the unit counted as one flagship journal across renaming and splits. Where a lineage absorbed another journal, only the issues after the absorption were counted. The absorbed journal was not searched for the years in which it was published independently (for example, European Journal of Surgery and Swiss Surgery, which were absorbed by British Journal of Surgery).

6. Original articles. Records whose PubMed publication type is Journal Article and that carry none of the following 17 publication types. These are Review, Letter, Editorial, Comment, Case Reports, News, Biography, Published Erratum, Retraction of Publication, Retracted Publication, Historical Article, Practice Guideline, Guideline, Meta-Analysis, Systematic Review, Congress, and Consensus Development Conference. The main analysis is further restricted to records with an abstract (Section 3.3 of the main text).

##### *2. Evidence hierarchy and documentation for confirming official journal designation*

To judge ownership and designation as an official journal, we gathered evidence in the following order and recorded the source and the date of verification in the columns of the ledger.

1. E1. The NLM Catalog (esummary and efetch of the nlmcatalog database of the E-utilities). We checked the corporate author, notes such as "Official journal of", the publisher, the MEDLINE coverage, and the relationships to preceding and succeeding titles.

2. E2. The official websites of the society and the journal. We checked statements such as "published on behalf of", "owned by", and "official journal of".

3. E3. Publisher statements, copyright notices (© year, society name), and news reports of acquisitions.

A journal was treated as an official journal when E1 confirmed it as the official journal of a society and E2 and E3 gave no contrary evidence. Verification through E2 or E3 was done for 12 journals, mainly borderline cases, and the URLs and retrieval dates were recorded in the ledger. For the remaining journals, official status was verified using E1 only. For ISSNs, renaming, and MEDLINE coverage, only items whose existence was confirmed in E1 were marked as verified (no item remained unverified). Legal ownership was not a condition of eligibility and was not verified for every journal (Section 5). The NLM Catalog was queried on October 3, 2026 (National Library of Medicine, 2026), and the query URL of each row is recorded in the ledger.

##### *3. Inclusion criteria*

A journal had to meet all four of the following criteria.

1. I1. The journal is designated as an official journal by a core society (definition in Section 1). Journals owned by a foundation or a similar body were classified individually. Classification was based on evidence sources E1 to E3.

2. I2. As a lineage, the journal has been covered by MEDLINE without interruption from January 1996 or earlier (or from the first issue for journals launched after 1996) through 2025. The data were the MEDLINE coverage given by NLM. One exception was allowed and is documented in Section 5 (Clinical Microbiology and Infection, covered by MEDLINE from 2000).

3. I3. Original articles are the main content (the journal is not a review journal, an abstract journal, or a news journal). For each journal, we calculated by year the number of records that meet our definition of original articles divided by the total number of PubMed records. Journals with successive years below 50% were re-examined; the proportion was a trigger for re-examination, not an automatic exclusion criterion.

4. I4. As a lineage, the median annual count of original articles over the covered years, counted as at selection without the abstract requirement and excluding the partial calendar years of launch and renaming, is 50 or more. The average for 2021–2025 is also 50 or more.

The threshold of 50 original articles per year in I4 was a pragmatic minimum for journal volume, met by all 69 lineages under the selection count (evaluated without the abstract requirement; smallest 2021–2025 average: 73 articles in the American Journal of Psychiatry). Within the 1996–2025 print-issue window of the final data, the American Journal of Psychiatry averaged 63.6 records per year in 2021–2025 meeting the publication-type criteria and 49.8 with an abstract. Country-specific counts were assessed after pooling journals and years, with sparse cells flagged by the count thresholds of Supplementary Text S3.

##### *4. Exclusion criteria, renaming, split-off journals, and sister journals*

There are four exclusion criteria.

1. X1. Journals without a designation by a core specialty society were excluded irrespective of publisher. Examples are the Lancet family, the JAMA Network family (owned by the American Medical Association, which is not a specialty society), Nature-branded journals without a society designation, and journals owned solely by a publisher without a statement that they are the official journal of a society. The specialty journals of the BMJ (owned by the British Medical Association) were treated as official journals when they are stated to be the official journal of a specialty society, and as X1 otherwise.

2. X2. Review journals (titles containing Reviews, Trends, Current Opinion, Seminars, or the like, or content that consists mainly of reviews).

3. X3. Abstract, proceedings, and supplement series (including supplement journals that NLM catalogs as separate records).

4. X4. Journals not covered by MEDLINE (a period without MEDLINE coverage does not satisfy I2 even when PubMed has records for it, with the one exception documented in Section 5).

Renaming. Journals linked by the Preceding and Succeeding relationships of NLM were consolidated into one lineage. The ISSNs of the preceding and the succeeding titles are both queried for all years, and duplicates are removed by PMID before counting by year. Articles that appear under both the old and the new ISSN in the year of renaming are therefore not counted twice. Five lineages were renamed within the study period. These are Arthritis & Rheumatism to Arthritis & Rheumatology in 2014 and Journal of Accident and Emergency Medicine to Emergency Medicine Journal in 2001. They also include European Journal of Nuclear Medicine to European Journal of Nuclear Medicine and Molecular Imaging in 2002. The remaining two are British Journal of Obstetrics and Gynaecology to BJOG in 2000 and Journal of Bone and Joint Surgery British Volume to Bone & Joint Journal in 2013.

Split-off journals. Journals linked to a parent journal by the PrecedingInPart, SucceedingInPart, or SplitFrom relationships of NLM were consolidated into the lineage of the parent journal, because their content appeared inside the parent journal before the split. Without consolidation, the article count of the parent journal drops abruptly in the year of the split, which introduces an artificial change into the time series of national shares. The applicable journals are the Spine and Pediatrics journals of the Journal of Neurosurgery (independent from 2004 and 2008), Arthritis Care & Research, and Operative Neurosurgery. Arthritis Care & Research was an independent journal in 1996–2000, formed the odd-numbered volumes of Arthritis & Rheumatism in 2001–2009, and became independent again in 2010. Operative Neurosurgery became independent in 2014 and has been covered by MEDLINE since 2017. A version without consolidation served as a sensitivity analysis (s_no_family in Table S10).

Sister journals (newly launched journals without a split relationship to a parent journal, for example Blood Advances) are not flagship journals. They were therefore not included in the main analysis but were added in a sensitivity analysis. Flagship journals launched after 1996 (Journal of Gastrointestinal Surgery in 1997 and Neuro-Oncology in 1999) satisfy I2 but enter the denominator partway through the period. The main analysis therefore used a fixed basket of the lineages that existed in 1996, and the all-journals version that adds these journals served as a sensitivity analysis (Table S1, s_all_journals in Table S10).

Each journal was assigned to only one specialty. The basis of the assignment is the specialty of the designating society and the Broad Subject Terms of NLM. Journals for which the two disagreed were re-examined (Section 5).

##### *5. Decisions made during the selection process*

When the preliminary basket (24 specialties, 76 ISSNs) was evaluated against the criteria in Sections 3 and 4, 52 lineages met all criteria directly and 17 required closer review regarding official society designation, foundation or publisher ownership, post-1996 launch or sister-journal status, specialty assignment, lineage continuity, or MEDLINE coverage. These cases were resolved as follows.

1. Definition of I1. Eligibility was based on designation as an official journal by a core society rather than on legal ownership. Consequently, we excluded Investigative Radiology, British Journal of Ophthalmology, and Haematologica (whose affiliation with the European Hematology Association had ended) from the main analysis and restored them in a sensitivity analysis (Table S1, s_include_excluded3 in Table S10). We retained Journal of Bone and Joint Surgery American Volume (owned by a nonprofit corporation run by the professional community). We also retained Brain, British Journal of Surgery, and Bone & Joint Journal (the journals of three UK charitable bodies, the Guarantors of Brain, the BJS Foundation, and the British Editorial Society of Bone & Joint Surgery). American Journal of Obstetrics and Gynecology, Annals of Surgery, and British Journal of Anaesthesia (official journals of societies, with the designation verified) were retained as well; their legal ownership, which is not an eligibility condition, was not verified.

2. Journals launched after 1996. The main analysis used a fixed basket of the lineages that existed in 1996 (Section 4).

3. Specialty assignment. Neurosurgery was aligned with its societies, namely Journal of Neurosurgery (American Association of Neurological Surgeons), Neurosurgery (Congress of Neurological Surgeons), and Acta Neurochirurgica (European Association of Neurosurgical Societies). Stroke (American Heart Association) and Neuro-Oncology (Society for Neuro-Oncology), which the preliminary analysis had placed in neurosurgery, were removed from the main analysis. The basket of the preliminary analysis served as a sensitivity analysis (s_preliminary_basket in Table S10).

4. Infectious diseases. The preliminary analysis included one journal, Clinical Microbiology and Infection (European Society of Clinical Microbiology and Infectious Diseases). We added Clinical Infectious Diseases and Journal of Infectious Diseases of the Infectious Diseases Society of America, making three journals; both were included because the society designates both as official journals, the only instance of two flagship journals from one society. Because MEDLINE coverage of Clinical Microbiology and Infection begins in 2000, the lineage does not meet I2 for 1996–1999; however, as the sole European flagship journal of the specialty, it was retained as the single exception to I2, using its PubMed records for 1996–1999.

5. The rule for filling gaps. For each specialty, include the official journal of a core society in the United States and the official journal of a core society in Europe or the United Kingdom, limited to journals covered by MEDLINE continuously since 1996. In the composite specialties (allergy, immunology, and rheumatology, and diabetes and endocrinology), the rule was applied to each constituent subfield. A review of all 24 specialties found gaps matching the rule in six specialties. Of 27 candidate journals, the seven that met the rule were added by rule (Table 1), and the 20 that did not were not added (the reasons are recorded in the ledger). The seven journals added by rule are Acta Neurochirurgica, Clinical Infectious Diseases, Journal of Infectious Diseases, Eye, British Journal of Haematology, Annals of the Rheumatic Diseases, and European Journal of Endocrinology. The lineage of European Journal of Endocrinology includes its

predecessor Acta Endocrinologica. We confirmed the designation as an official journal, continuous MEDLINE coverage since 1996 or earlier, continuous publication of original articles, and at least 50 articles per year. The proportion of original articles was not made a condition of inclusion but is recorded in the ledger and disclosed (Annals of the Rheumatic Diseases has a low proportion of 43.8%). A version without the journals added by rule served as a sensitivity analysis (s_confirmed_only in Table S10).

6. Boundary cases.

(a) Brain is run by the Guarantors of Brain, a charity of neurologists. It was included as a journal run by a body of specialists and not through designation as an official journal by a membership society (an exception to I1).

(b) In general surgery, the journal of the core society in the United States was taken to be Annals of Surgery (American Surgical Association and others). Journal of the American College of Surgeons was therefore a candidate that the rule did not require, and it was not added.

(c) The JAMA Network journals were excluded under X1 because they are published by the American Medical Association rather than a clinical specialty society. Although some titles list regional or sector-specific surgical associations as issuing bodies in the NLM Catalog (for example, JAMA Surgery, formerly Archives of Surgery, lists the New England Surgical Society, the Pacific Coast Surgical Association, and the Association of VA Surgeons), such regional or sector-specific bodies do not meet the definition of a national or international core society in Section 1.

(d) For British Journal of Surgery, the NLM Catalog record states that it is the official journal of the European Society for Surgical Research (from 2010). The record also states that it is specially related to surgical societies of the United Kingdom, the Netherlands, Sweden, and Switzerland. We included the journal on both grounds.

(e) In ophthalmology, the Association for Research in Vision and Ophthalmology was not on the list of candidate societies. Its official journal, Investigative Ophthalmology & Visual Science, has been indexed in MEDLINE since 1977. Under the definition in Section 1, which includes research societies of a specialty among the core societies, this journal could have been a candidate. When it was added to ophthalmology post hoc, Japan's share in ophthalmology changed from 3.56% to 7.34% in 1996–2000 and from 2.21% to 3.82% in 2021–2025. The relative change moved from −38% to −48%. Japan's relative change for the 24 specialties pooled moved from −58.7% to −58.2% (Table S24F).

The effect of the decisions on the selected lineages was assessed by removing one lineage at a time (Table S11). For societies and journals that were never candidates, the addition of Investigative Ophthalmology & Visual Science in (e) is the only assessment.

7. Publication year. Articles were counted in the year of the journal issue. Because PubMed publication-date queries also match electronic publication dates, a PMID retrieved in two consecutive yearly queries was counted in the later year, and records in issues dated 2026 or later were excluded as outside the 1996–2025 study window (Table S24D). In the stored records of the main basket, no record lacked an issue date, and the counted year equaled the issue year for all 560,159 articles of the main analysis.

##### *6. Overlap with external journal lists*

For each lineage in the ledger, we checked whether it appears in two journal lists selected independently by panels of researchers. These are the health sciences journal set of the Nature Index (2023, 64 journals) (Nature Index, 2023) and the Core Clinical Journals of the US National Library of Medicine (final version of 2020, 118 journals). A lineage was counted as overlapping when any one of its journals (including titles before and after renaming and split-off journals) was on the list. Matching used normalized string matching between the NLM title and the list title, and all matches were manually checked. Among the 69 lineages of the main basket, the overlaps were 34 (49%) and 29 (42%), and among the 62 lineages other than the seven rule-based additions they were 31 (50%) and 28 (45%). None of the three journals restored in the sensitivity analysis appeared on either list. Table S3A lists 76 lineages, including those used only in sensitivity analyses. The Core Clinical Journals of NLM have no official 2023 revision, and the NLM listing page directs readers to the archived 2020 version. The 2023 proposal (241 journals) is a recommendation whose adoption was left to NLM, and it is not used in the main text.

##### *7. External specialist review and influence of rule-based additions*

An early draft of the selection protocol included a questionnaire asking specialists at the authors' university medical school to review the selected journals in each specialty. Because respondents from a single institution who are colleagues of the authors would not provide independent external validation—and assembling a multi-institutional international panel was beyond the scope of this study—that survey was not conducted.

Instead, the seven lineages added by the gap-filling rule were retained solely on objective bibliographic verification of official society designation and continuous MEDLINE coverage (Section 5), and their influence was quantified directly. In the pre-specified sensitivity scenario excluding all seven lineages (s_confirmed_only, Table S10), 23 of the 375 CI-based classifications (15 major countries across 24 specialties plus the pooled total) changed, and 10 changed only in the sign of the point estimate. Two of the 23 were pooled classifications—Canada (decrease to no clear change) and the Netherlands (no clear change to increase), both with relative changes near zero—while nine were in infectious diseases and four in hematology, where these lineages are the sole US or European/UK society journals. Under leave-one-journal-out removal of the seven lineages individually, the pooled classification changed only for the Netherlands (from no clear change to increase for four lineages), and 2021–2025 pooled ranks changed in only one instance (France and the Netherlands exchanging fifth and sixth places when British Journal of Haematology was removed).

### Supplementary Text S2. Country assignment rules, unresolved records, and validation of the assignment

This document describes the country assignment procedure of Section 3.4 of the main text, covering the input fields, rule hierarchy, dictionary construction, unresolved records, accuracy validation, and multi-country affiliations. The assignment code and article-level derived data (PMID, journal, publication year, assigned country, author-level countries where available, and retrieved iCite metrics, excluding raw affiliation strings) are deposited at Zenodo (https://doi.org/10.5281/zenodo.25078296).

#### *1. Input*

Country assignment uses only the affiliation strings of the PubMed record. We take all affiliation strings of the first author (the first individual author, excluding corporate authors) and use the country of the first listed institution. Records before 2014 often carry a single affiliation for the whole article, and in that case we treat it as the affiliation of the first author (the coverage of affiliations by author position is in Table S3). We do not read author names, initials, ORCID, or other author identifiers. This avoids errors from author-name disambiguation, which is unnecessary because the unit of analysis is the article.

#### *2. Rules*

The affiliation string is split into institution units at delimiters such as semicolons. If the first institution unit contains an explicit geographic or institutional clue (a country name, state or postal code, or uniquely identifying institution name), its country is assigned; otherwise, subsequent institution units of the first author are examined, after which city-name and email-domain rules are applied across the full affiliation string. Only when the first author has no affiliation or none can be resolved does the program fall back to coauthor affiliations on the same record. In the main analysis, 1.1% of records with an affiliation string (6,151 of 556,879) were assigned from coauthor affiliations and 0.9% (4,974) from a second or later affiliation of the first author. Five categories of clues are applied in the priority order documented in the code:

1. Country names. Names in parentheses or at the end of the string, including country names in the local language (for example, México and Deutschland), abbreviations (for example, UK, USA, and UAE), and spellings with diacritics. Historical country names (for example, Yugoslavia and Czechoslovakia) are kept as the country of the time under the four-letter codes of ISO 3166-3. A column that maps them to the current country is also included in the derived data. Georgia is not used as a country name because it is both a US state and a country, and the country Georgia is identified by its capital, Tbilisi.

2. US state codes, state names, ZIP codes, and AP state abbreviations (for example, Calif. and Tex.), Canadian provinces, and postal codes of the United Kingdom and Europe.

3. Institution names that identify a country uniquely (for example, NHS, INSERM, IRCCS, and Veterans Affairs). For Japan only, the names of Japanese universities and of the 47 prefectures are also used. These lists were added with the analysis of Japan in mind, because truncated affiliations in some journals often lack the country.

4. City names. A core academic-city dictionary maps major research cities—including prominent names with smaller namesakes elsewhere (for example, London, Cambridge, and Paris)—to the country of the primary academic center, whereas the extended place-name dictionary excludes names shared across countries (Section 3).

5. Email domains. Country-code domains (for example, .jp and .uk) and the US domains .edu, .gov, and .mil.

Hong Kong, Macao, and Taiwan are counted separately from mainland China, as recorded in the PubMed affiliations ("Hong Kong, China" is Hong Kong). A version that merges them served as a sensitivity analysis (s_greater_china in Table S10). Articles whose first author's affiliation strings name two or more countries in different institution units (the multi-country flag) are assigned to the first listed country, and a version that excludes them served as a sensitivity analysis (Section 6).

#### *3. Dictionary construction and specific disambiguation rules*

Beyond standard English country names, US/Canadian state and province codes, core institution lists, major academic cities, and country-code email domains, the assignment program incorporates an extended rule set (prefixed "v3:" in Validation Table 1) designed to resolve records whose first-author primary affiliation omits a standard English country name—particularly older European and British records (reducing the unresolved rate in the main analysis to 0.92%, with British journals accounting for 19.8% of unresolved records in 1996–2000). These extended rules cover accent-folded, local-language, abbreviated, and historical country names; 1990s European country-prefixed postal codes (such as D-69120), British postcodes, and AP-style US state abbreviations; and empirically derived dictionaries of country-specific institution names, British cities and counties, and other cities. The extended place-name and institution dictionaries were constructed from 746,000 affiliation strings that already contained an explicit country name by measuring term-country concordance and excluding ambiguous toponyms shared across countries (such as Perth, York, Durham, and Birmingham).

Two specific disambiguation rules prevent systematic country bias. First, US email domains (.edu, .gov, and .mil) are included alongside country-code top-level domains because 349 records in Diabetes Care (2013–2014) list only the corresponding author's email address in the affiliation field; omitting US academic and government domains while resolving country-code domains would selectively drop US records from the denominator (noting that email-only records reflect the corresponding author, who need not be the first author). Second, institution names containing a country name—specifically US hospitals named "Beth Israel"—are excluded from tail-matching country-name rules so that they are not misclassified as Israel (Section 5).

##### *4. Records without an assigned country*

Of the 560,159 articles of the main analysis, 5,129 (0.92%) have no assigned country. They comprise 3,280 records with no affiliation for any author (64%, of which 1,165 have only corporate authors) and 1,849 records that have an affiliation string from which no country can be read. Most of the latter are fragments that begin with "Department of" and break off, containing only a department name, or concatenated strings with missing delimiters. The unresolved rate by specialty and 5-year period ranges from 0.0% to 8.7% and is below 2% in most cells (the full table by journal-year is included in the derived data). The highest rates by journal and 5-year period are Clinical Microbiology and Infection in 1996–2000 (24.4%) and American Journal of Psychiatry in 2011–2015 (24.2%). They are followed by Journal of Neurosurgery in 2011–2015 (19.3%) and American Journal of Respiratory and Critical Care Medicine in 2011–2015 (16.3%). In Journal of Neurosurgery and American Journal of Respiratory and Critical Care Medicine in 2011–2015, the first author is the only author with an affiliation in the PubMed record. Only the first fragment of that affiliation remains. These are gaps in the source data that no rule can repair.

Unresolved records are excluded from the denominator W. Therefore, even if all unresolved records were articles of a single country, the absolute error in that country's share, in percentage points, cannot exceed the unresolved rate of that specialty and period. This bound concerns absolute shares, not relative changes or overtaking years, which can move more when a share is small, and it assumes that the assigned records are correct. For the relative change, we computed the least favorable allocation for the pooled share of Japan (post hoc, Table S24G). Suppose that none of the 682 unresolved articles of 1996–2000 and all of the 735 unresolved articles of 2021–2025 were Japanese. Japan's share would then fall from 7.39% to 3.98%, a relative change of −46% (−59% in the main analysis). This is a limit conditional on the assigned records, the basket, and the definition of an original article, and it is not a confidence interval.

We checked indirectly whether the unresolved records contain many articles of a particular country, using a clue dictionary built independently of the assignment program. The dictionary contains country names in the local language, US state names and abbreviations, the names of states, provinces, and regions in various countries, city names, institution names specific to a country, and .edu and .gov emails. Of the 1,849 unresolved records with an affiliation string, a clue pointing to a single country was found in 289. The observed number by country was compared with the expected number derived from the national shares of the articles with an assigned country in the same specialty and period. Over the whole period, the observed-to-expected ratio was 1.36 for the United States (1.04 after adjustment for the proportion of clues that the dictionary can detect for each country). It was 0.97 for the United Kingdom (1.19 adjusted) and 0.76 for Japan (0.56 adjusted). We then reassigned these records to the clue country and recomputed the early and recent shares. In the 313 cells with sufficient counts among the 15 major countries × 24 specialties, the early share changed by at most 0.35 percentage points and the relative change by at most 13.8 percentage points. The sign of the relative change changed in one cell.

##### *5. Validation of the assignment*

The accuracy of the assignment program was evaluated by three complementary automated checks across the affiliation strings read by the program ((a) to (c)) and two post hoc checks ((d) and (e)), with the sampling frame noted in (f). Because checks (a) to (c) use the same affiliation strings without an external bibliometric database, they are not statistically independent. The validation scripts are distributed with the assignment code so that the same checks can be reproduced on other fields or periods.

**(a) Reassignment with the country name masked.** Among the 556,879 articles of the main analysis with an affiliation string, 481,785 name the country in the first author's first institution. We excluded 29,926 records in which the country name is also part of the institution name and one record that no rule matched. From the remaining 451,858 strings we removed the country name alone and applied the full rule chain again. This estimates the proportion of assignments by each rule other than the country name that agree with the masked country name, with hundreds of thousands of records in total. These rules are the state and postal code, institution name, city name, email domain, later affiliations, and the affiliations of other authors. After masking, the rule-based procedure assigned a country to 96.5% of the records, and the assigned country matched the masked country name in 97.9% (95% confidence interval 97.8 to 97.9%). By rule group, precision was 98 to 100% for the US state and ZIP code, state and province, institution, city, Japanese gazetteer, and country-code e-mail rules. The extended institution, city, and postal code rules were in the same range. Precision was 74% for the rule that relies on the affiliations of other authors, 84% for the rule that uses a later affiliation of the first author, and 69% for AP-style abbreviations of US states. Weighting the rule precisions by how often each rule was actually used in the 74,587 records that were not assigned by the country-name rules (13.4%) gives 95.7% (95.6 to 95.8%). This implies an estimated error of 0.6% in the main analysis as a whole. These figures are approximate for two reasons. Affiliations that omit the country are not distributed like those that name it, and two extended place-name rules (under 0.2% of the records) were selected on these same strings and are therefore evaluated on records also used in rule development.

**(b) Concordance with the country-code domain of the email.** We compared the assigned country with the country of the e-mail domain for 146,710 records. These are records whose first author's own affiliation strings contained exactly one email with a country-code domain and whose country had not been assigned by the email rules. The domains are .jp, .uk, .de, and others, with .edu, .gov, and .mil counted as the United States. The two agreed in 97.0% of the records that named the country, a contextual benchmark for this cue, because e-mail domains include visiting researchers and parent organizations. In the records assigned by rules other than the country name, they agreed in 97.6% (97.3 to 97.9%).

**(c) Double coding of the stratified sample.** A pre-specified stratified random sample of 1,000 records (stratified by period × journal group × rule group) was coded independently by two large language models from different vendors (OpenAI gpt-6-astra and Anthropic Claude Opus, claude-opus-4-7) in place of two human coders. Each model received the English coding manual and only the coder file (PMID, journal, year, the first author's affiliation strings, and up to three coauthor affiliations for reference), without the program's assignment, stratum, or sampling weight, and was run with tools and web search disabled. The two models agreed on 98.7% of records ($\kappa$ 0.984), and one author (A.Y.) adjudicated the 13 disagreements from the affiliation strings after reviewing proposals prepared with Claude Code. Because only disagreements between the two models were manually adjudicated, errors shared by both models would not be detected by this reference alone (addressed in (e)). Initial evaluation on this sample identified a systematic error in four sampled records where US hospital names containing "Beth Israel" were matched to Israel; after excluding that hospital name from the tail-matching rule, design-weighted accuracy on this first sample was 99.3% (95% confidence interval 98.1 to 99.9%), or 99.2% (98.0 to 99.9%) under the strict definition counting records left undetermined by the reference as errors, with $\kappa$ 0.989 (0.974 to 0.997) (Validation Tables 1 to 3; individual model agreements with the reference: 99.8% and 98.9%). Among the 15 remaining errors, those carrying large design weights were either records assigned from coauthor affiliations or one record in which two institutions in a single affiliation field were joined by ", and", causing the trailing country (Taiwan) to be selected instead of the first (United Kingdom) and widening the confidence intervals for Taiwan's precision and the United Kingdom's recall.

**(d) Held-out validation (post hoc).** Because the 99.3% estimate in (c) was recomputed on the sample in which the "Beth Israel" rule error had been detected, an independent second stratified sample of 1,000 records was drawn under the identical design and allocation after excluding the first 1,000 records. It was coded independently under the same protocol by OpenAI gpt-6-astra and Anthropic Claude Opus. The two models agreed on 99.3% of records ($\kappa$ 0.991, 95% confidence interval 0.985 to 0.996), with seven discordant records adjudicated blindly by A.Y. (matching the first model in six records and the second in one). Design-weighted accuracy of the program among records assigned a country by both the program and the reference was 99.88% (99.77 to 99.97%), and 99.78% (99.64 to 99.90%) under the strict definition. Across the 1,000 sampled records, the program assigned a country to 930, the reference also assigned a country to 926 of these, and 913 agreed (compared with 930, 928, and 913 in the first sample; design-weighted estimates differ from unweighted ratios). The 13 observed errors—left uncorrected in the final program—included three European institutions matched to the United States via AP-style state abbreviations, four parenthetical strings misread as country names, and two "Athens, Georgia" strings matched to Greece.

**(e) Human check of model-concordant records (post hoc).** To test for errors shared by both language models, 100 records drawn at random from the 993 model-concordant records in (d) were intermixed in random order with the seven discordant records and coded blindly by A.Y. from the affiliation strings alone under the same instructions. On the 100 concordant records, A.Y. agreed with the two models on 93 (93.0%, exact 95% confidence interval 86.1 to 97.1%) and with the program on 92. Post-scoring review of the seven discrepancies showed that five reflected human rule-application errors (selecting a second-listed institution in three records and coding Hong Kong as mainland China in two), while in the remaining two records both models inferred a country from an organization name containing no toponym whereas both A.Y. and the program left the country undetermined (so neither enters the accuracy denominator). Zero of the 100 records involved both models assigning an erroneous country contradicted by the affiliation string, corresponding to an exact one-sided 95% upper bound of approximately 3% for shared model errors (evaluated by a single human reviewer on the second sample).

**(f) Sampling frame.** Both stratified validation samples in (c) and (d) were drawn prior to excluding 2026 print-issue records returned by 2025 electronic-publication queries (Table S24D); the sampled records, design weights, and validation scores were retained unchanged.

**Validation Table 1. Accuracy by rule group (stratified sample of 1,000 records, design-weighted)**

| Rule group | Sample | Evaluated (program assigned a country and the reference is a country) | Correct | Accuracy % (95% CI) |
| --- | --- | --- | --- | --- |
| Country name as the last segment | 160 | 160 | 159 | 99.3 (98.0 to 100.0) |
| Country name in the last 80 characters | 45 | 45 | 41 | 91.6 (85.5 to 97.6) |
| US state code with ZIP code | 35 | 35 | 35 | 100.0 (≥90.0) |
| Other US state and Canadian province rules | 45 | 45 | 45 | 100.0 (≥92.1) |
| Institution dictionary | 80 | 80 | 80 | 100.0 (≥95.5) |
| Japanese universities and prefectures | 20 | 20 | 20 | 100.0 (≥83.2) |
| City dictionary | 70 | 70 | 69 | 98.8 (96.5 to 100.0) |
| Country-code email domain | 35 | 35 | 34 | 97.7 (93.1 to 100.0) |
| v3: accent-folded, local-language, abbreviated, and historical country names | 45 | 45 | 45 | 100.0 (≥92.1) |
| v3: European country-prefixed and UK postal codes | 25 | 25 | 25 | 100.0 (≥86.3) |
| v3: AP-style US state abbreviations | 30 | 30 | 29 | 93.4 (80.3 to 100.0) |
| v3: country-specific institution names | 50 | 50 | 50 | 100.0 (≥92.9) |
| v3: UK cities and counties | 30 | 30 | 29 | 98.0 (94.0 to 100.0) |
| v3: other cities | 30 | 30 | 30 | 100.0 (≥88.4) |
| v3: .edu, .gov, and .mil email | 25 | 25 | 24 | 99.4 (98.9 to 100.0) |
| Affiliations of other authors | 60 | 58 | 56 | 94.6 (86.6 to 100.0) |
| Unresolved | 70 | 0 | – | – |
| First author with affiliations in two or more countries (first listed) | 70 | 70 | 70 | 100.0 (≥94.9) |
| Second or later affiliation of the first author | 35 | 35 | 35 | 100.0 (≥90.0) |
| Hong Kong, Macao, and Taiwan split from mainland China | 30 | 30 | 30 | 100.0 (≥88.4) |
| Other (country name in parentheses, Georgia) | 10 | 10 | 7 | 68.7 (54.5 to 82.8) |

#### Validation Table 2. Accuracy by period

| Period | Sample | Evaluated | Correct | Accuracy % (95% CI) |
| --- | --- | --- | --- | --- |
| 1996–2003 | 251 | 233 | 231 | 99.9 (99.8 to 100.0) |
| 2004–2013 | 270 | 249 | 247 | 99.997 (99.996 to 99.999) |
| 2014–2025 | 479 | 446 | 435 | 98.0 (94.8 to 99.8) |

#### Validation Table 3. Precision and recall by country (design-weighted)

| Country | TP | FP | FN | Precision % (95% CI) | Recall % (95% CI) |
| --- | --- | --- | --- | --- | --- |
| JP | 33 | 0 | 2 | 100.0 (≥89.4) | 99.9 (99.6 to 100.0) |
| US | 380 | 3 | 17 | 99.97 (99.91 to 100.00) | 99.7 (99.4 to 99.9) |
| CN | 20 | 0 | 1 | 100.0 (≥83.2) | 99.9 (99.7 to 100.0) |
| DE | 48 | 0 | 2 | 100.0 (≥92.6) | 99.96 (99.91 to 100.00) |
| GB | 115 | 4 | 7 | 99.5 (98.4 to 100.0) | 91.3 (72.0 to 99.9) |
| KR | 11 | 0 | 1 | 100.0 (≥71.5) | 99.9 (98.0 to 99.9) |
| IT | 40 | 0 | 1 | 100.0 (≥91.2) | 99.8 (99.4 to 100.0) |
| FR | 28 | 0 | 2 | 100.0 (≥87.7) | 99.7 (99.0 to 100.0) |
| CA | 32 | 1 | 2 | 99.2 (96.6 to 100.0) | 99.6 (98.8 to 100.0) |
| NL | 17 | 0 | 0 | 100.0 (≥80.5) | 100.0 (≥80.5) |
| HK | 32 | 0 | 0 | 100.0 (≥89.1) | 100.0 (≥89.1) |
| TW | 7 | 1 | 2 | 60.6 (5.7 to 100.0) | 98.6 (77.1 to 100.0) |

Record counts (Sample, Evaluated, Correct, TP, FP, FN) are unweighted. Accuracy, precision, and recall are estimated with the sampling weights of the stratified design ($N_h/n_h$). Confidence intervals are percentile intervals from a stratified bootstrap (1,000 replicates for accuracy and 2,000 for precision and recall, with records resampled within strata). Evaluated: the program assigned a country and the reference is a country. The denominators are the evaluated records for accuracy, TP + FP for precision, and TP + FN for recall. For groups with no observed error the bootstrap interval degenerates. The lower limit shown (≥) is a reference bound from an unweighted binomial model, the exact one-sided 97.5% limit for n successes in n records ($100 \times 0.025^{(1/n)}$). It is not a design-based confidence limit for the weighted estimate. Where all observed errors fall in strata with small weights, the bootstrap interval is very narrow (for example, 2004–2013 in Validation Table 2). Such an interval understates the uncertainty, because it does not reflect errors that may exist among the unsampled records of strata with large weights. Estimates below 100% that would round to 100.0 are shown with additional decimals. TP, true positive; FP, false positive; FN, false negative.

**Systematic errors identified during validation.** Two systematic rule behaviors were identified in the stratified validation, of which the first—misclassification of US hospitals containing "Beth Israel" by the tail-matching country-name rule—was corrected prior to generating all final datasets and results (excluding "Beth Israel" altered 387 records in the main analysis, primarily shifting 385 records from Israel to the United States without changing any pooled major-country classification).

The second error—selecting the trailing country when two institutions in different countries are joined by ", and" within a single unsplittable affiliation unit—remains uncorrected in the final data, and its prevalence was quantified post hoc. Across the main analysis, 20,418 records contained ", and" inside the first institution unit of the first author's primary affiliation; assigning each substring separately yielded differing countries in 719 records, in 644 of which the main analysis had assigned the later institution's country (0.12% of all country-assigned articles: 68 in 1996–2003, 163 in 2004–2013, and 413 in 2014–2025). The resulting net bias in total article counts across the 15 major countries was at most 0.18% in magnitude (−214 articles or −0.10% for the United States, +25 or +0.18% for Australia, +31 or +0.15% for Canada, and +17 or +0.06% for Japan).

##### *6. Multi-country affiliations*

We identified 14,912 articles (2.66%) whose first author's affiliation strings named two or more countries in different institution units (the multi-country flag of Section 2). By period, the proportion is 0.07% in 1996–2003, 0.26% in 2004–2013, and 7.24% in 2014–2025. Of the 13,012 such articles in 2015–2025, 29% are records in which the affiliation list of the whole article is attached to the first author as well. These records may reflect a combined list of coauthor affiliations rather than multiple affiliations of the first author personally; the available strings do not reliably distinguish the two situations. In the sensitivity analysis that excludes these articles (s_excl_multicountry in Table S10), we examined the 313 cells with sufficient counts in the main analysis among the 15 major countries × 24 specialties. The median difference in relative change was 2.3 percentage points, and the sign changed in five cells. Kendall's $\tau$ of the country ranks of the recent share had a median across specialties of 0.979 (minimum 0.900).

### Supplementary Text S3. Summary of the statistical analysis plan and post hoc analyses

#### *1. Status of the plan*

The statistical analysis plan for the inferential and structural analyses of Sections 3.5 and 3.6 of the main text was fixed as a written document on October 4, 2026, before those analyses were computed, and is deposited at Zenodo (https://doi.org/10.5281/zenodo.25078296). This document summarizes the pre-specified specifications; analyses added subsequently are listed in Section 6 and are labeled post hoc throughout the main text, figures, and tables.

We disclose what had been examined before the plan was fixed. The study originated from a preliminary analysis of Japan's position in society journals prepared for an internal university briefing, after which the indicator definition, journal selection rules, and general analysis plan were formulated. Prior to freezing the inferential plan, we had examined descriptive recomputations covering the membership of the 15 major countries, Japan's early and recent shares by specialty, the years in which China overtook Japan and other countries, and Japan's relative change across sensitivity scenarios. The abstract requirement for original articles (Section 3.3 of the main text) was adopted when the plan was fixed, after a preliminary audit of publication types had shown Japan's specialty shares under candidate definitions (including a marked difference in gastroenterology); results without the abstract requirement are reported as sensitivity scenario s_D0 (Table S10). Quantities computed for the first time after freezing comprise share-ratio confidence intervals, negative binomial and joinpoint regressions, bootstrap intervals, denominator decompositions, activity indices and clustering, country concentration, period-to-period rank agreement, per-capita output, and systematic cross-scenario comparisons. For continuity with the preliminary analysis, the plan includes change criteria using Japan as an illustrative country (C3, part of C4, and C11 in Section 5) as well as one declared exploratory break model (PH1).

The study is descriptive. It makes no confirmatory claim by hypothesis testing and reports effect sizes with 95% confidence intervals to show precision. The CI-based classifications are not adjusted for multiplicity, and Benjamini-Hochberg q values are reported for the annual trend models as supplementary information. No causal inference is drawn.

#### *2. Data, main analysis set, and notation*

The input is the counts by country × specialty × year built from the article-level derived data (PMID, lineage, print-issue year, and assigned country). The main analysis set is the 560,159 original articles with an abstract in the main basket (Fig. 1B). In the notation, f is the specialty, c the country, and t the year. J is the number of original articles of country c, specialty f, and year t, W is the sum of original articles assigned to a country, U is the number of unresolved articles, and N is W plus U. Sums over a period aggregate J and W separately. The early period E is 1996–2000, the recent period R is 2021–2025, and there are six 5-year periods. Population is SP.POP.TOTL of the World Development Indicators of the World Bank (World Bank, 2026).

#### *3. Outcomes*

The main outcome is the relative change, from the early to the recent period, of the 5-year pooled share $S=J/W$ for the 15 major countries × 24 specialties. The relative change is $RC=S_R/S_E - 1$ and the log ratio is $L=\ln(S_R/S_E)$, with the 95% CI by Katz's log method, $L \pm 1.96\sqrt{(1/J_R - 1/W_R + 1/J_E - 1/W_E)}$. The relative change in percent is $100(S_R/S_E - 1)$, and its CI limits are $100\{\exp(\text{CI limits of } L) - 1\}$. When J is 0 in the early period, the relative change is treated as not estimable. For display, the Haldane-Anscombe correction (0.5 added to J and 1 to W in both periods) gives a value that is drawn with hatching. Cells with J below 10 in the early or the recent period are flagged as sparse and not used for interpretation. The classification is a decrease when the upper limit of the CI is below 0, an increase when the lower limit is above 0, and no clear change otherwise. The CIs of annual shares and 5-year pooled shares are Wilson score intervals. The 24 specialties are pooled with article weighting (the sum of J divided by the sum of W) as the main definition, and the specialty average is a sensitivity definition. These CIs represent article-level variation, treating articles as independent Bernoulli trials. They do not include the systematic errors of journal composition or country assignment. The sensitivity analyses assess dependence on the selected operational choices rather than all such errors.

There are nine secondary outcomes. (S1) Ranks. The competition ranking (one plus the number of countries with strictly more articles) for each specialty × 5-year period and for the 24 specialties pooled, with bootstrap 95% intervals. (S2) The overtaking year (Section 4). (S3) The decomposition $\Delta\log S=\Delta\log J - \Delta\log W$ (Section 3.5 of the main text), including the denominator without China, $W - J_{CN}$, and the classification by $\varphi$, the basket-total component relative to the decline in log share ($\varphi$ can be negative or exceed 1). For pairs with articles in both periods and a negative point estimate of the share change, $\varphi = \Delta\log W/(-\Delta\log S)$. A decline is classified as mainly own decrease when $\varphi \leq 0.5$, as mainly dilution when $0.5 < \varphi < 1$, and as dilution only when $\varphi \geq 1$. These classes are operational labels based on the identity and do not identify causes. (S4) Concentration. $HHI=\Sigma_c S_c^2$ and the effective number of countries, 1/HHI, annually and by 5-year pool, with the change from the early to the recent period split into the contributions of countries (Fig. S2, Table S9). (S5) Agreement between consecutive 5-year periods. The Spearman correlation of country ranks between consecutive 5-year periods, for the countries with at least 10 articles in either period (main) and for the 15 major countries (secondary). (S6) Annual original articles per million population, $10^6 \times \Sigma J / \Sigma P$, where the sums over the years of the period are of the article counts and of the annual populations (person-years) (Fig. S3). (S7) Annual trends (Section 4, Table S6). (S8) Joinpoint regression (Section 4, Table S6). (S9) The activity index, the RSI, and hierarchical clustering (Section 4, Fig. S1, Table S9).

The rule for the 15 major countries is the 15 countries with the most original articles (assigned to a country) summed over the 24 specialties in 1996–2025 in the main analysis, with ties broken by ISO code order. In the sensitivity scenarios, the countries compared are fixed to these 15, and the membership of the top 15 in each scenario is reported separately (C1 in Section 5).

##### *4. Statistical methods*

1. Annual trends. The series are the 15 major countries × 24 specialties (360 series) and the 24-specialty pool of each country (15 series). We fit the negative binomial regression $J_{cft} \sim NB2(\mu, \alpha)$ with $\log \mu = \beta_0 + \beta_1(t - 2010.5) + \log W_{ft}$ (offset). Here $\exp(\beta_1)$ is the annual rate ratio of the share. The model is fitted by maximum likelihood in statsmodels (NB2 parameterization with variance $\mu + \alpha\mu^2$, Poisson estimates as starting values, BFGS with Newton and Nelder–Mead as fallbacks, at most 2,000 iterations). Series that do not converge, or whose estimate of $\alpha$ lies on the Poisson boundary, are fitted by a quasi-Poisson model (scale corrected by Pearson $\chi^2$), and this is recorded in the method column. Series whose sum of J over the period is below 30 are not fitted. The sensitivity model is quasi-binomial logistic regression. The p values and the Benjamini-Hochberg q values are reported as supporting information and are not used as the basis of conclusions. The adjustment was applied to the 358 fitted country-specialty series, because two sparse series were not fitted. The models do not account for serial correlation of the annual residuals.

2. Differences in slopes. For the 24 values of $\beta_1$ of each country and the 15 values of $\beta_1$ of each specialty, we compute Cochran's Q, $I^2$, and the DerSimonian-Laird $\tau^2$ (Table S6 reports its square root $\tau$). For the comparison of Japan with each country (Table S6C), the difference of the two log rate ratios from the separately fitted models was tested with the standard error $\sqrt{(SE_1^2 + SE_2^2)}$, which ignores the covariance induced by the shared denominator (the basket total).

3. Joinpoint regression. A series is eligible when its sum of J is 50 or more and J is 1 or more in at least 20 years. A continuous piecewise linear function is fitted by a Poisson GLM (log link, offset log W), with $k=0$, 1, or 2 joinpoints. Candidate joinpoints are the integer years 1999–2022 (at least four points per segment and at least three years between joinpoints). The positions are chosen by exhaustive search for the minimum deviance, and k is chosen by the quasi-BIC $D_k/\hat{c} + (2 + 2k) \ln n$, where $D_k$ is the deviance of the best model with k joinpoints, n is the number of years (30), and $\hat{c} = \max(1, \text{Pearson } \chi^2/(n - 6))$ is the dispersion of the two-joinpoint model. Table S6 reports the joinpoint years and the average annual percent change (AAPC) over 1996–2025; segment-specific annual percent changes (APCs) with conditional 95% CIs are included in the deposited results. No specific year is tested as a hypothesis in the main analysis.

4. Activity index and clustering. $AI=(J_{cf}/J_{c\cdot})/(W_f/W_{\cdot\cdot})$ and $RSI=(AI - 1)/(AI + 1)$. The RSI vectors (24 dimensions) of the 15 major countries are clustered by Ward's method (Euclidean distance) for the early and the recent period separately, with average linkage (distance 1 − Pearson correlation) as a sensitivity method. The number of clusters k is the value from 2 to 6 with the largest mean silhouette width. Stability is assessed by recomputing the RSI in each bootstrap replicate and partitioning with the same procedure and the same k. We report the median and 95% interval of the adjusted Rand index against the observed partition and pairwise co-clustering proportions across replicates. The persistence of profiles is the Pearson correlation between the early and the recent RSI vectors of each country.

5. Overtaking year. The pairs are China against each of the other 14 major countries (main). As a secondary analysis, for each country that Japan exceeded in the 3-year total of 1996–1998, we report the year in which that country overtook Japan. The year of sustained overtaking is the end year of the first 3-year window in which one country's 3-year moving sum exceeds the other's and remains higher in every window through 2025. Single-year and 5-year period versions are also given. When both 3-year moving sums are below 10 at the time of overtaking, the low_count flag is set. We report the bootstrap 95% interval and the proportion of replicates in which sustained overtaking had occurred by 2025 (Fig. 5B, Table S7).

6. Bootstrap. We use the article-level Poisson bootstrap. Giving each article an independent Poisson(1) weight in each replicate is equivalent to the cell counts being independently Poisson(J), so replicates are generated directly from the cell counts. The number of replicates is 2,000 for the main analysis and 1,000 for the sensitivity scenarios, and intervals use the percentile method (inverse-CDF percentiles for integer-valued statistics such as ranks and overtaking years). The bootstrap is used for ranks, overtaking years, $\varphi$ and its classification, HHI, Spearman correlations, and the stability of the RSI and the clusters. Because replicates treat articles as independent, the intervals reflect article-level variation and do not incorporate between-journal variation.

7. Population. SP.POP.TOTL is retrieved from the World Bank API for all countries and 1996–2025

(the only use of the network in the analysis). Missing years are filled with the latest available value and flagged. Per-capita estimates were not calculated for Taiwan because population data were unavailable in the WDI series used.

8. Software. Python 3.12.10, pandas 2.2.3, numpy 2.1.3, scipy 1.15.2, statsmodels 0.14.4, scikit-learn 1.5.2, and matplotlib 3.9.4.

##### *5. Sensitivity scenarios, definition variants, and criteria for change*

There are nine data scenarios (Table S10). Two concern article eligibility or publication-year assignment, namely s_D0 (regardless of whether an abstract exists) and s_epub_year (duplicate PMIDs counted in the online publication year). Five concern the journal set. They are s_all_journals (the all-journals version including lineages launched after 1996), s_include_excluded3 (the three journals excluded by criterion I1 restored), and s_preliminary_basket (the basket of the preliminary analysis, with Stroke and Neuro-Oncology in neurosurgery). The other two are s_confirmed_only (without the seven journals added by rule) and s_no_family (split-off journals not consolidated into the parent journal). Two concern country assignment, namely s_greater_china (mainland China, Hong Kong, Macao, and Taiwan merged) and s_excl_multicountry (articles whose first author has multi-country affiliations excluded). There are four definition variants, computed on the data of the main analysis for the main outcome only. They are d_mean_annual (the mean of annual shares instead of the 5-year pool) and d_recent_2020_2024 (the recent period replaced by 2020–2024, to assess sensitivity to the recent publication window). The other two are d_unresolved_in_denominator (unresolved records included in the denominator, $S=J/N$) and d_field_mean (the specialty average instead of the 24-specialty pool).

Four kinds of change are distinguished in the tables and the text: the observed relative change (point estimate); the CI-based classification (increase, decrease, or no clear change, with not estimable for cells without an early article); a sign-only change (classification unchanged, sign of the point estimate changed); and the decomposition class (dilution only, mainly dilution, mainly own decrease, or share increased, from point estimates). The conclusions compared across scenarios, and the criteria for counting a change, were fixed in advance. C1 is a change in the set of the 15 major countries. C2 is a change in the classification of the relative change (decrease, increase, or no clear change) or in the sign of the point estimate (major country × specialty). C3 is a change, for Japan's change in each specialty, in a classification with three decline-magnitude categories (declines of less than 35%, 35% to 60%, and more than 60%) and a separate increase category (positive point estimate). C4 is a change in the recent rank (any change for Japan, a change of two or more places for other countries, or a change of the top country in a specialty). C5 is a change in whether China's sustained overtaking had occurred by 2025, or a shift of the year by three or more years. C6 is a change in the four-way classification of the decomposition. C7 is a change in the direction of the change in concentration or in its classification by the bootstrap interval (specialty and overall). C8 is a change in the classification of the rate ratio of the annual trend. C9 is an adjusted Rand index below 1 for the cluster partition of specialty profiles. C10 is a change of two or more places in the per capita rank (recent period). C11 is a change in the number of joinpoints of Japan's 24-specialty pool or a shift of a position by three or more years. The counts by scenario are given in Table S10.

##### *6. Post hoc analyses and implementation notes*

Analyses added after the statistical analysis plan was fixed—labeled post hoc in the main text, figures, and tables—are grouped below by methodological purpose.

1. Basket and journal-level sensitivity checks: leave-one-journal-out removal of each of the 69 main-basket lineages for the 24-specialty pool of the 15 major countries and within specialty for Japan, China, and the United States (Fig. 3C, Fig. S4B, Table S11); addition of the five leading general medical journals (New England Journal of Medicine, The Lancet, JAMA, BMJ, and Annals of Internal Medicine, retrieved October 9, 2026) as a 25th specialty (Table S19); and addition of Investigative Ophthalmology & Visual Science to ophthalmology (Supplementary Text S1, Section 5; Table S24F).

2. Society home-region stratification: recomputation of pooled shares and 30-year relative changes of the 15 major countries separately within the 39 lineages of US societies and the 29 lineages of European or UK societies (Table S14).

3. Temporal stability, split-half reliability, and fixed specialty weights: intraclass correlation across the six 5-year pools and Spearman–Brown split-half reliability across lineage partitions within specialties (Table S17); pairwise Spearman rank correlations across all 5-year pools (Table S24A, B); and recomputation of 2021–2025 pooled shares standardized to the 1996–2000 specialty composition (Table S24C).

4. Additional interval, decomposition, and break summaries: exact Poisson 95% CIs (Garwood's method) for per-capita output in 2021–2025 (Fig. S3B); denominator decomposition excluding China's articles and China's share of basket growth ($\Delta J\_CN/\Delta W$) in expanding specialties (Table S8); and a quasi-Poisson model with a break fixed at 2004 for Japan (PH1, declared exploratory in the plan; Table S6D).

5. Print-issue study window and issue-date verification: exclusion of records placed in print issues dated 2026 or later that were returned by 2025 electronic-publication queries (removing 4,574 records from the main basket, including 3,228 with an abstract, yielding the final 560,159 main-analysis articles; Table S24D), together with verification that no

stored main-basket record lacked an issue date and that the counted year equaled the print-issue year for all 560,159 main-analysis articles.

6. Recent-window indexing and abstract sensitivity: examination of MEDLINE indexing status and abstract availability across recent years, comparison of 2021–2023 against 2024–2025, and replacement of the 2021–2025 window by 2021–2023 (Table S18, Table S24E).

7. Article-definition sensitivity and publication-type composition: rule-based classification (research-like, non-research, undetermined) of records without an abstract, recomputation of basket totals and major-country shares under four article definitions, and dual-LLM evaluation of a stratified sample of 600 abstractless records (595 within the 1996–2025 print-issue window; Table S21); plus country-level proportions of randomized controlled trials, any clinical trial, multicenter studies, observational studies, and comparative studies and their rank correlation with the top-RCR-to-SFJ share ratio (Table S15).

8. Automated, held-out, and human validation of country assignment: evaluation of assignment accuracy via masked-country reassignment (451,858 records), email-domain concordance (146,710 records), and adjudicated dual-LLM coding of the pre-specified 1,000-record stratified sample; exclusion of "Beth Israel" from tail-matching country rules prior to final analysis; quantification of the residual ", and" multi-institution error (644 records, 0.12%); held-out dual-LLM validation on a second 1,000-record stratified sample; and blind human coding of 100 model-concordant records (Supplementary Text S2, Section 5).

9. Unresolved-record bound and author-position shares: least favorable allocation bound of unassigned records for Japan's pooled relative change (Supplementary Text S2, Section 4; Table S24G), and tabulation of 2015–2025 pooled major-country shares under first-author, last-author, and fractional counting on the common high-coverage set (Table S23).

10. External benchmark comparison: comparison of first-author country shares in AJR and Radiology for 2001–2010 against the manual survey of Lim et al. (2012) (Section 4.2 of the main text).

11. Citation relative-change agreement, journal discrimination, and permutation null: rank correlation between SFJ and top-RCR relative changes (1996–2000 to 2016–2020), cell-size associations, and decile risk ratios and AUCs of journal-level metrics (leave-one-out RCR and 2025 JIF) for top-RCR status (Table S16); plus a 1,000-replicate within-specialty-and-year permutation null quantifying the correlation and country ratios expected solely from shared article counts (Table S22).

12. Citation comparison in the JIF-top basket and combined union: extension of the iCite RCR comparison (retrieved October 9, 2026 for the 70 non-overlapping JIF-top journals) to the JIF-top basket and the union of the SFJ and JIF-top baskets (Table S20).

13. Specialty citation levels: descriptive tabulation of mean and median annual citation rates across the 24 clinical specialties for the 499,966 main-analysis articles published in 1996–2021 (Table S25).

Additions for display only, which are not new estimates, are Fig. 6D (the scatter of $\Delta \log J$ against $\Delta \log W$ with the classification boundaries) and the rule by which the three countries shown in Fig. 6B were chosen.

Implementation notes: Series in which the negative binomial dispersion estimate $\alpha$ lay on the Poisson boundary were fitted by quasi-Poisson regression as planned without flooring the dispersion scale at 1 (for countries with a large share, counts behave nearly binomially and exhibit sub-Poisson variance). In the joinpoint grid search, candidate breaks for which model fitting diverged (such as segments containing exclusively zero counts) were omitted. For sensitivity criteria C2 and C7, changes in CI-based classification and sign-only changes in point estimates (with classification unchanged) are reported separately in Table S10 and the text.

### Supplementary Text S4. Analysis plan for the comparison with citation-based indicators and results of the article-level analysis

#### *1. Freezing of the plan*

The analysis plan for the citation comparison of Section 3.7 of the main text was fixed on October 4, 2026, before any data were retrieved from NIH iCite, and is deposited at Zenodo (https://doi.org/10.5281/zenodo.25078296). Before the plan was fixed, country, specialty, and annual results for the SFJ share (including the 15 major countries) were known, whereas no citation metrics by country or specialty had been examined. Decision rules depending on post-retrieval coverage and missing RCR distributions were specified in advance (Sections 2 and 3). The comparison is descriptive, without multiplicity adjustment, and does not treat either indicator as a gold standard.

#### *2. iCite fields, retrieval, and coverage*

From the NIH iCite API, we retrieved by PMID the Relative Citation Ratio (RCR), NIH percentile, publication year, provisional flag, and related citation fields (Hutchins et al., 2016). The RCR divides an article's annual citation rate (counting citations from PubMed-indexed literature) by the expected rate of its co-citation field, normalized to a median of 1.0 among NIH-funded articles, and the NIH percentile expresses its rank within that reference distribution. Data were retrieved via the API on October 4, 2026 (corresponding to the 2026-08 monthly iCite snapshot) and are included in the deposited derived data. Across all 656,078 records in the main and sensitivity baskets within the 1996–2025 print-issue window (including records without an abstract), 656,076 matched an iCite record; the two unmatched PMIDs were from 2025. Throughout this study, articles are indexed by their print-issue year rather than the year field returned by iCite. Under the pre-specified rule flagging specialty × year cells with below 80% RCR availability as low_coverage, only 22 cells—all in 2025—were flagged, leaving both the primary comparison (1996–2021) and the sensitivity comparison (1996–2023) unaffected. RCR values from 2022 onward may be provisional.

#### *3. Definition of top-RCR articles*

In the primary definition, the $n$ articles with an RCR in the cell of specialty $f$ and publication year $t$ are sorted in descending order of RCR. The ranking uses all such articles of the cell, whether or not a country is assigned, while articles lacking an RCR are excluded. Top-RCR weights are assigned to the highest-ranked $k=0.1n$ articles, the top tenth of the cell, with fractional allocation at ties (Waltman & Schreiber, 2013). The pre-specified plan refers to this group as "top 10%", whereas this manuscript calls these articles top-RCR articles to distinguish within-basket RCR deciles from conventional field-wide top-10% cited articles. Let $g_i$ be the number of articles whose RCR is strictly greater than that of article $i$, and $e_i$ the number of articles with an equal RCR (including article $i$). The weight is $w_i=\min(1, \max(0, (k - g_i)/e_i))$. In each cell, the weights sum to exactly $k$. The binary flag ($g_i < k$), which includes all articles tied at the cutoff, is used for agreement between the two definitions, decile proportions, $\eta^2$, and AUC (so the binary proportion can slightly exceed 10%), whereas fractional weights are used for national shares.

The secondary definition is an NIH percentile of 90 or higher. Agreement between the two definitions is evaluated using percent agreement, Cohen's kappa, and the Jaccard coefficient from the 2×2 table, overall, by specialty, and by 5-year period (percent agreement and kappa in Table S12; Jaccard coefficients in the deposited results). The primary comparison covers articles published through 2021 (499,966 articles), and the sensitivity analysis covers articles published through 2023.

#### *4. Country × specialty shares, rank correlation, and ratio*

For period $P$, specialty $f$, and country $c$, among the articles assigned to a country, let $J$ be the number of articles of country $c$, $W$ their sum, $a$ the sum of the top-RCR weights of country $c$, and $T$ their sum. The ranking of Section 3 uses all articles of the cell, whereas these shares use the country-assigned articles, so $T/W$ is close to but not exactly 0.1. The SFJ share is $S=J/W$ and the top-RCR share is $S^{top}=a/T$, each with a Wilson 95% CI (for $a/T$ an approximation that treats the fractional weights as counts). The ratio $R=S^{top}/S$ equals the probability that an article of country $c$ is a top-RCR article divided by the overall probability. The 95% CI of $R$ is by the delta method on the log scale. For the primary definition, both the Wilson and the delta-method intervals treat the fractional top-RCR weights as counts and are approximations. The effect of this approximation on interval coverage was not evaluated. Because the top-RCR articles are nested within the full article set ($a$ within $J$ and $T$ within $W$), which induces covariance between the two shares, $\mathrm{Var}(\ln R) \approx 1/a - 1/J + 1/T - 1/W - 2(1 - a/J)/T$. When $a$ is 0, 0.5 is added to $a$ and 1 to $J$, and the cell is flagged. Cells with $a$ below 10 or $J$ below 30 are flagged as sparse and not used for interpretation (open symbols in Fig. 4A). The cells are the 15 major countries × 24 specialties × 5-year periods, the 24 specialties pooled (article weighted), and the full period. Rank agreement is given by Spearman's $\rho$ and Kendall's $\tau_b$ between $S$ and $S^{top}$ for the 15 major countries in each specialty, together with the overlap of the top five countries and the maximum rank difference. We also give $\rho$ over the 360 cells pooled (95% CI by Fisher's z, which treats the cells as independent although they include repeated countries and within-specialty sum constraints, so the interval is descriptive). The same tables are produced for the secondary definition.

#### *5. Journal-level gradient*

We assess, with journal-year metrics, the association between journal-level citation metrics and article-level top-RCR status in this retrospective data set. The analyses do not evaluate prediction from information available at submission. The primary metric is the leave-one-out mean RCR of the same journal-year (omitting the article itself to avoid circularity). Secondary metrics are the median RCR of the journal-year and the mean RCR of the same journal over the preceding two years (included in the deposited results). Within each specialty, the percentile rank of the metric attached to each article is divided into deciles; because leave-one-out means differ slightly across articles within a journal-year, articles from the same journal-year can span adjacent deciles. The proportion of top-RCR articles per decile (Wilson CI) is reported by specialty and for the 24 specialties pooled (Fig. 4C). Variance explained by journal grouping is quantified via $\eta^2$ for binary top-RCR status across journal-year, journal, and specialty × year (near 0 by construction, shown as a reference), alongside the intraclass correlation, a McFadden-type likelihood ratio index, and the proportion of variance in $\ln(\mathrm{RCR} + 0.01)$ explained by journal-year (included in the deposited results). Values are naturally constrained in specialties containing only two lineages. As permitted by the pre-specified plan for one external journal-level benchmark, the 2025 JIF (JCR Year 2025, 2026 release) was evaluated alongside the RCR-based metrics (Table S12); individual JIF values are not reproduced under the provider's terms of use.

##### *6. Summaries added post hoc*

The following three summaries were not in the plan and are labeled post hoc. (1) For each country, the number of specialties in which the 95% CI of the ratio R lies below 1, lies above 1, or includes 1. (2) For each specialty, the standard deviation of log2 R across the major countries (specialties with large divergence). (3) A version in which the JIF deciles are cut over all specialties rather than within each specialty (Table S12).

##### *7. Results of the article-level analysis*

The analysis of this section was pre-specified, but it does not test the national indicator directly, so its results are given here (Section 4.3 of the main text states only the main points). This analysis examined the association between journal-level citation metrics and the top-RCR status of individual articles (Fig. 4C). Under the primary definition, the top-RCR proportion increased from 4.5% in the lowest within-specialty decile to 14.5% in the highest decile of the leave-one-out journal-year mean RCR. Journal-year grouping accounted for 2.6% of the variance in binary top-RCR status ($\eta^2$ 0.026), and journal grouping for 1.9%. In post hoc summaries, the ratio of the proportions in the highest and lowest deciles was 3.2 (95% CI 3.1–3.4). The post hoc AUC, which pooled articles across specialties and used the raw leave-one-out journal-year mean RCR as the score, was 0.60 (Table S16). These results describe differences in group-level proportions alongside substantial variation among individual articles.

The magnitude and pattern of the association varied with the definition of top-RCR articles, the journal metric, and the article set. Under the secondary definition, which uses the NIH-funded reference distribution, 17.4% of articles were classified as top-RCR articles, compared with 10.1% under the primary binary definition. The two definitions agreed for 92% of the articles ($\kappa$ 0.67). Journal-year grouping accounted for 8.2% of the variance in the secondary outcome, and the post hoc AUC was 0.70 (Tables S12 and S16). With the JIF (the 2025 JIF from the 2026 release of the JCR) as the journal metric, the proportions under the primary definition were non-monotonic across deciles. They were 7.4% in the lowest decile and 5.5% in the highest (Table S12D). In a post hoc analysis, we repeated the comparison in the union of the SFJ and JIF-top baskets, comprising 680,784 article records counted once per specialty across 140 journal units. Journal-year grouping then accounted for 4.2% of the variance under the primary definition, and the AUC was 0.62 (Table S20). These retrospective associations do not evaluate prediction from the information available at submission.

### Supplementary Text S5. Construction of the JIF-top basket and plan for its comparison with the SFJ basket

#### *1. Mapping of JCR categories to specialties*

The 21 categories of the Science Citation Index Expanded in JCR Year 2025 of the Journal Citation Reports (JCR, the 2026 release reporting the 2025 JIF) were mapped to the 24 clinical specialties: Allergy, Rheumatology, Anesthesiology, Cardiac & Cardiovascular Systems, Dermatology, Endocrinology & Metabolism, Radiology Nuclear Medicine & Medical Imaging, Emergency Medicine, Gastroenterology & Hepatology, Hematology, Infectious Diseases, Urology & Nephrology, Clinical Neurology, Surgery, Obstetrics & Gynecology, Oncology, Ophthalmology, Orthopedics, Pediatrics, Psychiatry, and Respiratory System. Where multiple specialties share a JCR category (diagnostic radiology, nuclear medicine, and radiation oncology; nephrology and urology; neurology and neurosurgery; surgery and neurosurgery; medical oncology and radiation oncology), journals were assigned using the Broad Subject Terms of the NLM Catalog. The mapping table is deposited at Zenodo (https://doi.org/10.5281/zenodo.25078296). Category journal lists (including JIF, JCI, 5-year JIF, Citable Items, % of Articles in Citable Items, and Total Articles) were exported from JCR via institutional subscription on October 4, 2026 and processed programmatically.

#### *2. Selection rules*

1. R1 population. For each specialty, the union of the journals of the corresponding categories (deduplicated by ISSN).

2. R2 restriction to a specialty. Shared categories are restricted or excluded by Broad Subject Terms.

3. R3 exclusion. (a) Journals that consist mainly of reviews (title pattern, JCR % of Articles in Citable Items below 50, or a PubMed proportion of original articles below 50%). (b) Journals with fewer than 50 original articles per year (JCR Total Articles or the PubMed average of original articles for 2022–2024). (c) Journals not covered by MEDLINE. (d) Items that are not journals.

4. R4 ranking metric. The 2025 JIF (JCR Year 2025), with ties broken by JCI and then by the 5-year JIF.

5. R5 selection. The top five journals.

6. R6 overlap. Matched by ISSN with the ledger of the SFJ basket, recording same specialty, other specialty, or none.

7. R7 time point. The basket defined by the 2025 JIF is applied to the whole period 1996–2025.

MEDLINE coverage and Broad Subject Terms were queried in the NLM Catalog, and article counts in PubMed, through the E-utilities, and the results and URLs of the 636 queries were recorded. Candidates were evaluated in rank order, and candidates down to rank 15 were kept in the audit table after the five journals had been determined (662 rows, with the decision and the reason for exclusion recorded for every candidate).

#### *3. Decision against discretionary journal exclusions*

No discretionary exclusions were applied beyond rules R1 to R7. Basic-science journals, engineering and physics journals, journals assigned to two specialties, and national-society journals were retained whenever they met R1 to R7, so that the basket reflects the journals that actually rank highest by JIF under fixed bibliographic rules (noted among the limitations in Section 5; Fig. S4A).

#### *4. Retrieval and processing*

The selection yielded 120 rows (24 specialties × 5 journals) and 117 journals. Three journals (JACC Cardiovascular Imaging, Circulation Research, and World Journal of Emergency Surgery) were assigned to two specialties. Of the rows, 46 overlap with the main analysis of the SFJ basket in the same specialty, one is Neuro-Oncology (a society journal used only in a sensitivity analysis), and the remaining 70 journals (73 rows) were newly retrieved from PubMed. Retrieval used the same year and publication-type criteria as the main analysis (Journal Article, with the exclusion of 17 publication types), year by year from 1996 to 2025. The print and electronic ISSNs were joined by OR, whereas the main analysis used one ISSN per title record (Table S2). In the JIF-top basket, predecessor journals before renaming are not followed and split-off journals are not consolidated. Because R7 applies the journals of the 2025 basket to the whole period, only the ISSNs of the current journal titles are used. Years before the start year of publication given by NLM were not queried. Retrieval was done on October 4, 2026. All 1,524 journal-years were retrieved completely (the PubMed count at retrieval matched the saved count), giving 262,923 original articles.

Processing matched the main analysis: exclusion of the 17 publication types, deduplication of PMIDs appearing across consecutive yearly queries of the same journal (retained in the later year), exclusion of records in print issues dated 2026 or later, restriction to records with an abstract, country assignment from the first listed affiliation of the first author, and separation of Hong Kong, Macao, and Taiwan from mainland China. Within each specialty, each PMID is counted once; articles in journals assigned to two specialties enter each specialty separately but are counted once in the 24-specialty pool. Applying this parsing and assignment pipeline to the cached records of the 47 overlapping society journals reproduced their article-level derived data identically.

The plan for comparing the JIF-top and SFJ baskets was fixed on October 4, 2026, before any national shares in the JIF-top basket were computed, is deposited at Zenodo (https://doi.org/10.5281/zenodo.25078296), and was not altered after freezing. Pre-specified measures comprise national shares in each basket (Wilson CI), share differences (Newcombe's method), share ratios (Katz's log method), relative-change comparisons (log-ratio differences, 3 × 3 classification cross-tabulation, and Spearman correlation), rank agreement (Spearman, Kendall, and top-five overlap), annual share trajectories for three illustrative countries, and China's sustained overtaking years (Fig. 3D, Fig. S4A, Table S13). Because overlapping journals contribute articles to both baskets, confidence intervals for between-basket differences and ratios rely on an independence approximation and do not account for overlap-induced covariance. Prespecified comparison scenarios comprise the full comparison (all 120 JIF-top rows versus the main SFJ basket), the non-overlapping comparison (journals unique to the JIF-top basket versus lineages unique to the SFJ basket), and two sensitivity variants (replacing overlapping JIF-top titles with their full SFJ lineages, and restricting the JIF-top basket to journals launched in or before 1996).

The rule for specialties whose early JIF-top basket is small was also fixed in advance. A specialty was flagged as having a small early basket (if_early_small) in either of two cases. Fewer than three JIF-top journals have original articles in 1996–2000, or the early number of original articles assigned to a country is below 500. For such a specialty, the early shares and the relative changes are shown in the tables as reference values but are excluded from the counts and correlations in the main text. The recent and full-period shares are not subject to the rule. In the main comparison, seven specialties met the rule (diabetes and endocrinology, infectious diseases, neurology, medical oncology, ophthalmology, pediatrics, and radiation oncology). The relative change of the 24-specialty pool was computed in two ways, over all specialties and over the remaining 17 specialties, and the latter is used in the main text.

##### *5. Limitations*

1. The journals ranked by the 2025 JIF were applied retrospectively to 1996, so the comparison is with an alternative operational basket rather than a pure test of the selection criterion. The set of top journals changes over 30 years. A basket at the start of the period (for example, from the 1999 edition of JCR) was not built.

2. Many journals began publication after the start of the study period. Of the 70 newly retrieved journals, 42 started publication after 1996, and only 73 of the 117 journals have original articles in 1996–2000. The early comparison is affected by the change in composition.

3. Predecessor journals are not followed. Under the current-title-only retrieval rule, predecessor-title articles were not counted before a journal's renaming (for example, Arthritis & Rheumatology from 2014). In the sensitivity version that replaces the overlapping journals by the SFJ lineage, the pooled conclusions did not change. Whether the non-overlapping journals were renamed was not examined.

4. Basic-science journals, engineering journals, journals in two specialties, and national society journals are included by the rules (Section 3).

5. Missing affiliations. IEEE Transactions on Medical Imaging has no affiliations in its PubMed records from 2016 onward, so its records contribute little or nothing to the country-assigned denominator in those years. Neurosurgical Focus also has 8.5% of records without an affiliation. Some Lancet family journals have a low proportion of records with an abstract (37% to 44%), so the definition restricted to records with an abstract yields few original articles for them.

6. The CIs are an independence approximation that ignores the sharing of articles by the overlapping journals and represent article-level variation only. No adjustment for multiplicity is made.

7. The JCR values (JIF and others) are not given in the result files or in this supplementary text because of the provider's terms of use. Only the journal titles, ISSNs, and selection ranks are published (Table S13).

#### References (Supplementary Text)


Hutchins, B. I., Yuan, X., Anderson, J. M., & Santangelo, G. M. (2016). Relative Citation Ratio (RCR): A New Metric That Uses Citation Rates to Measure Influence at the Article Level. *PLOS Biology*, *14*(9), e1002541. https://doi.org/10.1371/journal.pbio.1002541

Lim, K. J., Yoon, D. Y., Yun, E. J., Seo, Y. L., Baek, S., Gu, D. H., Yoon, S. J., Han, A., Ku, Y. J., & Kim, S. S. (2012). Characteristics and trends of radiology research: a survey of original articles published in AJR and Radiology between 2001 and 2010. *Radiology*, *264*(3), 796–802. https://doi.org/10.1148/radiol.12111976

National Library of Medicine. (2026). *NLM Catalog* [Database. Records retrieved through the E-utilities API on October 3, 2026]. https://www.ncbi.nlm.nih.gov/nlmcatalog/

Nature Index. (2023). *Health sciences added to the Nature Index* [News article listing the 64 newly added health-science journals, June 15, 2023]. https://www.nature.com/nature-index/news/health-sciences-added-to-nature-index

Waltman, L., & Schreiber, M. (2013). On the calculation of percentile-based bibliometric indicators. *Journal of the American Society for Information Science and Technology*, *64*(2), 372–379. https://doi.org/10.1002/asi.22775

World Bank. (2026). *Population, total (SP.POP.TOTL), World Development Indicators* [Data set, last updated July 13, 2026. Retrieved through the World Bank API on October 4, 2026]. https://data.worldbank.org/indicator/SP.POP.TOTL

#### Table S1. Journals used only in sensitivity analyses

| Specialty | Journal | Society | Region | Use |
| --- | --- | --- | --- | --- |
| Diagnostic radiology | Investigative Radiology | None (no society designation found) | USA | Not designated by a core society (excluded by criterion I1) |
| General & gastrointestinal surgery | Journal of Gastrointestinal Surgery | Society for Surgery of the Alimentary Tract | USA | Launched after 1996 (all-journals version) |
| Hematology | Blood Advances | American Society of Hematology | USA | Launched after 1996 (all-journals version) |
| | Haematologica | Ferrata Storti Foundation (journal of the European Hematology Association for part of the period) | Europe | Not designated by a core society (excluded by criterion I1) |
| Neurosurgery | Stroke | American Heart Association / American Stroke Association | USA | Original neurosurgery basket of the preliminary analysis |
| | Neuro-Oncology | Society for Neuro-Oncology | USA (international) | Original neurosurgery basket of the preliminary analysis, launched after 1996 (all-journals version) |
| Ophthalmology | British Journal of Ophthalmology | None (BMJ-owned, no society designation) | UK | Not designated by a core society (excluded by criterion I1) |

*Notes.* These journals are not part of the main analysis (Table 1). Use: the sensitivity scenario in which each journal is added to the basket.

#### Table S2. Journal ledger: all journal title records with their ISSNs, MEDLINE coverage, related titles, designating society, and basket assignment

NLM Catalog records verified October 3, 2026 (87 rows = 69 main lineages including 7 rule-based additions, plus journals used only in sensitivity analyses). Basket: main = main analysis; main_provisional = rule-based addition (Supplementary Text S1, Section 5); sensitivity_* = used only in the named sensitivity analysis. NI, on the Nature Index health sciences list (2023); CCJ, on the NLM Core Clinical Journals list (final version 2020). Publisher is transcribed from the NLM Catalog record, including its punctuation. Journal Impact Factor values (2025 JIF, JCR 2026 release) are held in the deposited ledger but are not reproduced here because of the provider's terms of use; the JIF-ranked baskets are listed in Table S13. Retrieval used one ISSN per title record (the print ISSN, or the electronic ISSN where there is no print ISSN). The 69 main lineages comprise 80 title records, and records of 1996–2025 were retrieved under 79 of their ISSNs (Acta Endocrinologica ended in 1993).

| Specialty | Lineage | Row | Journal (NLM abbreviation) | ISSN print / electronic | NLM ID | MEDLINE coverage | Related titles (NLM) | Society (region) | Publisher (NLM) | Basket | NI | CCJ |
|---|---|---|---|---|---|---|---|---|---|---|---|---|
| Allergy, immunology & rheumatology | JACI | SFJ001 | J Allergy Clin Immunol (current) | 0091-6749 / 1097-6825 | 1275002 | 1973–present | Preceding: Journal of allergy [0021-8707] | American Academy of Allergy Asthma & Immunology (AAAAI) (USA) | Mosby. | main | Y | Y |
| Allergy, immunology & rheumatology | ALLERGY | SFJ002 | Allergy (current) | 0105-4538 / 1398-9995 | 7804028 | 1978–present | Preceding: Acta allergologica [0001-5148] | European Academy of Allergy and Clinical Immunology (EAACI) (Europe) | Wiley-Blackwell | main | N | N |
| Allergy, immunology & rheumatology | ACR_AR | SFJ003 | Arthritis Rheum (predecessor (1996–2013)) | 0004-3591 / 1529-0131 | 0370605 | 1965–2013 | Succeeding: Arthritis & rheumatology [2326-5191] / SupersededBy: Arthritis care & research (2010) [2151-464X]; Absorbed: Arthritis care and research [0893-7524] | American College of Rheumatology (ACR) (USA) | Wiley-Blackwell | main | N | N |
| Allergy, immunology & rheumatology | ACR_AR | SFJ004 | Arthritis Rheumatol (current (2014–)) | 2326-5191 / 2326-5205 | 101623795 | 2014–present | Preceding: Arthritis and rheumatism [0004-3591] | American College of Rheumatology (ACR) (USA) | Wiley, | main | Y | Y |
| Anesthesiology | ANESTHESIOLOGY | SFJ005 | Anesthesiology (current) | 0003-3022 / 1528-1175 | 1300217 | 1965–present | | American Society of Anesthesiologists (ASA) (USA) | Lippincott Williams & Wilkins | main | Y | Y |
| Anesthesiology | BJA | SFJ006 | Br J Anaesth (current) | 0007-0912 / 1471-6771 | 0372541 | 1965–present | | Affiliated with the Royal College of Anaesthetists, the College of Anaesthesiologists of Ireland, and the Hong Kong College of Anaesthesiologists (owner not verified) (UK) | Elsevier | main | N | N |
| Cardiology | CIRCULATION | SFJ007 | Circulation (current) | 0009-7322 / 1524-4539 | 0147763 | 1965–present | | American Heart Association (AHA) (USA) | Lippincott Williams & Wilkins | main | Y | Y |
| Cardiology | EHJ | SFJ008 | Eur Heart J (current) | 0195-668X / 1522-9645 | 8006263 | 1980–present | | European Society of Cardiology (ESC) (Europe) | Oxford University Press | main | Y | N |
| Cardiology | JACC | SFJ009 | J Am Coll Cardiol (current) | 0735-1097 / 1558-3597 | 8301365 | 1983–present | | American College of Cardiology (ACC) (USA) | Elsevier Biomedical, | main | Y | Y |
| Dermatology | JAAD | SFJ010 | J Am Acad Dermatol (current) | 0190-9622 / 1097-6787 | 7907132 | 1979–present | | American Academy of Dermatology (AAD) (USA) | Mosby | main | Y | N |
| Dermatology | JID | SFJ011 | J Invest Dermatol (current) | 0022-202X / 1523-1747 | 0426720 | 1965–present | Absorbed: Advances in biology of skin [0065-2253] | Society for Investigative Dermatology (SID) (USA) | Elsevier | main | N | N |
| Dermatology | BJD | SFJ012 | Br J Dermatol (current) | 0007-0963 / 1365-2133 | 0004041 | 1965–present | Preceding: British journal of dermatology and syphilis [0366-2845] | British Association of Dermatologists (BAD) (UK) | Oxford University Press | main | N | N |
| Diabetes & endocrinology | DIABETES_CARE | SFJ013 | Diabetes Care (current) | 0149-5992 / 1935-5548 | 7805975 | 1978–present | Absorbed: Diabetes reviews [1066-9442] | American Diabetes Association (ADA) (USA) | American Diabetes Association | main | Y | N |
| Diabetes & endocrinology | DIABETOLOGIA | SFJ014 | Diabetologia (current) | 0012-186X / 1432-0428 | 0006777 | 1966–present | | European Association for the Study of Diabetes (EASD) (Europe) | Springer Verlag | main | N | N |
| Diabetes & endocrinology | JCEM | SFJ015 | J Clin Endocrinol Metab (current) | 0021-972X / 1945-7197 | 0375362 | 1965–present | Preceding: Journal of clinical endocrinology [0368-1610]; AbsorbedInPart: American Goiter Association Transactions [0096-7173] | Endocrine Society (USA (international)) | Oxford University Press | main | Y | Y |
| Diagnostic radiology | RADIOLOGY | SFJ016 | Radiology (current) | 0033-8419 / 1527-1315 | 0401260 | 1965–present | | Radiological Society of North America (RSNA) (North America) | Radiological Society of North America | main | Y | Y |

| Specialty | Lineage | Row | Journal (NLM abbreviation) | ISSN print / electronic | NLM ID | MEDLINE coverage | Related titles (NLM) | Society (region) | Publisher (NLM) | Basket | NI | CCJ |
|---|---|---|---|---|---|---|---|---|---|---|---|---|
| Diagnostic radiology | EUR_RADIOL | SFJ017 | Eur Radiol (current) | 0938-7994 / 1432-1084 | 9114774 | 1996–present | Absorbed: Diagnostic & interventional radiology | European Society of Radiology (ESR) (Europe) | Springer International, | main | N | N |
| Diagnostic radiology | INVEST_RADIOL | SFJ018 | Invest Radiol (current) | 0020-9996 / 1536-0210 | 0045377 | 1966–present | | (No society listed) (USA) | Lippincott Williams & Wilkins | sensitivity_excluded_I1 | N | N |
| Diagnostic radiology | AJR | SFJ019 | AJR Am J Roentgenol (current) | 0361-803X / 1546-3141 | 7708173 | 1976–present | Preceding: American journal of roentgenology, radium therapy and nuclear medicine [0002-9580] | American Roentgen Ray Society (ARRS) (USA) | American Roentgen Ray Society | main | N | Y |
| Emergency medicine | ANN_EMERG_MED | SFJ020 | Ann Emerg Med (current) | 0196-0644 / 1097-6760 | 8002646 | 1980–present | Preceding: JACEP | American College of Emergency Physicians (ACEP) (USA) | Mosby | main | Y | Y |
| Emergency medicine | EMJ | SFJ021 | J Accid Emerg Med (predecessor (1996–2000)) | 1351-0622 | 9433751 | 1994–2000 | Preceding: Archives of emergency medicine [0264-4924]; Succeeding: Emergency medicine journal [1472-0205] | British Association for Accident and Emergency Medicine (now the Royal College of Emergency Medicine) (UK) | BMJ Publishing Group | main | N | N |
| Emergency medicine | EMJ | SFJ022 | Emerg Med J (current (2001–)) | 1472-0205 / 1472-0213 | 100963089 | 2001–present | Preceding: Journal of accident & emergency medicine [1351-0622] | British Association for Accident and Emergency Medicine (now the Royal College of Emergency Medicine) (UK) | BMJ Pub. Group, | main | N | N |
| Gastroenterology & hepatology | GASTROENTEROLOGY | SFJ023 | Gastroenterology (current) | 0016-5085 / 1528-0012 | 0374630 | 1965–present | | American Gastroenterological Association (AGA) (USA) | W.B. Saunders | main | Y | Y |
| Gastroenterology & hepatology | GUT | SFJ024 | Gut (current) | 0017-5749 / 1468-3288 | 2985108R | 1965–present | | British Society of Gastroenterology (BSG) (UK) | British Medical Assn. | main | Y | Y |
| Gastroenterology & hepatology | HEPATOLOGY | SFJ025 | Hepatology (current) | 0270-9139 / 1527-3350 | 8302946 | 1981–present | | American Association for the Study of Liver Diseases (AASLD) (USA) | Wolters Kluwer Health, Inc. | main | Y | N |
| Gastroenterology & hepatology | J_HEPATOL | SFJ026 | J Hepatol (current) | 0168-8278 / 1600-0641 | 8503886 | 1985–present | Absorbed: Journal of hepatology. Supplement [0169-5185] | European Association for the Study of the Liver (EASL) (Europe) | Elsevier | main | Y | N |
| Gastroenterology & hepatology | GIE | SFJ027 | Gastrointest Endosc (current) | 0016-5107 / 1097-6779 | 0010505 | 1965–present | | American Society for Gastrointestinal Endoscopy (ASGE) (USA) | Mosby Yearbook | main | N | N |
| Gastroenterology & hepatology | ENDOSCOPY | SFJ028 | Endoscopy (current) | 0013-726X / 1438-8812 | 0215166 | 1976–present | | European Society of Gastrointestinal Endoscopy (ESGE) (owner not verified; published by Thieme) (Europe) | Georg Thieme Verlag | main | N | N |
| Hematology | BLOOD | SFJ029 | Blood (current) | 0006-4971 / 1528-0020 | 7603509 | 1965–present | | American Society of Hematology (ASH) (USA) | Elsevier | main | Y | Y |
| Hematology | BLOOD_ADV | SFJ030 | Blood Adv (sister journal (2016–)) | 2473-9529 / 2473-9537 | 101698425 | 2017–present | | American Society of Hematology (ASH) (USA) | American Society of Hematology, Washington, DC | sensitivity_all_journals | N | N |
| Hematology | HAEMATOLOGICA | SFJ031 | Haematologica (current) | 0390-6078 / 1592-8721 | 0417435 | 1965–present | Absorbed: Hematology journal [1466-4860] | Ferrata Storti Foundation (nonprofit foundation); journal of the EHA for part of the period (at least 2017; not affiliated from 2019) (Europe) | Ferrata Storti Foundation | sensitivity_excluded_I1 | N | N |
| Infectious diseases | CMI | SFJ032 | Clin Microbiol Infect (current) | 1198-743X / 1469-0691 | 9516420 | 2000–present | | European Society of Clinical Microbiology and Infectious Diseases (ESCMID) (Europe) | Elsevier, London | main | N | N |
| Nephrology | JASN | SFJ033 | J Am Soc Nephrol (current) | 1046-6673 / 1533-3450 | 9013836 | 1990–present | | American Society of Nephrology (ASN) (USA) | Wolters Kluwer Health, on behalf of the American Society of Nephrology, Hagerstown, MD | main | Y | N |
| Nephrology | KI | SFJ034 | Kidney Int (current) | 0085-2538 / 1523-1755 | 0323470 | 1972–present | | International Society of Nephrology (ISN) (International) | Elsevier | main | Y | N |

| Specialty | Lineage | Row | Journal (NLM abbreviation) | ISSN print / electronic | NLM ID | MEDLINE coverage | Related titles (NLM) | Society (region) | Publisher (NLM) | Basket | NI | CCJ |
|---|---|---|---|---|---|---|---|---|---|---|---|---|
| Nephrology | NDT | SFJ035 | Nephrol Dial Transplant (current) | 0931-0509 / 1460-2385 | 8706402 | 1986–present | Preceding: European Dialysis and Transplant Association (proceedings) | European Renal Association (ERA, formerly ERA-EDTA) (Europe) | Oxford University Press, Oxford | main | N | N |
| Neurology | BRAIN | SFJ036 | Brain (current) | 0006-8950 / 1460-2156 | 0372537 | 1965–present | | Guarantors of Brain (UK registered charity; a body of neurologists responsible for publication since 1907) (UK) | Oxford University Press | main | Y | Y |
| Neurology | NEUROLOGY | SFJ037 | Neurology (current) | 0028-3878 / 1526-632X | 0401060 | 1965–present | | American Academy of Neurology (AAN) (USA) | Lippincott Williams & Wilkins | main | N | Y |
| Neurology | ANN_NEUROL | SFJ038 | Ann Neurol (current) | 0364-5134 / 1531-8249 | 7707449 | 1977–present | | American Neurological Association (ANA); Child Neurology Society (USA) | Wiley-Liss, New York, NY | main | Y | N |
| Neurosurgery | STROKE | SFJ039 | Stroke (current) | 0039-2499 / 1524-4628 | 0235266 | 1970–present | | American Heart Association (AHA; American Stroke Association) (USA) | Lippincott Williams & Wilkins (1998-); orig. Dallas: American Heart Association | sensitivity_preliminary_basket | N | N |
| Neurosurgery | JNS | SFJ040 | J Neurosurg (current (parent)) | 0022-3085 / 1933-0693 | 0253357 | 1965–present | SucceedingInPart: Journal of neurosurgery. Spine [1547-5654] / SucceedingInPart: Journal of neurosurgery. Pediatrics [1933-0707] | American Association of Neurological Surgeons (AANS) (USA) | American Association of Neurological Surgeons | main | N | Y |
| Neurosurgery | CNS_NEUROSURGERY | SFJ041 | Neurosurgery (current) | 0148-396X / 1524-4040 | 7802914 | 1977–present | | Congress of Neurological Surgeons (CNS) (USA) | Lippincott Williams & Wilkins, Inc., [Philadelphia] | main | N | N |
| Neurosurgery | NEURO_ONCOL | SFJ042 | Neuro Oncol (current (1999–)) | 1522-8517 / 1523-5866 | 100887420 | 1999–present | | Society for Neuro-Oncology (SNO) (USA (international)) | Oxford University Press, Oxford | sensitivity_preliminary_basket;sensitivity_all_journals | N | N |
| Neurosurgery | JNS | SFJ043 | J Neurosurg Spine (split-off (2004–)) | 1547-5654 / 1547-5646 | 101223545 | 2004–present | PrecedingInPart: Journal of neurosurgery [0022-3085] | American Association of Neurological Surgeons (AANS) (USA) | American Association of Neurological Surgeons, Charlottesville, VA | main | N | N |
| Neurosurgery | JNS | SFJ044 | J Neurosurg Pediatr (split-off (2008–)) | 1933-0707 / 1933-0715 | 101463759 | 2008–present | PrecedingInPart: Journal of neurosurgery [0022-3085] | AANS; American Society of Pediatric Neurosurgeons; AAP Section on Neurological Surgery (USA) | American Association of Neurological Surgeons, Charlottesville, VA | main | N | N |
| Nuclear medicine | JNM | SFJ045 | J Nucl Med (current) | 0161-5505 / 1535-5667 | 0217410 | 1966–present | | Society of Nuclear Medicine and Molecular Imaging (SNMMI) (USA) | Society of Nuclear Medicine | main | N | N |
| Nuclear medicine | EJNMMI | SFJ046 | Eur J Nucl Med (predecessor (1996–2001)) | 0340-6997 | 7606882 | 1976–2001 | Succeeding: European journal of nuclear medicine and molecular imaging [1619-7070] | European Nuclear Medicine Society (one of the predecessors of the EANM) (Europe) | Springer Verlag | main | N | N |
| Nuclear medicine | EJNMMI | SFJ047 | Eur J Nucl Med Mol Imaging (current (2002–)) | 1619-7070 / 1619-7089 | 101140988 | 2002–present | Preceding: European journal of nuclear medicine [0340-6997] | European Association of Nuclear Medicine (EANM) (Europe) | Springer-Verlag Berlin, Berlin | main | N | N |
| Obstetrics & gynecology | AJOG | SFJ048 | Am J Obstet Gynecol (current) | 0002-9378 / 1097-6868 | 0370476 | 1965–present | Preceding: American journal of obstetrics and diseases of women and children [0894-5543] | Official journal of seven societies including the American Gynecological and Obstetrical Society and the Society for Maternal-Fetal Medicine (owner not verified; published by Elsevier) (USA) | Elsevier | main | Y | Y |
| Obstetrics & gynecology | BJOG | SFJ049 | Br J Obstet Gynaecol (predecessor (1996–1999)) | 0306-5456 | 7503752 | 1975–1999 | Succeeding: BJOG | Royal College of Obstetricians and Gynaecologists (RCOG) (UK) | Blackwell Scientific Publications | main | N | N |
| Obstetrics & gynecology | BJOG | SFJ050 | BJOG (current (2000–)) | 1470-0328 / 1471-0528 | 100935741 | 2000–present | Preceding: British journal of obstetrics and gynaecology [0306-5456] | Royal College of Obstetricians and Gynaecologists (RCOG) (UK) | Wiley-Blackwell, Oxford | main | N | Y |

| Specialty | Lineage | Row | Journal (NLM abbreviation) | ISSN print / electronic | NLM ID | MEDLINE coverage | Related titles (NLM) | Society (region) | Publisher (NLM) | Basket | NI | CCJ |
|---|---|---|---|---|---|---|---|---|---|---|---|---|
| Obstetrics & gynecology | OBSTET_GYNECOL | SFJ051 | Obstet Gynecol (current) | 0029-7844 / 1873-233X | 0401101 | 1965–present | Absorbed: ACOG practice bulletin [1099-3630] | American College of Obstetricians and Gynecologists (ACOG) (USA) | Lippincott Williams & Wilkins | main | N | Y |
| Medical oncology | JCO | SFJ052 | J Clin Oncol (current) | 0732-183X / 1527-7755 | 8309333 | 1983–present | PrecedingInPart: ASCO Meeting proceedings | American Society of Clinical Oncology (ASCO) (USA) | American Society of Clinical Oncology, Alexandria, VA | main | Y | N |
| Medical oncology | ANN_ONCOL | SFJ053 | Ann Oncol (current) | 0923-7534 / 1569-8041 | 9007735 | 1990–present | | European Society for Medical Oncology (ESMO); also the official journal of the Japanese Society of Medical Oncology (JSMO) since 2007 (Europe) | Elsevier, London | main | N | N |
| Ophthalmology | OPHTHALMOLOGY | SFJ054 | Ophthalmology (current) | 0161-6420 / 1549-4713 | 7802443 | 1978–present | Preceding: Transactions - American Academy of Ophthalmology and Otolaryngology [0161-6978] | American Academy of Ophthalmology (AAO) (USA) | Elsevier | main | Y | N |
| Ophthalmology | BJO | SFJ055 | Br J Ophthalmol (current) | 0007-1161 / 1468-2079 | 0421041 | 1965–present | MergerOf: Ophthalmoscope; Ophthalmic review; Royal London Ophthalmic Hospital reports | (No society designation. NLM: British Medical Association; Institute of Ophthalmology) (UK) | BMJ Pub. Group | sensitivity_excluded_I1 | N | N |
| Orthopaedics | JBJS_AM | SFJ056 | J Bone Joint Surg Am (current) | 0021-9355 / 1535-1386 | 0014030 | 1965–present | PrecedingInPart: Journal of bone and joint surgery [0375-9229] | The Journal of Bone and Joint Surgery, Inc. (independent nonprofit corporation; the American Orthopaedic Association relinquished ownership in 1954) (USA) | Journal of Bone and Joint Surgery | main | Y | Y |
| Orthopaedics | BJJ | SFJ057 | J Bone Joint Surg Br (predecessor (1996–2012)) | 0301-620X / 2044-5377 | 0375355 | 1965–2012 | Succeeding: Bone & joint journal [2049-4408]; PrecedingInPart: Journal of bone and joint surgery [0375-9229] | British Editorial Society of Bone and Joint Surgery; British Orthopaedic Association (UK) | British Editorial Society of Bone and Joint Surgery | main | N | N |
| Orthopaedics | BJJ | SFJ058 | Bone Joint J (current (2013–)) | 2049-4394 / 2049-4408 | 101599229 | 2013–present | Preceding: Journal of bone and joint surgery. British volume [0301-620X] | British Editorial Society of Bone and Joint Surgery (official journal of 11 societies including the BOA) (UK) | British Editorial Society of Bone & Joint Surgery | main | N | Y |
| Orthopaedics | JOR | SFJ059 | J Orthop Res (current) | 0736-0266 / 1554-527X | 8404726 | 1983–present | | Orthopaedic Research Society (ORS) (USA (international)) | Wiley | main | N | N |
| Orthopaedics | AJSM | SFJ060 | Am J Sports Med (current) | 0363-5465 / 1552-3365 | 7609541 | 1976–present | Preceding: Journal of sports medicine [0090-4201] | American Orthopaedic Society for Sports Medicine (AOSSM) (USA) | Sage Publications | main | N | N |
| Pediatrics | PEDIATRICS | SFJ061 | Pediatrics (current) | 0031-4005 / 1098-4275 | 0376422 | 1965–present | | American Academy of Pediatrics (AAP) (USA) | American Academy of Pediatrics | main | Y | Y |
| Pediatrics | ADC | SFJ062 | Arch Dis Child (current) | 0003-9888 / 1468-2044 | 0372434 | 1965–present | Absorbed: British journal of children's diseases | Royal College of Paediatrics and Child Health (RCPCH) (UK) | BMJ Pub. Group [etc.] | main | N | Y |
| Psychiatry | AJP | SFJ063 | Am J Psychiatry (current) | 0002-953X / 1535-7228 | 0370512 | 1965–present | Preceding: American journal of insanity [1044-4815] | American Psychiatric Association (APA) (USA) | American Psychiatric Association | main | N | Y |
| Psychiatry | BJPSYCH | SFJ064 | Br J Psychiatry (current) | 0007-1250 / 1472-1465 | 0342367 | 1965–present | Preceding: Journal of mental science [0368-315X]; Absorbed: British journal of psychiatry. Supplement [0960-5371] | Royal College of Psychiatrists (RCPsych) (UK) | Cambridge University Press | main | N | N |
| Psychiatry | BIOL_PSYCHIATRY | SFJ065 | Biol Psychiatry (current) | 0006-3223 / 1873-2402 | 0213264 | 1969–present | Preceding: Recent advances in biological psychiatry | Society of Biological Psychiatry (SOBP) (USA) | Elsevier | main | N | N |
| Radiation oncology | IJROBP | SFJ066 | Int J Radiat Oncol Biol Phys (current) | 0360-3016 / 1879-355X | 7603616 | 1975–present | | American Society for Radiation Oncology (ASTRO) (USA) | Elsevier, Inc | main | N | N |
| Radiation oncology | RADIOTHER_ONCOL | SFJ067 | Radiother Oncol (current) | 0167-8140 / 1879-0887 | 8407192 | 1983–present | | European Society for Radiotherapy and Oncology (ESTRO) (Europe) | Elsevier Scientific Publishers | main | N | N |

| Specialty | Lineage | Row | Journal (NLM abbreviation) | ISSN print / electronic | NLM ID | MEDLINE coverage | Related titles (NLM) | Society (region) | Publisher (NLM) | Basket | NI | CCJ |
|---|---|---|---|---|---|---|---|---|---|---|---|---|
| Respiratory medicine | AJRCCM | SFJ068 | Am J Respir Crit Care Med (current) | 1073-449X / 1535-4970 | 9421642 | 1994–present | Preceding: American review of respiratory disease [0003-0805] | American Thoracic Society (ATS) (USA) | Oxford University Press | main | Y | Y |
| Respiratory medicine | ERJ | SFJ069 | Eur Respir J (current) | 0903-1936 / 1399-3003 | 8803460 | 1988–present | MergerOf: Clinical respiratory physiology [0272-7587]; European journal of respiratory diseases [0106-4339] | European Respiratory Society (ERS) (Europe) | European Respiratory Society | main | N | N |
| Respiratory medicine | CHEST | SFJ070 | Chest (current) | 0012-3692 / 1931-3543 | 0231335 | 1970–present | Preceding: Diseases of the chest [0096-0217] | American College of Chest Physicians (CHEST) (USA) | Elsevier | main | Y | Y |
| Respiratory medicine | THORAX | SFJ071 | Thorax (current) | 0040-6376 / 1468-3296 | 0417353 | 1965–present | | British Thoracic Society (BTS) (UK) | British Medical Assn. | main | Y | N |
| General & GI surgery | ANN_SURG | SFJ072 | Ann Surg (current) | 0003-4932 / 1528-1140 | 0372354 | 1965–present | | Official journal of the American Surgical Association (since 1928), the European Surgical Association, and others (owner not verified; published by Lippincott/Wolters Kluwer) (USA) | Lippincott Williams & Wilkins | main | Y | Y |
| General & GI surgery | BJS | SFJ073 | Br J Surg (current) | 0007-1323 / 1365-2168 | 0372553 | 1965–present | Absorbed: European journal of surgery [1102-4151]; European journal of surgery. Supplement; Swiss surgery; Swiss surgery. Supplement; note: Issued by British Journal of Surgery Society Ltd <2005->; specially related to ASGBI, NVvH, BAES, SARS, Swedish Surgical Society, Swiss Society of Surgery, VSGBI <2005->; official journal of ESSR <2010-> | BJS Foundation Ltd (charity); special relationship with the surgical societies of the United Kingdom, the Netherlands, Sweden, Switzerland, and others (NLM) (UK (Europe)) | Oxford University Press on behalf of BJS Foundation Ltd. | main | Y | Y |
| General & GI surgery | JGS | SFJ074 | J Gastrointest Surg (current (1997–)) | 1091-255X / 1873-4626 | 9706084 | 1997–present | | Society for Surgery of the Alimentary Tract (SSAT); AHPBA; ISDS (USA) | Elsevier B.V. | sensitivity_all_journals | N | N |
| Urology | EUR_UROL | SFJ075 | Eur Urol (current) | 0302-2838 / 1873-7560 | 7512719 | 1975–present | | European Association of Urology (EAU) (Europe) | Elsevier Science | main | Y | N |
| Urology | J_UROL | SFJ076 | J Urol (current) | 0022-5347 / 1527-3792 | 0376374 | 1965–present | Absorbed: Investigative urology [0021-0005]; Urological survey [0042-1146] | American Urological Association (AUA) (USA) | Wolters Kluwer | main | N | Y |
| Allergy, immunology & rheumatology | ACR_AR | SFJ077 | Arthritis Care Res (family consolidation (independent journal, 1996–2000)) | 0893-7524 / 1529-0123 | 8809082 | 1989–2000 | | Arthritis Health Professions Association (published by LWW on behalf of the ACR; NLM) (USA) | Published for the American College of Rheumatology by Lippincott Williams & Wilkins | main | N | N |
| Allergy, immunology & rheumatology | ACR_AR | SFJ078 | Arthritis Care Res (Hoboken) (family consolidation (2010–)) | 2151-464X / 2151-4658 | 101518086 | 2010–present | SplitFrom: Arthritis and rheumatism [0004-3591] | American College of Rheumatology (ACR) (USA) | John Wiley & Sons | main | N | N |
| Neurosurgery | CNS_NEUROSURGERY | SFJ079 | Oper Neurosurg (family consolidation (2014–)) | 2332-4252 / 2332-4260 | 101635417 | 2017–present | | Congress of Neurological Surgeons (CNS) (USA) | Lippincott Williams & Wilkins, Inc. | main | N | N |
| Neurosurgery | ACTA_NEUROCHIR | SFJ080 | Acta Neurochir (Wien) (rule-based addition (gap-filling rule)) | 0001-6268 / 0942-0940 | 0151000 | 1965–present | | European Association of Neurosurgical Societies (EANS) (Europe) | Springer | main_provisional | N | N |
| Infectious diseases | CID | SFJ081 | Clin Infect Dis (rule-based addition (infectious diseases decision)) | 1058-4838 / 1537-6591 | 9203213 | 1992–present | Preceding: Reviews of infectious diseases [0162-0886] | Infectious Diseases Society of America (IDSA) (USA) | Oxford University Press | main_provisional | Y | N |
| Infectious diseases | JID_IDSA | SFJ082 | J Infect Dis (rule-based addition (infectious diseases decision)) | 0022-1899 / 1537-6613 | 0413675 | 1965–present | | Infectious Diseases Society of America (IDSA) (USA) | Oxford University Press | main_provisional | Y | Y |

| Specialty | Lineage | Row | Journal (NLM abbreviation) | ISSN print / electronic | NLM ID | MEDLINE coverage | Related titles (NLM) | Society (region) | Publisher (NLM) | Basket | NI | CCJ |
|---|---|---|---|---|---|---|---|---|---|---|---|---|
| Ophthalmology | EYE | SFJ083 | Eye (Lond) (rule-based addition (gap-filling rule)) | 0950-222X / 1476-5454 | 8703986 | 1987–present | Preceding: Transactions of the ophthalmological societies of the United Kingdom | Royal College of Ophthalmologists (RCOphth) (UK) | Nature Publishing Group | main_provisional | N | N |
| Hematology | BJH | SFJ084 | Br J Haematol (rule-based addition (gap-filling rule)) | 0007-1048 / 1365-2141 | 0372544 | 1965–present | | British Society for Haematology (BSH) (UK) | Wiley-Blackwell | main_provisional | N | N |
| Allergy, immunology & rheumatology | ARD | SFJ085 | Ann Rheum Dis (rule-based addition (gap-filling rule)) | 0003-4967 / 1468-2060 | 0372355 | 1965–present | Preceding: Rheumatic diseases | European Alliance of Associations for Rheumatology (EULAR) (Europe) | Elsevier | main_provisional | Y | N |
| Diabetes & endocrinology | EJE | SFJ086 | Acta Endocrinol (Copenh) (predecessor (1948–1993, outside the period)) | 0001-5598 | 0370312 | 1965–1993 | Succeeding: European journal of endocrinology [0804-4643, NLM 9423848]; Absorbed: Acta endocrinologica. Supplementum [0300-9750] | Endocrinological societies of the Nordic countries, Germany, the Netherlands, and Switzerland (NLM: published by the endocrinological societies of Denmark, Finland, Holland, Norway, Sweden, Germany and Switzerland) (Europe) | Periodica | main_provisional | N | N |
| Diabetes & endocrinology | EJE | SFJ087 | Eur J Endocrinol (rule-based addition (constituent-subfield rule, 1994–)) | 0804-4643 / 1479-683X | 9423848 | 1994–present | Preceding: Acta endocrinologica [0001-5598, NLM 0370312]; notes: Official journal of the European Federation of Endocrine Societies | European Society of Endocrinology (ESE) (NLM lists its predecessor, the European Federation of Endocrine Societies) (Europe) | Oxford University Press | main_provisional | N | N |

#### Table S3. Coverage of abstracts and of author affiliations in PubMed records, by journal lineage and period

**(A) Percentage of original articles (Journal Article minus 17 publication types, deduplicated by PMID per lineage, print-issue year) that have an abstract, by lineage and 5-year period for the main and sensitivity baskets.** The table contains the 69 main-analysis lineages and seven lineages used only in sensitivity analyses. Articles without an abstract are excluded from the main analysis (Section 3.3) and re-included in sensitivity scenario s_D0 (counts per journal and year are summed over the member journals of each lineage).

| Specialty | Lineage | 1996–2000 | 2001–2005 | 2006–2010 | 2011–2015 | 2016–2020 | 2021–2025 |
|---|---|---|---|---|---|---|---|
| Allergy, immunology & rheumatology | ACR_AR | 92 | 95 | 97 | 98 | 98 | 95 |
| Allergy, immunology & rheumatology | ALLERGY | 80 | 82 | 86 | 95 | 95 | 91 |
| Allergy, immunology & rheumatology | ARD | 86 | 96 | 99 | 99 | 99 | 87 |
| Allergy, immunology & rheumatology | JACI | 91 | 98 | 98 | 98 | 98 | 100 |
| Anesthesiology | ANESTHESIOLOGY | 97 | 95 | 98 | 89 | 75 | 51 |
| Anesthesiology | BJA | 100 | 100 | 100 | 100 | 96 | 99 |
| Cardiology | CIRCULATION | 96 | 96 | 90 | 90 | 78 | 73 |
| Cardiology | EHJ | 93 | 98 | 93 | 67 | 38 | 30 |
| Cardiology | JACC | 98 | 98 | 98 | 93 | 95 | 81 |
| Dermatology | BJD | 97 | 99 | 99 | 99 | 90 | 53 |
| Dermatology | JAAD | 77 | 76 | 89 | 86 | 61 | 24 |
| Dermatology | JID | 97 | 100 | 96 | 93 | 93 | 70 |
| Diabetes & endocrinology | DIABETES_CARE | 98 | 89 | 85 | 95 | 94 | 96 |
| Diabetes & endocrinology | DIABETOLOGIA | 98 | 97 | 97 | 99 | 99 | 99 |
| Diabetes & endocrinology | EJE | 91 | 99 | 99 | 100 | 99 | 97 |
| Diabetes & endocrinology | JCEM | 99 | 99 | 99 | 98 | 99 | 99 |
| Diagnostic radiology | AJR | 74 | 82 | 96 | 95 | 96 | 67 |
| Diagnostic radiology | EUR_RADIOL | 83 | 93 | 100 | 100 | 100 | 100 |
| Diagnostic radiology | INVEST_RADIOL | 100 | 100 | 100 | 100 | 100 | 99 |
| Diagnostic radiology | RADIOLOGY | 87 | 95 | 95 | 97 | 95 | 84 |
| Emergency medicine | ANN_EMERG_MED | 76 | 76 | 76 | 71 | 79 | 51 |
| Emergency medicine | EMJ | 76 | 83 | 89 | 94 | 94 | 70 |
| Gastroenterology & hepatology | ENDOSCOPY | 75 | 81 | 77 | 83 | 55 | 14 |
| Gastroenterology & hepatology | GASTROENTEROLOGY | 84 | 88 | 94 | 89 | 74 | 45 |
| Gastroenterology & hepatology | GIE | 69 | 88 | 88 | 81 | 90 | 61 |
| Gastroenterology & hepatology | GUT | 89 | 95 | 96 | 97 | 95 | 80 |
| Gastroenterology & hepatology | HEPATOLOGY | 95 | 95 | 98 | 98 | 94 | 75 |
| Gastroenterology & hepatology | J_HEPATOL | 99 | 98 | 96 | 97 | 94 | 90 |
| General & GI surgery | ANN_SURG | 99 | 100 | 99 | 98 | 88 | 89 |
| General & GI surgery | BJS | 77 | 84 | 89 | 88 | 83 | 42 |
| General & GI surgery | JGS | 95 | 93 | 97 | 98 | 86 | 70 |
| Hematology | BJH | 98 | 99 | 98 | 99 | 92 | 85 |
| Hematology | BLOOD | 99 | 100 | 100 | 99 | 97 | 83 |
| Hematology | BLOOD_ADV | | | | | 95 | 81 |
| Hematology | HAEMATOLOGICA | 97 | 93 | 99 | 99 | 95 | 63 |
| Infectious diseases | CID | 80 | 98 | 98 | 98 | 97 | 92 |
| Infectious diseases | CMI | 45 | 94 | 85 | 98 | 91 | 76 |
| Infectious diseases | JID_IDSA | 97 | 99 | 99 | 99 | 98 | 97 |
| Medical oncology | ANN_ONCOL | 97 | 97 | 95 | 99 | 95 | 100 |
| Medical oncology | JCO | 98 | 96 | 96 | 91 | 86 | 83 |
| Nephrology | JASN | 98 | 98 | 96 | 100 | 97 | 70 |
| Nephrology | KI | 98 | 99 | 98 | 96 | 94 | 78 |
| Nephrology | NDT | 83 | 95 | 95 | 97 | 88 | 80 |
| Neurology | ANN_NEUROL | 100 | 99 | 95 | 94 | 98 | 89 |
| Neurology | BRAIN | 99 | 99 | 99 | 99 | 98 | 93 |
| Neurology | NEUROLOGY | 93 | 93 | 89 | 90 | 90 | 74 |
| Neurosurgery | ACTA_NEUROCHIR | 99 | 98 | 98 | 100 | 100 | 100 |
| Neurosurgery | CNS_NEUROSURGERY | 96 | 97 | 94 | 93 | 83 | 72 |
| Neurosurgery | JNS | 100 | 100 | 98 | 100 | 97 | 97 |
| Neurosurgery | NEURO_ONCOL | 97 | 100 | 99 | 98 | 94 | 91 |
| Neurosurgery | STROKE | 97 | 97 | 97 | 95 | 95 | 82 |
| Nuclear medicine | EJNMMI | 95 | 94 | 96 | 98 | 96 | 87 |
| Nuclear medicine | JNM | 99 | 98 | 95 | 95 | 78 | 80 |
| Obstetrics & gynecology | AJOG | 99 | 100 | 100 | 99 | 97 | 91 |
| Obstetrics & gynecology | BJOG | 89 | 95 | 96 | 85 | 68 | 82 |
| Obstetrics & gynecology | OBSTET_GYNECOL | 99 | 97 | 94 | 94 | 92 | 76 |
| Ophthalmology | BJO | 91 | 94 | 97 | 99 | 100 | 99 |
| Ophthalmology | EYE | 99 | 100 | 100 | 99 | 91 | 72 |
| Ophthalmology | OPHTHALMOLOGY | 94 | 100 | 100 | 93 | 85 | 57 |
| Orthopaedics | AJSM | 95 | 99 | 100 | 100 | 99 | 99 |
| Orthopaedics | BJJ | 98 | 98 | 100 | 100 | 98 | 98 |
| Orthopaedics | JBJS_AM | 93 | 84 | 85 | 93 | 91 | 74 |
| Orthopaedics | JOR | 100 | 100 | 100 | 100 | 99 | 100 |
| Pediatrics | ADC | 78 | 78 | 89 | 82 | 61 | 56 |
| Pediatrics | PEDIATRICS | 89 | 96 | 95 | 90 | 89 | 71 |
| Psychiatry | AJP | 94 | 95 | 75 | 84 | 81 | 78 |
| Psychiatry | BIOL_PSYCHIATRY | 88 | 99 | 98 | 96 | 90 | 76 |

| Specialty | Lineage | 1996–2000 | 2001–2005 | 2006–2010 | 2011–2015 | 2016–2020 | 2021–2025 |
|---|---|---|---|---|---|---|---|
| Psychiatry | BJPSYCH | 99 | 94 | 97 | 95 | 93 | 66 |
| Radiation oncology | IJROBP | 100 | 99 | 99 | 97 | 94 | 97 |
| Radiation oncology | RADIOTHER_ONCOL | 99 | 99 | 100 | 100 | 100 | 99 |
| Respiratory medicine | AJRCCM | 98 | 98 | 99 | 95 | 85 | 76 |
| Respiratory medicine | CHEST | 89 | 92 | 97 | 97 | 95 | 88 |
| Respiratory medicine | ERJ | 100 | 100 | 99 | 99 | 96 | 95 |
| Respiratory medicine | THORAX | 93 | 98 | 99 | 97 | 97 | 84 |
| Urology | EUR_UROL | 96 | 98 | 96 | 98 | 98 | 68 |
| Urology | J_UROL | 97 | 92 | 98 | 93 | 94 | 71 |

**(B) Percentage of original articles with at least two individual authors in which the last author has an affiliation in the PubMed record, by journal and year.** Journal-years below 80% from 2015 onward (†) were excluded from the author-position comparison (Section 3.6). Before 2014, PubMed records usually included an affiliation only for the first author. The coverage of last-author affiliations over all journals was 4.2% in 2013, 48.1% in 2014, 78.6% in 2015, and 93.9% in 2016.

| Field | Journal | 1996–2012 (max) | 2013 | 2014 | 2015 | 2016 | 2017 | 2018 | 2019 | 2020 | 2021 | 2022 | 2023 | 2024 | 2025 |
|---|---|---|---|---|---|---|---|---|---|---|---|---|---|---|---|
| Allergy, immunology & rheumatology | Allergy | 8 | 0 | 1 | 61† | 100 | 100 | 100 | 100 | 100 | 100 | 100 | 100 | 100 | 100 |
| Allergy, immunology & rheumatology | Ann Rheum Dis | 0 | 0 | 41 | 100 | 100 | 100 | 100 | 99 | 100 | 100 | 100 | 100 | 100 | 100 |
| Allergy, immunology & rheumatology | Arthritis Care Res | 0 | | | | | | | | | | | | | |
| Allergy, immunology & rheumatology | Arthritis Care Res (Hoboken) | 0 | 0 | 0 | 56† | 100 | 100 | 100 | 100 | 99 | 100 | 100 | 100 | 100 | 100 |
| Allergy, immunology & rheumatology | Arthritis Rheum | 0 | 0 | | | | | | | | | | | | |
| Allergy, immunology & rheumatology | Arthritis Rheumatol | | | 1 | 59† | 100 | 99 | 100 | 100 | 99 | 100 | 99 | 100 | 100 | 100 |
| Allergy, immunology & rheumatology | J Allergy Clin Immunol | 6 | 10 | 99 | 100 | 100 | 100 | 100 | 100 | 100 | 100 | 100 | 100 | 100 | 100 |
| Anesthesiology | Anesthesiology | 1 | 0 | 1 | 2† | 1† | 0† | 0† | 0† | 0† | 34† | 100 | 95 | 84 | 78† |
| Anesthesiology | Br J Anaesth | 0 | 0 | 59 | 99 | 100 | 97 | 100 | 100 | 100 | 100 | 100 | 100 | 100 | 99 |
| Cardiology | Circulation | 1 | 1 | 58 | 97 | 95 | 100 | 100 | 95 | 95 | 97 | 99 | 100 | 100 | 99 |
| Cardiology | Eur Heart J | 0 | 0 | 50 | 79† | 85 | 92 | 96 | 95 | 96 | 97 | 98 | 100 | 100 | 100 |
| Cardiology | J Am Coll Cardiol | 3 | 19 | 97 | 89 | 97 | 96 | 100 | 99 | 100 | 100 | 100 | 100 | 99 | 100 |
| Dermatology | Br J Dermatol | 0 | 0 | 1 | 60† | 100 | 100 | 100 | 100 | 99 | 99 | 100 | 100 | 97 | 99 |
| Dermatology | J Am Acad Dermatol | 24 | 17 | 100 | 100 | 100 | 100 | 100 | 100 | 100 | 100 | 100 | 100 | 100 | 100 |
| Dermatology | J Invest Dermatol | 9 | 29 | 100 | 100 | 98 | 100 | 100 | 100 | 100 | 100 | 100 | 100 | 100 | 100 |
| Diabetes & endocrinology | Diabetes Care | 0 | 0 | 54 | 100 | 99 | 100 | 93 | 89 | 88 | 84 | 96 | 99 | 100 | 100 |
| Diabetes & endocrinology | Diabetologia | 20 | 0 | 0 | 25† | 100 | 100 | 100 | 100 | 100 | 100 | 100 | 100 | 100 | 100 |
| Diabetes & endocrinology | Eur J Endocrinol | 0 | 0 | 52 | 97 | 99 | 100 | 100 | 100 | 99 | 100 | 100 | 100 | 100 | 100 |
| Diabetes & endocrinology | J Clin Endocrinol Metab | 0 | 0 | 0 | 51† | 100 | 100 | 100 | 100 | 100 | 100 | 100 | 100 | 100 | 100 |
| Diagnostic radiology | AJR Am J Roentgenol | 0 | 0 | 0 | 48† | 100 | 100 | 100 | 99 | 100 | 100 | 100 | 100 | 100 | 100 |
| Diagnostic radiology | Eur Radiol | 0 | 0 | 0 | 15† | 100 | 100 | 100 | 100 | 100 | 100 | 100 | 100 | 100 | 100 |
| Diagnostic radiology | Radiology | 0 | 0 | 0 | 49† | 100 | 99 | 98 | 100 | 100 | 100 | 100 | 100 | 100 | 100 |
| Emergency medicine | Ann Emerg Med | 8 | 9 | 99 | 99 | 99 | 99 | 99 | 99 | 99 | 100 | 99 | 100 | 98 | 99 |
| Emergency medicine | Emerg Med J | 1 | 0 | 69 | 100 | 100 | 100 | 100 | 100 | 100 | 100 | 100 | 100 | 100 | 100 |
| Emergency medicine | J Accid Emerg Med | 0 | | | | | | | | | | | | | |
| Gastroenterology & hepatology | Endoscopy | 0 | 1 | 100 | 100 | 98 | 96 | 96 | 99 | 98 | 99 | 100 | 100 | 100 | 100 |
| Gastroenterology & hepatology | Gastroenterology | 21 | 14 | 98 | 98 | 98 | 100 | 100 | 100 | 100 | 100 | 100 | 100 | 100 | 100 |
| Gastroenterology & hepatology | Gastrointest Endosc | 0 | 7 | 99 | 97 | 100 | 100 | 100 | 99 | 100 | 100 | 100 | 100 | 100 | 100 |
| Gastroenterology & hepatology | Gut | 1 | 1 | 48 | 99 | 99 | 100 | 100 | 100 | 100 | 100 | 100 | 100 | 100 | 100 |
| Gastroenterology & hepatology | Hepatology | 0 | 0 | 1 | 55† | 100 | 100 | 100 | 100 | 100 | 100 | 99 | 94 | 98 | 88 |
| Gastroenterology & hepatology | J Hepatol | 9 | 0 | 100 | 100 | 100 | 95 | 98 | 100 | 100 | 98 | 99 | 99 | 100 | 98 |
| Hematology | Blood | 0 | 0 | 60 | 100 | 99 | 100 | 100 | 100 | 100 | 100 | 98 | 100 | 100 | 100 |
| Hematology | Br J Haematol | 6 | 5 | 2 | 57† | 100 | 100 | 100 | 100 | 100 | 100 | 100 | 100 | 100 | 100 |
| Infectious diseases | Clin Infect Dis | 0 | 0 | 59 | 99 | 96 | 100 | 100 | 100 | 100 | 100 | 100 | 100 | 100 | 100 |
| Infectious diseases | Clin Microbiol Infect | 8 | 6 | 0 | 100 | 100 | 100 | 100 | 100 | 100 | 100 | 100 | 100 | 100 | 100 |
| Infectious diseases | J Infect Dis | 0 | 0 | 55 | 100 | 100 | 100 | 100 | 100 | 100 | 100 | 100 | 100 | 100 | 100 |
| Nephrology | J Am Soc Nephrol | 100 | 0 | 71 | 100 | 100 | 100 | 100 | 99 | 100 | 96 | 97 | 98 | 91 | 84 |
| Nephrology | Kidney Int | 10 | 1 | 100 | 100 | 91 | 100 | 100 | 100 | 100 | 100 | 100 | 100 | 100 | 100 |
| Nephrology | Nephrol Dial Transplant | 0 | 0 | 53 | 99 | 98 | 96 | 98 | 100 | 99 | 100 | 100 | 100 | 100 | 100 |
| Neurology | Ann Neurol | 6 | 1 | 1 | 57† | 100 | 100 | 100 | 100 | 99 | 100 | 100 | 100 | 100 | 99 |
| Neurology | Brain | 1 | 0 | 55 | 98 | 99 | 100 | 100 | 100 | 100 | 100 | 100 | 100 | 100 | 100 |
| Neurology | Neurology | 0 | 0 | 59 | 97 | 96 | 96 | 98 | 97 | 99 | 98 | 99 | 97 | 96 | 96 |
| Neurosurgery | Acta Neurochir (Wien) | 0 | 0 | 0 | 28† | 100 | 100 | 100 | 100 | 100 | 100 | 100 | 100 | 100 | 100 |
| Neurosurgery | J Neurosurg | 1 | 0 | 0 | 63† | 100 | 100 | 87 | 86 | 88 | 91 | 93 | 91 | 94 | 93 |
| Neurosurgery | J Neurosurg Pediatr | 0 | 0 | 2 | 64† | 99 | 95 | 87 | 91 | 91 | 87 | 96 | 93 | 92 | 96 |
| Neurosurgery | J Neurosurg Spine | 0 | 0 | 0 | 65† | 100 | 97 | 80† | 80 | 83 | 77† | 87 | 91 | 93 | 88 |
| Neurosurgery | Neurosurgery | 5 | 0 | 0 | 0† | 4† | 96 | 100 | 99 | 100 | 100 | 89 | 90 | 90 | 86 |
| Neurosurgery | Oper Neurosurg | 0 | | | 100 | 100 | 92 | 100 | 100 | 98 | 98 | 69† | 75† | 81 | 81 |
| Nuclear medicine | Eur J Nucl Med | 0 | | | | | | | | | | | | | |
| Nuclear medicine | Eur J Nucl Med Mol Imaging | 9 | 0 | 0 | 26† | 100 | 100 | 100 | 100 | 100 | 100 | 100 | 100 | 100 | 100 |
| Nuclear medicine | J Nucl Med | 1 | 0 | 60 | 98 | 99 | 98 | 98 | 99 | 97 | 97 | 100 | 100 | 99 | 98 |
| Obstetrics & gynecology | Am J Obstet Gynecol | 0 | 0 | 100 | 100 | 100 | 100 | 100 | 98 | 98 | 99 | 96 | 98 | 98 | 100 |
| Obstetrics & gynecology | BJOG | 0 | 9 | 0 | 61† | 100 | 99 | 99 | 98 | 99 | 100 | 100 | 99 | 100 | 97 |
| Obstetrics & gynecology | Br J Obstet Gynaecol | 0 | | | | | | | | | | | | | |
| Obstetrics & gynecology | Obstet Gynecol | 0 | 0 | 0 | 0† | 0† | 0† | 0† | 0† | 0† | 0† | 5† | 7† | 8† | 8† |
| Medical oncology | Ann Oncol | 79 | 24 | 66 | 100 | 100 | 100 | 99 | 99 | 100 | 100 | 100 | 100 | 100 | 100 |
| Medical oncology | J Clin Oncol | 0 | 0 | 56 | 100 | 100 | 100 | 100 | 100 | 100 | 100 | 100 | 99 | 100 | 100 |
| Ophthalmology | Eye (Lond) | 1 | 9 | 100 | 100 | 100 | 100 | 100 | 100 | 100 | 100 | 100 | 100 | 100 | 100 |
| Ophthalmology | Ophthalmology | 0 | 22 | 100 | 99 | 100 | 100 | 100 | 100 | 99 | 100 | 100 | 100 | 100 | 100 |
| Orthopaedics | Am J Sports Med | 0 | 0 | 57 | 100 | 100 | 100 | 100 | 100 | 100 | 100 | 100 | 100 | 98 | 98 |
| Orthopaedics | Bone Joint J | | 0 | 60 | 100 | 100 | 100 | 99 | 100 | 100 | 100 | 100 | 99 | 96 | 98 |
| Orthopaedics | J Bone Joint Surg Am | 5 | 3 | 99 | 100 | 90 | 8† | 100 | 97 | 80† | 77† | 85 | 80† | 82 | 84 |

| Field | Journal | 1996–2012 (max) | 2013 | 2014 | 2015 | 2016 | 2017 | 2018 | 2019 | 2020 | 2021 | 2022 | 2023 | 2024 | 2025 |
|---|---|---|---|---|---|---|---|---|---|---|---|---|---|---|---|
| Orthopaedics | J Bone Joint Surg Br | 0 | | | | | | | | | | | | | |
| Orthopaedics | J Orthop Res | 0 | 0 | 0 | 51† | 100 | 100 | 100 | 100 | 100 | 100 | 100 | 100 | 100 | 100 |
| Pediatrics | Arch Dis Child | 0 | 0 | 49 | 100 | 100 | 100 | 100 | 100 | 100 | 100 | 100 | 100 | 100 | 100 |
| Pediatrics | Pediatrics | 0 | 0 | 67 | 95 | 96 | 96 | 97 | 98 | 100 | 94 | 91 | 95 | 100 | 100 |
| Psychiatry | Am J Psychiatry | 3 | 1 | 1 | 59† | 99 | 99 | 97 | 99 | 99 | 100 | 100 | 98 | 98 | 95 |
| Psychiatry | Biol Psychiatry | 4 | 0 | 95 | 100 | 100 | 100 | 100 | 100 | 100 | 100 | 100 | 100 | 100 | 100 |
| Psychiatry | Br J Psychiatry | 0 | 0 | 59 | 93 | 97 | 98 | 97 | 97 | 96 | 91 | 89 | 95 | 92 | 98 |
| Radiation oncology | Int J Radiat Oncol Biol Phys | 0 | 1 | 98 | 98 | 100 | 100 | 100 | 100 | 100 | 100 | 100 | 100 | 100 | 100 |
| Radiation oncology | Radiother Oncol | 0 | 1 | 99 | 100 | 100 | 100 | 100 | 100 | 100 | 100 | 100 | 100 | 100 | 100 |
| Respiratory medicine | Am J Respir Crit Care Med | 0 | 0 | 0 | 54† | 94 | 98 | 96 | 98 | 95 | 96 | 95 | 97 | 98 | 93 |
| Respiratory medicine | Chest | 100 | 100 | 98 | 98 | 100 | 100 | 100 | 100 | 100 | 100 | 100 | 100 | 100 | 100 |
| Respiratory medicine | Eur Respir J | 0 | 0 | 48 | 99 | 98 | 95 | 100 | 100 | 98 | 98 | 95 | 95 | 100 | 100 |
| Respiratory medicine | Thorax | 0 | 1 | 54 | 100 | 99 | 100 | 100 | 99 | 100 | 100 | 100 | 100 | 100 | 100 |
| General & GI surgery | Annals of Surgery | 0 | 1 | 0 | 1† | 1† | 0† | 87 | 91 | 89 | 91 | 92 | 94 | 93 | 93 |
| General & GI surgery | British Journal of Surgery | 0 | 0 | 0 | 50† | 100 | 98 | 100 | 100 | 99 | 100 | 99 | 100 | 100 | 100 |
| Urology | Eur Urol | 0 | 1 | 88 | 100 | 100 | 100 | 100 | 100 | 100 | 100 | 100 | 100 | 100 | 100 |
| Urology | J Urol | 0 | 1 | 100 | 100 | 100 | 98 | 99 | 94 | 100 | 99 | 100 | 100 | 98 | 98 |

Pooled over the main-basket journals:

| Year | Articles | Last author with affiliation (%) | Authors with affiliation (%) | Journals below threshold |
|---|---|---|---|---|
| 1996 | 19,344 | 0.0 | 18.1 | 70 |
| 1997 | 20,065 | 0.0 | 17.6 | 70 |
| 1998 | 20,060 | 0.0 | 17.3 | 70 |
| 1999 | 20,743 | 0.0 | 17.0 | 70 |
| 2000 | 21,518 | 1.2 | 17.5 | 69 |
| 2001 | 20,730 | 1.4 | 17.4 | 68 |
| 2002 | 20,987 | 0.6 | 16.3 | 69 |
| 2003 | 21,500 | 0.0 | 15.5 | 69 |
| 2004 | 22,361 | 0.2 | 15.3 | 70 |
| 2005 | 23,533 | 0.1 | 14.7 | 70 |
| 2006 | 22,131 | 0.3 | 14.5 | 70 |
| 2007 | 21,212 | 0.6 | 14.5 | 71 |
| 2008 | 21,214 | 1.1 | 14.6 | 71 |
| 2009 | 21,996 | 1.7 | 14.7 | 70 |
| 2010 | 21,617 | 1.3 | 14.1 | 73 |
| 2011 | 21,893 | 2.7 | 14.9 | 72 |
| 2012 | 21,300 | 3.2 | 15.2 | 71 |
| 2013 | 20,329 | 4.2 | 15.3 | 71 |
| 2014 | 19,688 | 48.1 | 54.6 | 52 |
| 2015 | 18,814 | 78.6 | 83.0 | 27 |
| 2016 | 18,660 | 93.9 | 94.9 | 4 |
| 2017 | 17,926 | 93.7 | 95.7 | 4 |
| 2018 | 18,051 | 96.4 | 97.4 | 3 |
| 2019 | 17,814 | 96.3 | 97.6 | 2 |
| 2020 | 19,353 | 96.0 | 97.4 | 3 |
| 2021 | 20,549 | 96.9 | 98.2 | 4 |
| 2022 | 19,975 | 97.0 | 98.1 | 2 |
| 2023 | 20,139 | 97.1 | 98.1 | 3 |
| 2024 | 18,332 | 97.3 | 98.3 | 1 |
| 2025 | 21,921 | 96.8 | 98.0 | 2 |

Note: For Obstet Gynecol, the coverage of last-author affiliations in 2015–2025 was at most 8.2% (8.0% in 2025), so the journal was excluded from the last-author and fractional-counting comparison in all years. Other journal-years from 2015 onward with coverage below 80% (excluded from the comparison): AJR Am J Roentgenol (2015), Acta Neurochir (Wien) (2015), Allergy (2015), Am J Psychiatry (2015), Am J Respir Crit Care Med (2015), Anesthesiology (2015–2021, 2025), Ann Neurol (2015), Annals of Surgery (2015–2017), Arthritis Care Res (Hoboken) (2015), Arthritis Rheumatol (2015), BJOG (2015), Br J Dermatol (2015), Br J Haematol (2015), British Journal of Surgery (2015), Diabetologia (2015), Eur Heart J (2015), Eur J Nucl Med Mol Imaging (2015), Eur Radiol (2015), Hepatology (2015), J Bone Joint Surg Am (2017, 2020–2021, 2023), J Clin Endocrinol Metab (2015), J Neurosurg (2015), J Neurosurg Pediatr (2015), J Neurosurg Spine (2015, 2018, 2021), J Orthop Res (2015), Neurosurgery (2015–2016), Oper Neurosurg (2022–2023), Radiology (2015). Columns of the summary table: Articles, original articles of the main basket (including records without an abstract); Last author with affiliation, the percentage of articles with at least two individual authors in which the last author has an affiliation; Authors with affiliation, 100 × individual authors with an affiliation / all individual authors; Journals below threshold, the number of journals whose last-author coverage in that year is below 80%.

**Table S4. All countries: SFJ output and share, 24 specialties pooled (main analysis)**

| Rank | Country | Articles 1996–2025 | Specialties with ≥1 article | Share 1996–2000, % | Share 2021–2025, % | Relative change, % [95% CI] | Per million per year, 2021–2025 | Per-capita rank (pop. ≥1 million) |
|---|---|---|---|---|---|---|---|---|
| 1 | United States (US) | 211,597 | 24 | 39.21 | 37.69 | −4 [−5, −3] | 17.34 | 6 |
| 2 | United Kingdom (GB) | 47,877 | 24 | 10.19 | 7.18 | −30 [−32, −27] | 16.27 | 8 |
| 3 | Germany (DE) | 35,128 | 24 | 6.35 | 5.23 | −18 [−21, −14] | 9.72 | 16 |
| 4 | Japan (JP) | 27,772 | 24 | 7.44 | 3.07 | −59 [−61, −57] | 3.82 | 23 |
| 5 | France (FR) | 24,684 | 24 | 4.73 | 4.09 | −14 [−17, −10] | 9.27 | 17 |
| 6 | Netherlands (NL) | 24,325 | 24 | 3.85 | 4.02 | +4 [−1, +9] | 34.89 | 2 |
| 7 | Italy (IT) | 22,603 | 24 | 4.78 | 2.96 | −38 [−41, −35] | 7.79 | 20 |
| 8 | Canada (CA) | 21,218 | 24 | 3.85 | 3.61 | −6 [−11, −2] | 13.97 | 10 |
| 9 | China (CN) | 16,320 | 24 | 0.13 | 9.68 | +7480 [+6231, +8976] | 1.06 | 30 |
| 10 | Australia (AU) | 13,553 | 24 | 1.94 | 2.55 | +31 [+23, +40] | 14.84 | 9 |
| 11 | South Korea (KR) | 11,020 | 24 | 0.59 | 2.74 | +361 [+320, +406] | 8.22 | 18 |
| 12 | Spain (ES) | 10,939 | 24 | 1.93 | 1.91 | −1 [−8, +6] | 6.11 | 22 |
| 13 | Sweden (SE) | 10,677 | 24 | 2.30 | 1.69 | −27 [−31, −21] | 24.85 | 4 |
| 14 | Switzerland (CH) | 9,123 | 24 | 1.39 | 1.79 | +29 [+19, +39] | 31.12 | 3 |
| 15 | Denmark (DK) | 7,717 | 24 | 1.12 | 1.83 | +64 [+51, +77] | 47.82 | 1 |
| 16 | Belgium (BE) | 6,503 | 24 | 1.27 | 0.90 | −29 [−36, −22] | 11.79 | 12 |
| 17 | Austria (AT) | 5,434 | 24 | 1.04 | 0.79 | −25 [−32, −17] | 13.40 | 11 |
| 18 | Finland (FI) | 5,075 | 24 | 1.33 | 0.63 | −53 [−57, −48] | 17.46 | 5 |
| 19 | Taiwan (TW) | 5,046 | 24 | 0.70 | 0.67 | −4 [−14, +8] | | |
| 20 | Israel (IL) | 4,484 | 24 | 0.98 | 0.71 | −27 [−34, −19] | 11.29 | 14 |
| 21 | Norway (NO) | 3,578 | 24 | 0.50 | 0.60 | +19 [+5, +35] | 16.87 | 7 |
| 22 | Hong Kong (HK) | 2,910 | 24 | 0.41 | 0.55 | +36 [+18, +56] | 11.44 | 13 |
| 23 | Brazil (BR) | 2,847 | 24 | 0.32 | 0.49 | +56 [+34, +81] | 0.36 | 43 |
| 24 | India (IN) | 2,550 | 24 | 0.27 | 0.66 | +141 [+108, +180] | 0.07 | 87 |
| 25 | Türkiye (TR) | 2,546 | 24 | 0.42 | 0.41 | −3 [−17, +12] | 0.74 | 35 |
| 26 | Greece (GR) | 2,231 | 24 | 0.39 | 0.21 | −46 [−55, −35] | 3.14 | 24 |
| 27 | Ireland (IE) | 1,805 | 24 | 0.29 | 0.27 | −6 [−21, +13] | 7.92 | 19 |
| 28 | Singapore (SG) | 1,507 | 24 | 0.13 | 0.39 | +195 [+139, +262] | 10.50 | 15 |
| 29 | New Zealand (NZ) | 1,439 | 24 | 0.24 | 0.21 | −11 [−27, +8] | 6.39 | 21 |
| 30 | South Africa (ZA) | 1,143 | 24 | 0.21 | 0.23 | +10 [−10, +35] | 0.56 | 40 |
| 31 | Poland (PL) | 1,087 | 24 | 0.14 | 0.19 | +31 [+4, +66] | 0.78 | 33 |
| 32 | Portugal (PT) | 693 | 24 | 0.07 | 0.17 | +127 [+69, +204] | 2.44 | 25 |
| 33 | Czechia (CZ) | 627 | 24 | 0.06 | 0.13 | +101 [+46, +178] | 1.82 | 26 |
| 34 | Argentina (AR) | 605 | 24 | 0.14 | 0.09 | −38 [−53, −17] | 0.31 | 46 |
| 35 | Thailand (TH) | 579 | 24 | 0.08 | 0.14 | +64 [+23, +120] | 0.30 | 47 |
| 36 | Egypt (EG) | 569 | 23 | 0.08 | 0.09 | +21 [−13, +68] | 0.12 | 69 |
| 36 | Hungary (HU) | 569 | 24 | 0.11 | 0.05 | −51 [−66, −29] | 0.83 | 32 |
| 36 | Mexico (MX) | 569 | 24 | 0.10 | 0.09 | −13 [−36, +19] | 0.11 | 77 |
| 39 | Iran, Islamic Republic of (IR) | 487 | 24 | 0.02 | 0.11 | +443 [+230, +792] | 0.19 | 55 |
| 40 | Chile (CL) | 385 | 23 | 0.06 | 0.07 | +26 [−13, +82] | 0.58 | 39 |
| 41 | Saudi Arabia (SA) | 348 | 24 | 0.10 | 0.06 | −45 [−62, −21] | 0.25 | 51 |
| 42 | Russian Federation (RU) | 212 | 23 | 0.04 | 0.08 | +121 [+46, +236] | 0.09 | 79 |
| 43 | Slovenia (SI) | 206 | 23 | 0.03 | 0.02 | −30 [−61, +26] | 1.70 | 27 |
| 44 | Kenya (KE) | 191 | 16 | 0.02 | 0.04 | +79 [+3, +211] | 0.11 | 72 |
| 45 | Iceland (IS) | 188 | 19 | 0.03 | 0.03 | +13 [−34, +92] | 13.55 | |
| 46 | Malaysia (MY) | 164 | 22 | 0.01 | 0.02 | +77 [−12, +259] | 0.11 | 75 |
| 47 | Lebanon (LB) | 162 | 24 | 0.01 | 0.03 | +167 [+26, +463] | 0.76 | 34 |
| 48 | Pakistan (PK) | 158 | 22 | 0.01 | 0.04 | +186 [+53, +434] | 0.03 | 109 |
| 49 | Uganda (UG) | 150 | 18 | 0.004 | 0.05 | +1143 [+345, +3370]† | 0.17 | 58 |
| 50 | Colombia (CO) | 145 | 20 | 0.02 | 0.04 | +67 [−4, +194] | 0.11 | 73 |
| 51 | Nigeria (NG) | 133 | 20 | 0.01 | 0.05 | +304 [+112, +670] | 0.04 | 101 |
| 52 | Croatia (HR) | 132 | 23 | 0.04 | 0.02 | −59 [−78, −22] | 0.67 | 37 |
| 53 | Serbia (RS) | 121 | 21 | 0.01 | 0.01 | +167 [−7, +668]† | 0.33 | 44 |
| 54 | Romania (RO) | 112 | 19 | 0.02 | 0.02 | +29 [−36, +162] | 0.17 | 59 |
| 55 | Viet Nam (VN) | 104 | 13 | 0.01 | 0.02 | +143 [+9, +440]† | 0.04 | 99 |
| 56 | Peru (PE) | 103 | 14 | 0.02 | 0.02 | +15 [−41, +122] | 0.10 | 78 |
| 57 | Bangladesh (BD) | 102 | 10 | 0.01 | 0.03 | +132 [+16, +367] | 0.03 | 108 |
| 58 | Malawi (MW) | 97 | 14 | 0.01 | 0.02 | +240 [+22, +843]† | 0.13 | 67 |
| 59 | Venezuela, Bolivarian Republic of (VE) | 89 | 14 | 0.03 | 0.00 | −100 [−100, −70]† | 0.00 | 129 |
| 60 | Gambia (GM) | 82 | 7 | 0.01 | 0.02 | +97 [−18, +375]† | 0.96 | 31 |
| 61 | Qatar (QA) | 73 | 19 | 0.001 | 0.03 | +2447 [+243, +18832]† | 1.54 | 28 |
| 62 | Ghana (GH) | 70 | 15 | 0.01 | 0.02 | +337 [+62, +1076]† | 0.11 | 76 |
| 63 | Uruguay (UY) | 69 | 16 | 0.02 | 0.003 | −89 [−98, −55]† | 0.12 | 70 |
| 64 | Kuwait (KW) | 68 | 18 | 0.02 | 0.01 | −57 [−83, +9]† | 0.25 | 50 |
| 64 | Tunisia (TN) | 68 | 17 | 0.01 | 0.004 | −55 [−88, +71]† | 0.05 | 92 |
| 66 | Estonia (EE) | 63 | 17 | 0.01 | 0.01 | −33 [−77, +101]† | 0.74 | 36 |

| Rank | Country | Articles 1996–2025 | Specialties with ≥1 article | Share 1996–2000, % | Share 2021–2025, % | Relative change, % [95% CI] | Per million per year, 2021–2025 | Per-capita rank (pop. ≥1 million) |
|---|---|---|---|---|---|---|---|---|
| 66 | Yugoslavia, (Socialist) Federal Republic of (historical) (YUCS) | 63 | 13 | 0.05 | 0.00 | −100 [−100, −78]† | | |
| 68 | Tanzania, United Republic of (TZ) | 62 | 13 | 0.002 | 0.01 | +446 [+18, +2426]† | 0.03 | 107 |
| 69 | Bulgaria (BG) | 61 | 16 | 0.01 | 0.01 | −24 [−75, +132]† | 0.15 | 65 |
| 70 | Ethiopia (ET) | 58 | 14 | 0.004 | 0.01 | +233 [+6, +947]† | 0.02 | 116 |
| 71 | Indonesia (ID) | 57 | 12 | 0.01 | 0.01 | +102 [−27, +456]† | 0.01 | 125 |
| 71 | Slovakia (SK) | 57 | 15 | 0.01 | 0.01 | −39 [−77, +62]† | 0.22 | 53 |
| 73 | Lithuania (LT) | 54 | 18 | 0.01 | 0.01 | +82 [−35, +411]† | 0.63 | 38 |
| 74 | United Arab Emirates (AE) | 52 | 18 | 0.01 | 0.02 | +21 [−46, +170] | 0.23 | 52 |
| 75 | Philippines (PH) | 51 | 14 | 0.01 | 0.02 | +76 [−18, +280] | 0.03 | 106 |
| 76 | Luxembourg (LU) | 47 | 11 | 0.003 | 0.02 | +506 [+76, +1994]† | 4.51 | |
| 77 | Jamaica (JM) | 46 | 10 | 0.01 | 0.01 | −29 [−72, +80]† | 0.49 | 41 |
| 78 | Zimbabwe (ZW) | 45 | 9 | 0.02 | 0.01 | −55 [−82, +16]† | 0.07 | 84 |
| 79 | Puerto Rico (PR) | 41 | 12 | 0.002 | 0.01 | +264 [−27, +1702]† | 0.37 | 42 |
| 80 | Cuba (CU) | 37 | 12 | 0.01 | 0.001 | −85 [−98, +21]† | 0.02 | 114 |
| 80 | Cyprus (CY) | 37 | 14 | 0.003 | 0.01 | +223 [−14, +1119]† | 1.19 | 29 |
| 80 | Sri Lanka (LK) | 37 | 12 | 0.002 | 0.01 | +264 [−27, +1702]† | 0.05 | 91 |
| 80 | Nepal (NP) | 37 | 10 | 0.003 | 0.01 | +264 [−2, +1244]† | 0.06 | 89 |
| 80 | Zambia (ZM) | 37 | 7 | 0.003 | 0.02 | +425 [+50, +1744]† | 0.13 | 68 |
| 85 | Ecuador (EC) | 36 | 12 | 0.01 | 0.01 | +21 [−57, +246]† | 0.08 | 83 |
| 86 | Gabon (GA) | 34 | 1 | 0.002 | 0.001 | −39 [−95, +569]† | 0.08 | 81 |
| 86 | Senegal (SN) | 34 | 6 | 0.003 | 0.004 | +21 [−76, +501]† | 0.03 | 102 |
| 88 | Burkina Faso (BF) | 32 | 4 | 0.002 | 0.01 | +324 [−12, +1943]† | 0.06 | 88 |
| 89 | Jordan (JO) | 31 | 15 | 0.004 | 0.01 | +203 [−5, +867]† | 0.18 | 56 |
| 90 | Mali (ML) | 30 | 4 | 0.003 | 0.01 | +304 [+11, +1369]† | 0.08 | 80 |
| 91 | Morocco (MA) | 29 | 12 | 0.01 | 0.001 | −76 [−97, +108]† | 0.01 | 127 |
| 92 | Congo (CG) | 28 | 5 | 0.01 | 0.01 | +1 [−69, +231]† | 0.16 | 62 |
| 92 | Cameroon (CM) | 28 | 6 | 0.01 | 0.01 | −51 [−85, +55]† | 0.03 | 104 |
| 92 | Mozambique (MZ) | 28 | 6 | 0.001 | 0.01 | +1113 [+55, +9373]† | 0.06 | 90 |
| 92 | Ukraine (UA) | 28 | 10 | 0.003 | 0.01 | +223 [−14, +1119]† | 0.04 | 94 |
| 96 | Cambodia (KH) | 24 | 4 | 0.001 | 0.01 | +385 [−46, +4240]† | 0.05 | 93 |
| 97 | Rwanda (RW) | 23 | 7 | 0.00 | 0.01 | n.e. | 0.16 | 64 |
| 98 | Guinea-Bissau (GW) | 19 | 5 | 0.00 | 0.004 | n.e. | 0.28 | 48 |
| 98 | Oman (OM) | 19 | 11 | 0.01 | 0.003 | −51 [−91, +150]† | 0.08 | 82 |
| 100 | Iraq (IQ) | 18 | 11 | 0.004 | 0.003 | −39 [−89, +231]† | 0.01 | 123 |
| 100 | Malta (MT) | 18 | 11 | 0.003 | 0.003 | −19 [−86, +384]† | 0.73 | |
| 100 | Papua New Guinea (PG) | 18 | 3 | 0.00 | 0.003 | n.e. | 0.04 | 98 |
| 103 | Sudan (SD) | 17 | 9 | 0.01 | 0.01 | −3 [−74, +261]† | 0.02 | 117 |
| 104 | Bosnia and Herzegovina (BA) | 16 | 9 | 0.00 | 0.00 | n.e. | 0.00 | 129 |
| 104 | Botswana (BW) | 16 | 5 | 0.00 | 0.01 | n.e. | 0.32 | 45 |
| 104 | Latvia (LV) | 16 | 8 | 0.003 | 0.003 | −19 [−86, +384]† | 0.21 | 54 |
| 104 | Nicaragua (NI) | 16 | 5 | 0.003 | 0.01 | +62 [−64, +622]† | 0.12 | 71 |
| 108 | French Guiana (GF) | 15 | 2 | 0.002 | 0.001 | −39 [−95, +569]† | | |
| 109 | Côte d'Ivoire (CI) | 13 | 4 | 0.001 | 0.003 | +143 [−78, +2575]† | 0.01 | 121 |
| 109 | Sierra Leone (SL) | 13 | 5 | 0.00 | 0.001 | n.e. | 0.02 | 112 |
| 111 | Costa Rica (CR) | 12 | 6 | 0.004 | 0.001 | −70 [−97, +171]† | 0.04 | 96 |
| 111 | Madagascar (MG) | 12 | 3 | 0.001 | 0.01 | +385 [−46, +4240]† | 0.03 | 111 |
| 113 | Barbados (BB) | 11 | 6 | 0.001 | 0.00 | −100 [−98, +892]† | 0.00 | |
| 114 | Benin (BJ) | 10 | 5 | 0.002 | 0.001 | −39 [−95, +569]† | 0.01 | 119 |
| 114 | Belarus (BY) | 10 | 7 | 0.001 | 0.00 | −100 [−98, +892]† | 0.00 | 129 |
| 114 | Georgia (GE) | 10 | 4 | 0.00 | 0.004 | n.e. | 0.16 | 63 |
| 114 | Montenegro (ME) | 10 | 6 | 0.00 | 0.00 | n.e. | 0.00 | |
| 114 | Panama (PA) | 10 | 4 | 0.00 | 0.004 | n.e. | 0.13 | 66 |
| 119 | Algeria (DZ) | 9 | 7 | 0.01 | 0.00 | −100 [−99, +99]† | 0.00 | 129 |
| 119 | North Macedonia (MK) | 9 | 3 | 0.001 | 0.001 | +21 [−92, +1839]† | 0.11 | 74 |
| 121 | Albania (AL) | 8 | 4 | 0.002 | 0.003 | +21 [−83, +761]† | 0.17 | 60 |
| 121 | Bolivia, Plurinational State of (BO) | 8 | 4 | 0.001 | 0.003 | +143 [−78, +2575]† | 0.03 | 103 |
| 121 | Guatemala (GT) | 8 | 4 | 0.00 | 0.001 | n.e. | 0.01 | 122 |
| 121 | Haiti (HT) | 8 | 5 | 0.001 | 0.001 | +21 [−92, +1839]† | 0.02 | 115 |
| 121 | Macao (MO) | 8 | 6 | 0.00 | 0.01 | n.e. | 2.05 | |
| 126 | Lao People's Democratic Republic (LA) | 7 | 2 | 0.00 | 0.001 | n.e. | 0.03 | 110 |
| 126 | Monaco (MC) | 7 | 7 | 0.00 | 0.003 | n.e. | 10.34 | |
| 126 | Moldova, Republic of (MD) | 7 | 5 | 0.001 | 0.003 | +143 [−78, +2575]† | 0.16 | 61 |
| 126 | Niger (NE) | 7 | 4 | 0.00 | 0.003 | n.e. | 0.02 | 118 |

| Rank | Country | Articles 1996–2025 | Specialties with ≥1 article | Share 1996–2000, % | Share 2021–2025, % | Relative change, % [95% CI] | Per million per year, 2021–2025 | Per-capita rank (pop. ≥1 million) |
|---|---|---|---|---|---|---|---|---|
| 130 | Bahrain (BH) | 6 | 3 | 0.00 | 0.003 | n.e. | 0.26 | 49 |
| 130 | Dominican Republic (DO) | 6 | 3 | 0.002 | 0.003 | +21 [−83, +761]† | 0.04 | 100 |
| 130 | Guinea (GN) | 6 | 1 | 0.00 | 0.001 | n.e. | 0.01 | 120 |
| 130 | Kyrgyzstan (KG) | 6 | 2 | 0.002 | 0.001 | −39 [−95, +569]† | 0.03 | 105 |
| 130 | Kazakhstan (KZ) | 6 | 4 | 0.001 | 0.01 | +385 [−46, +4240]† | 0.04 | 95 |
| 130 | Mongolia (MN) | 6 | 5 | 0.00 | 0.00 | n.e. | 0.00 | 129 |
| 130 | Togo (TG) | 6 | 2 | 0.00 | 0.004 | n.e. | 0.07 | 86 |
| 130 | Trinidad and Tobago (TT) | 6 | 4 | 0.00 | 0.00 | n.e. | 0.00 | 129 |
| 138 | Grenada (GD) | 5 | 2 | 0.00 | 0.003 | n.e. | 3.42 | |
| 138 | Guadeloupe (GP) | 5 | 5 | 0.00 | 0.00 | n.e. | | |
| 138 | Liberia (LR) | 5 | 2 | 0.00 | 0.003 | n.e. | 0.07 | 85 |
| 138 | Myanmar (MM) | 5 | 2 | 0.00 | 0.00 | n.e. | 0.00 | 129 |
| 138 | Martinique (MQ) | 5 | 4 | 0.00 | 0.00 | n.e. | | |
| 143 | Afghanistan (AF) | 4 | 3 | 0.00 | 0.001 | n.e. | 0.005 | 128 |
| 143 | Armenia (AM) | 4 | 2 | 0.002 | 0.00 | −100 [−99, +405]† | 0.00 | 129 |
| 143 | Curaçao (CW) | 4 | 4 | 0.002 | 0.00 | −100 [−99, +405]† | 0.00 | |
| 143 | Faroe Islands (FO) | 4 | 3 | 0.00 | 0.01 | n.e. | 14.75 | |
| 143 | Syrian Arab Republic (SY) | 4 | 2 | 0.00 | 0.001 | n.e. | 0.01 | 124 |
| 143 | Chad (TD) | 4 | 3 | 0.001 | 0.00 | −100 [−98, +892]† | 0.00 | 129 |
| 149 | Angola (AO) | 3 | 1 | 0.001 | 0.001 | +21 [−92, +1839]† | 0.01 | 126 |
| 149 | Honduras (HN) | 3 | 3 | 0.001 | 0.001 | +21 [−92, +1839]† | 0.02 | 113 |
| 149 | New Caledonia (NC) | 3 | 1 | 0.00 | 0.00 | n.e. | 0.00 | |
| 149 | French Polynesia (PF) | 3 | 2 | 0.001 | 0.00 | −100 [−98, +892]† | 0.00 | |
| 149 | Palestine, State of (PS) | 3 | 3 | 0.001 | 0.001 | +21 [−92, +1839]† | 0.04 | 97 |
| 149 | Réunion (RE) | 3 | 3 | 0.00 | 0.00 | n.e. | | |
| 155 | Central African Republic (CF) | 2 | 2 | 0.001 | 0.00 | −100 [−98, +892]† | 0.00 | 129 |
| 155 | Guam (GU) | 2 | 2 | 0.00 | 0.00 | n.e. | 0.00 | |
| 155 | Guyana (GY) | 2 | 1 | 0.00 | 0.00 | n.e. | 0.00 | |
| 155 | Libya (LY) | 2 | 1 | 0.001 | 0.00 | −100 [−98, +892]† | 0.00 | 129 |
| 155 | Mauritius (MU) | 2 | 2 | 0.001 | 0.00 | −100 [−98, +892]† | 0.00 | 129 |
| 155 | Namibia (NA) | 2 | 2 | 0.00 | 0.00 | n.e. | 0.00 | 129 |
| 155 | Somalia (SO) | 2 | 1 | 0.00 | 0.00 | n.e. | 0.00 | 129 |
| 155 | Tonga (TO) | 2 | 2 | 0.00 | 0.00 | n.e. | 0.00 | |
| 163 | Azerbaijan (AZ) | 1 | 1 | 0.00 | 0.00 | n.e. | 0.00 | 129 |
| 163 | Burundi (BI) | 1 | 1 | 0.00 | 0.00 | n.e. | 0.00 | 129 |
| 163 | Bermuda (BM) | 1 | 1 | 0.001 | 0.00 | −100 [−98, +892]† | 0.00 | |
| 163 | Brunei Darussalam (BN) | 1 | 1 | 0.00 | 0.00 | n.e. | 0.00 | |
| 163 | Bahamas (BS) | 1 | 1 | 0.00 | 0.001 | n.e. | 0.50 | |
| 163 | Czechoslovakia, Czechoslovak Socialist Republic (historical) (CSHH) | 1 | 1 | 0.001 | 0.00 | −100 [−98, +892]† | | |
| 163 | Djibouti (DJ) | 1 | 1 | 0.00 | 0.001 | n.e. | 0.17 | 57 |
| 163 | Eritrea (ER) | 1 | 1 | 0.00 | 0.00 | n.e. | 0.00 | 129 |
| 163 | Gibraltar (GI) | 1 | 1 | 0.00 | 0.00 | n.e. | 0.00 | |
| 163 | Greenland (GL) | 1 | 1 | 0.00 | 0.00 | n.e. | 0.00 | |
| 163 | Cayman Islands (KY) | 1 | 1 | 0.00 | 0.00 | n.e. | 0.00 | |
| 163 | Solomon Islands (SB) | 1 | 1 | 0.00 | 0.00 | n.e. | 0.00 | |
| 163 | Seychelles (SC) | 1 | 1 | 0.001 | 0.00 | −100 [−98, +892]† | 0.00 | |
| 163 | San Marino (SM) | 1 | 1 | 0.00 | 0.001 | n.e. | 5.88 | |
| 163 | El Salvador (SV) | 1 | 1 | 0.00 | 0.00 | n.e. | 0.00 | 129 |
| 163 | Tajikistan (TJ) | 1 | 1 | 0.001 | 0.00 | −100 [−98, +892]† | 0.00 | 129 |
| 163 | Uzbekistan (UZ) | 1 | 1 | 0.001 | 0.00 | −100 [−98, +892]† | 0.00 | 129 |
| 163 | Yemen (YE) | 1 | 1 | 0.00 | 0.00 | n.e. | 0.00 | 129 |
| 163 | Mayotte (YT) | 1 | 1 | 0.00 | 0.00 | n.e. | | |

Rank: competition rank of cumulative articles 1996–2025. Shares are pooled over 5-year periods. † fewer than 10 articles in a period. n.e., not estimable (no article in 1996–2000). For countries with no article in 2021–2025 the point estimate is −100% and the interval is computed after the Haldane–Anscombe correction (0.5 added to J and 1 added to W in both periods), so it does not contain the point estimate. Shares that round to zero but are not zero are shown with additional decimals. Per-capita output uses World Bank SP.POP.TOTL (2021–2025); blank where WDI has no population (e.g., Taiwan), and 0.00 where the country had no article in 2021–2025.

#### Table S5. Relative change in SFJ share by country and specialty, 1996–2000 → 2021–2025 (%, 95% CI)

| Specialty | US | GB | DE | JP | FR | NL | IT | CA | CN | AU | KR | ES | SE | CH | DK |
|---|---|---|---|---|---|---|---|---|---|---|---|---|---|---|---|
| Allergy, immunology & rheumatology | +34 [+25, +43] | −39 [−47, −29] | +2 [−14, +21] | −65 [−71, −57] | −0.2 [−19, +22] | −38 [−49, −24] | −48 [−59, −35] | −7 [−24, +14] | +13238 [+3222, +53448]† | +44 [+11, +86] | +219 [+94, +423] | −33 [−48, −15] | −43 [−55, −28] | +66 [+18, +133] | +2 [−27, +42] |
| Anesthesiology | −7 [−16, +3] | −43 [−54, −31] | −31 [−48, −7] | −84 [−90, −74] | −12 [−34, +16] | +82 [+29, +157] | +112 [+18, +279] | +62 [+18, +124] | +10638 [+3327, +33546]† | +137 [+62, +249] | +526 [+223, +1114] | +58 [−17, +202] | −3 [−38, +52] | +25 [−17, +88] | +76 [+5, +197] |
| Cardiology | −10 [−15, −5] | +44 [+24, +67] | −29 [−40, −16] | −82 [−87, −75] | −30 [−45, −12] | −22 [−37, −3] | −50 [−60, −37] | +10 [−11, +36] | +13773 [+5067, +37148]† | +86 [+35, +156] | +1528 [+738, +3061] | +73 [+26, +138] | +24 [−5, +63] | +41 [+2, +96] | +419 [+289, +592] |
| Dermatology | +13 [+4, +22] | −48 [−55, −38] | −34 [−45, −21] | −60 [−68, −50] | +6 [−17, +34] | +12 [−18, +51] | −51 [−67, −29] | +28 [−14, +90] | +18083 [+4428, +72918]† | +18 [−18, +69] | +171 [+79, +312] | +94 [+22, +210] | −40 [−60, −10] | −17 [−48, +32] | +18 [−19, +72] |
| Diabetes & endocrinology | −10 [−15, −5] | −23 [−32, −12] | −28 [−38, −16] | −63 [−69, −56] | −23 [−36, −9] | +28 [+8, +53] | −50 [−57, −42] | −5 [−22, +16] | +8739 [+4305, +17636]† | +19 [−3, +45] | +473 [+267, +795] | +1 [−21, +29] | −20 [−33, −5] | +15 [−19, +63] | +49 [+26, +76] |
| Diagnostic radiology | −62 [−64, −59] | −3 [−23, +21] | +1 [−12, +15] | −55 [−62, −46] | +11 [−7, +32] | +68 [+35, +109] | +10 [−11, +36] | −27 [−44, −6] | +18320 [+8675, +38564]† | −1 [−53, +109] | +194 [+148, +248] | +6 [−25, +51] | −26 [−51, +11] | +13 [−14, +47] | +72 [−23, +283]† |
| Emergency medicine | −34 [−40, −27] | −20 [−33, −6] | +144 [−37, +839]† | +1466 [+107, +11733]† | +213 [+14, +758]† | +1623 [+315, +7059]† | +1989 [+181, +15428]† | +97 [+23, +214] | n.e. | +195 [+85, +370] | n.e. | n.e. | n.e. | +178 [−26, +946]† | n.e. |
| Gastroenterology & hepatology | +20 [+12, +27] | −50 [−57, −42] | −32 [−41, −22] | −61 [−66, −55] | −46 [−54, −36] | +46 [+22, +75] | −42 [−52, −31] | −28 [−43, −9] | +12611 [+6493, +24404]† | −15 [−35, +11] | +428 [+281, +634] | −26 [−39, −11] | −50 [−65, −28] | −50 [−65, −28] | −2 [−29, +34] |
| Hematology | −2 [−7, +4] | −31 [−39, −21] | +3 [−12, +20] | −60 [−66, −52] | −7 [−19, +8] | −45 [−56, −30] | −23 [−34, −10] | −23 [−39, −4] | +8667 [+4255, +17552]† | +61 [+26, +105] | +349 [+113, +846] | +90 [+47, +146] | −33 [−52, −7] | +12 [−19, +54] | +144 [+61, +268] |
| Infectious diseases | −12 [−15, −8] | +16 [−3, +40] | −38 [−51, −21] | −36 [−53, −14] | −10 [−24, +7] | −17 [−32, +2] | −57 [−67, −45] | −18 [−33, +1] | +2394 [+1080, +5174]† | +99 [+46, +172] | +761 [+300, +1751]† | +38 [+9, +77] | −45 [−59, −27] | +54 [+16, +105] | +153 [+74, +270] |
| Nephrology | +0.1 [−8, +8] | −24 [−38, −7] | −24 [−35, −11] | −42 [−53, −30] | +36 [+12, +65] | +17 [−4, +42] | −48 [−60, −33] | −4 [−28, +29] | +4774 [+2308, +9764]† | +40 [+4, +88] | +243 [+114, +449] | −17 [−38, +11] | −34 [−54, −6] | +33 [−8, +93] | +18 [−23, +81] |
| Neurology | −14 [−18, −10] | −15 [−26, −4] | −10 [−23, +5] | −70 [−77, −62] | +10 [−9, +33] | +32 [+8, +62] | −24 [−37, −9] | +8 [−9, +29] | +5618 [+2032, +15239]† | +32 [+1, +71] | +370 [+180, +688] | +57 [+16, +113] | +24 [−10, +71] | +108 [+44, +199] | +124 [+51, +233] |
| Neurosurgery | +14 [+8, +20] | −21 [−39, +2] | −45 [−53, −36] | −54 [−60, −48] | +20 [−9, +58] | −16 [−40, +19] | −11 [−31, +16] | −24 [−40, −4] | +1379 [+771, +2411] | +21 [−36, +127] | +315 [+168, +543] | −17 [−44, +23] | −20 [−42, +11] | +101 [+36, +198] | +53 [−13, +171] |
| Nuclear medicine | −25 [−32, −17] | −62 [−72, −47] | +67 [+43, +96] | −87 [−90, −83] | −27 [−43, −7] | +17 [−3, +43] | −22 [−39, +1] | −30 [−51, +2] | +7811 [+3446, +17549]† | +34 [−9, +98] | +3 [−35, +64] | −52 [−73, −12] | −34 [−56, −2] | +209 [+109, +358] | +156 [+30, +403] |
| Obstetrics & gynecology | −3 [−7, +1] | −23 [−33, −12] | −67 [−82, −42] | −73 [−83, −57] | +149 [+85, +235] | +26 [−4, +66] | −51 [−65, −31] | +34 [+5, +69] | +7202 [+2227, +22816]† | +63 [+19, +124] | −5 [−50, +83] | +106 [+25, +239] | +6 [−21, +43] | −52 [−75, −7] | +86 [+22, +184] |
| Medical oncology | +17 [+9, +24] | −35 [−50, −17] | −9 [−28, +16] | +7 [−26, +56] | +2 [−18, +28] | −38 [−53, −18] | −52 [−62, −40] | −30 [−47, −6] | n.e. | +71 [+14, +157] | +3705 [+417, +27919]† | +69 [+17, +145] | −35 [−63, +16] | −42 [−64, −6] | +1 [−44, +84] |
| Ophthalmology | −45 [−50, −39] | −4 [−15, +8] | −49 [−66, −23] | −38 [−58, −9] | +22 [−26, +103] | −10 [−49, +60] | +44 [−1, +109] | −40 [−63, −4] | +2906 [+1239, +6647]† | +28 [−13, +88] | +1775 [+491, +5849]† | +29 [−31, +141] | −17 [−64, +90] | −2 [−56, +118] | +49 [−50, +344]† |
| Orthopaedics | −9 [−14, −5] | −41 [−49, −32] | +19 [−10, +56] | −30 [−42, −16] | +47 [+1, +112] | +41 [+3, +95] | +7 [−30, +65] | −25 [−40, −6] | +10081 [+2439, +40727]† | +41 [+3, +92] | +411 [+230, +691] | +3 [−43, +85] | −62 [−73, −46] | −6 [−31, +28] | +54 [−5, +150] |
| Pediatrics | +22 [+16, +28] | −29 [−38, −19] | −66 [−82, −32] | −67 [−84, −31]† | −5 [−44, +60] | −36 [−61, +6] | −47 [−70, −7] | −6 [−31, +28] | +394 [+7, +2182]† | +50 [+12, +101] | +119 [−60, +1097]† | +166 [+43, +395] | −53 [−74, −15] | −45 [−81, +60]† | −66 [−87, −7]† |
| Psychiatry | −29 [−34, −23] | +18 [+2, +35] | +29 [−6, +77] | −69 [−85, −36]† | +42 [−14, +136] | +73 [+18, +153] | −67 [−85, −28]† | +26 [−7, +70] | +5600 [+1998, +15384]† | +89 [+27, +181] | +1420 [+349, +5051]† | −48 [−77, +17]† | +86 [+19, +190] | +120 [+5, +360] | +192 [+74, +392] |
| Radiation oncology | −29 [−33, −24] | −29 [−44, −11] | −5 [−22, +16] | −54 [−64, −40] | −18 [−36, +5] | +50 [+25, +80] | +34 [−4, +87] | −2 [−20, +20] | +3630 [+1896, +6869] | +18 [−17, +68] | +235 [+110, +435] | +8 [−39, +93] | −79 [−89, −62] | +30 [−9, +86] | +190 [+89, +345] |
| Respiratory medicine | +15 [+9, +23] | +8 [−3, +21] | −5 [−22, +17] | −72 [−79, −63] | −14 [−27, +1] | −32 [−45, −15] | −51 [−62, −37] | −6 [−19, +10] | +3522 [+1812, +6759] | +34 [+8, +65] | +716 [+403, +1226] | −29 [−45, −8] | −36 [−54, −11] | −25 [−49, +11] | +107 [+49, +187] |
| General & GI surgery | +65 [+52, +79] | −70 [−74, −65] | −28 [−47, −2] | −49 [−60, −35] | −13 [−36, +19] | +46 [+16, +83] | +82 [+23, +170] | +323 [+153, +609] | n.e. | −24 [−49, +13] | +644 [+221, +1627]† | −8 [−45, +56] | +36 [−0.4, +87] | +17 [−27, +87] | −26 [−57, +27] |
| Urology | +27 [+20, +35] | +23 [−10, +68] | −38 [−55, −15] | −86 [−92, −75] | −23 [−45, +9] | +2 [−29, +46] | −2 [−29, +34] | +108 [+59, +173] | +13249 [+1733, +97088]† | +26 [−30, +126] | −30 [−71, +67]† | −28 [−58, +23] | −47 [−68, −10] | −59 [−84, +3]† | +26 [−31, +131] |
| All 24 specialties (pooled) | −4 [−5, −3] | −30 [−32, −27] | −18 [−21, −14] | −59 [−61, −57] | −14 [−17, −10] | +4 [−1, +9] | −38 [−41, −35] | −6 [−11, −2] | +7480 [+6231, +8976] | +31 [+23, +40] | +361 [+320, +406] | −1 [−8, +6] | −27 [−31, −21] | +29 [+19, +39] | +64 [+51, +77] |

Relative change = pooled share 2021–2025 / pooled share 1996–2000 − 1 (Katz log 95% CI; Haldane–Anscombe correction when a count is 0). † sparse: fewer than 10 articles in one of the two periods. n.e., not estimable (no article in 1996–2000). Point estimates and interval limits that round to zero but are not zero are shown with additional decimals so that their sign and the classification remain visible. Unfiltered counts of increases by country include sparse cells, for example 21 for China (18 sparse) and 19 for South Korea (5 sparse); the main text counts only non-sparse cells. Country codes: ISO 3166-1 alpha-2.

#### Table S6. Trend models for the SFJ share of the 15 major countries

##### (A) Negative binomial regression of annual counts (offset log basket total) and data-driven joinpoints.

| Country | Specialty | Σ articles | Model | Annual change, %/y [95% CI] | p | q (BH) | α (NB) | Quasi-binomial OR/y [95% CI] | Joinpoints | AAPC 1996–2025, %/y [95% CI] |
|---|---|---|---|---|---|---|---|---|---|---|
| US | All 24 specialties (pooled) | 211,597 | NB2 ML (nm) | −0.06 [−0.18, +0.05] | 0.281 | | 0.0006 | 0.999 [0.997, 1.001] | 2000, 2021 | −0.44 [−0.56, −0.32] |
| US | Allergy, immunology & rheumatology | 9,046 | NB2 ML (bfgs) | +1.32 [+1.05, +1.59] | <0.001 | <0.001 | 0.0002 | 1.019 [1.015, 1.023] | 2001 | +0.92 [+0.57, +1.28] |
| US | Anesthesiology | 3,328 | NB2 ML (bfgs) | −0.12 [−0.67, +0.43] | 0.666 | 0.729 | 0.0081 | 0.997 [0.989, 1.005] | 2006 | −0.26 [−0.65, +0.13] |
| US | Cardiology | 12,692 | quasi-Poisson (NB alpha at Poisson boundary) | −0.34 [−0.50, −0.18] | <0.001 | <0.001 | | 0.994 [0.992, 0.997] | none | −0.34 [−0.56, −0.12] |
| US | Dermatology | 5,693 | NB2 ML (bfgs) | +0.72 [+0.26, +1.19] | 0.002 | 0.005 | 0.0071 | 1.011 [1.003, 1.018] | 2000 | −0.07 [−0.44, +0.30] |
| US | Diabetes & endocrinology | 11,315 | quasi-Poisson (NB alpha at Poisson boundary) | −0.27 [−0.50, −0.03] | 0.025 | 0.040 | 0.0000 | 0.996 [0.993, 1.000] | none | −0.27 [−0.49, −0.04] |
| US | Diagnostic radiology | 11,030 | NB2 ML (bfgs) | −3.10 [−3.60, −2.60] | <0.001 | <0.001 | 0.0120 | 0.954 [0.946, 0.961] | 2003, 2016 | −4.28 [−4.59, −3.97] |
| US | Emergency medicine | 2,691 | NB2 ML (bfgs) | −1.16 [−1.92, −0.39] | 0.003 | 0.006 | 0.0251 | 0.977 [0.962, 0.993] | 2014, 2017 | −1.48 [−2.16, −0.80] |
| US | Gastroenterology & hepatology | 10,657 | NB2 ML (bfgs) | +0.81 [+0.35, +1.27] | <0.001 | 0.001 | 0.0084 | 1.013 [1.006, 1.020] | 2008, 2021 | +0.27 [−0.19, +0.73] |
| US | Hematology | 13,526 | NB2 ML (bfgs) | +0.003 [−0.49, +0.50] | 0.989 | 0.995 | 0.0106 | 1.004 [0.995, 1.012] | 1999, 2009 | −0.59 [−0.89, −0.29] |
| US | Infectious diseases | 14,447 | NB2 ML (bfgs) | −0.66 [−1.07, −0.24] | 0.002 | 0.004 | 0.0086 | 0.990 [0.982, 0.998] | 2011 | −0.63 [−0.84, −0.42] |
| US | Nephrology | 6,962 | NB2 ML (bfgs) | +0.36 [−0.02, +0.76] | 0.066 | 0.096 | 0.0036 | 1.006 [1.000, 1.012] | 2012, 2016 | −0.35 [−0.75, +0.05] |
| US | Neurology | 10,278 | NB2 ML (bfgs) | −0.42 [−0.69, −0.16] | 0.002 | 0.004 | 0.0013 | 0.993 [0.989, 0.998] | 1999 | −1.05 [−1.36, −0.74] |
| US | Neurosurgery | 12,324 | NB2 ML (bfgs) | +0.62 [+0.35, +0.89] | <0.001 | <0.001 | 0.0014 | 1.011 [1.006, 1.016] | none | +0.62 [+0.37, +0.88] |
| US | Nuclear medicine | 3,228 | NB2 ML (bfgs) | −1.09 [−1.54, −0.64] | <0.001 | <0.001 | 0.0033 | 0.986 [0.980, 0.992] | none | −1.10 [−1.50, −0.70] |
| US | Obstetrics & gynecology | 13,522 | NB2 ML (nm) | +0.21 [−0.08, +0.49] | 0.155 | 0.205 | 0.0024 | 1.005 [0.998, 1.012] | 2011, 2018 | −0.36 [−0.66, −0.07] |
| US | Medical oncology | 8,025 | NB2 ML (bfgs) | +0.55 [+0.18, +0.91] | 0.003 | 0.006 | 0.0031 | 1.009 [1.002, 1.016] | 2013 | +0.66 [+0.36, +0.95] |
| US | Ophthalmology | 3,828 | NB2 ML (bfgs) | −1.96 [−2.56, −1.35] | <0.001 | <0.001 | 0.0138 | 0.971 [0.962, 0.981] | 2009, 2014 | −2.68 [−3.27, −2.08] |
| US | Orthopaedics | 12,258 | NB2 ML (bfgs) | −0.28 [−0.62, +0.07] | 0.119 | 0.161 | 0.0044 | 0.996 [0.990, 1.004] | 2011, 2018 | −0.59 [−0.86, −0.32] |
| US | Pediatrics | 9,597 | quasi-Poisson (NB alpha at Poisson boundary) | +0.59 [+0.35, +0.82] | <0.001 | <0.001 | 0.0000 | 1.014 [1.008, 1.019] | 2019 | +0.81 [+0.52, +1.11] |
| US | Psychiatry | 6,525 | NB2 ML (bfgs) | −1.24 [−1.55, −0.92] | <0.001 | <0.001 | 0.0001 | 0.976 [0.971, 0.982] | 1999 | −0.96 [−1.33, −0.59] |
| US | Radiation oncology | 7,849 | NB2 ML (bfgs) | −1.10 [−1.47, −0.73] | <0.001 | <0.001 | 0.0038 | 0.983 [0.976, 0.989] | 2000, 2017 | −1.89 [−2.41, −1.37] |
| US | Respiratory medicine | 8,784 | quasi-Poisson (NB alpha at Poisson boundary) | +0.65 [+0.44, +0.85] | <0.001 | <0.001 | 0.0000 | 1.009 [1.006, 1.012] | none | +0.65 [+0.40, +0.90] |
| US | General & GI surgery | 4,098 | NB2 ML (nm) | +1.80 [+1.29, +2.32] | <0.001 | <0.001 | 0.0079 | 1.029 [1.021, 1.038] | 2013 | +1.92 [+1.58, +2.27] |
| US | Urology | 9,894 | NB2 ML (bfgs) | +1.08 [+0.75, +1.42] | <0.001 | <0.001 | 0.0020 | 1.021 [1.014, 1.028] | 2001 | +0.76 [+0.48, +1.04] |
| GB | All 24 specialties (pooled) | 47,877 | NB2 ML (bfgs) | −1.28 [−1.45, −1.11] | <0.001 | | 0.0011 | 0.986 [0.984, 0.988] | 2009, 2020 | −1.62 [−1.84, −1.40] |
| GB | Allergy, immunology & rheumatology | 2,787 | NB2 ML (bfgs) | −1.54 [−2.11, −0.96] | <0.001 | <0.001 | 0.0063 | 0.983 [0.977, 0.990] | 2017 | −2.12 [−2.76, −1.47] |
| GB | Anesthesiology | 1,340 | NB2 ML (bfgs) | −2.48 [−3.26, −1.70] | <0.001 | <0.001 | 0.0069 | 0.970 [0.962, 0.979] | 2010 | −2.04 [−2.70, −1.37] |
| GB | Cardiology | 2,233 | quasi-Poisson (NB alpha at Poisson boundary) | +1.66 [+1.26, +2.05] | <0.001 | <0.001 | | 1.018 [1.014, 1.022] | none | +1.66 [+1.15, +2.17] |
| GB | Dermatology | 1,902 | NB2 ML (bfgs) | −3.02 [−3.62, −2.41] | <0.001 | <0.001 | 0.0020 | 0.966 [0.959, 0.973] | 2012 | −2.53 [−3.09, −1.97] |
| GB | Diabetes & endocrinology | 3,340 | NB2 ML (bfgs) | −0.91 [−1.33, −0.50] | <0.001 | <0.001 | 0.0003 | 0.990 [0.985, 0.995] | 2020 | −1.54 [−2.12, −0.95] |
| GB | Diagnostic radiology | 1,085 | NB2 ML (bfgs) | −0.20 [−1.16, +0.76] | 0.682 | 0.744 | 0.0225 | 0.998 [0.988, 1.008] | 2007 | +0.19 [−0.76, +1.15] |
| GB | Emergency medicine | 1,619 | NB2 ML (bfgs) | −2.09 [−3.02, −1.16] | <0.001 | <0.001 | 0.0290 | 0.972 [0.959, 0.985] | 1999, 2002 | −2.69 [−3.65, −1.72] |
| GB | Gastroenterology & hepatology | 2,432 | NB2 ML (bfgs) | −2.86 [−3.50, −2.21] | <0.001 | <0.001 | 0.0112 | 0.968 [0.961, 0.975] | 2009 | −2.70 [−3.22, −2.17] |
| GB | Hematology | 3,220 | quasi-Poisson (NB alpha at Poisson boundary) | −1.28 [−1.74, −0.82] | <0.001 | <0.001 | 0.0000 | 0.986 [0.981, 0.991] | none | −1.28 [−1.71, −0.84] |
| GB | Infectious diseases | 1,604 | NB2 ML (bfgs) | +0.75 [+0.04, +1.46] | 0.038 | 0.057 | 0.0081 | 1.007 [1.000, 1.015] | 2019 | −0.03 [−0.74, +0.68] |
| GB | Nephrology | 1,515 | quasi-Poisson (NB alpha at Poisson boundary) | −0.78 [−1.35, −0.21] | 0.007 | 0.012 | | 0.992 [0.986, 0.998] | none | −0.78 [−1.42, −0.15] |
| GB | Neurology | 2,764 | NB2 ML (bfgs) | −0.55 [−1.16, +0.07] | 0.084 | 0.117 | 0.0110 | 0.994 [0.987, 1.001] | 2018 | −1.04 [−1.71, −0.37] |
| GB | Neurosurgery | 753 | quasi-Poisson (NB alpha at Poisson boundary) | −1.11 [−1.98, −0.24] | 0.013 | 0.021 | 0.0000 | 0.989 [0.980, 0.998] | none | −1.11 [−1.94, −0.28] |
| GB | Nuclear medicine | 518 | NB2 ML (bfgs) | −1.87 [−3.14, −0.59] | 0.004 | 0.008 | 0.0406 | 0.980 [0.967, 0.993] | 2004, 2019 | −5.09 [−6.64, −3.52] |
| GB | Obstetrics & gynecology | 2,309 | NB2 ML (bfgs) | −1.80 [−2.65, −0.94] | <0.001 | <0.001 | 0.0313 | 0.977 [0.967, 0.987] | 2018 | −0.70 [−1.34, −0.05] |
| GB | Medical oncology | 1,059 | NB2 ML (bfgs) | −0.98 [−1.83, −0.13] | 0.024 | 0.038 | 0.0055 | 0.990 [0.980, 1.000] | none | −0.95 [−1.80, −0.09] |

| Country | Specialty | Σ articles | Model | Annual change, %/y [95% CI] | p | q (BH) | α (NB) | Quasi-binomial OR/y [95% CI] | Joinpoints | AAPC 1996–2025, %/y [95% CI] |
|---|---|---|---|---|---|---|---|---|---|---|
| GB | Ophthalmology | 2,229 | NB2 ML (bfgs) | −0.09 [−0.88, +0.71] | 0.832 | 0.866 | 0.0258 | 1.000 [0.989, 1.011] | 2014, 2018 | −0.41 [−0.99, +0.16] |
| GB | Orthopaedics | 2,782 | NB2 ML (bfgs) | −2.05 [−2.58, −1.52] | <0.001 | <0.001 | 0.0046 | 0.977 [0.971, 0.983] | 2012 | −2.14 [−2.62, −1.65] |
| GB | Pediatrics | 2,527 | NB2 ML (bfgs) | −1.29 [−2.06, −0.52] | 0.001 | 0.002 | 0.0231 | 0.985 [0.974, 0.995] | 2008 | −1.37 [−2.02, −0.72] |
| GB | Psychiatry | 2,339 | quasi-Poisson (NB alpha at Poisson boundary) | +0.53 [+0.07, +0.99] | 0.023 | 0.036 | | 1.006 [1.001, 1.012] | none | +0.53 [+0.03, +1.04] |
| GB | Radiation oncology | 941 | NB2 ML (bfgs) | −0.79 [−1.71, +0.15] | 0.099 | 0.136 | 0.0154 | 0.992 [0.981, 1.002] | none | −0.78 [−1.65, +0.10] |
| GB | Respiratory medicine | 3,722 | NB2 ML (bfgs) | +0.83 [+0.32, +1.35] | 0.001 | 0.003 | 0.0066 | 1.009 [1.003, 1.016] | 2006, 2013 | +0.10 [−0.38, +0.57] |
| GB | General & GI surgery | 2,050 | NB2 ML (bfgs) | −4.34 [−4.99, −3.68] | <0.001 | <0.001 | 0.0114 | 0.948 [0.939, 0.956] | none | −4.36 [−4.99, −3.73] |
| GB | Urology | 807 | NB2 ML (bfgs) | +0.52 [−0.61, +1.66] | 0.370 | 0.437 | 0.0217 | 1.005 [0.992, 1.017] | 2006, 2010 | +1.98 [+0.80, +3.18] |
| DE | All 24 specialties (pooled) | 35,128 | NB2 ML (bfgs) | −1.11 [−1.49, −0.73] | <0.001 | | 0.0074 | 0.989 [0.984, 0.993] | 2002 | −0.51 [−0.72, −0.31] |
| DE | Allergy, immunology & rheumatology | 2,114 | NB2 ML (bfgs) | −0.28 [−0.97, +0.41] | 0.422 | 0.490 | 0.0099 | 0.997 [0.989, 1.004] | 2006 | +0.05 [−0.70, +0.80] |
| DE | Anesthesiology | 942 | NB2 ML (bfgs) | −1.88 [−3.35, −0.40] | 0.013 | 0.021 | 0.0765 | 0.986 [0.971, 1.001] | 2001 | +0.28 [−0.99, +1.57] |
| DE | Cardiology | 2,528 | NB2 ML (bfgs) | −1.56 [−2.29, −0.82] | <0.001 | <0.001 | 0.0154 | 0.985 [0.977, 0.993] | 2000 | −0.56 [−1.25, +0.15] |
| DE | Dermatology | 1,887 | NB2 ML (bfgs) | −2.12 [−2.84, −1.40] | <0.001 | <0.001 | 0.0118 | 0.977 [0.969, 0.985] | 2000 | −1.03 [−1.75, −0.31] |
| DE | Diabetes & endocrinology | 2,291 | NB2 ML (bfgs) | −1.26 [−1.81, −0.71] | <0.001 | <0.001 | 0.0034 | 0.987 [0.981, 0.993] | none | −1.25 [−1.84, −0.67] |
| DE | Diagnostic radiology | 3,037 | NB2 ML (bfgs) | −1.13 [−2.12, −0.14] | 0.026 | 0.040 | 0.0441 | 0.987 [0.975, 0.998] | 2005, 2020 | +1.18 [+0.38, +1.98] |
| DE | Emergency medicine | 62 | NB2 ML (bfgs) | +3.47 [−2.30, +9.58] | 0.244 | 0.300 | 0.7748 | 1.028 [0.981, 1.076] | not fitted | |
| DE | Gastroenterology & hepatology | 2,956 | NB2 ML (bfgs) | −1.89 [−2.44, −1.33] | <0.001 | <0.001 | 0.0063 | 0.980 [0.974, 0.986] | 2005 | −1.73 [−2.18, −1.28] |
| DE | Hematology | 2,498 | NB2 ML (bfgs) | +0.33 [−0.35, +1.01] | 0.349 | 0.418 | 0.0117 | 1.004 [0.997, 1.012] | 2005 | +0.63 [+0.04, +1.21] |
| DE | Infectious diseases | 902 | NB2 ML (bfgs) | −1.49 [−2.47, −0.50] | 0.003 | 0.006 | 0.0232 | 0.985 [0.974, 0.995] | none | −1.50 [−2.52, −0.46] |
| DE | Nephrology | 2,078 | NB2 ML (bfgs) | −1.14 [−1.73, −0.54] | <0.001 | <0.001 | 0.0032 | 0.987 [0.980, 0.994] | 2006 | −1.19 [−1.72, −0.66] |
| DE | Neurology | 1,972 | NB2 ML (bfgs) | −0.98 [−1.56, −0.40] | 0.001 | 0.002 | 0.0045 | 0.989 [0.983, 0.996] | 2001 | +0.02 [−0.70, +0.74] |
| DE | Neurosurgery | 2,026 | quasi-Poisson (NB alpha at Poisson boundary) | −2.61 [−3.05, −2.16] | <0.001 | <0.001 | 0.0000 | 0.972 [0.967, 0.977] | none | −2.61 [−3.10, −2.11] |
| DE | Nuclear medicine | 1,852 | NB2 ML (bfgs) | +1.93 [+1.23, +2.63] | <0.001 | <0.001 | 0.0103 | 1.021 [1.013, 1.029] | 2018 | +1.52 [+0.88, +2.16] |
| DE | Obstetrics & gynecology | 236 | quasi-Poisson (NB alpha at Poisson boundary) | −4.35 [−5.92, −2.76] | <0.001 | <0.001 | | 0.956 [0.940, 0.972] | none | −4.35 [−5.92, −2.75] |
| DE | Medical oncology | 1,202 | NB2 ML (bfgs) | −0.53 [−1.32, +0.26] | 0.186 | 0.240 | 0.0039 | 0.994 [0.986, 1.003] | none | −0.53 [−1.28, +0.23] |
| DE | Ophthalmology | 319 | NB2 ML (bfgs) | −2.89 [−4.28, −1.47] | <0.001 | <0.001 | 0.0151 | 0.970 [0.956, 0.985] | 2000 | −0.97 [−2.96, +1.05] |
| DE | Orthopaedics | 1,091 | NB2 ML (bfgs) | −0.27 [−1.41, +0.88] | 0.642 | 0.705 | 0.0366 | 0.995 [0.983, 1.006] | 2004 | +1.63 [+0.52, +2.76] |
| DE | Pediatrics | 205 | NB2 ML (bfgs) | −5.10 [−7.19, −2.96] | <0.001 | <0.001 | 0.0630 | 0.950 [0.929, 0.972] | 2002 | −3.86 [−6.23, −1.43] |
| DE | Psychiatry | 577 | quasi-Poisson (NB alpha at Poisson boundary) | +0.52 [−0.42, +1.46] | 0.281 | 0.341 | | 1.005 [0.996, 1.015] | 2005 | +0.75 [−0.34, +1.84] |
| DE | Radiation oncology | 1,356 | NB2 ML (bfgs) | −0.65 [−1.62, +0.32] | 0.190 | 0.244 | 0.0288 | 0.992 [0.982, 1.003] | none | −0.71 [−1.68, +0.27] |
| DE | Respiratory medicine | 1,332 | NB2 ML (bfgs) | −1.19 [−2.10, −0.28] | 0.011 | 0.017 | 0.0207 | 0.989 [0.980, 0.999] | 2002 | −0.44 [−1.17, +0.30] |
| DE | General & GI surgery | 547 | NB2 ML (bfgs) | −1.98 [−3.15, −0.80] | 0.001 | 0.002 | 0.0251 | 0.980 [0.968, 0.992] | 2007 | −1.64 [−2.67, −0.59] |
| DE | Urology | 1,118 | NB2 ML (bfgs) | −2.06 [−2.90, −1.21] | <0.001 | <0.001 | 0.0025 | 0.978 [0.970, 0.987] | 2001 | −1.68 [−2.55, −0.80] |
| JP | All 24 specialties (pooled) | 27,772 | NB2 ML (bfgs) | −3.69 [−4.00, −3.38] | <0.001 | | 0.0047 | 0.960 [0.957, 0.964] | 2002, 2007 | −3.19 [−3.40, −2.98] |
| JP | Allergy, immunology & rheumatology | 1,418 | NB2 ML (bfgs) | −4.12 [−5.00, −3.23] | <0.001 | <0.001 | 0.0244 | 0.954 [0.944, 0.965] | 2007 | −4.23 [−4.83, −3.62] |
| JP | Anesthesiology | 747 | NB2 ML (bfgs) | −6.72 [−7.85, −5.58] | <0.001 | <0.001 | 0.0113 | 0.930 [0.919, 0.942] | 2001 | −6.47 [−7.48, −5.46] |
| JP | Cardiology | 1,625 | NB2 ML (bfgs) | −7.18 [−8.18, −6.17] | <0.001 | <0.001 | 0.0219 | 0.929 [0.918, 0.940] | 2001 | −6.76 [−7.50, −6.02] |
| JP | Dermatology | 1,305 | NB2 ML (bfgs) | −4.43 [−5.29, −3.56] | <0.001 | <0.001 | 0.0161 | 0.953 [0.943, 0.963] | 2003, 2012 | −3.15 [−4.06, −2.23] |
| JP | Diabetes & endocrinology | 1,651 | NB2 ML (bfgs) | −4.64 [−5.60, −3.67] | <0.001 | <0.001 | 0.0376 | 0.948 [0.936, 0.959] | 2003, 2007 | −3.75 [−4.55, −2.94] |
| JP | Diagnostic radiology | 1,821 | NB2 ML (bfgs) | −3.14 [−3.89, −2.38] | <0.001 | <0.001 | 0.0151 | 0.968 [0.960, 0.976] | 2003 | −2.36 [−2.97, −1.75] |
| JP | Emergency medicine | 52 | quasi-Poisson (NB alpha at Poisson boundary) | +9.36 [+5.69, +13.15] | <0.001 | <0.001 | 0.0000 | 1.095 [1.057, 1.133] | none | +9.36 [+5.22, +13.65] |
| JP | Gastroenterology & hepatology | 3,246 | NB2 ML (bfgs) | −4.06 [−4.58, −3.54] | <0.001 | <0.001 | 0.0048 | 0.956 [0.950, 0.961] | 2000 | −3.78 [−4.26, −3.29] |
| JP | Hematology | 1,930 | NB2 ML (bfgs) | −3.99 [−4.84, −3.12] | <0.001 | <0.001 | 0.0210 | 0.952 [0.943, 0.962] | 1999, 2008 | −2.91 [−3.64, −2.17] |

| Country | Specialty | Σ articles | Model | Annual change, %/y [95% CI] | p | q (BH) | α (NB) | Quasi-binomial OR/y [95% CI] | Joinpoints | AAPC 1996–2025, %/y [95% CI] |
|---|---|---|---|---|---|---|---|---|---|---|
| JP | Infectious diseases | 543 | quasi-Poisson (NB alpha at Poisson boundary) | −2.30 [−3.27, −1.33] | <0.001 | <0.001 | 0.0000 | 0.977 [0.967, 0.987] | none | −2.30 [−3.26, −1.34] |
| JP | Nephrology | 1,810 | NB2 ML (bfgs) | −2.64 [−3.51, −1.76] | <0.001 | <0.001 | 0.0224 | 0.971 [0.961, 0.981] | 2003, 2009 | −1.31 [−2.10, −0.51] |
| JP | Neurology | 781 | NB2 ML (bfgs) | −4.88 [−5.78, −3.98] | <0.001 | <0.001 | 0.0076 | 0.949 [0.940, 0.959] | none | −4.92 [−5.74, −4.09] |
| JP | Neurosurgery | 2,491 | NB2 ML (bfgs) | −3.25 [−3.81, −2.69] | <0.001 | <0.001 | 0.0075 | 0.964 [0.957, 0.970] | 1999, 2008 | −2.59 [−3.32, −1.86] |
| JP | Nuclear medicine | 1,022 | NB2 ML (bfgs) | −7.53 [−8.37, −6.68] | <0.001 | <0.001 | 0.0052 | 0.919 [0.912, 0.928] | 2013 | −8.45 [−9.42, −7.47] |
| JP | Obstetrics & gynecology | 322 | NB2 ML (bfgs) | −6.60 [−8.29, −4.88] | <0.001 | <0.001 | 0.0323 | 0.930 [0.913, 0.948] | 1999, 2008 | −3.81 [−5.59, −2.01] |
| JP | Medical oncology | 502 | quasi-Poisson (NB alpha at Poisson boundary) | +1.02 [−0.11, +2.16] | 0.077 | 0.108 | 0.000001 | 1.010 [0.999, 1.022] | none | +1.02 [−0.12, +2.17] |
| JP | Ophthalmology | 535 | NB2 ML (bfgs) | −2.04 [−3.82, −0.23] | 0.027 | 0.042 | 0.0968 | 0.981 [0.962, 1.000] | 2009 | −1.71 [−2.92, −0.48] |
| JP | Orthopaedics | 1,588 | NB2 ML (bfgs) | −1.69 [−2.30, −1.08] | <0.001 | <0.001 | 0.0008 | 0.982 [0.975, 0.989] | none | −1.69 [−2.29, −1.09] |
| JP | Pediatrics | 117 | NB2 ML (bfgs) | −5.01 [−7.43, −2.54] | <0.001 | <0.001 | 0.0330 | 0.949 [0.924, 0.975] | none | −5.05 [−7.60, −2.43] |
| JP | Psychiatry | 206 | NB2 ML (bfgs) | −4.66 [−6.50, −2.78] | <0.001 | <0.001 | 0.0014 | 0.953 [0.935, 0.971] | none | −4.65 [−6.47, −2.80] |
| JP | Radiation oncology | 978 | NB2 ML (bfgs) | −2.80 [−3.75, −1.84] | <0.001 | <0.001 | 0.0170 | 0.972 [0.962, 0.982] | 2009 | −2.83 [−3.67, −1.98] |
| JP | Respiratory medicine | 1,313 | NB2 ML (bfgs) | −6.50 [−7.62, −5.36] | <0.001 | <0.001 | 0.0349 | 0.937 [0.924, 0.949] | 2003, 2018 | −3.66 [−4.95, −2.35] |
| JP | General & GI surgery | 783 | quasi-Poisson (NB alpha at Poisson boundary) | −2.34 [−3.13, −1.55] | <0.001 | <0.001 | 0.0000 | 0.975 [0.967, 0.983] | none | −2.34 [−3.13, −1.55] |
| JP | Urology | 986 | quasi-Poisson (NB alpha at Poisson boundary) | −5.71 [−6.54, −4.88] | <0.001 | <0.001 | 0.0000 | 0.940 [0.932, 0.949] | 2020 | −10.34 [−14.18, −6.34] |
| FR | All 24 specialties (pooled) | 24,684 | NB2 ML (bfgs) | −0.41 [−0.61, −0.21] | <0.001 | | 0.0011 | 0.996 [0.994, 0.998] | 2006, 2016 | −0.77 [−0.98, −0.56] |
| FR | Allergy, immunology & rheumatology | 1,523 | NB2 ML (bfgs) | −0.10 [−0.90, +0.71] | 0.810 | 0.851 | 0.0127 | 0.999 [0.990, 1.008] | 2009 | +0.09 [−0.64, +0.84] |
| FR | Anesthesiology | 835 | NB2 ML (bfgs) | −0.61 [−1.72, +0.51] | 0.285 | 0.345 | 0.0290 | 0.995 [0.983, 1.007] | none | −0.46 [−1.53, +0.63] |
| FR | Cardiology | 1,218 | NB2 ML (bfgs) | −0.67 [−1.40, +0.07] | 0.076 | 0.108 | 0.0026 | 0.993 [0.986, 1.001] | none | −0.66 [−1.35, +0.05] |
| FR | Dermatology | 894 | NB2 ML (bfgs) | +0.54 [−0.28, +1.36] | 0.197 | 0.249 | 0.0016 | 1.006 [0.997, 1.015] | none | +0.54 [−0.31, +1.40] |
| FR | Diabetes & endocrinology | 1,638 | quasi-Poisson (NB alpha at Poisson boundary) | −0.97 [−1.54, −0.41] | <0.001 | 0.002 | 0.0000 | 0.990 [0.984, 0.996] | none | −0.97 [−1.56, −0.39] |
| FR | Diagnostic radiology | 1,480 | NB2 ML (bfgs) | +1.06 [+0.30, +1.83] | 0.006 | 0.011 | 0.0114 | 1.012 [1.003, 1.020] | 2005, 2021 | −0.91 [−1.92, +0.11] |
| FR | Emergency medicine | 86 | NB2 ML (bfgs) | +5.51 [+1.91, +9.24] | 0.002 | 0.005 | 0.1608 | 1.051 [1.018, 1.086] | 2011 | +7.31 [+3.15, +11.64] |
| FR | Gastroenterology & hepatology | 2,149 | NB2 ML (bfgs) | −1.79 [−2.35, −1.23] | <0.001 | <0.001 | 0.0031 | 0.981 [0.975, 0.987] | none | −1.77 [−2.31, −1.23] |
| FR | Hematology | 2,294 | NB2 ML (bfgs) | −0.57 [−1.16, +0.01] | 0.055 | 0.081 | 0.0044 | 0.993 [0.987, 1.000] | 2007 | −0.58 [−1.08, −0.07] |
| FR | Infectious diseases | 1,742 | NB2 ML (bfgs) | −0.52 [−1.25, +0.21] | 0.164 | 0.214 | 0.0124 | 0.994 [0.986, 1.002] | 2014 | −0.83 [−1.42, −0.25] |
| FR | Nephrology | 1,220 | NB2 ML (bfgs) | +1.39 [+0.51, +2.28] | 0.002 | 0.004 | 0.0180 | 1.015 [1.005, 1.025] | 2007 | +1.13 [+0.47, +1.80] |
| FR | Neurology | 1,384 | quasi-Poisson (NB alpha at Poisson boundary) | +0.26 [−0.39, +0.91] | 0.431 | 0.498 | 0.0000 | 1.003 [0.996, 1.010] | 1999 | +2.04 [+0.85, +3.25] |
| FR | Neurosurgery | 791 | NB2 ML (bfgs) | +0.14 [−0.79, +1.07] | 0.770 | 0.813 | 0.0088 | 1.001 [0.992, 1.011] | 1999 | +2.12 [+0.23, +4.06] |
| FR | Nuclear medicine | 738 | NB2 ML (bfgs) | −0.28 [−1.29, +0.75] | 0.596 | 0.669 | 0.0211 | 0.997 [0.986, 1.008] | 2017 | −0.98 [−2.00, +0.06] |
| FR | Obstetrics & gynecology | 553 | quasi-Poisson (NB alpha at Poisson boundary) | +2.96 [+2.00, +3.93] | <0.001 | <0.001 | 0.0000 | 1.030 [1.020, 1.040] | none | +2.96 [+1.95, +3.97] |
| FR | Medical oncology | 1,278 | NB2 ML (bfgs) | +0.41 [−0.35, +1.17] | 0.290 | 0.349 | 0.0032 | 1.005 [0.996, 1.013] | none | +0.42 [−0.30, +1.15] |
| FR | Ophthalmology | 179 | quasi-Poisson (NB alpha at Poisson boundary) | +0.69 [−1.01, +2.41] | 0.429 | 0.497 | | 1.007 [0.990, 1.024] | none | +0.69 [−1.08, +2.49] |
| FR | Orthopaedics | 418 | NB2 ML (bfgs) | +1.13 [−0.18, +2.45] | 0.090 | 0.125 | 0.0134 | 1.012 [0.998, 1.026] | 2021 | +2.25 [+0.99, +3.53] |
| FR | Pediatrics | 234 | quasi-Poisson (NB alpha at Poisson boundary) | +0.11 [−1.39, +1.64] | 0.886 | 0.911 | 0.0000 | 1.001 [0.986, 1.017] | none | +0.11 [−1.49, +1.74] |
| FR | Psychiatry | 218 | quasi-Poisson (NB alpha at Poisson boundary) | +1.55 [−0.12, +3.24] | 0.070 | 0.100 | | 1.016 [0.999, 1.033] | none | +1.55 [−0.10, +3.21] |
| FR | Radiation oncology | 758 | NB2 ML (bfgs) | −0.45 [−1.37, +0.48] | 0.339 | 0.408 | 0.0052 | 0.995 [0.985, 1.005] | 1999 | −1.72 [−2.81, −0.62] |
| FR | Respiratory medicine | 1,753 | NB2 ML (bfgs) | −0.39 [−1.05, +0.27] | 0.245 | 0.300 | 0.0068 | 0.995 [0.988, 1.002] | 2004 | −0.61 [−1.15, −0.07] |
| FR | General & GI surgery | 582 | NB2 ML (bfgs) | +0.25 [−1.07, +1.59] | 0.714 | 0.763 | 0.0428 | 1.001 [0.988, 1.015] | 2015 | −0.67 [−1.74, +0.42] |
| FR | Urology | 719 | quasi-Poisson (NB alpha at Poisson boundary) | −2.13 [−3.15, −1.10] | <0.001 | <0.001 | 0.0000 | 0.978 [0.967, 0.989] | 2000, 2013 | +0.06 [−1.45, +1.58] |
| NL | All 24 specialties (pooled) | 24,325 | NB2 ML (bfgs) | +0.27 [−0.15, +0.70] | 0.209 | | 0.0085 | 1.003 [0.999, 1.008] | 1999, 2011 | −0.10 [−0.38, +0.18] |
| NL | Allergy, immunology & rheumatology | 2,067 | NB2 ML (bfgs) | −1.45 [−2.51, −0.38] | 0.008 | 0.014 | 0.0417 | 0.986 [0.975, 0.997] | 2012 | −1.86 [−2.47, −1.25] |
| NL | Anesthesiology | 452 | NB2 ML (bfgs) | +2.36 [+1.08, +3.66] | <0.001 | <0.001 | 0.0222 | 1.025 [1.011, 1.039] | none | +2.37 [+1.03, +3.73] |

| Country | Specialty | Σ articles | Model | Annual change, %/y [95% CI] | p | q (BH) | α (NB) | Quasi-binomial OR/y [95% CI] | Joinpoints | AAPC 1996–2025, %/y [95% CI] |
| --- | --- | --- | --- | --- | --- | --- | --- | --- | --- | --- |
| NL | Cardiology | 1,597 | NB2 ML (bfgs) | −0.74 [−1.71, +0.24] | 0.138 | 0.184 | 0.0281 | 0.995 [0.985, 1.006] | 2007 | −0.52 [−1.28, +0.25] |
| NL | Dermatology | 662 | NB2 ML (bfgs) | +1.08 [+0.12, +2.05] | 0.027 | 0.041 | 0.0030 | 1.011 [1.001, 1.022] | 2014 | +0.59 [−0.44, +1.64] |
| NL | Diabetes & endocrinology | 2,041 | NB2 ML (bfgs) | +1.20 [+0.40, +2.01] | 0.003 | 0.006 | 0.0181 | 1.012 [1.003, 1.021] | 2008 | +1.57 [+0.99, +2.17] |
| NL | Diagnostic radiology | 1,296 | NB2 ML (bfgs) | +1.89 [+0.87, +2.92] | <0.001 | <0.001 | 0.0298 | 1.017 [1.007, 1.028] | 2013, 2022 | +3.27 [+2.11, +4.45] |
| NL | Emergency medicine | 101 | NB2 ML (bfgs) | +9.20 [+5.22, +13.33] | <0.001 | <0.001 | 0.2206 | 1.086 [1.049, 1.125] | none | +8.48 [+4.85, +12.23] |
| NL | Gastroenterology & hepatology | 1,420 | NB2 ML (bfgs) | +1.83 [+1.03, +2.64] | <0.001 | <0.001 | 0.0138 | 1.019 [1.010, 1.028] | none | +1.80 [+1.05, +2.57] |
| NL | Hematology | 1,339 | quasi-Poisson (NB alpha at Poisson boundary) | −1.71 [−2.42, −0.99] | <0.001 | <0.001 | 0.0000 | 0.982 [0.975, 0.990] | 2022 | −3.33 [−4.77, −1.87] |
| NL | Infectious diseases | 1,137 | quasi-Poisson (NB alpha at Poisson boundary) | −0.43 [−1.10, +0.24] | 0.206 | 0.260 | 0.0000 | 0.996 [0.989, 1.002] | none | −0.43 [−1.11, +0.25] |
| NL | Nephrology | 1,285 | quasi-Poisson (NB alpha at Poisson boundary) | +0.24 [−0.47, +0.95] | 0.511 | 0.584 | | 1.003 [0.995, 1.010] | none | +0.24 [−0.45, +0.93] |
| NL | Neurology | 1,286 | NB2 ML (bfgs) | +1.10 [+0.39, +1.81] | 0.002 | 0.005 | 0.0047 | 1.011 [1.004, 1.019] | 2003 | +1.90 [+1.01, +2.80] |
| NL | Neurosurgery | 435 | NB2 ML (bfgs) | −1.40 [−2.75, −0.03] | 0.045 | 0.066 | 0.0391 | 0.986 [0.972, 1.000] | none | −1.36 [−2.63, −0.08] |
| NL | Nuclear medicine | 1,141 | quasi-Poisson (NB alpha at Poisson boundary) | +0.28 [−0.40, +0.97] | 0.415 | 0.487 | | 1.003 [0.996, 1.011] | 2010 | +0.40 [−0.29, +1.09] |
| NL | Obstetrics & gynecology | 757 | NB2 ML (bfgs) | +1.03 [−0.35, +2.42] | 0.143 | 0.190 | 0.0578 | 1.012 [0.997, 1.027] | 2005, 2009 | −0.03 [−1.16, +1.11] |
| NL | Medical oncology | 807 | quasi-Poisson (NB alpha at Poisson boundary) | −1.89 [−2.80, −0.98] | <0.001 | <0.001 | 0.0000 | 0.980 [0.971, 0.990] | none | −1.89 [−2.82, −0.96] |
| NL | Ophthalmology | 203 | NB2 ML (bfgs) | −0.64 [−2.61, +1.37] | 0.531 | 0.605 | 0.0581 | 0.993 [0.974, 1.013] | 2011 | −0.71 [−2.66, +1.27] |
| NL | Orthopaedics | 673 | quasi-Poisson (NB alpha at Poisson boundary) | +1.27 [+0.37, +2.18] | 0.006 | 0.010 | 0.0000 | 1.013 [1.004, 1.022] | none | +1.27 [+0.30, +2.24] |
| NL | Pediatrics | 431 | NB2 ML (bfgs) | −1.39 [−3.18, +0.43] | 0.134 | 0.179 | 0.0824 | 0.988 [0.972, 1.005] | 2012 | −2.22 [−3.68, −0.75] |
| NL | Psychiatry | 484 | NB2 ML (bfgs) | +2.25 [+0.84, +3.67] | 0.002 | 0.003 | 0.0358 | 1.024 [1.010, 1.039] | 2011 | +1.99 [+0.75, +3.25] |
| NL | Radiation oncology | 1,801 | NB2 ML (bfgs) | +1.49 [+0.83, +2.15] | <0.001 | <0.001 | 0.0050 | 1.016 [1.008, 1.024] | 2009 | +1.71 [+1.05, +2.37] |
| NL | Respiratory medicine | 1,323 | NB2 ML (bfgs) | −0.56 [−1.44, +0.34] | 0.220 | 0.275 | 0.0195 | 0.995 [0.986, 1.005] | 2002, 2013 | −2.31 [−3.20, −1.41] |
| NL | General & GI surgery | 922 | NB2 ML (bfgs) | +1.82 [+0.92, +2.72] | <0.001 | <0.001 | 0.0114 | 1.019 [1.009, 1.029] | none | +1.75 [+0.89, +2.61] |
| NL | Urology | 665 | NB2 ML (bfgs) | +0.24 [−0.95, +1.43] | 0.697 | 0.756 | 0.0180 | 1.003 [0.990, 1.016] | none | +0.29 [−0.88, +1.48] |
| IT | All 24 specialties (pooled) | 22,603 | NB2 ML (bfgs) | −2.24 [−2.59, −1.90] | <0.001 | | 0.0055 | 0.977 [0.974, 0.981] | 2009, 2018 | −1.67 [−1.93, −1.40] |
| IT | Allergy, immunology & rheumatology | 1,115 | quasi-Poisson (NB alpha at Poisson boundary) | −2.97 [−3.73, −2.21] | <0.001 | <0.001 | 0.000001 | 0.969 [0.961, 0.977] | none | −2.97 [−3.70, −2.24] |
| IT | Anesthesiology | 175 | quasi-Poisson (NB alpha at Poisson boundary) | +2.83 [+1.00, +4.69] | 0.002 | 0.004 | 0.000001 | 1.029 [1.010, 1.048] | none | +2.83 [+1.03, +4.66] |
| IT | Cardiology | 1,624 | NB2 ML (bfgs) | −3.21 [−4.10, −2.31] | <0.001 | <0.001 | 0.0188 | 0.970 [0.960, 0.979] | 2006 | −3.19 [−3.87, −2.51] |
| IT | Dermatology | 637 | NB2 ML (bfgs) | −2.69 [−4.40, −0.95] | 0.003 | 0.005 | 0.0930 | 0.979 [0.963, 0.995] | 2000, 2013 | −2.40 [−4.27, −0.51] |
| IT | Diabetes & endocrinology | 2,955 | NB2 ML (bfgs) | −2.96 [−3.51, −2.41] | <0.001 | <0.001 | 0.0059 | 0.969 [0.962, 0.975] | 2002 | −2.59 [−3.15, −2.02] |
| IT | Diagnostic radiology | 1,121 | NB2 ML (bfgs) | +0.40 [−0.46, +1.28] | 0.361 | 0.428 | 0.0145 | 1.004 [0.994, 1.013] | 2010 | +0.46 [−0.37, +1.31] |
| IT | Emergency medicine | 56 | NB2 ML (bfgs) | +6.34 [+1.91, +10.97] | 0.005 | 0.008 | 0.3359 | 1.065 [1.016, 1.117] | none | +6.44 [+2.13, +10.94] |
| IT | Gastroenterology & hepatology | 1,899 | quasi-Poisson (NB alpha at Poisson boundary) | −2.36 [−2.81, −1.89] | <0.001 | <0.001 | 0.0000 | 0.975 [0.970, 0.980] | none | −2.36 [−2.89, −1.82] |
| IT | Hematology | 2,215 | quasi-Poisson (NB alpha at Poisson boundary) | −1.39 [−1.92, −0.86] | <0.001 | <0.001 | 0.0000 | 0.985 [0.980, 0.991] | none | −1.39 [−1.92, −0.87] |
| IT | Infectious diseases | 762 | quasi-Poisson (NB alpha at Poisson boundary) | −3.28 [−4.07, −2.47] | <0.001 | <0.001 | | 0.966 [0.958, 0.975] | none | −3.28 [−4.08, −2.46] |
| IT | Nephrology | 1,144 | NB2 ML (bfgs) | −2.80 [−3.59, −2.00] | <0.001 | <0.001 | 0.0037 | 0.971 [0.962, 0.979] | none | −2.78 [−3.53, −2.02] |
| IT | Neurology | 1,356 | NB2 ML (bfgs) | −1.72 [−2.39, −1.04] | <0.001 | <0.001 | 0.0047 | 0.982 [0.974, 0.989] | 2000 | −0.63 [−1.53, +0.28] |
| IT | Neurosurgery | 788 | quasi-Poisson (NB alpha at Poisson boundary) | −1.22 [−2.01, −0.43] | 0.003 | 0.005 | | 0.987 [0.979, 0.996] | none | −1.22 [−2.03, −0.41] |
| IT | Nuclear medicine | 709 | NB2 ML (bfgs) | −0.29 [−1.22, +0.65] | 0.544 | 0.617 | 0.0101 | 0.997 [0.987, 1.007] | 2019 | −1.52 [−2.58, −0.45] |
| IT | Obstetrics & gynecology | 501 | NB2 ML (bfgs) | −3.64 [−4.87, −2.40] | <0.001 | <0.001 | 0.0199 | 0.963 [0.949, 0.976] | 2009, 2014 | −1.77 [−3.14, −0.38] |
| IT | Medical oncology | 1,467 | NB2 ML (bfgs) | −3.22 [−3.93, −2.51] | <0.001 | <0.001 | 0.0024 | 0.965 [0.957, 0.973] | 2015, 2020 | −2.19 [−3.28, −1.08] |
| IT | Ophthalmology | 331 | NB2 ML (bfgs) | +1.12 [−0.46, +2.73] | 0.165 | 0.214 | 0.0479 | 1.012 [0.995, 1.030] | none | +1.18 [−0.42, +2.80] |
| IT | Orthopaedics | 371 | NB2 ML (bfgs) | −0.01 [−1.37, +1.37] | 0.994 | 0.997 | 0.0125 | 1.000 [0.986, 1.014] | 2011 | +0.27 [−1.12, +1.67] |
| IT | Pediatrics | 225 | quasi-Poisson (NB alpha at Poisson boundary) | −2.56 [−3.91, −1.19] | <0.001 | <0.001 | | 0.974 [0.960, 0.988] | none | −2.56 [−4.19, −0.90] |
| IT | Psychiatry | 182 | NB2 ML (bfgs) | −4.14 [−6.17, −2.07] | <0.001 | <0.001 | 0.0188 | 0.959 [0.939, 0.979] | none | −4.10 [−6.16, −1.99] |

| Country | Specialty | Σ articles | Model | Annual change, %/y [95% CI] | p | q (BH) | α (NB) | Quasi-binomial OR/y [95% CI] | Joinpoints | AAPC 1996–2025, %/y [95% CI] |
|---|---|---|---|---|---|---|---|---|---|---|
| IT | Radiation oncology | 560 | NB2 ML (bfgs) | +0.75 [−0.38, +1.90] | 0.195 | 0.249 | 0.0115 | 1.007 [0.996, 1.019] | 2008 | +1.24 [+0.09, +2.42] |
| IT | Respiratory medicine | 1,070 | quasi-Poisson (NB alpha at Poisson boundary) | −3.19 [−3.85, −2.52] | <0.001 | <0.001 | | 0.967 [0.960, 0.974] | none | −3.19 [−3.93, −2.44] |
| IT | General & GI surgery | 383 | NB2 ML (bfgs) | +1.26 [−0.34, +2.88] | 0.122 | 0.165 | 0.0600 | 1.012 [0.995, 1.029] | 2007, 2015 | +3.67 [+1.96, +5.40] |
| IT | Urology | 957 | NB2 ML (bfgs) | +0.01 [−1.27, +1.31] | 0.985 | 0.995 | 0.0445 | 1.002 [0.988, 1.016] | none | +0.20 [−1.02, +1.44] |
| CA | All 24 specialties (pooled) | 21,218 | NB2 ML (nm) | −0.02 [−0.21, +0.17] | 0.848 | | 0.0006 | 1.000 [0.998, 1.002] | 2017 | −0.22 [−0.41, −0.03] |
| CA | Allergy, immunology & rheumatology | 1,403 | NB2 ML (bfgs) | −0.06 [−0.73, +0.61] | 0.853 | 0.883 | 0.0005 | 0.999 [0.992, 1.007] | none | −0.06 [−0.72, +0.60] |
| CA | Anesthesiology | 499 | NB2 ML (bfgs) | +1.97 [+0.90, +3.04] | <0.001 | <0.001 | 0.0022 | 1.021 [1.009, 1.032] | none | +1.96 [+0.80, +3.14] |
| CA | Cardiology | 1,400 | NB2 ML (bfgs) | +0.91 [+0.08, +1.74] | 0.031 | 0.047 | 0.0130 | 1.011 [1.002, 1.020] | 2022 | −1.71 [−3.12, −0.28] |
| CA | Dermatology | 351 | NB2 ML (bfgs) | +1.18 [−0.10, +2.48] | 0.071 | 0.101 | 0.0015 | 1.012 [0.998, 1.026] | none | +1.18 [−0.09, +2.47] |
| CA | Diabetes & endocrinology | 1,326 | NB2 ML (bfgs) | −0.21 [−0.99, +0.58] | 0.603 | 0.675 | 0.0108 | 0.998 [0.990, 1.006] | none | −0.19 [−0.90, +0.52] |
| CA | Diagnostic radiology | 800 | NB2 ML (bfgs) | −0.21 [−1.09, +0.67] | 0.633 | 0.700 | 0.0055 | 0.998 [0.989, 1.007] | 2019 | −1.64 [−2.77, −0.49] |
| CA | Emergency medicine | 276 | NB2 ML (bfgs) | +3.36 [+1.50, +5.25] | <0.001 | <0.001 | 0.0595 | 1.036 [1.014, 1.058] | 2013, 2018 | +0.98 [−1.16, +3.16] |
| CA | Gastroenterology & hepatology | 878 | NB2 ML (bfgs) | −1.34 [−2.28, −0.40] | 0.006 | 0.010 | 0.0155 | 0.985 [0.975, 0.996] | none | −1.42 [−2.39, −0.44] |
| CA | Hematology | 1,140 | quasi-Poisson (NB alpha at Poisson boundary) | −0.56 [−1.11, −0.02] | 0.044 | 0.065 | 0.0000 | 0.994 [0.989, 1.000] | none | −0.56 [−1.29, +0.17] |
| CA | Infectious diseases | 1,044 | quasi-Poisson (NB alpha at Poisson boundary) | −0.38 [−0.96, +0.20] | 0.196 | 0.249 | 0.0000 | 0.996 [0.990, 1.002] | none | −0.38 [−1.09, +0.33] |
| CA | Nephrology | 860 | NB2 ML (bfgs) | +0.58 [−0.38, +1.56] | 0.239 | 0.294 | 0.0113 | 1.007 [0.996, 1.017] | 2009 | +0.56 [−0.34, +1.46] |
| CA | Neurology | 1,341 | NB2 ML (bfgs) | +0.24 [−0.46, +0.95] | 0.502 | 0.577 | 0.0065 | 1.003 [0.995, 1.010] | none | +0.25 [−0.44, +0.96] |
| CA | Neurosurgery | 904 | quasi-Poisson (NB alpha at Poisson boundary) | −0.69 [−1.43, +0.05] | 0.068 | 0.099 | 0.0000 | 0.993 [0.985, 1.001] | none | −0.69 [−1.46, +0.08] |
| CA | Nuclear medicine | 270 | NB2 ML (bfgs) | −0.40 [−1.98, +1.20] | 0.621 | 0.690 | 0.0457 | 0.996 [0.979, 1.013] | none | −0.41 [−1.99, +1.19] |
| CA | Obstetrics & gynecology | 850 | NB2 ML (bfgs) | +0.52 [−0.30, +1.35] | 0.216 | 0.270 | 0.0023 | 1.005 [0.996, 1.015] | none | +0.52 [−0.35, +1.41] |
| CA | Medical oncology | 818 | quasi-Poisson (NB alpha at Poisson boundary) | −0.97 [−1.83, −0.10] | 0.028 | 0.043 | 0.0000 | 0.990 [0.981, 0.999] | none | −0.97 [−1.86, −0.07] |
| CA | Ophthalmology | 229 | quasi-Poisson (NB alpha at Poisson boundary) | −1.62 [−2.85, −0.38] | 0.010 | 0.017 | | 0.983 [0.971, 0.996] | none | −1.62 [−3.16, −0.07] |
| CA | Orthopaedics | 1,089 | quasi-Poisson (NB alpha at Poisson boundary) | −0.82 [−1.42, −0.23] | 0.007 | 0.012 | 0.000001 | 0.991 [0.985, 0.998] | none | −0.82 [−1.55, −0.09] |
| CA | Pediatrics | 699 | NB2 ML (bfgs) | +0.13 [−0.94, +1.21] | 0.815 | 0.853 | 0.0146 | 1.001 [0.990, 1.013] | 2011 | +0.03 [−0.97, +1.05] |
| CA | Psychiatry | 542 | quasi-Poisson (NB alpha at Poisson boundary) | +0.80 [+0.04, +1.56] | 0.040 | 0.060 | 0.0000 | 1.008 [1.000, 1.016] | none | +0.80 [−0.24, +1.85] |
| CA | Radiation oncology | 1,379 | NB2 ML (bfgs) | −0.01 [−0.67, +0.67] | 0.988 | 0.995 | 0.0011 | 1.000 [0.993, 1.007] | none | −0.01 [−0.66, +0.65] |
| CA | Respiratory medicine | 1,912 | NB2 ML (bfgs) | −0.26 [−0.87, +0.36] | 0.418 | 0.488 | 0.0049 | 0.996 [0.990, 1.003] | 2010 | −0.05 [−0.58, +0.48] |
| CA | General & GI surgery | 303 | NB2 ML (bfgs) | +5.42 [+3.89, +6.96] | <0.001 | <0.001 | 0.0032 | 1.055 [1.040, 1.071] | none | +5.40 [+3.93, +6.89] |
| CA | Urology | 905 | NB2 ML (bfgs) | +4.05 [+3.05, +5.06] | <0.001 | <0.001 | 0.0107 | 1.043 [1.033, 1.054] | none | +4.12 [+3.23, +5.02] |
| CN | All 24 specialties (pooled) | 16,320 | NB2 ML (bfgs) | +19.00 [+17.36, +20.67] | <0.001 | | 0.0791 | 1.163 [1.152, 1.175] | 2009 | +20.59 [+19.38, +21.81] |
| CN | Allergy, immunology & rheumatology | 634 | quasi-Poisson (NB alpha at Poisson boundary) | +16.53 [+14.94, +18.14] | <0.001 | <0.001 | | 1.171 [1.155, 1.187] | 2009 | +21.67 [+17.59, +25.90] |
| CN | Anesthesiology | 362 | NB2 ML (bfgs) | +16.26 [+13.49, +19.09] | <0.001 | <0.001 | 0.0815 | 1.159 [1.134, 1.184] | 2014, 2019 | +20.43 [+17.50, +23.43] |
| CN | Cardiology | 486 | NB2 ML (bfgs) | +19.32 [+17.30, +21.38] | <0.001 | <0.001 | 0.0160 | 1.197 [1.178, 1.216] | 2010 | +24.11 [+20.46, +27.88] |
| CN | Dermatology | 573 | NB2 ML (bfgs) | +15.34 [+13.79, +16.90] | <0.001 | <0.001 | 0.0040 | 1.162 [1.141, 1.182] | 2004, 2012 | +29.60 [+20.77, +39.08] |
| CN | Diabetes & endocrinology | 1,303 | NB2 ML (bfgs) | +17.62 [+15.96, +19.31] | <0.001 | <0.001 | 0.0212 | 1.175 [1.161, 1.189] | 2012 | +20.10 [+18.03, +22.20] |
| CN | Diagnostic radiology | 2,592 | NB2 ML (bfgs) | +22.40 [+20.50, +24.32] | <0.001 | <0.001 | 0.0322 | 1.239 [1.217, 1.261] | 2022 | +21.38 [+19.72, +23.06] |
| CN | Emergency medicine | 31 | NB2 ML (bfgs) | +7.10 [+0.45, +14.19] | 0.036 | 0.054 | 0.5027 | 1.059 [0.998, 1.123] | not fitted | |
| CN | Gastroenterology & hepatology | 1,871 | NB2 ML (bfgs) | +19.56 [+16.80, +22.39] | <0.001 | <0.001 | 0.1358 | 1.163 [1.145, 1.182] | 2010 | +22.95 [+20.79, +25.15] |
| CN | Hematology | 667 | quasi-Poisson (NB alpha at Poisson boundary) | +18.13 [+16.70, +19.59] | <0.001 | <0.001 | 0.0000 | 1.189 [1.173, 1.205] | none | +18.13 [+16.72, +19.57] |

| Country | Specialty | Σ articles | Model | Annual change, %/y [95% CI] | p | q (BH) | α (NB) | Quasi-binomial OR/y [95% CI] | Joinpoints | AAPC 1996–2025, %/y [95% CI] |
|---|---|---|---|---|---|---|---|---|---|---|
| CN | Infectious diseases | 878 | NB2 ML (bfgs) | +14.48 [+11.21, +17.84] | <0.001 | <0.001 | 0.2316 | 1.111 [1.079, 1.143] | 2020 | +10.65 [+7.72, +13.66] |
| CN | Nephrology | 685 | NB2 ML (bfgs) | +14.48 [+12.06, +16.96] | <0.001 | <0.001 | 0.1062 | 1.132 [1.112, 1.153] | 2008, 2022 | +21.42 [+18.37, +24.56] |
| CN | Neurology | 456 | quasi-Poisson (NB alpha at Poisson boundary) | +17.07 [+14.88, +19.31] | <0.001 | <0.001 | | 1.175 [1.153, 1.198] | none | +17.07 [+14.80, +19.39] |
| CN | Neurosurgery | 1,142 | NB2 ML (bfgs) | +12.23 [+9.32, +15.22] | <0.001 | <0.001 | 0.1976 | 1.094 [1.069, 1.119] | 2014, 2019 | +15.00 [+12.35, +17.71] |
| CN | Nuclear medicine | 787 | NB2 ML (bfgs) | +20.64 [+18.01, +23.34] | <0.001 | <0.001 | 0.0457 | 1.245 [1.215, 1.277] | 2019, 2022 | +18.31 [+16.24, +20.41] |
| CN | Obstetrics & gynecology | 280 | NB2 ML (bfgs) | +16.43 [+13.62, +19.31] | <0.001 | <0.001 | 0.0681 | 1.162 [1.134, 1.191] | none | +15.89 [+13.18, +18.67] |
| CN | Medical oncology | 263 | NB2 ML (bfgs) | +16.93 [+13.25, +20.74] | <0.001 | <0.001 | 0.1096 | 1.151 [1.121, 1.181] | 2011 | +25.37 [+19.49, +31.54] |
| CN | Ophthalmology | 520 | NB2 ML (bfgs) | +12.37 [+9.75, +15.05] | <0.001 | <0.001 | 0.0941 | 1.115 [1.093, 1.137] | 2008 | +18.67 [+13.71, +23.86] |
| CN | Orthopaedics | 842 | NB2 ML (bfgs) | +15.10 [+12.86, +17.38] | <0.001 | <0.001 | 0.0304 | 1.145 [1.127, 1.163] | 2011 | +20.60 [+17.03, +24.28] |
| CN | Pediatrics | 71 | NB2 ML (bfgs) | +8.71 [+4.20, +13.43] | <0.001 | <0.001 | 0.2644 | 1.078 [1.036, 1.123] | 2014 | +9.98 [+5.02, +15.16] |
| CN | Psychiatry | 194 | quasi-Poisson (NB alpha at Poisson boundary) | +17.85 [+15.64, +20.11] | <0.001 | <0.001 | | 1.184 [1.161, 1.208] | none | +17.85 [+15.40, +20.36] |
| CN | Radiation oncology | 834 | NB2 ML (bfgs) | +14.39 [+12.45, +16.36] | <0.001 | <0.001 | 0.0630 | 1.153 [1.133, 1.174] | none | +14.43 [+12.59, +16.30] |
| CN | Respiratory medicine | 380 | NB2 ML (bfgs) | +16.05 [+13.65, +18.50] | <0.001 | <0.001 | 0.0737 | 1.158 [1.132, 1.184] | none | +15.44 [+12.90, +18.03] |
| CN | General & GI surgery | 238 | quasi-Poisson (NB alpha at Poisson boundary) | +12.40 [+10.01, +14.85] | <0.001 | <0.001 | | 1.127 [1.103, 1.152] | 2006 | +47.18 [+16.98, +85.17] |
| CN | Urology | 231 | NB2 ML (bfgs) | +12.69 [+9.26, +16.24] | <0.001 | <0.001 | 0.1953 | 1.113 [1.084, 1.143] | 2010 | +16.05 [+12.74, +19.46] |
| AU | All 24 specialties (pooled) | 13,553 | NB2 ML (bfgs) | +1.21 [+0.84, +1.58] | <0.001 | | 0.0052 | 1.012 [1.008, 1.016] | 2014 | +1.03 [+0.74, +1.31] |
| AU | Allergy, immunology & rheumatology | 878 | quasi-Poisson (NB alpha at Poisson boundary) | +1.54 [+0.76, +2.33] | <0.001 | <0.001 | 0.000001 | 1.016 [1.008, 1.024] | none | +1.54 [+0.69, +2.39] |
| AU | Anesthesiology | 327 | NB2 ML (bfgs) | +3.85 [+2.54, +5.18] | <0.001 | <0.001 | 0.000001 | 1.040 [1.027, 1.052] | none | +3.85 [+2.54, +5.18] |
| AU | Cardiology | 479 | quasi-Poisson (NB alpha at Poisson boundary) | +2.41 [+1.36, +3.47] | <0.001 | <0.001 | 0.0000 | 1.024 [1.014, 1.035] | none | +2.41 [+1.32, +3.51] |
| AU | Dermatology | 452 | NB2 ML (bfgs) | +1.06 [−0.09, +2.21] | 0.071 | 0.101 | 0.0026 | 1.011 [0.999, 1.023] | none | +1.06 [−0.14, +2.27] |
| AU | Diabetes & endocrinology | 1,458 | NB2 ML (bfgs) | +1.00 [+0.34, +1.66] | 0.003 | 0.006 | 0.0023 | 1.010 [1.003, 1.018] | 2009 | +1.17 [+0.51, +1.84] |
| AU | Diagnostic radiology | 123 | NB2 ML (bfgs) | −0.43 [−2.49, +1.67] | 0.685 | 0.745 | 0.0006 | 0.996 [0.974, 1.018] | 2016 | −1.86 [−4.43, +0.78] |
| AU | Emergency medicine | 366 | NB2 ML (bfgs) | +3.61 [+2.20, +5.05] | <0.001 | <0.001 | 0.0082 | 1.038 [1.023, 1.054] | 2005 | +5.05 [+3.17, +6.97] |
| AU | Gastroenterology & hepatology | 794 | quasi-Poisson (NB alpha at Poisson boundary) | −1.10 [−1.79, −0.40] | 0.002 | 0.004 | | 0.989 [0.982, 0.996] | none | −1.10 [−1.93, −0.26] |
| AU | Hematology | 841 | NB2 ML (bfgs) | +1.70 [+0.80, +2.61] | <0.001 | <0.001 | 0.0065 | 1.017 [1.008, 1.027] | none | +1.70 [+0.73, +2.68] |
| AU | Infectious diseases | 723 | NB2 ML (bfgs) | +2.95 [+1.59, +4.34] | <0.001 | <0.001 | 0.0464 | 1.027 [1.014, 1.041] | 2000, 2009 | +1.31 [−0.54, +3.19] |
| AU | Nephrology | 684 | NB2 ML (bfgs) | +1.05 [+0.05, +2.06] | 0.040 | 0.060 | 0.0067 | 1.011 [1.000, 1.022] | none | +1.03 [−0.004, +2.08] |
| AU | Neurology | 784 | NB2 ML (bfgs) | +1.04 [+0.11, +1.97] | 0.028 | 0.043 | 0.0095 | 1.010 [1.001, 1.020] | 2012 | +1.06 [+0.19, +1.93] |
| AU | Neurosurgery | 189 | NB2 ML (bfgs) | +0.52 [−1.48, +2.56] | 0.613 | 0.684 | 0.0451 | 1.003 [0.983, 1.024] | 2013 | +0.73 [−1.24, +2.74] |
| AU | Nuclear medicine | 269 | NB2 ML (bfgs) | +1.12 [−0.50, +2.77] | 0.175 | 0.227 | 0.0477 | 1.012 [0.994, 1.030] | none | +1.16 [−0.47, +2.82] |
| AU | Obstetrics & gynecology | 588 | NB2 ML (bfgs) | +1.59 [+0.54, +2.66] | 0.003 | 0.006 | 0.0099 | 1.016 [1.005, 1.028] | 2001 | +3.04 [+1.62, +4.49] |
| AU | Medical oncology | 356 | NB2 ML (bfgs) | +2.62 [+1.23, +4.03] | <0.001 | <0.001 | 0.0038 | 1.027 [1.013, 1.041] | none | +2.63 [+1.27, +4.01] |
| AU | Ophthalmology | 430 | NB2 ML (bfgs) | +0.56 [−0.89, +2.02] | 0.452 | 0.521 | 0.0383 | 1.005 [0.990, 1.020] | 2006 | +1.61 [−0.01, +3.25] |
| AU | Orthopaedics | 742 | NB2 ML (bfgs) | +1.10 [+0.16, +2.06] | 0.022 | 0.035 | 0.0027 | 1.011 [1.001, 1.021] | none | +1.09 [+0.15, +2.04] |
| AU | Pediatrics | 708 | NB2 ML (bfgs) | +2.93 [+1.90, +3.98] | <0.001 | <0.001 | 0.0084 | 1.031 [1.019, 1.042] | 2019 | +1.99 [+0.83, +3.16] |
| AU | Psychiatry | 367 | quasi-Poisson (NB alpha at Poisson boundary) | +2.34 [+1.10, +3.60] | <0.001 | <0.001 | 0.0000 | 1.024 [1.011, 1.037] | none | +2.34 [+1.08, +3.62] |
| AU | Radiation oncology | 446 | NB2 ML (bfgs) | +1.86 [+0.65, +3.08] | 0.003 | 0.005 | 0.0052 | 1.019 [1.006, 1.032] | 2007, 2015 | +0.14 [−1.34, +1.63] |
| AU | Respiratory medicine | 1,081 | NB2 ML (bfgs) | +1.25 [+0.55, +1.96] | <0.001 | 0.001 | 0.000001 | 1.013 [1.005, 1.021] | none | +1.25 [+0.49, +2.02] |

| Country | Specialty | Σ articles | Model | Annual change, %/y [95% CI] | p | q (BH) | α (NB) | Quasi-binomial OR/y [95% CI] | Joinpoints | AAPC 1996–2025, %/y [95% CI] |
|---|---|---|---|---|---|---|---|---|---|---|
| AU | General & GI surgery | 288 | quasi-Poisson (NB alpha at Poisson boundary) | −1.30 [−2.37, −0.21] | 0.019 | 0.031 | 0.000001 | 0.987 [0.976, 0.998] | none | −1.30 [−2.59, +0.02] |
| AU | Urology | 180 | NB2 ML (bfgs) | +1.65 [−0.56, +3.91] | 0.145 | 0.191 | 0.0653 | 1.016 [0.993, 1.040] | none | +1.62 [−0.55, +3.84] |
| KR | All 24 specialties (pooled) | 11,020 | NB2 ML (bfgs) | +6.68 [+5.22, +8.15] | <0.001 | | 0.0815 | 1.054 [1.042, 1.067] | 2009, 2014 | +6.54 [+6.03, +7.06] |
| KR | Allergy, immunology & rheumatology | 383 | NB2 ML (bfgs) | +3.76 [+2.42, +5.12] | <0.001 | <0.001 | 0.0007 | 1.038 [1.024, 1.053] | none | +3.76 [+2.43, +5.10] |
| KR | Anesthesiology | 245 | NB2 ML (bfgs) | +7.12 [+3.81, +10.53] | <0.001 | <0.001 | 0.2817 | 1.062 [1.031, 1.094] | 2004, 2007 | +5.57 [+2.77, +8.45] |
| KR | Cardiology | 297 | NB2 ML (bfgs) | +9.41 [+7.20, +11.66] | <0.001 | <0.001 | 0.0865 | 1.089 [1.068, 1.111] | 2009 | +11.47 [+9.31, +13.66] |
| KR | Dermatology | 437 | NB2 ML (bfgs) | +3.97 [+2.44, +5.51] | <0.001 | <0.001 | 0.0401 | 1.039 [1.024, 1.055] | 2011 | +4.20 [+2.75, +5.68] |
| KR | Diabetes & endocrinology | 528 | NB2 ML (bfgs) | +6.30 [+4.86, +7.77] | <0.001 | <0.001 | 0.0265 | 1.061 [1.047, 1.076] | 2013 | +6.67 [+5.35, +8.01] |
| KR | Diagnostic radiology | 2,656 | NB2 ML (bfgs) | +5.02 [+3.87, +6.19] | <0.001 | <0.001 | 0.0459 | 1.047 [1.035, 1.059] | 2015 | +4.35 [+3.68, +5.03] |
| KR | Emergency medicine | 84 | NB2 ML (bfgs) | +8.17 [+1.19, +15.63] | 0.021 | 0.034 | 0.8059 | 1.047 [0.998, 1.099] | not fitted | |
| KR | Gastroenterology & hepatology | 947 | NB2 ML (bfgs) | +6.86 [+4.78, +8.97] | <0.001 | <0.001 | 0.1324 | 1.059 [1.041, 1.078] | 1999, 2011 | +11.55 [+7.36, +15.91] |
| KR | Hematology | 146 | NB2 ML (bfgs) | +3.09 [+0.66, +5.57] | 0.012 | 0.020 | 0.0892 | 1.030 [1.006, 1.055] | 2001 | +9.20 [+4.35, +14.28] |
| KR | Infectious diseases | 288 | quasi-Poisson (NB alpha at Poisson boundary) | +6.88 [+5.33, +8.45] | <0.001 | <0.001 | 0.0000 | 1.069 [1.054, 1.085] | none | +6.88 [+5.23, +8.55] |
| KR | Nephrology | 355 | NB2 ML (bfgs) | +3.66 [+1.70, +5.66] | <0.001 | <0.001 | 0.0932 | 1.036 [1.016, 1.056] | 2010 | +3.94 [+2.26, +5.64] |
| KR | Neurology | 355 | NB2 ML (bfgs) | +5.76 [+3.83, +7.72] | <0.001 | <0.001 | 0.0691 | 1.052 [1.034, 1.071] | 2005, 2022 | +6.14 [+3.06, +9.31] |
| KR | Neurosurgery | 878 | NB2 ML (bfgs) | +4.95 [+2.64, +7.32] | <0.001 | <0.001 | 0.1514 | 1.028 [1.010, 1.047] | 2010 | +6.08 [+4.71, +7.47] |
| KR | Nuclear medicine | 358 | NB2 ML (bfgs) | +0.64 [−1.59, +2.91] | 0.579 | 0.653 | 0.1558 | 1.004 [0.984, 1.024] | 2002, 2018 | +0.91 [−1.83, +3.73] |
| KR | Obstetrics & gynecology | 128 | NB2 ML (bfgs) | −0.002 [−2.26, +2.31] | 0.999 | 0.999 | 0.0505 | 1.000 [0.977, 1.024] | none | +0.03 [−2.34, +2.46] |
| KR | Medical oncology | 226 | NB2 ML (bfgs) | +7.19 [+3.59, +10.92] | <0.001 | <0.001 | 0.2649 | 1.055 [1.026, 1.085] | 2008 | +12.83 [+8.91, +16.89] |
| KR | Ophthalmology | 371 | NB2 ML (bfgs) | +11.08 [+6.69, +15.65] | <0.001 | <0.001 | 0.3812 | 1.065 [1.034, 1.097] | 2013 | +11.40 [+8.89, +13.97] |
| KR | Orthopaedics | 1,021 | NB2 ML (bfgs) | +5.76 [+3.59, +7.98] | <0.001 | <0.001 | 0.1330 | 1.039 [1.020, 1.059] | 2011 | +6.64 [+5.40, +7.90] |
| KR | Pediatrics | 29 | not fitted (sparse) | | | | | | not fitted | |
| KR | Psychiatry | 52 | NB2 ML (bfgs) | +8.12 [+4.41, +11.95] | <0.001 | <0.001 | 0.0851 | 1.083 [1.046, 1.121] | 2017 | +8.48 [+5.42, +11.64] |
| KR | Radiation oncology | 438 | NB2 ML (bfgs) | +4.09 [+2.40, +5.80] | <0.001 | <0.001 | 0.0507 | 1.037 [1.020, 1.055] | 2009 | +5.64 [+3.97, +7.33] |
| KR | Respiratory medicine | 299 | NB2 ML (bfgs) | +6.26 [+4.26, +8.29] | <0.001 | <0.001 | 0.0904 | 1.061 [1.041, 1.082] | 2006, 2018 | +11.22 [+8.80, +13.69] |
| KR | General & GI surgery | 243 | NB2 ML (bfgs) | +7.18 [+3.88, +10.57] | <0.001 | <0.001 | 0.2192 | 1.052 [1.026, 1.079] | 2013 | +7.61 [+5.26, +10.01] |
| KR | Urology | 256 | NB2 ML (bfgs) | +1.99 [−0.22, +4.25] | 0.077 | 0.109 | 0.0819 | 1.024 [1.002, 1.047] | 2011 | +0.62 [−1.49, +2.77] |
| ES | All 24 specialties (pooled) | 10,939 | NB2 ML (bfgs) | −0.21 [−0.49, +0.06] | 0.132 | | 0.0015 | 0.998 [0.995, 1.001] | none | −0.21 [−0.46, +0.05] |
| ES | Allergy, immunology & rheumatology | 905 | quasi-Poisson (NB alpha at Poisson boundary) | −1.88 [−2.65, −1.10] | <0.001 | <0.001 | 0.0000 | 0.981 [0.973, 0.989] | none | −1.88 [−2.69, −1.06] |
| ES | Anesthesiology | 125 | quasi-Poisson (NB alpha at Poisson boundary) | +2.26 [+0.33, +4.23] | 0.021 | 0.034 | | 1.023 [1.003, 1.043] | none | +2.26 [+0.17, +4.39] |
| ES | Cardiology | 514 | NB2 ML (bfgs) | +2.90 [+1.85, +3.97] | <0.001 | <0.001 | 0.000001 | 1.030 [1.019, 1.040] | none | +2.90 [+1.85, +3.97] |
| ES | Dermatology | 335 | NB2 ML (bfgs) | +3.28 [+1.73, +4.85] | <0.001 | <0.001 | 0.0257 | 1.033 [1.017, 1.049] | 2013 | +3.05 [+1.53, +4.58] |
| ES | Diabetes & endocrinology | 893 | quasi-Poisson (NB alpha at Poisson boundary) | −0.13 [−0.87, +0.62] | 0.732 | 0.777 | | 0.999 [0.991, 1.006] | none | −0.13 [−0.92, +0.67] |
| ES | Diagnostic radiology | 354 | NB2 ML (bfgs) | −0.98 [−2.25, +0.31] | 0.135 | 0.181 | 0.0088 | 0.990 [0.976, 1.004] | 2003, 2014 | +1.11 [−0.54, +2.80] |
| ES | Emergency medicine | 42 | NB2 ML (bfgs) | +4.58 [−0.42, +9.84] | 0.073 | 0.104 | 0.3543 | 1.043 [0.995, 1.093] | not fitted | |
| ES | Gastroenterology & hepatology | 1,405 | quasi-Poisson (NB alpha at Poisson boundary) | −1.22 [−1.89, −0.55] | <0.001 | <0.001 | 0.0000 | 0.987 [0.980, 0.994] | none | −1.22 [−1.87, −0.58] |
| ES | Hematology | 690 | NB2 ML (bfgs) | +2.07 [+0.87, +3.28] | <0.001 | 0.001 | 0.0368 | 1.021 [1.008, 1.034] | 2002, 2005 | +3.19 [+1.75, +4.65] |
| ES | Infectious diseases | 1,105 | NB2 ML (bfgs) | +0.22 [−0.96, +1.40] | 0.718 | 0.765 | 0.0436 | 1.000 [0.988, 1.012] | 2005 | +1.54 [+0.52, +2.57] |
| ES | Nephrology | 693 | NB2 ML (bfgs) | −1.36 [−2.52, −0.18] | 0.024 | 0.038 | 0.0275 | 0.985 [0.972, 0.999] | none | −1.41 [−2.70, −0.11] |
| ES | Neurology | 488 | quasi-Poisson (NB alpha at Poisson boundary) | +1.75 [+0.69, +2.83] | 0.001 | 0.002 | 0.0000 | 1.018 [1.007, 1.029] | none | +1.75 [+0.70, +2.82] |
| ES | Neurosurgery | 275 | NB2 ML (bfgs) | +0.09 [−1.39, +1.60] | 0.904 | 0.927 | 0.0106 | 1.001 [0.984, 1.019] | 2002 | −1.54 [−3.14, +0.09] |
| ES | Nuclear medicine | 158 | NB2 ML (bfgs) | −2.00 [−3.87, −0.10] | 0.039 | 0.058 | 0.0282 | 0.980 [0.961, 0.999] | 2021 | −5.70 [−9.13, −2.15] |
| ES | Obstetrics & gynecology | 186 | NB2 ML (bfgs) | +3.90 [+2.13, +5.70] | <0.001 | <0.001 | 0.0040 | 1.039 [1.020, 1.059] | none | +3.90 [+2.15, +5.68] |
| ES | Medical oncology | 432 | quasi-Poisson (NB alpha at Poisson boundary) | +1.80 [+0.58, +3.03] | 0.004 | 0.007 | 0.000001 | 1.018 [1.006, 1.031] | none | +1.80 [+0.57, +3.04] |

| Country | Specialty | Σ articles | Model | Annual change, %/y [95% CI] | p | q (BH) | α (NB) | Quasi-binomial OR/y [95% CI] | Joinpoints | AAPC 1996–2025, %/y [95% CI] |
|---|---|---|---|---|---|---|---|---|---|---|
| ES | Ophthalmology | 216 | NB2 ML (bfgs) | +0.12 [−1.99, +2.27] | 0.915 | 0.936 | 0.0833 | 1.000 [0.979, 1.022] | 2009 | +0.93 [−1.05, +2.94] |
| ES | Orthopaedics | 151 | NB2 ML (bfgs) | +0.67 [−1.49, +2.88] | 0.545 | 0.617 | 0.0393 | 1.007 [0.984, 1.031] | none | +0.70 [−1.58, +3.04] |
| ES | Pediatrics | 130 | NB2 ML (bfgs) | +3.49 [+1.15, +5.88] | 0.003 | 0.006 | 0.0327 | 1.036 [1.011, 1.060] | none | +3.53 [+1.15, +5.96] |
| ES | Psychiatry | 145 | NB2 ML (bfgs) | −0.41 [−2.83, +2.08] | 0.745 | 0.789 | 0.0819 | 0.998 [0.973, 1.024] | 2003, 2009 | −3.67 [−6.34, −0.93] |
| ES | Radiation oncology | 212 | quasi-Poisson (NB alpha at Poisson boundary) | −0.32 [−1.92, +1.31] | 0.702 | 0.758 | | 0.997 [0.981, 1.013] | 2003 | +1.53 [−0.83, +3.94] |
| ES | Respiratory medicine | 1,050 | NB2 ML (bfgs) | −0.87 [−1.77, +0.03] | 0.058 | 0.084 | 0.0121 | 0.992 [0.983, 1.002] | 2011 | −1.40 [−2.24, −0.56] |
| ES | General & GI surgery | 167 | quasi-Poisson (NB alpha at Poisson boundary) | −1.14 [−2.61, +0.34] | 0.132 | 0.177 | | 0.988 [0.974, 1.004] | none | −1.14 [−2.84, +0.59] |
| ES | Urology | 268 | quasi-Poisson (NB alpha at Poisson boundary) | −2.59 [−4.40, −0.75] | 0.006 | 0.010 | | 0.974 [0.955, 0.992] | none | −2.59 [−4.23, −0.93] |
| SE | All 24 specialties (pooled) | 10,677 | NB2 ML (bfgs) | −1.09 [−1.37, −0.80] | <0.001 | | 0.0018 | 0.989 [0.986, 0.992] | 2008 | −1.12 [−1.35, −0.90] |
| SE | Allergy, immunology & rheumatology | 1,061 | NB2 ML (bfgs) | −2.02 [−2.78, −1.26] | <0.001 | <0.001 | 0.0011 | 0.979 [0.971, 0.987] | none | −2.02 [−2.82, −1.21] |
| SE | Anesthesiology | 246 | quasi-Poisson (NB alpha at Poisson boundary) | +0.01 [−1.31, +1.35] | 0.986 | 0.995 | 0.0000 | 1.000 [0.987, 1.014] | none | +0.01 [−1.48, +1.52] |
| SE | Cardiology | 636 | NB2 ML (bfgs) | +1.85 [+0.74, +2.97] | 0.001 | 0.002 | 0.0211 | 1.019 [1.007, 1.031] | 2006, 2014 | +0.36 [−0.79, +1.51] |
| SE | Dermatology | 357 | NB2 ML (bfgs) | −2.22 [−3.47, −0.94] | <0.001 | 0.001 | 0.0012 | 0.977 [0.965, 0.990] | none | −2.21 [−3.49, −0.92] |
| SE | Diabetes & endocrinology | 1,531 | quasi-Poisson (NB alpha at Poisson boundary) | −0.88 [−1.46, −0.28] | 0.004 | 0.007 | 0.0000 | 0.991 [0.985, 0.997] | none | −0.88 [−1.48, −0.27] |
| SE | Diagnostic radiology | 233 | NB2 ML (bfgs) | −1.47 [−3.24, +0.33] | 0.108 | 0.148 | 0.0679 | 0.984 [0.965, 1.004] | 2009 | −1.58 [−2.97, −0.17] |
| SE | Emergency medicine | 22 | not fitted (sparse) | | | | | | not fitted | |
| SE | Gastroenterology & hepatology | 443 | NB2 ML (bfgs) | −3.07 [−4.28, −1.85] | <0.001 | <0.001 | 0.0096 | 0.968 [0.956, 0.981] | 2013 | −2.28 [−3.46, −1.08] |
| SE | Hematology | 622 | NB2 ML (bfgs) | −1.24 [−2.25, −0.22] | 0.018 | 0.029 | 0.0021 | 0.987 [0.977, 0.998] | none | −1.23 [−2.22, −0.22] |
| SE | Infectious diseases | 513 | quasi-Poisson (NB alpha at Poisson boundary) | −2.37 [−3.29, −1.44] | <0.001 | <0.001 | 0.0000 | 0.976 [0.967, 0.985] | none | −2.37 [−3.35, −1.38] |
| SE | Nephrology | 424 | NB2 ML (bfgs) | −2.46 [−3.76, −1.14] | <0.001 | <0.001 | 0.0097 | 0.974 [0.960, 0.988] | 2005 | −2.54 [−3.66, −1.41] |
| SE | Neurology | 431 | NB2 ML (bfgs) | +2.62 [+1.31, +3.95] | <0.001 | <0.001 | 0.0238 | 1.027 [1.013, 1.041] | 2002, 2017 | +0.13 [−1.50, +1.80] |
| SE | Neurosurgery | 415 | NB2 ML (bfgs) | −1.03 [−2.20, +0.14] | 0.084 | 0.117 | 0.0062 | 0.990 [0.977, 1.002] | 2017 | −0.50 [−1.57, +0.57] |
| SE | Nuclear medicine | 315 | NB2 ML (bfgs) | −0.83 [−2.13, +0.50] | 0.221 | 0.275 | 0.0115 | 0.991 [0.978, 1.005] | 2016 | −1.75 [−3.20, −0.28] |
| SE | Obstetrics & gynecology | 526 | NB2 ML (bfgs) | −0.48 [−1.65, +0.69] | 0.419 | 0.488 | 0.0188 | 0.995 [0.982, 1.008] | 2013, 2016 | +1.09 [−0.22, +2.41] |
| SE | Medical oncology | 216 | quasi-Poisson (NB alpha at Poisson boundary) | −0.40 [−2.06, +1.28] | 0.637 | 0.702 | 0.0000 | 0.996 [0.979, 1.013] | none | −0.40 [−2.12, +1.35] |
| SE | Ophthalmology | 76 | NB2 ML (bfgs) | −1.39 [−4.29, +1.60] | 0.357 | 0.425 | 0.0723 | 0.986 [0.957, 1.016] | none | −1.40 [−4.04, +1.33] |
| SE | Orthopaedics | 485 | NB2 ML (bfgs) | −3.45 [−4.57, −2.30] | <0.001 | <0.001 | 0.0110 | 0.965 [0.953, 0.977] | none | −3.44 [−4.50, −2.37] |
| SE | Pediatrics | 197 | quasi-Poisson (NB alpha at Poisson boundary) | −2.12 [−3.61, −0.61] | 0.006 | 0.010 | | 0.979 [0.963, 0.994] | none | −2.12 [−3.86, −0.36] |
| SE | Psychiatry | 241 | NB2 ML (bfgs) | +3.58 [+1.88, +5.30] | <0.001 | <0.001 | 0.0288 | 1.037 [1.018, 1.056] | none | +3.58 [+1.93, +5.26] |
| SE | Radiation oncology | 223 | quasi-Poisson (NB alpha at Poisson boundary) | −4.64 [−6.16, −3.10] | <0.001 | <0.001 | 0.0000 | 0.953 [0.938, 0.969] | none | −4.64 [−6.24, −3.02] |
| SE | Respiratory medicine | 535 | NB2 ML (bfgs) | −2.43 [−3.50, −1.34] | <0.001 | <0.001 | 0.0029 | 0.975 [0.964, 0.987] | none | −2.44 [−3.48, −1.39] |
| SE | General & GI surgery | 523 | NB2 ML (bfgs) | +0.90 [−0.23, +2.04] | 0.120 | 0.162 | 0.0149 | 1.009 [0.997, 1.021] | none | +0.86 [−0.21, +1.93] |
| SE | Urology | 406 | NB2 ML (bfgs) | −2.44 [−3.87, −0.98] | 0.001 | 0.002 | 0.0128 | 0.975 [0.959, 0.991] | none | −2.48 [−4.10, −0.83] |
| CH | All 24 specialties (pooled) | 9,123 | NB2 ML (bfgs) | +0.92 [+0.63, +1.22] | <0.001 | | 0.0015 | 1.009 [1.006, 1.012] | 2002 | +1.22 [+0.87, +1.57] |
| CH | Allergy, immunology & rheumatology | 615 | NB2 ML (bfgs) | +1.66 [+0.51, +2.82] | 0.004 | 0.008 | 0.0146 | 1.016 [1.004, 1.029] | none | +1.62 [+0.47, +2.77] |
| CH | Anesthesiology | 319 | NB2 ML (bfgs) | +0.17 [−1.31, +1.68] | 0.821 | 0.857 | 0.0261 | 1.002 [0.987, 1.018] | none | +0.20 [−1.13, +1.55] |
| CH | Cardiology | 550 | NB2 ML (bfgs) | +2.21 [+1.04, +3.39] | <0.001 | <0.001 | 0.0171 | 1.023 [1.010, 1.036] | 2007, 2012 | +0.82 [−0.49, +2.13] |
| CH | Dermatology | 261 | NB2 ML (bfgs) | −0.07 [−1.53, +1.42] | 0.929 | 0.948 | 0.0004 | 0.999 [0.984, 1.015] | none | −0.07 [−1.53, +1.42] |
| CH | Diabetes & endocrinology | 422 | NB2 ML (bfgs) | +0.23 [−1.00, +1.49] | 0.713 | 0.763 | 0.0122 | 1.002 [0.989, 1.015] | none | +0.21 [−0.94, +1.38] |
| CH | Diagnostic radiology | 899 | NB2 ML (bfgs) | −0.56 [−1.82, +0.71] | 0.383 | 0.451 | 0.0505 | 0.994 [0.981, 1.006] | 2003 | +1.17 [−0.04, +2.39] |
| CH | Emergency medicine | 40 | NB2 ML (bfgs) | +3.91 [−0.17, +8.17] | 0.061 | 0.088 | 0.0194 | 1.039 [0.998, 1.083] | not fitted | |
| CH | Gastroenterology & hepatology | 511 | quasi-Poisson (NB alpha at Poisson boundary) | −2.81 [−3.67, −1.93] | <0.001 | <0.001 | 0.0000 | 0.972 [0.963, 0.980] | none | −2.81 [−3.84, −1.76] |
| CH | Hematology | 497 | quasi-Poisson (NB alpha at Poisson boundary) | +0.16 [−0.67, +1.01] | 0.701 | 0.758 | 0.0000 | 1.002 [0.993, 1.010] | none | +0.16 [−0.93, +1.27] |

| Country | Specialty | Σ articles | Model | Annual change, %/y [95% CI] | p | q (BH) | α (NB) | Quasi-binomial OR/y [95% CI] | Joinpoints | AAPC 1996–2025, %/y [95% CI] |
|---|---|---|---|---|---|---|---|---|---|---|
| CH | Infectious diseases | 666 | NB2 ML (bfgs) | +2.31 [+1.21, +3.42] | <0.001 | <0.001 | 0.0170 | 1.023 [1.011, 1.035] | none | +2.26 [+1.18, +3.35] |
| CH | Nephrology | 377 | quasi-Poisson (NB alpha at Poisson boundary) | +0.80 [−0.37, +1.99] | 0.180 | 0.232 | 0.0000 | 1.008 [0.996, 1.020] | none | +0.80 [−0.46, +2.08] |
| CH | Neurology | 440 | quasi-Poisson (NB alpha at Poisson boundary) | +2.51 [+1.46, +3.58] | <0.001 | <0.001 | 0.0000 | 1.026 [1.015, 1.036] | none | +2.51 [+1.40, +3.64] |
| CH | Neurosurgery | 430 | NB2 ML (bfgs) | +3.86 [+2.05, +5.70] | <0.001 | <0.001 | 0.0801 | 1.042 [1.022, 1.061] | none | +4.11 [+2.45, +5.79] |
| CH | Nuclear medicine | 455 | NB2 ML (bfgs) | +3.09 [+1.83, +4.36] | <0.001 | <0.001 | 0.0174 | 1.031 [1.017, 1.045] | 2006 | +4.45 [+2.97, +5.96] |
| CH | Obstetrics & gynecology | 157 | quasi-Poisson (NB alpha at Poisson boundary) | −3.28 [−5.10, −1.43] | <0.001 | 0.001 | 0.0000 | 0.967 [0.949, 0.986] | 2000 | −1.82 [−4.28, +0.70] |
| CH | Medical oncology | 292 | quasi-Poisson (NB alpha at Poisson boundary) | −2.79 [−4.21, −1.35] | <0.001 | <0.001 | | 0.972 [0.957, 0.986] | none | −2.79 [−4.28, −1.28] |
| CH | Ophthalmology | 79 | NB2 ML (bfgs) | +0.55 [−2.30, +3.48] | 0.709 | 0.762 | 0.0615 | 1.005 [0.976, 1.035] | none | +0.52 [−2.37, +3.50] |
| CH | Orthopaedics | 581 | quasi-Poisson (NB alpha at Poisson boundary) | −0.27 [−1.24, +0.72] | 0.595 | 0.669 | 0.0000 | 0.997 [0.987, 1.007] | none | −0.27 [−1.27, +0.75] |
| CH | Pediatrics | 90 | NB2 ML (bfgs) | −1.83 [−4.70, +1.12] | 0.222 | 0.275 | 0.0788 | 0.982 [0.953, 1.012] | none | −1.76 [−4.70, +1.26] |
| CH | Psychiatry | 125 | NB2 ML (bfgs) | +3.08 [+0.93, +5.28] | 0.005 | 0.008 | 0.00001 | 1.031 [1.009, 1.054] | none | +3.08 [+0.91, +5.30] |
| CH | Radiation oncology | 350 | NB2 ML (bfgs) | +0.92 [−0.65, +2.51] | 0.253 | 0.308 | 0.0540 | 1.010 [0.993, 1.028] | 2010 | +0.67 [−0.58, +1.93] |
| CH | Respiratory medicine | 477 | NB2 ML (bfgs) | +0.34 [−1.01, +1.71] | 0.625 | 0.693 | 0.0332 | 1.005 [0.991, 1.019] | 2018 | −2.16 [−3.92, −0.37] |
| CH | General & GI surgery | 244 | NB2 ML (bfgs) | +0.24 [−1.40, +1.91] | 0.774 | 0.815 | 0.0301 | 1.002 [0.985, 1.019] | 2008 | +1.03 [−0.68, +2.76] |
| CH | Urology | 246 | quasi-Poisson (NB alpha at Poisson boundary) | −0.72 [−2.22, +0.81] | 0.355 | 0.423 | | 0.993 [0.978, 1.008] | 2015 | −3.91 [−6.90, −0.84] |
| DK | All 24 specialties (pooled) | 7,717 | NB2 ML (bfgs) | +2.36 [+2.01, +2.72] | <0.001 | | 0.0028 | 1.024 [1.020, 1.028] | 2011, 2014 | +1.99 [+1.65, +2.33] |
| DK | Allergy, immunology & rheumatology | 507 | quasi-Poisson (NB alpha at Poisson boundary) | +0.70 [−0.36, +1.76] | 0.196 | 0.249 | 0.0000 | 1.007 [0.996, 1.018] | none | +0.70 [−0.40, +1.81] |
| DK | Anesthesiology | 201 | NB2 ML (bfgs) | +2.56 [+0.79, +4.36] | 0.004 | 0.008 | 0.0197 | 1.026 [1.008, 1.044] | 2013 | +1.98 [+0.11, +3.89] |
| DK | Cardiology | 608 | quasi-Poisson (NB alpha at Poisson boundary) | +7.59 [+6.69, +8.50] | <0.001 | <0.001 | 0.0000 | 1.078 [1.069, 1.087] | none | +7.59 [+6.58, +8.62] |
| DK | Dermatology | 414 | NB2 ML (bfgs) | +2.09 [+0.58, +3.63] | 0.007 | 0.011 | 0.0464 | 1.022 [1.006, 1.038] | 2002, 2009 | +0.11 [−1.58, +1.84] |
| DK | Diabetes & endocrinology | 1,722 | NB2 ML (bfgs) | +2.09 [+1.42, +2.76] | <0.001 | <0.001 | 0.0058 | 1.022 [1.015, 1.029] | none | +2.08 [+1.46, +2.71] |
| DK | Diagnostic radiology | 74 | NB2 ML (bfgs) | +2.23 [−0.87, +5.42] | 0.161 | 0.211 | 0.1243 | 1.024 [0.989, 1.060] | none | +2.36 [−0.79, +5.62] |
| DK | Emergency medicine | 32 | NB2 ML (bfgs) | +9.99 [+3.49, +16.89] | 0.002 | 0.004 | 0.2599 | 1.092 [1.037, 1.149] | not fitted | |
| DK | Gastroenterology & hepatology | 390 | NB2 ML (bfgs) | −0.16 [−1.85, +1.57] | 0.859 | 0.886 | 0.1079 | 0.995 [0.977, 1.014] | 2009 | −0.20 [−1.53, +1.16] |
| DK | Hematology | 274 | quasi-Poisson (NB alpha at Poisson boundary) | +3.59 [+2.16, +5.05] | <0.001 | <0.001 | 0.0000 | 1.036 [1.022, 1.051] | none | +3.59 [+2.13, +5.08] |
| DK | Infectious diseases | 456 | quasi-Poisson (NB alpha at Poisson boundary) | +3.29 [+2.18, +4.42] | <0.001 | <0.001 | 0.0000 | 1.033 [1.022, 1.045] | none | +3.29 [+2.13, +4.47] |
| DK | Nephrology | 282 | quasi-Poisson (NB alpha at Poisson boundary) | −0.03 [−0.89, +0.85] | 0.955 | 0.971 | | 1.000 [0.991, 1.009] | none | −0.03 [−1.48, +1.46] |
| DK | Neurology | 336 | NB2 ML (bfgs) | +3.12 [+1.80, +4.46] | <0.001 | <0.001 | 0.0039 | 1.032 [1.018, 1.046] | none | +3.13 [+1.82, +4.46] |
| DK | Neurosurgery | 146 | NB2 ML (bfgs) | +3.60 [+1.02, +6.25] | 0.006 | 0.010 | 0.0776 | 1.042 [1.015, 1.070] | 2008 | +1.61 [−0.41, +3.66] |
| DK | Nuclear medicine | 197 | NB2 ML (bfgs) | +2.90 [+0.80, +5.04] | 0.007 | 0.011 | 0.0670 | 1.026 [1.006, 1.047] | 2017 | +1.67 [−0.28, +3.65] |
| DK | Obstetrics & gynecology | 260 | NB2 ML (bfgs) | +2.45 [+1.00, +3.93] | <0.001 | 0.002 | 0.000001 | 1.025 [1.010, 1.040] | none | +2.45 [+1.00, +3.93] |
| DK | Medical oncology | 179 | quasi-Poisson (NB alpha at Poisson boundary) | +1.63 [−0.20, +3.49] | 0.080 | 0.112 | 0.0000 | 1.016 [0.998, 1.035] | none | +1.63 [−0.27, +3.57] |
| DK | Ophthalmology | 49 | NB2 ML (bfgs) | +2.21 [−1.25, +5.79] | 0.213 | 0.268 | 0.0077 | 1.022 [0.987, 1.059] | not fitted | |
| DK | Orthopaedics | 241 | quasi-Poisson (NB alpha at Poisson boundary) | +2.57 [+0.96, +4.21] | 0.002 | 0.003 | | 1.026 [1.010, 1.042] | 2008 | +1.48 [−0.17, +3.16] |
| DK | Pediatrics | 108 | NB2 ML (bfgs) | −2.28 [−4.99, +0.51] | 0.108 | 0.148 | 0.0886 | 0.979 [0.951, 1.006] | 2017 | −6.48 [−11.19, −1.52] |
| DK | Psychiatry | 147 | quasi-Poisson (NB alpha at Poisson boundary) | +5.45 [+3.35, +7.58] | <0.001 | <0.001 | 0.0000 | 1.055 [1.034, 1.077] | 2008 | +4.72 [+2.84, +6.63] |
| DK | Radiation oncology | 397 | NB2 ML (bfgs) | +4.47 [+3.05, +5.90] | <0.001 | <0.001 | 0.0143 | 1.045 [1.030, 1.061] | none | +4.44 [+2.99, +5.91] |
| DK | Respiratory medicine | 332 | NB2 ML (bfgs) | +3.24 [+1.57, +4.94] | <0.001 | <0.001 | 0.0719 | 1.033 [1.016, 1.050] | none | +3.24 [+1.62, +4.89] |
| DK | General & GI surgery | 182 | NB2 ML (bfgs) | +0.22 [−1.84, +2.32] | 0.837 | 0.869 | 0.0803 | 1.000 [0.980, 1.022] | none | +0.05 [−1.95, +2.08] |
| DK | Urology | 183 | quasi-Poisson (NB alpha at Poisson boundary) | +1.07 [−0.75, +2.93] | 0.250 | 0.305 | | 1.011 [0.992, 1.030] | none | +1.07 [−0.86, +3.04] |

Annual change = $100 \cdot (\exp \beta - 1)$ for year in a negative binomial (NB2) model with offset log(basket total); quasi-Poisson where the NB dispersion was on the Poisson boundary (see Model). q, Benjamini–Hochberg over the 358 fitted country × specialty series, two sparse series not being fitted (supplementary information; not used for inference). Joinpoints: continuous piecewise log-linear quasi-Poisson model, 0–2 joinpoints chosen by a quasi-BIC; AAPC, average annual percent change; OR/y, odds ratio per year in the quasi-binomial logistic model; α, the NB2 dispersion parameter (variance $\mu + \alpha\mu^2$); CIs are conditional on the joinpoint locations. Blank cells: the series was not fitted (Σ articles below 30, shown as not fitted in the Model column) or, in the q column, the pooled series, which lie outside the 358-series adjustment. Joinpoints "none" means that zero joinpoints were selected and "not fitted" that the series was not eligible. Segment-specific APCs are included in the deposited results.

**(B) Heterogeneity of annual slopes.**

| Dimension | Unit | k | Cochran Q (df) | $I^2$ | τ (square root of the DerSimonian–Laird $\tau^2$, log scale) | Random-effects mean, %/y [95% CI] |
| --- | --- | --- | --- | --- | --- | --- |
| across fields (per country) | US | 24 | 645.3 (23) | 96% | 0.0085 | −0.11 [−0.47, +0.24] |
| across fields (per country) | GB | 24 | 520.1 (23) | 96% | 0.0151 | −1.08 [−1.69, −0.46] |
| across fields (per country) | DE | 24 | 219.6 (23) | 90% | 0.0120 | −1.28 [−1.80, −0.75] |
| across fields (per country) | JP | 24 | 422.5 (23) | 95% | 0.0199 | −3.80 [−4.61, −2.99] |
| across fields (per country) | FR | 24 | 149.1 (23) | 85% | 0.0101 | +0.10 [−0.35, +0.56] |
| across fields (per country) | NL | 24 | 184.5 (23) | 88% | 0.0125 | +0.49 [−0.06, +1.05] |
| across fields (per country) | IT | 24 | 242.6 (23) | 91% | 0.0139 | −1.50 [−2.10, −0.89] |
| across fields (per country) | CA | 24 | 193.2 (23) | 88% | 0.0114 | +0.39 [−0.11, +0.88] |
| across fields (per country) | CN | 24 | 129.0 (23) | 82% | 0.0216 | +15.99 [+14.85, +17.14] |
| across fields (per country) | AU | 24 | 125.4 (23) | 82% | 0.0113 | +1.45 [+0.93, +1.97] |
| across fields (per country) | KR | 23 | 93.7 (22) | 77% | 0.0178 | +5.23 [+4.31, +6.15] |
| across fields (per country) | ES | 24 | 174.5 (23) | 87% | 0.0164 | +0.44 [−0.30, +1.18] |
| across fields (per country) | SE | 23 | 182.8 (22) | 88% | 0.0162 | −1.15 [−1.86, −0.43] |
| across fields (per country) | CH | 24 | 175.5 (23) | 87% | 0.0174 | +0.51 [−0.26, +1.29] |
| across fields (per country) | DK | 24 | 224.7 (23) | 90% | 0.0212 | +2.53 [+1.57, +3.49] |
| across countries (per field) | Allergy, immunology & rheumatology | 15 | 831.8 (14) | 98% | 0.0279 | +0.59 [−0.83, +2.04] |
| across countries (per field) | Anesthesiology | 15 | 421.9 (14) | 97% | 0.0333 | +1.57 [−0.17, +3.35] |
| across countries (per field) | Cardiology | 15 | 1184.1 (14) | 99% | 0.0307 | +2.04 [+0.45, +3.66] |
| across countries (per field) | Dermatology | 15 | 745.0 (14) | 98% | 0.0353 | +0.87 [−0.94, +2.71] |
| across countries (per field) | Diabetes & endocrinology | 15 | 872.2 (14) | 98% | 0.0237 | +0.88 [−0.34, +2.12] |
| across countries (per field) | Diagnostic radiology | 15 | 957.5 (14) | 99% | 0.0416 | +1.27 [−0.87, +3.46] |
| across countries (per field) | Emergency medicine | 14 | 154.6 (13) | 92% | 0.0349 | +4.53 [+2.35, +6.75] |
| across countries (per field) | Gastroenterology & hepatology | 15 | 641.9 (14) | 98% | 0.0243 | +0.02 [−1.23, +1.29] |
| across countries (per field) | Hematology | 15 | 933.8 (14) | 99% | 0.0301 | +1.06 [−0.49, +2.63] |
| across countries (per field) | Infectious diseases | 15 | 364.0 (14) | 96% | 0.0212 | +0.91 [−0.20, +2.04] |
| across countries (per field) | Nephrology | 15 | 304.2 (14) | 95% | 0.0189 | +0.48 [−0.52, +1.48] |
| across countries (per field) | Neurology | 15 | 542.8 (14) | 97% | 0.0226 | +1.52 [+0.34, +2.72] |
| across countries (per field) | Neurosurgery | 15 | 389.9 (14) | 96% | 0.0208 | +0.59 [−0.53, +1.72] |
| across countries (per field) | Nuclear medicine | 15 | 653.5 (14) | 98% | 0.0351 | +0.85 [−0.96, +2.69] |
| across countries (per field) | Obstetrics & gynecology | 15 | 370.6 (14) | 96% | 0.0261 | +0.39 [−0.99, +1.78] |
| across countries (per field) | Medical oncology | 15 | 263.2 (14) | 95% | 0.0200 | +0.78 [−0.30, +1.88] |
| across countries (per field) | Ophthalmology | 15 | 182.0 (14) | 92% | 0.0259 | +0.82 [−0.60, +2.27] |
| across countries (per field) | Orthopaedics | 15 | 365.8 (14) | 96% | 0.0214 | +0.99 [−0.15, +2.13] |
| across countries (per field) | Pediatrics | 14 | 144.0 (13) | 91% | 0.0182 | −0.62 [−1.69, +0.47] |
| across countries (per field) | Psychiatry | 15 | 493.7 (14) | 97% | 0.0288 | +2.14 [+0.59, +3.71] |
| across countries (per field) | Radiation oncology | 15 | 435.9 (14) | 97% | 0.0257 | +1.01 [−0.34, +2.37] |
| across countries (per field) | Respiratory medicine | 15 | 539.5 (14) | 97% | 0.0216 | +0.57 [−0.56, +1.71] |
| across countries (per field) | General & GI surgery | 15 | 465.0 (14) | 97% | 0.0312 | +1.15 [−0.48, +2.81] |
| across countries (per field) | Urology | 15 | 399.9 (14) | 96% | 0.0280 | +0.26 [−1.20, +1.75] |

Two-way decomposition of the 15 × 24 slope matrix (weights $1/SE^2$, 358 cells): weighted $R^2$ country only 0.717, specialty only 0.027, additive 0.731.

**(C) Japan versus each major country: difference in annual slope (ratio of annual rate ratios).**

| Specialty | US | GB | DE | FR | NL | IT | CA | CN | AU | KR | ES | SE | CH | DK |
|---|---|---|---|---|---|---|---|---|---|---|---|---|---|---|
| Allergy, immunology & rheumatology | 0.946 * | 0.974 * | 0.962 * | 0.960 * | 0.973 * | 0.988 | 0.959 * | 0.823 * | 0.944 * | 0.924 * | 0.977 * | 0.979 * | 0.943 * | 0.952 * |
| Anesthesiology | 0.934 * | 0.957 * | 0.951 * | 0.938 * | 0.911 * | 0.907 * | 0.915 * | 0.802 * | 0.898 * | 0.871 * | 0.912 * | 0.933 * | 0.931 * | 0.910 * |
| Cardiology | 0.931 * | 0.913 * | 0.943 * | 0.934 * | 0.935 * | 0.959 * | 0.920 * | 0.778 * | 0.906 * | 0.848 * | 0.902 * | 0.911 * | 0.908 * | 0.863 * |
| Dermatology | 0.949 * | 0.985 * | 0.976 * | 0.951 * | 0.945 * | 0.982 | 0.945 * | 0.829 * | 0.946 * | 0.919 * | 0.925 * | 0.977 * | 0.956 * | 0.936 * |
| Diabetes & endocrinology | 0.956 * | 0.962 * | 0.966 * | 0.963 * | 0.942 * | 0.983 * | 0.956 * | 0.811 * | 0.944 * | 0.897 * | 0.955 * | 0.962 * | 0.951 * | 0.934 * |
| Diagnostic radiology | 1.000 | 0.971 * | 0.980 * | 0.958 * | 0.951 * | 0.965 * | 0.971 * | 0.791 * | 0.973 * | 0.922 * | 0.978 * | 0.983 | 0.974 * | 0.948 * |
| Emergency medicine | 1.106 * | 1.117 * | 1.057 | 1.036 | 1.001 | 1.028 | 1.058 * | 1.021 | 1.055 * | 1.011 | 1.046 | n.e. | 1.052 | 0.994 |
| Gastroenterology & hepatology | 0.952 * | 0.988 * | 0.978 * | 0.977 * | 0.942 * | 0.983 * | 0.972 * | 0.802 * | 0.970 * | 0.898 * | 0.971 * | 0.990 | 0.987 * | 0.961 * |
| Hematology | 0.960 * | 0.973 * | 0.957 * | 0.966 * | 0.977 * | 0.974 * | 0.966 * | 0.813 * | 0.944 * | 0.931 * | 0.941 * | 0.972 * | 0.959 * | 0.927 * |
| Infectious diseases | 0.983 * | 0.970 * | 0.992 | 0.982 * | 0.981 * | 1.010 | 0.981 * | 0.853 * | 0.949 * | 0.914 * | 0.975 * | 1.001 | 0.955 * | 0.946 * |
| Nephrology | 0.970 * | 0.981 * | 0.985 * | 0.960 * | 0.971 * | 1.002 | 0.968 * | 0.850 * | 0.963 * | 0.939 * | 0.987 | 0.998 | 0.966 * | 0.974 * |
| Neurology | 0.955 * | 0.956 * | 0.961 * | 0.949 * | 0.941 * | 0.968 * | 0.949 * | 0.812 * | 0.941 * | 0.899 * | 0.935 * | 0.927 * | 0.928 * | 0.922 * |
| Neurosurgery | 0.962 * | 0.978 * | 0.993 | 0.966 * | 0.981 * | 0.979 * | 0.974 * | 0.862 * | 0.962 * | 0.922 * | 0.967 * | 0.978 * | 0.932 * | 0.934 * |
| Nuclear medicine | 0.935 * | 0.942 * | 0.907 * | 0.927 * | 0.922 * | 0.927 * | 0.928 * | 0.766 * | 0.914 * | 0.919 * | 0.944 * | 0.932 * | 0.897 * | 0.899 * |
| Obstetrics & gynecology | 0.932 * | 0.951 * | 0.976 | 0.907 * | 0.924 * | 0.969 * | 0.929 * | 0.802 * | 0.919 * | 0.934 * | 0.899 * | 0.939 * | 0.966 * | 0.912 * |
| Medical oncology | 1.005 | 1.020 * | 1.016 * | 1.006 | 1.030 * | 1.044 * | 1.020 * | 0.864 * | 0.984 | 0.942 * | 0.992 | 1.014 | 1.039 * | 0.994 |
| Ophthalmology | 0.999 | 0.980 | 1.009 | 0.973 * | 0.986 | 0.969 * | 0.996 | 0.872 * | 0.974 * | 0.882 * | 0.978 | 0.993 | 0.974 | 0.958 * |
| Orthopaedics | 0.986 * | 1.004 | 0.986 * | 0.972 * | 0.971 * | 0.983 * | 0.991 * | 0.854 * | 0.972 * | 0.930 * | 0.977 * | 1.018 * | 0.986 * | 0.958 * |
| Pediatrics | 0.944 * | 0.962 * | 1.001 | 0.949 * | 0.963 * | 0.975 | 0.949 * | 0.874 * | 0.923 * | n.e. | 0.918 * | 0.970 * | 0.968 | 0.972 |
| Psychiatry | 0.965 * | 0.948 * | 0.949 * | 0.939 * | 0.933 * | 0.995 | 0.946 * | 0.809 * | 0.932 * | 0.882 * | 0.957 * | 0.921 * | 0.925 * | 0.904 * |
| Radiation oncology | 0.983 * | 0.980 * | 0.978 * | 0.976 * | 0.958 * | 0.965 * | 0.972 * | 0.850 * | 0.954 * | 0.934 * | 0.975 * | 1.019 * | 0.963 * | 0.930 * |
| Respiratory medicine | 0.929 * | 0.927 * | 0.946 * | 0.939 * | 0.940 * | 0.966 * | 0.937 * | 0.806 * | 0.923 * | 0.880 * | 0.943 * | 0.958 * | 0.932 * | 0.906 * |
| General & GI surgery | 0.959 * | 1.021 * | 0.996 | 0.974 * | 0.959 * | 0.964 * | 0.926 * | 0.869 * | 0.989 | 0.911 * | 0.988 | 0.968 * | 0.974 * | 0.974 * |
| Urology | 0.933 * | 0.938 * | 0.963 * | 0.963 * | 0.941 * | 0.943 * | 0.906 * | 0.837 * | 0.928 * | 0.924 * | 0.968 * | 0.966 * | 0.950 * | 0.933 * |

Ratio < 1: Japan's share trend was lower than that of the comparator. * 95% CI excludes 1 (unadjusted). Intervals use the independence approximation described in Supplementary Text S3 and do not account for covariance between country slopes or serial correlation of annual residuals.

**(D) Post hoc (PH1): Japan, slope before and after a break fixed at 2004.**

| Specialty | APC before 2004, %/y [95% CI] | APC after 2004, %/y [95% CI] | Ratio of rate ratios [95% CI] | p |
|---|---|---|---|---|
| All 24 specialties (pooled) | −3.47 [−4.75, −2.18] | −3.88 [−4.43, −3.33] | 0.996 [0.979, 1.013] | 0.626 |
| Allergy, immunology & rheumatology | −10.34 [−12.67, −7.94] | −2.32 [−3.40, −1.23] | 1.089 [1.053, 1.127] | <0.001 |
| Anesthesiology | −1.96 [−4.81, +0.98] | −8.82 [−10.46, −7.14] | 0.930 [0.892, 0.970] | <0.001 |
| Cardiology | −2.16 [−4.47, +0.21] | −9.21 [−10.63, −7.76] | 0.928 [0.897, 0.960] | <0.001 |
| Dermatology | −0.15 [−2.95, +2.72] | −5.87 [−7.08, −4.64] | 0.943 [0.909, 0.978] | 0.002 |
| Diabetes & endocrinology | −7.42 [−10.74, −3.97] | −4.12 [−5.73, −2.48] | 1.036 [0.987, 1.087] | 0.153 |
| Diagnostic radiology | +3.56 [+1.19, +5.98] | −4.73 [−5.52, −3.94] | 0.920 [0.894, 0.946] | <0.001 |
| Emergency medicine | +26.67 [−10.04, +78.36] | +8.04 [+3.18, +13.13] | 0.853 [0.595, 1.223] | 0.387 |
| Gastroenterology & hepatology | −2.51 [−4.22, −0.77] | −4.61 [−5.41, −3.81] | 0.978 [0.956, 1.002] | 0.068 |
| Hematology | −7.66 [−9.95, −5.31] | −3.06 [−4.34, −1.76] | 1.050 [1.014, 1.087] | 0.005 |
| Infectious diseases | +0.65 [−3.75, +5.25] | −2.98 [−4.35, −1.60] | 0.964 [0.914, 1.017] | 0.179 |
| Nephrology | +1.66 [−1.36, +4.77] | −4.09 [−5.33, −2.82] | 0.943 [0.908, 0.980] | 0.003 |
| Neurology | −5.15 [−8.34, −1.85] | −4.84 [−6.20, −3.46] | 1.003 [0.960, 1.048] | 0.882 |
| Neurosurgery | −5.21 [−7.62, −2.74] | −2.78 [−3.61, −1.96] | 1.026 [0.994, 1.058] | 0.114 |
| Nuclear medicine | −3.35 [−5.75, −0.89] | −9.09 [−10.27, −7.90] | 0.941 [0.909, 0.973] | <0.001 |
| Obstetrics & gynecology | −10.51 [−14.93, −5.86] | −5.08 [−7.76, −2.33] | 1.061 [0.988, 1.138] | 0.103 |
| Medical oncology | +3.96 [−1.16, +9.34] | +0.39 [−1.16, +1.97] | 0.966 [0.910, 1.025] | 0.251 |
| Ophthalmology | +14.89 [+7.78, +22.47] | −5.26 [−7.03, −3.45] | 0.825 [0.766, 0.888] | <0.001 |
| Orthopaedics | −0.70 [−3.70, +2.39] | −1.91 [−2.82, −0.99] | 0.988 [0.953, 1.024] | 0.510 |
| Pediatrics | −6.78 [−14.87, +2.07] | −4.43 [−8.25, −0.46] | 1.025 [0.911, 1.153] | 0.679 |
| Psychiatry | −0.81 [−6.27, +4.98] | −6.40 [−9.38, −3.34] | 0.944 [0.873, 1.020] | 0.144 |
| Radiation oncology | +2.52 [−1.11, +6.28] | −4.06 [−5.29, −2.82] | 0.936 [0.896, 0.978] | 0.003 |
| Respiratory medicine | −0.73 [−3.68, +2.30] | −8.77 [−10.48, −7.03] | 0.919 [0.880, 0.959] | <0.001 |
| General & GI surgery | −0.66 [−4.00, +2.79] | −2.81 [−4.00, −1.61] | 0.978 [0.938, 1.021] | 0.312 |
| Urology | −3.50 [−5.94, −0.98] | −6.92 [−8.44, −5.37] | 0.965 [0.930, 1.001] | 0.055 |

Post hoc analysis motivated by the 2004 incorporation of Japanese national universities; not part of the pre-specified analyses.

#### Table S7. Overtaking years

**(A) Year from which China's 3-year moving article count exceeded each major country's in every later window [bootstrap 95% interval].**

| Specialty | US | GB | DE | JP | FR | NL | IT | CA | AU | KR | ES | SE | CH | DK |
|---|---|---|---|---|---|---|---|---|---|---|---|---|---|---|
| All 24 specialties (pooled) | — | 2023 [2022–2023] | 2020 [2020–2020] | 2017 [2016–2018] | 2019 [2019–2019] | 2019 [2019–2019] | 2016 [2016–2017] | 2018 [2018–2019] | 2014 [2013–2014] | 2014 [2013–2015] | 2011 [2011–2012] | 2011 [2010–2011] | 2010 [2010–2011] | 2009 [2009–2010] |
| Allergy, immunology & rheumatology | — | 2024 [2023–2025] | 2024 [2021–2025] | 2020 [2018–2021] | 2020 [2020–2023] | 2021 [2021–2022] | 2019 [2018–2020] | 2021 [2020–2024] | 2019 [2018–2020] | 2010 [2009–2019] | 2018 [2017–2019] | 2020 [2019–2020] | 2015 [2014–2020] | 2013 [2012–2019] |
| Anesthesiology | — | 2024 [2023–2025] | 2021 [2016–2023] | 2013 [2012–2015] | 2021 [2020–2023] | 2014 [2013–2023] | 2010 [2008–2011] | 2014 [2013–2023] | 2012 [2010–2022] | 2014 [2012–2020] | 2008 [2006–2012] | 2010 [2008–2013] | 2013 [2010–2014] | 2010 [2008–2014] |
| Cardiology | — | 2025 [2025–>2025] | 2024 [2022–2024] | 2016 [2015–2018] | 2020 [2018–2021] | 2021 [2020–2024] | 2017 [2016–2021] | 2022 [2021–2024] | 2016 [2011–2017] | 2014 [2011–2015] | 2017 [2012–2020] | 2017 [2017–2020] | 2017 [2015–2018] | 2021 [2017–2024] |
| Dermatology | — | 2022 [2021–2023] | 2022 [2021–2023] | 2018 [2017–2020] | 2018 [2018–2022] | 2018 [2017–2020] | 2017 [2016–2018] | 2013 [2008–2017] | 2016 [2015–2017] | 2017 [2015–2019] | 2015 [2013–2017] | 2012 [2010–2015] | 2010 [2004–2016] | 2015 [2012–2018] |
| Diabetes & endocrinology | — | 2022 [2021–2022] | 2020 [2018–2020] | 2015 [2013–2015] | 2018 [2015–2019] | 2020 [2020–2021] | 2019 [2018–2020] | 2016 [2015–2018] | 2019 [2015–2020] | 2009 [2008–2011] | 2013 [2012–2014] | 2015 [2014–2020] | 2009 [2008–2011] | 2020 [2019–2021] |
| Diagnostic radiology | 2023 [2022–2023] | 2014 [2013–2015] | 2018 [2016–2019] | 2015 [2014–2016] | 2015 [2014–2016] | 2015 [2014–2016] | 2014 [2014–2015] | 2011 [2009–2014] | 2006 [2004–2008] | 2020 [2019–2020] | 2009 [2008–2010] | 2007 [2006–2008] | 2012 [2011–2014] | 2005 [2003–2005] |
| Emergency medicine | — | — | 2025 [2020–>2025]* | — | — | — | — | — | — | — | — | 2025 [2021–>2025]* | — | — |
| Gastroenterology & hepatology | — | 2013 [2011–2016] | 2016 [2014–2018] | 2015 [2014–2017] | 2014 [2013–2015] | 2012 [2011–2013] | 2013 [2011–2013] | 2009 [2009–2011] | 2009 [2009–2010] | 2010 [2008–2013] | 2011 [2009–2012] | 2008 [2007–2009] | 2008 [2007–2009] | 2006 [2006–2008] |
| Hematology | — | 2024 [2023–2025] | 2023 [2022–2024] | 2020 [2018–2021] | 2022 [2020–2024] | 2019 [2017–2021] | 2020 [2020–2024] | 2019 [2017–2021] | 2018 [2016–2020] | 2006 [2004–2010] | 2015 [2014–2018] | 2014 [2012–2017] | 2013 [2011–2015] | 2008 [2005–2014] |
| Infectious diseases | — | 2025 [2025–>2025] | 2014 [2012–2018] | 2010 [2009–2013] | 2025 [2025–>2025] | 2018 [2015–2025] | 2014 [2011–2015] | 2018 [2013–2025] | 2014 [2011–2018] | 2008 [2003–2010] | 2018 [2016–2025] | 2010 [2009–2012] | 2013 [2010–2015] | 2010 [2009–2010] |
| Nephrology | — | 2023 [2018–2024] | 2024 [2023–2025] | 2023 [2017–2024] | 2024 [2023–2025] | 2017 [2015–2024] | 2017 [2015–2018] | 2015 [2012–2018] | 2009 [2008–2022] | 2008 [2006–2013] | 2011 [2009–2013] | 2007 [2006–2008] | 2008 [2006–2008] | 2007 [2006–2008] |
| Neurology | — | — | 2025 [2024–>2025] | 2019 [2017–2020] | 2024 [2023–2025] | 2024 [2022–2025] | 2022 [2020–2024] | 2024 [2023–>2025] | 2020 [2020–2022] | 2019 [2017–2020] | 2019 [2016–2020] | 2020 [2019–2021] | 2019 [2016–2020] | 2019 [2011–2020] |
| Neurosurgery | — | 2010 [2009–2011] | 2023 [2022–2023] | 2024 [2023–2024] | 2011 [2010–2022] | 2009 [2009–2010] | 2011 [2010–2012] | 2011 [2010–2022] | 2005 [2000–2008] | 2013 [2011–2020] | 2006 [2004–2008] | 2008 [2008–2009] | 2007 [2006–2008] | 2005 [1999–2006] |
| Nuclear medicine | 2025 [2024–2025] | 2020 [2017–2021] | 2023 [2022–2024] | 2019 [2017–2020] | 2020 [2020–2021] | 2021 [2020–2022] | 2020 [2020–2021] | 2012 [2010–2019] | 2010 [2008–2016] | 2019 [2016–2020] | 2010 [2007–2016] | 2016 [2012–2019] | 2018 [2016–2020] | 2010 [2007–2019] |
| Obstetrics & gynecology | — | — | 2010 [2009–2015] | 2010 [2009–2015] | 2025 [2021–2025] | 2021 [2019–2025] | 2014 [2012–2021] | 2024 [2020–>2025] | 2022 [2021–2023] | 2010 [2008–2015] | 2014 [2009–2021] | 2016 [2015–2025] | 2010 [2009–2014] | 2017 [2011–2017] |
| Medical oncology | — | 2024 [2023–>2025] | — | 2019 [2018–2023] | — | 2024 [2019–2025] | — | 2020 [2019–>2025] | 2019 [2015–2025] | 2015 [2012–2019] | 2019 [2013–>2025] | 2011 [2010–2019] | 2012 [2011–2019] | 2011 [2010–2018] |
| Ophthalmology | — | — | 2008 [2008–2017] | 2017 [2013–2019] | 2007 [2006–2008] | 2008 [2007–2009] | 2009 [2008–2012] | 2008 [2006–2008] | 2016 [2009–2017] | 2019 [2017–2021] | 2008 [2008–2010] | 2006 [2003–2008] | 2006 [2003–2007] | 2006 [1998–2007] |
| Orthopaedics | — | 2024 [2023–2025] | 2018 [2016–2020] | 2021 [2020–2023] | 2010 [2010–2012] | 2013 [2012–2019] | 2012 [2010–2013] | 2019 [2017–2020] | 2014 [2012–2020] | 2020 [2018–2021] | 2007 [2004–2008] | 2011 [2010–2012] | 2012 [2011–2013] | 2008 [2006–2009] |
| Pediatrics | — | — | 2025 [2015–>2025]* | 2024 [2014–>2025]* | — | — | — | — | — | 2024 [2006–2025]* | — | — | 2024 [2014–>2025]* | 2024 [2015–2025]* |
| Psychiatry | — | — | 2020 [2019–2025] | 2011 [2010–2019] | 2019 [2015–2019] | 2020 [2019–2024] | 2015 [2011–2019] | 2024 [2020–2025] | 2019 [2018–2023] | 2008 [2004–2015]* | 2017 [2015–2019] | 2019 [2018–2023] | 2016 [2011–2019] | 2019 [2014–2020] |
| Radiation oncology | — | 2019 [2019–2021] | 2020 [2019–2021] | 2019 [2016–2019] | 2019 [2014–2020] | 2023 [2022–2023] | 2015 [2011–2018] | 2020 [2020–2021] | 2007 [2006–2019] | 2014 [2010–2018] | 2007 [2005–2009] | 2006 [2005–2009] | 2008 [2006–2009] | 2009 [2006–2019] |
| Respiratory medicine | — | — | 2020 [2020–2025] | 2016 [2015–2019] | 2025 [2024–>2025] | 2020 [2020–2025] | 2019 [2016–2020] | — | 2024 [2020–2025] | 2013 [2011–2017] | 2020 [2019–2021] | 2012 [2010–2019] | 2019 [2015–2020] | 2014 [2011–2019] |
| General & GI surgery | — | — | 2021 [2018–2024] | 2024 [2022–>2025] | 2023 [2022–2024] | — | 2021 [2016–>2025] | 2022 [2020–>2025] | 2016 [2014–2022] | 2020 [2017–2023] | 2011 [2010–2017] | 2024 [2022–>2025] | 2016 [2012–2021] | 2016 [2008–2021] |
| Urology | — | — | — | 2022 [2018–2023] | — | 2024 [2022–>2025] | 2025 [2023–>2025] | — | 2007 [2003–>2025] | 2012 [2011–2022] | 2009 [2008–2025] | 2011 [2010–>2025] | 2010 [2009–2021] | 2010 [2007–>2025] |

— not overtaken by 2025. * both 3-year sums < 10 at the overtaking window. Bootstrap: article-level Poisson bootstrap, B = 2,000; >2025 means that some replicates had not overtaken by 2025. Overtaking years of 2023 or later are provisional, because the sustained lead could be observed for at most two further windows.

**(B) Major countries that overtook Japan (Japan ahead in 1996–1998).**

| Specialty | Major countries that overtook Japan (3-year moving sum, year) |
| --- | --- |
| All 24 specialties (pooled) | DE 2002; NL 2010; FR 2011; CA 2015; CN 2017; IT 2025 |
| Allergy, immunology & rheumatology | DE 2003; NL 2004; FR 2006; CA 2007; CN 2020; AU 2024 |
| Anesthesiology | DE 2001; FR 2006; NL 2012; CA 2013; CN 2013; AU 2015; KR 2017; CH 2021 |
| Cardiology | DE 1999; GB 2006; NL 2006; IT 2006; CA 2009; FR 2010; SE 2015; DK 2015; CN 2016; ES 2016; AU 2019; KR 2020; CH 2020 |
| Dermatology | DE 1999; CN 2018; FR 2020 |
| Diabetes & endocrinology | DE 2005; NL 2006; FR 2007; AU 2008; DK 2008; CA 2010; CN 2015; SE 2015 |
| Diagnostic radiology | KR 2008; CN 2015; FR 2018; NL 2024; IT 2024; GB 2025 |
| Emergency medicine | none |
| Gastroenterology & hepatology | CN 2015; DE 2023 |
| Hematology | DE 2004; IT 2005; FR 2006; CN 2020 |
| Infectious diseases | AU 2008; CN 2010; CH 2010; DK 2021; KR 2024 |
| Nephrology | FR 2016; NL 2023; CN 2023; GB 2025 |
| Neurology | IT 2000; FR 2001; NL 2003; AU 2008; SE 2017; CN 2019; KR 2020; ES 2020; CH 2021; DK 2021 |
| Neurosurgery | CN 2024 |
| Nuclear medicine | DE 2005; NL 2010; IT 2012; FR 2015; CN 2019; CH 2019; AU 2024; GB 2025; CA 2025 |
| Obstetrics & gynecology | NL 2002; SE 2002; AU 2003; FR 2004; DK 2008; ES 2009; CN 2010 |
| Medical oncology | CN 2019; ES 2023 |
| Ophthalmology | KR 2014; CN 2017; AU 2020; IT 2024; FR 2025 |
| Orthopaedics | CN 2021 |
| Pediatrics | ES 2011; CN 2024; CH 2025 |
| Psychiatry | NL 2001; AU 2001; FR 2010; CN 2011; SE 2011; CH 2011; DK 2013; KR 2021; ES 2025 |
| Radiation oncology | CN 2019; KR 2024; DK 2024 |
| Respiratory medicine | DE 2006; NL 2008; ES 2010; IT 2011; AU 2011; CN 2016; KR 2023; DK 2024 |
| General & GI surgery | NL 2008; CN 2024; CA 2025; SE 2025 |
| Urology | DE 2001; CA 2008; GB 2015; IT 2016; NL 2018; FR 2021; CN 2022; ES 2023; AU 2024; SE 2024; DK 2024 |

#### Table S8. Denominator decomposition of the change in SFJ share, 1996–2000 → 2021–2025

**(A) Classification of the 24 specialties by country.**

| Country | Dilution only | Mainly dilution | Mainly own decrease | Share increased | Not classified | 24 pooled: Δlog S = Δlog J − Δlog W | 24 pooled: class | Specialties where dilution dominated |
|---|---|---|---|---|---|---|---|---|
| United States | 2 | 2 | 10 | 10 | 0 | −0.040 = −0.232 − (−0.193) | mainly own decrease | Infectious diseases; Neurology; Nuclear medicine; Orthopaedics |
| United Kingdom | 4 | 1 | 14 | 5 | 0 | −0.351 = −0.544 − (−0.193) | mainly own decrease | Diagnostic radiology; Neurology; Neurosurgery; Ophthalmology; Orthopaedics |
| Germany | 4 | 1 | 12 | 7 | 0 | −0.195 = −0.387 − (−0.193) | mainly own decrease | Infectious diseases; Neurology; Neurosurgery; Radiation oncology; General & GI surgery |
| Japan | 3 | 0 | 19 | 2 | 0 | −0.885 = −1.078 − (−0.193) | mainly own decrease | Infectious diseases; Neurosurgery; Orthopaedics |
| France | 3 | 1 | 9 | 11 | 0 | −0.145 = −0.338 − (−0.193) | mainly own decrease | Allergy, immunology & rheumatology; Infectious diseases; Nuclear medicine; General & GI surgery |
| Netherlands | 3 | 0 | 6 | 15 | 0 | 0.041 = −0.151 − (−0.193) | share increased | Infectious diseases; Neurosurgery; Ophthalmology |
| Italy | 1 | 2 | 14 | 7 | 0 | −0.478 = −0.671 − (−0.193) | mainly own decrease | Infectious diseases; Neurosurgery; Nuclear medicine |
| Canada | 5 | 1 | 9 | 9 | 0 | −0.065 = −0.258 − (−0.193) | mainly own decrease | Allergy, immunology & rheumatology; Infectious diseases; Neurosurgery; Nuclear medicine; Orthopaedics; Radiation oncology |
| China | 0 | 0 | 0 | 21 | 3 | 4.328 = 4.135 − (−0.193) | share increased | none |
| Australia | 1 | 1 | 1 | 21 | 0 | 0.272 = 0.079 − (−0.193) | share increased | Diagnostic radiology; General & GI surgery |
| South Korea | 0 | 0 | 2 | 21 | 1 | 1.529 = 1.336 − (−0.193) | share increased | none |
| Spain | 2 | 0 | 7 | 14 | 1 | −0.014 = −0.207 − (−0.193) | mainly own decrease | Neurosurgery; General & GI surgery |
| Sweden | 2 | 2 | 14 | 5 | 1 | −0.309 = −0.502 − (−0.193) | mainly own decrease | Infectious diseases; Neurosurgery; Ophthalmology; Orthopaedics |
| Switzerland | 2 | 0 | 7 | 15 | 0 | 0.251 = 0.058 − (−0.193) | share increased | Ophthalmology; Orthopaedics |
| Denmark | 0 | 1 | 2 | 20 | 1 | 0.493 = 0.300 − (−0.193) | share increased | General & GI surgery |

$\varphi = \Delta\log W / (-\Delta\log S)$: the basket-output component relative to the decline in log share ($\varphi$ can be negative or exceed 1). Dilution only: $\varphi \geq 1$ (own output did not fall); mainly dilution: $0.5 < \varphi < 1$; mainly own decrease: $\varphi \leq 0.5$ ($\varphi < 0$: the basket total itself fell). Not classified: no article in one of the periods. This panel counts all 360 pairs including sparse ones (fewer than 10 articles in one of the two periods). Among the 313 non-sparse pairs (Table S5), the share fell in 162 (118 mainly own decrease, 12 mainly dilution, 32 dilution only) and rose in 151 (share increased). In 58 of the 151 pairs in which the share rose, the country's own article count fell (Fig. 6D). Restricted to the same non-sparse pairs, the numbers of specialties in the mainly own decrease class are 17 for Japan, 14 for Sweden, 14 for the United Kingdom, 13 for Italy, 12 for Germany, 10 for the United States, 9 for Canada, 9 for France, 6 for Spain, 6 for the Netherlands, 5 for Switzerland, 1 for Australia, 1 for Denmark, 1 for South Korea, and 0 for China. The decomposition is an arithmetic identity, and the basket total W includes the country's own articles. $\varphi$ can be negative or exceed 1 and is unstable when $\Delta\log S$ is close to 0; the boundary 0.5 is an operational cutoff, not a causal attribution.

**(B) Japan.**

| Specialty | J 1996–2000 → 2021–2025 | Δlog S [95% CI] | Δlog J | Δlog W | φ [bootstrap 95% CI] | Class (bootstrap agreement) | Δlog S, excluding China's articles from W | China's contribution to Δlog W |
|---|---|---|---|---|---|---|---|---|
| All 24 specialties (pooled) | 6991 → 2379 | −0.89 [−0.93, −0.84] | −1.08 | −0.19 | −0.22 [−0.23, −0.20] | mainly own decrease (1.00) | −0.78 | 0.101 |
| Allergy, immunology & rheumatology | 348 → 135 | −1.04 [−1.23, −0.85] | −0.95 | 0.09 | 0.09 [0.05, 0.14] | mainly own decrease (1.00) | −0.97 | 0.072 |
| Anesthesiology | 279 → 19 | −1.80 [−2.26, −1.34] | −2.69 | −0.88 | −0.49 [−0.64, −0.37] | mainly own decrease (1.00) | −1.68 | 0.127 |
| Cardiology | 551 → 41 | −1.70 [−2.01, −1.38] | −2.60 | −0.90 | −0.53 [−0.65, −0.44] | mainly own decrease (1.00) | −1.61 | 0.082 |
| Dermatology | 315 → 88 | −0.92 [−1.15, −0.69] | −1.28 | −0.35 | −0.38 [−0.52, −0.29] | mainly own decrease (1.00) | −0.80 | 0.123 |
| Diabetes & endocrinology | 452 → 150 | −0.99 [−1.17, −0.81] | −1.10 | −0.11 | −0.11 [−0.16, −0.07] | mainly own decrease (1.00) | −0.87 | 0.120 |
| Diagnostic radiology | 318 → 167 | −0.79 [−0.98, −0.61] | −0.64 | 0.15 | 0.19 [0.13, 0.27] | mainly own decrease (1.00) | −0.47 | 0.326 |
| Emergency medicine | 1 → 15 | 2.75 [0.73, 4.77] | 2.71 | −0.04 | — | share increased (0.62) | 2.76 | 0.007 |
| Gastroenterology & hepatology | 923 → 220 | −0.95 [−1.09, −0.81] | −1.43 | −0.48 | −0.51 [−0.61, −0.43] | mainly own decrease (1.00) | −0.77 | 0.177 |
| Hematology | 662 → 131 | −0.91 [−1.09, −0.72] | −1.62 | −0.71 | −0.78 [−0.98, −0.64] | mainly own decrease (1.00) | −0.81 | 0.101 |

| Specialty | J 1996–2000 → 2021–2025 | Δlog S [95% CI] | Δlog J | Δlog W | φ [bootstrap 95% CI] | Class (bootstrap agreement) | Δlog S, excluding China's articles from W | China's contribution to Δlog W |
|---|---|---|---|---|---|---|---|---|
| Infectious diseases | 84 → 87 | −0.45 [−0.75, −0.15] | 0.04 | 0.49 | 1.08 [0.64, 3.04] | dilution only (0.60) | −0.41 | 0.042 |
| Nephrology | 400 → 117 | −0.55 [−0.75, −0.35] | −1.23 | −0.68 | −1.23 [−1.85, −0.87] | mainly own decrease (1.00) | −0.46 | 0.092 |
| Neurology | 224 → 74 | −1.22 [−1.48, −0.96] | −1.11 | 0.11 | 0.09 [0.05, 0.13] | mainly own decrease (1.00) | −1.16 | 0.056 |
| Neurosurgery | 427 → 459 | −0.78 [−0.91, −0.66] | 0.07 | 0.86 | 1.09 [0.94, 1.31] | dilution only (0.85) | −0.71 | 0.073 |
| Nuclear medicine | 343 → 53 | −2.06 [−2.34, −1.77] | −1.87 | 0.19 | 0.09 [0.06, 0.12] | mainly own decrease (1.00) | −1.82 | 0.234 |
| Obstetrics & gynecology | 132 → 21 | −1.31 [−1.77, −0.85] | −1.84 | −0.53 | −0.40 [−0.59, −0.28] | mainly own decrease (1.00) | −1.26 | 0.046 |
| Medical oncology | 64 → 47 | 0.07 [−0.30, 0.44] | −0.31 | −0.38 | — | share increased (0.64) | 0.12 | 0.047 |
| Ophthalmology | 60 → 45 | −0.48 [−0.86, −0.10] | −0.29 | 0.19 | 0.40 [0.19, 1.67] | mainly own decrease (0.69) | −0.37 | 0.110 |
| Orthopaedics | 190 → 243 | −0.36 [−0.54, −0.18] | 0.25 | 0.61 | 1.68 [1.10, 3.49] | dilution only (0.99) | −0.28 | 0.078 |
| Pediatrics | 30 → 9 | −1.11 [−1.85, −0.37] | −1.20 | −0.09 | −0.08 [−0.24, −0.03] | mainly own decrease (1.00) | −1.11 | 0.003 |
| Psychiatry | 66 → 8 | −1.18 [−1.91, −0.45] | −2.11 | −0.93 | −0.79 [−1.64, −0.42] | mainly own decrease (1.00) | −1.10 | 0.076 |
| Radiation oncology | 161 → 82 | −0.77 [−1.03, −0.51] | −0.67 | 0.09 | 0.12 [0.05, 0.22] | mainly own decrease (1.00) | −0.63 | 0.139 |
| Respiratory medicine | 490 → 57 | −1.27 [−1.54, −1.00] | −2.15 | −0.88 | −0.69 [−0.88, −0.56] | mainly own decrease (1.00) | −1.22 | 0.050 |
| General & GI surgery | 160 → 99 | −0.67 [−0.91, −0.43] | −0.48 | 0.19 | 0.28 [0.17, 0.46] | mainly own decrease (0.99) | −0.63 | 0.045 |
| Urology | 311 → 12 | −1.97 [−2.54, −1.40] | −3.25 | −1.28 | −0.65 [−0.87, −0.47] | mainly own decrease (1.00) | −1.94 | 0.031 |

Δlog S, excluding China's articles from W: computed with the basket total minus China's count. China's contribution to Δlog W = Δlog W − Δlog W(China excluded).

**(C) Relative change in the share of the 15 major countries, 24 specialties pooled, with China's articles kept in or excluded from the basket total W.**

| Country | Relative change in share, % [95% CI] | Relative change in share with China's articles excluded from W, % [95% CI] |
|---|---|---|
| United States | −4 [−5, −3] | +6 [+5, +8] |
| United Kingdom | −30 [−32, −27] | −22 [−25, −20] |
| Germany | −18 [−21, −14] | −9 [−12, −5] |
| Japan | −59 [−61, −57] | −54 [−56, −52] |
| France | −14 [−17, −10] | −4 [−9, −0.04] |
| Netherlands | +4 [−1, +9] | +15 [+10, +21] |
| Italy | −38 [−41, −35] | −31 [−35, −28] |
| Canada | −6 [−11, −2] | +4 [−1, +9] |
| China | +7480 [+6231, +8976] | — |
| Australia | +31 [+23, +40] | +45 [+36, +55] |
| South Korea | +361 [+320, +406] | +410 [+365, +459] |
| Spain | −1 [−8, +6] | +9 [+2, +17] |
| Sweden | −27 [−31, −21] | −19 [−24, −13] |
| Switzerland | +29 [+19, +39] | +42 [+32, +53] |
| Denmark | +64 [+51, +77] | +81 [+67, +96] |

Relative change = exp(Δlog S) − 1. The first column equals the pooled row of Table S5. In the second column, W is the basket total minus China's count in both periods, an arithmetic re-expression and not a counterfactual. The value is not defined for China (—).

### Table S9. Concentration, temporal stability and activity-profile clusters

**(A) Country concentration (HHI), 5-year pooled shares.**

| Specialty | HHI 1996–2000 | HHI 2021–2025 | ΔHHI [95% CI] | Classification | Effective no. of countries | US share, % | Contribution US / CN / JP / other |
|---|---|---|---|---|---|---|---|
| Allergy, immunology & rheumatology | 0.114 | 0.157 | +0.044 [+0.032, +0.055] | increase | 8.8 → 6.4 | 27.3 → 36.5 | +0.059 / +0.005 / −0.007 / −0.013 |
| Anesthesiology | 0.158 | 0.133 | −0.026 [−0.042, −0.007] | decrease | 6.3 → 7.5 | 32.7 → 30.5 | −0.014 / +0.014 / −0.010 / −0.016 |
| Cardiology | 0.213 | 0.179 | −0.035 [−0.049, −0.019] | decrease | 4.7 → 5.6 | 43.1 → 38.8 | −0.035 / +0.006 / −0.006 / +0.0004 |
| Dermatology | 0.153 | 0.160 | +0.007 [−0.008, +0.022] | no clear change | 6.5 → 6.3 | 31.3 → 35.3 | +0.026 / +0.014 / −0.009 / −0.025 |
| Diabetes & endocrinology | 0.124 | 0.105 | −0.019 [−0.026, −0.011] | decrease | 8.1 → 9.5 | 29.4 → 26.5 | −0.016 / +0.013 / −0.005 / −0.011 |
| Diagnostic radiology | 0.293 | 0.145 | −0.149 [−0.164, −0.134] | decrease | 3.4 → 6.9 | 52.3 → 20.1 | −0.234 / +0.078 / −0.004 / +0.011 |
| Emergency medicine | 0.466 | 0.230 | −0.237 [−0.274, −0.201] | decrease | 2.1 → 4.4 | 62.7 → 41.5 | −0.221 / +0.00005 / +0.0003 / −0.016 |
| Gastroenterology & hepatology | 0.113 | 0.134 | +0.021 [+0.013, +0.029] | increase | 8.9 → 7.5 | 24.8 → 29.7 | +0.026 / +0.027 / −0.015 / −0.017 |
| Hematology | 0.164 | 0.152 | −0.012 [−0.023, −0.001] | decrease | 6.1 → 6.6 | 35.2 → 34.5 | −0.005 / +0.009 / −0.007 / −0.010 |
| Infectious diseases | 0.292 | 0.231 | −0.061 [−0.080, −0.043] | decrease | 3.4 → 4.3 | 53.0 → 46.7 | −0.062 / +0.002 / −0.0002 / −0.001 |
| Nephrology | 0.125 | 0.121 | −0.004 [−0.015, +0.008] | no clear change | 8.0 → 8.2 | 29.2 → 29.2 | +0.0002 / +0.008 / −0.006 / −0.006 |
| Neurology | 0.223 | 0.171 | −0.052 [−0.067, −0.037] | decrease | 4.5 → 5.8 | 43.9 → 37.7 | −0.050 / +0.003 / −0.003 / −0.002 |
| Neurosurgery | 0.213 | 0.243 | +0.030 [+0.012, +0.047] | increase | 4.7 → 4.1 | 41.6 → 47.3 | +0.051 / +0.006 / −0.019 / −0.007 |
| Nuclear medicine | 0.125 | 0.125 | +0.0002 [−0.010, +0.010] | no clear change | 8.0 → 8.0 | 27.4 → 20.6 | −0.033 / +0.044 / −0.023 / +0.011 |
| Obstetrics & gynecology | 0.331 | 0.310 | −0.020 [−0.043, +0.004] | no clear change | 3.0 → 3.2 | 55.6 → 54.1 | −0.017 / +0.002 / −0.001 / −0.005 |
| Medical oncology | 0.212 | 0.265 | +0.054 [+0.029, +0.079] | increase | 4.7 → 3.8 | 42.5 → 49.6 | +0.065 / +0.002 / +0.0001 / −0.013 |
| Ophthalmology | 0.244 | 0.126 | −0.118 [−0.137, −0.099] | decrease | 4.1 → 7.9 | 42.9 → 23.6 | −0.128 / +0.011 / −0.001 / −0.0001 |
| Orthopaedics | 0.293 | 0.239 | −0.054 [−0.074, −0.034] | decrease | 3.4 → 4.2 | 51.6 → 46.7 | −0.048 / +0.006 / −0.003 / −0.009 |
| Pediatrics | 0.319 | 0.433 | +0.114 [+0.085, +0.144] | increase | 3.1 → 2.3 | 52.6 → 64.0 | +0.133 / +0.00002 / −0.0001 / −0.019 |
| Psychiatry | 0.327 | 0.201 | −0.125 [−0.150, −0.100] | decrease | 3.1 → 5.0 | 54.2 → 38.6 | −0.145 / +0.006 / −0.0004 / +0.015 |
| Radiation oncology | 0.221 | 0.142 | −0.078 [−0.095, −0.061] | decrease | 4.5 → 7.0 | 44.5 → 31.7 | −0.097 / +0.018 / −0.003 / +0.004 |
| Respiratory medicine | 0.125 | 0.149 | +0.024 [+0.013, +0.035] | increase | 8.0 → 6.7 | 28.9 → 33.4 | +0.028 / +0.002 / −0.004 / −0.002 |
| General & GI surgery | 0.173 | 0.226 | +0.053 [+0.035, +0.072] | increase | 5.8 → 4.4 | 27.2 → 44.9 | +0.127 / +0.002 / −0.004 / −0.072 |
| Urology | 0.243 | 0.379 | +0.136 [+0.104, +0.172] | increase | 4.1 → 2.6 | 47.5 → 60.5 | +0.141 / +0.001 / −0.005 / −0.001 |
| All 24 specialties (pooled) | 0.184 | 0.169 | −0.015 [−0.018, −0.012] | decrease | 5.4 → 5.9 | 39.2 → 37.7 | −0.012 / +0.009 / −0.005 / −0.008 |

ΔHHI CI: article-level Poisson bootstrap (B = 2,000). Contributions: change in each country's squared share.

**(B) Temporal agreement: Spearman correlation of country shares between consecutive 5-year periods [bootstrap 95% CI].**

| Specialty | ρ P1 | ρ P2 | ρ P3 | ρ P4 | ρ P5 | Countries (min–max) | ρ major 15 (min–max) |
|---|---|---|---|---|---|---|---|
| All 24 specialties (pooled) | 0.96 [0.93, 0.96] | 0.96 [0.93, 0.96] | 0.97 [0.94, 0.97] | 0.96 [0.93, 0.97] | 0.97 [0.94, 0.97] | 74–78 | 0.93–0.99 |
| Allergy, immunology & rheumatology | 0.96 [0.91, 0.97] | 0.94 [0.91, 0.96] | 0.98 [0.94, 0.98] | 0.97 [0.93, 0.98] | 0.92 [0.88, 0.94] | 30–33 | 0.90–0.99 |
| Anesthesiology | 0.90 [0.84, 0.94] | 0.84 [0.75, 0.89] | 0.92 [0.84, 0.94] | 0.98 [0.89, 0.97] | 0.96 [0.86, 0.96] | 21–27 | 0.84–0.99 |
| Cardiology | 0.96 [0.93, 0.97] | 0.93 [0.90, 0.95] | 0.97 [0.92, 0.97] | 0.93 [0.89, 0.95] | 0.94 [0.89, 0.96] | 25–30 | 0.76–0.99 |
| Dermatology | 0.95 [0.90, 0.96] | 0.94 [0.88, 0.95] | 0.96 [0.91, 0.96] | 0.95 [0.89, 0.96] | 0.96 [0.92, 0.98] | 26–30 | 0.84–0.97 |
| Diabetes & endocrinology | 0.96 [0.92, 0.97] | 0.95 [0.92, 0.96] | 0.97 [0.94, 0.97] | 0.96 [0.92, 0.97] | 0.98 [0.95, 0.98] | 34–36 | 0.85–0.99 |
| Diagnostic radiology | 0.94 [0.90, 0.96] | 0.92 [0.87, 0.93] | 0.95 [0.90, 0.96] | 0.97 [0.92, 0.98] | 0.98 [0.93, 0.98] | 27–30 | 0.92–0.98 |
| Emergency medicine | 0.90 [0.85, 0.99] | 0.64 [0.41, 0.75] | 0.77 [0.52, 0.85] | 0.69 [0.52, 0.83] | 0.75 [0.64, 0.90] | 7–21 | 0.55–0.90 |
| Gastroenterology & hepatology | 0.96 [0.93, 0.97] | 0.92 [0.90, 0.95] | 0.97 [0.94, 0.97] | 0.98 [0.95, 0.98] | 0.97 [0.94, 0.98] | 30–33 | 0.88–0.99 |
| Hematology | 0.96 [0.93, 0.97] | 0.97 [0.93, 0.98] | 0.96 [0.93, 0.97] | 0.92 [0.88, 0.95] | 0.90 [0.84, 0.93] | 27–30 | 0.90–0.98 |
| Infectious diseases | 0.92 [0.85, 0.93] | 0.93 [0.87, 0.94] | 0.96 [0.92, 0.97] | 0.90 [0.88, 0.93] | 0.97 [0.92, 0.97] | 38–44 | 0.89–0.96 |
| Nephrology | 0.96 [0.90, 0.97] | 0.93 [0.90, 0.95] | 0.97 [0.93, 0.98] | 0.94 [0.90, 0.96] | 0.97 [0.93, 0.97] | 23–38 | 0.89–0.98 |

| Specialty | ρ P1 | ρ P2 | ρ P3 | ρ P4 | ρ P5 | Countries (min–max) | ρ major 15 (min–max) |
| --- | --- | --- | --- | --- | --- | --- | --- |
| Neurology | 0.96 [0.91, 0.97] | 0.95 [0.91, 0.97] | 0.96 [0.93, 0.97] | 0.96 [0.92, 0.97] | 0.97 [0.93, 0.97] | 24–27 | 0.87–0.98 |
| Neurosurgery | 0.88 [0.78, 0.91] | 0.87 [0.81, 0.90] | 0.93 [0.89, 0.95] | 0.92 [0.86, 0.92] | 0.94 [0.91, 0.96] | 27–33 | 0.83–0.98 |
| Nuclear medicine | 0.80 [0.72, 0.88] | 0.92 [0.84, 0.95] | 0.93 [0.84, 0.95] | 0.96 [0.88, 0.96] | 0.87 [0.82, 0.91] | 21–23 | 0.78–0.96 |
| Obstetrics & gynecology | 0.93 [0.87, 0.95] | 0.88 [0.81, 0.91] | 0.93 [0.83, 0.94] | 0.89 [0.80, 0.93] | 0.92 [0.82, 0.94] | 24–33 | 0.87–0.96 |
| Medical oncology | 0.97 [0.90, 0.97] | 0.94 [0.88, 0.96] | 0.94 [0.88, 0.96] | 0.95 [0.90, 0.96] | 0.93 [0.90, 0.97] | 21–27 | 0.91–0.98 |
| Ophthalmology | 0.92 [0.75, 0.91] | 0.68 [0.57, 0.73] | 0.88 [0.83, 0.93] | 0.92 [0.82, 0.94] | 0.93 [0.84, 0.95] | 24–28 | 0.74–0.97 |
| Orthopaedics | 0.89 [0.80, 0.91] | 0.93 [0.86, 0.95] | 0.92 [0.87, 0.95] | 0.95 [0.89, 0.96] | 0.94 [0.89, 0.96] | 27–30 | 0.89–0.96 |
| Pediatrics | 0.89 [0.77, 0.93] | 0.90 [0.78, 0.92] | 0.87 [0.72, 0.90] | 0.89 [0.69, 0.90] | 0.73 [0.51, 0.84] | 19–27 | 0.91–0.96 |
| Psychiatry | 0.91 [0.83, 0.94] | 0.85 [0.78, 0.91] | 0.85 [0.70, 0.89] | 0.88 [0.71, 0.90] | 0.83 [0.76, 0.89] | 19–25 | 0.83–0.97 |
| Radiation oncology | 0.94 [0.84, 0.95] | 0.89 [0.83, 0.93] | 0.97 [0.94, 0.98] | 0.97 [0.92, 0.97] | 0.94 [0.89, 0.96] | 23–26 | 0.86–0.98 |
| Respiratory medicine | 0.95 [0.90, 0.96] | 0.93 [0.88, 0.94] | 0.90 [0.86, 0.93] | 0.96 [0.91, 0.96] | 0.94 [0.88, 0.95] | 28–32 | 0.86–0.95 |
| General & GI surgery | 0.91 [0.82, 0.94] | 0.89 [0.78, 0.91] | 0.94 [0.85, 0.95] | 0.95 [0.88, 0.96] | 0.93 [0.87, 0.95] | 22–26 | 0.88–0.96 |
| Urology | 0.93 [0.88, 0.95] | 0.91 [0.85, 0.93] | 0.91 [0.85, 0.93] | 0.89 [0.81, 0.92] | 0.87 [0.74, 0.92] | 18–31 | 0.84–0.97 |

P1 = 1996–2000 vs 2001–2005, …, P5 = 2016–2020 vs 2021–2025. Countries with ≥10 articles in either period. The intervals are percentile intervals from the article-level Poisson bootstrap, which adds sampling noise to both periods of a pair and so attenuates the correlation; an interval can therefore lie below the observed value.

**(C) Activity-profile clusters (Ward linkage on the relative specialization index, 24 specialties).**

| Country | Cluster 1996–2000 | Cluster 2021–2025 | Profile persistence r [95% CI] |
| --- | --- | --- | --- |
| United States | 1 | 1 | 0.45 [0.40, 0.49] |
| United Kingdom | 1 | 1 | 0.85 [0.81, 0.87] |
| Germany | 2 | 2 | 0.90 [0.85, 0.92] |
| Japan | 2 | 2 | 0.63 [0.52, 0.72] |
| France | 2 | 2 | 0.86 [0.77, 0.89] |
| Netherlands | 2 | 2 | 0.58 [0.45, 0.68] |
| Italy | 2 | 2 | 0.63 [0.51, 0.72] |
| Canada | 1 | 1 | 0.51 [0.36, 0.62] |
| China | 3 | 2 | 0.57 [0.32, 0.69] |
| Australia | 1 | 1 | 0.86 [0.73, 0.89] |
| South Korea | 3 | 2 | 0.52 [0.37, 0.62] |
| Spain | 2 | 2 | 0.73 [0.56, 0.80] |
| Sweden | 2 | 2 | 0.66 [0.48, 0.76] |
| Switzerland | 2 | 2 | 0.63 [0.41, 0.72] |
| Denmark | 2 | 2 | 0.62 [0.45, 0.72] |

1996–2000: $k = 3$ (mean silhouette 0.26; bootstrap ARI median 1.00, 95% interval 0.81–1.00); 2021–2025: $k = 2$ (mean silhouette 0.23; bootstrap ARI median 1.00, 95% interval −0.04–1.00). Agreement of average linkage (1 − Pearson r) with Ward: ARI 0.38 (1996–2000), 1.00 (2021–2025). Profile persistence: Pearson r between a country's 1996–2000 and 2021–2025 RSI vectors.

Table S10. Where conclusions change under sensitivity analyses

Cells: number of units whose pre-specified conclusion changed relative to the main analysis / number of units compared. C1 major-15 membership; C2 relative-change classification (increase / decrease / no clear change) or sign of the point estimate, 15 countries × (24 + pooled), with the number of classification changes and of sign-only changes (classification unchanged) in parentheses; C3 Japan's 3-group; C4 rank 2021–2025 (Japan: any change; others: ≥2 places); C4 top, the top country of each specialty; C5 China's sustained overtaking (3-year moving sum) of 14 countries; C6 decomposition component class; C7 HHI change; C8 NB trend classification; C9 activity-profile clusters (periods with ARI < 1); C10 per-capita rank (≥2 places); C11 Japan's joinpoints (pooled series). – not applicable.

| Scenario | C1 | C2 | C3 | C4 | C4 top | C5 | C6 | C7 | C8 | C9 | C10 | C11 |
|---|---|---|---|---|---|---|---|---|---|---|---|---|
| s_D0 | 0/1 | 60/375 (40 classification, 20 sign only) | 4/25 | 67/375 | 1/25 | 24/350 | 55/375 | 4/25 (2 classification, 2 sign only) | 36/375 | 0/2 | 2/15 | 1/1 |
| s_epub_year | 0/1 | 13/375 (7 classification, 6 sign only) | 2/25 | 13/375 | 0/25 | 11/350 | 25/375 | 1/25 | 4/375 | 0/2 | 0/15 | 0/1 |
| s_all_journals | 0/1 | 6/375 (3 classification, 3 sign only) | 2/25 | 9/375 | 0/25 | 12/350 | 8/375 | 1/25 | 4/375 | 0/2 | 0/15 | 0/1 |
| s_include_excluded3 | 0/1 | 11/375 (8 classification, 3 sign only) | 0/25 | 10/375 | 0/25 | 1/350 | 9/375 | 0/25 | 10/375 | 0/2 | 0/15 | 0/1 |
| s_preliminary_basket | 0/1 | 5/375 | 0/25 | 3/375 | 0/25 | 2/350 | 1/375 | 0/25 | 2/375 | 0/2 | 0/15 | 0/1 |
| s_greater_china | 0/1 | 4/375 | 0/25 | 15/375 | 0/25 | 203/350 | 3/375 | 1/25 | 2/375 | 1/2 | 0/15 | 0/1 |
| s_excl_multicountry | 0/1 | 16/375 (11 classification, 5 sign only) | 2/25 | 24/375 | 0/25 | 7/350 | 17/375 | 1/25 (0 classification, 1 sign only) | 15/375 | 0/2 | 0/15 | 0/1 |
| s_confirmed_only | 0/1 | 33/375 (23 classification, 10 sign only) | 3/25 | 44/375 | 1/25 | 22/350 | 24/375 | 2/25 | 19/375 | 1/2 | 0/15 | 0/1 |
| s_no_family | 0/1 | 6/375 (5 classification, 1 sign only) | 1/25 | 5/375 | 0/25 | 0/350 | 3/375 | 1/25 | 4/375 | 0/2 | 0/15 | 0/1 |
| d_mean_annual | – | 12/375 (6 classification, 6 sign only) | 0/25 | – | – | – | – | – | – | – | – | – |
| d_recent_2020_2024 | – | 48/375 (31 classification, 17 sign only) | 1/25 | – | – | – | – | – | – | – | – | – |
| d_unresolved_in_denominator | – | 6/375 (5 classification, 1 sign only) | 0/25 | – | – | – | – | – | – | – | – | – |
| d_field_mean | – | 4/15 | – | – | – | – | – | – | – | – | – | – |

#### Key changes (Japan, China–Japan overtaking, pooled shares, clusters, per-capita ranks, concentration)

| scenario | conclusion | unit | main | scenario_value | note | near 35%/60% threshold |
|---|---|---|---|---|---|---|
| d_recent_2020_2024 | C3 Japan 3-group | JP / Ophthalmology | decline 35–60% (−38%) | decline <35% (−31%) | | |
| s_D0 | C3 Japan 3-group | JP / Gastroenterology & hepatology | decline >60% (−61%) | increase (+11%) | | |
| s_D0 | C3 Japan 3-group | JP / Hematology | decline 35–60% (−60%) | decline >60% (−62%) | | yes |
| s_D0 | C3 Japan 3-group | JP / Medical oncology | increase (+7%) | decline <35% (−4%) | | |
| s_D0 | C3 Japan 3-group | JP / Ophthalmology | decline 35–60% (−38%) | decline <35% (−30%) | | |
| s_D0 | C4 top country 2021-2025 | #1 / Nuclear medicine | CN | US | | |
| s_D0 | C10 per-capita rank 2021-2025 | DE | #9 | #11 | | |
| s_D0 | C10 per-capita rank 2021-2025 | IT | #12 | #10 | | |
| s_D0 | C11 Japan joinpoints (ALL) | JP / All 24 specialties (pooled) | k=2 [2002, 2007] | k=2 [1999, 2016] | | |
| s_epub_year | C3 Japan 3-group | JP / Dermatology | decline >60% (−60%) | decline 35–60% (−59%) | | yes |
| s_epub_year | C3 Japan 3-group | JP / Hematology | decline 35–60% (−60%) | decline >60% (−60%) | | yes |
| s_all_journals | C3 Japan 3-group | JP / Hematology | decline 35–60% (−60%) | decline >60% (−62%) | | yes |
| s_all_journals | C3 Japan 3-group | JP / General & GI surgery | decline 35–60% (−49%) | decline <35% (−22%) | | |
| s_greater_china | C9 AI clusters | period E | ARI=1 | ARI=0.90 | moved: CN | |
| s_excl_multicountry | C3 Japan 3-group | JP / Dermatology | decline >60% (−60%) | decline 35–60% (−59%) | | yes |
| s_excl_multicountry | C3 Japan 3-group | JP / Gastroenterology & hepatology | decline >60% (−61%) | decline 35–60% (−60%) | | yes |
| s_confirmed_only | C3 Japan 3-group | JP / Diabetes & endocrinology | decline >60% (−63%) | decline 35–60% (−58%) | | yes |
| s_confirmed_only | C3 Japan 3-group | JP / Hematology | decline 35–60% (−60%) | decline >60% (−76%) | | |
| s_confirmed_only | C3 Japan 3-group | JP / Infectious diseases | decline 35–60% (−36%) | increase (+60%) | | |
| s_confirmed_only | C4 top country 2021-2025 | #1 / Infectious diseases | US | FR | | |
| s_confirmed_only | C9 AI clusters | period E | ARI=1 | ARI=0.63 | moved: DE,JP | |
| s_no_family | C3 Japan 3-group | JP / Allergy, immunology & rheumatology | decline >60% (−65%) | decline 35–60% (−60%) | | yes |
| s_D0 | C4 rank 2021-2025 | JP / Allergy, immunology & rheumatology | #9 | #8 | | |
| s_D0 | C4 rank 2021-2025 | JP / Anesthesiology | #14 | #13 | | |
| s_D0 | C4 rank 2021-2025 | JP / Cardiology | #15 | #10 | | |
| s_D0 | C4 rank 2021-2025 | JP / Gastroenterology & hepatology | #4 | #3 | | |
| s_D0 | C4 rank 2021-2025 | JP / Neurology | #15 | #12 | | |
| s_D0 | C4 rank 2021-2025 | JP / Nuclear medicine | #11 | #10 | | |
| s_D0 | C4 rank 2021-2025 | JP / Ophthalmology | #10 | #8 | | |
| s_D0 | C4 rank 2021-2025 | JP / Pediatrics | #17 | #16 | | |
| s_D0 | C4 rank 2021-2025 | JP / Respiratory medicine | #13 | #9 | | |

| scenario | conclusion | unit | main | scenario_value | note | near 35%/60% threshold |
|---|---|---|---|---|---|---|
| s_D0 | C4 rank 2021-2025 | JP / All 24 specialties (pooled) | #8 | #6 | | |
| s_epub_year | C4 rank 2021-2025 | JP / Gastroenterology & hepatology | #4 | #5 | | |
| s_epub_year | C4 rank 2021-2025 | JP / Infectious diseases | #17 | #16 | | |
| s_epub_year | C4 rank 2021-2025 | JP / Nuclear medicine | #11 | #10 | | |
| s_epub_year | C4 rank 2021-2025 | JP / Obstetrics & gynecology | #14 | #17 | | |
| s_epub_year | C4 rank 2021-2025 | JP / Pediatrics | #17 | #16 | | |
| s_epub_year | C4 rank 2021-2025 | JP / Radiation oncology | #10 | #11 | | |
| s_epub_year | C4 rank 2021-2025 | JP / General & GI surgery | #5 | #6 | | |
| s_include_excluded3 | C4 rank 2021-2025 | JP / Diagnostic radiology | #8 | #9 | | |
| s_include_excluded3 | C4 rank 2021-2025 | JP / Ophthalmology | #10 | #8 | | |
| s_preliminary_basket | C4 rank 2021-2025 | JP / Neurosurgery | #3 | #4 | | |
| s_greater_china | C4 rank 2021-2025 | JP / Pediatrics | #17 | #18 | | |
| s_excl_multicountry | C4 rank 2021-2025 | JP / Infectious diseases | #17 | #16 | | |
| s_excl_multicountry | C4 rank 2021-2025 | JP / Neurology | #15 | #13 | | |
| s_excl_multicountry | C4 rank 2021-2025 | JP / Nuclear medicine | #11 | #10 | | |
| s_excl_multicountry | C4 rank 2021-2025 | JP / Obstetrics & gynecology | #14 | #15 | | |
| s_excl_multicountry | C4 rank 2021-2025 | JP / Medical oncology | #11 | #10 | | |
| s_excl_multicountry | C4 rank 2021-2025 | JP / Pediatrics | #17 | #19 | | |
| s_excl_multicountry | C4 rank 2021-2025 | JP / Psychiatry | #16 | #15 | | |
| s_excl_multicountry | C4 rank 2021-2025 | JP / Radiation oncology | #10 | #11 | | |
| s_confirmed_only | C4 rank 2021-2025 | JP / Allergy, immunology & rheumatology | #9 | #8 | | |
| s_confirmed_only | C4 rank 2021-2025 | JP / Diabetes & endocrinology | #12 | #11 | | |
| s_confirmed_only | C4 rank 2021-2025 | JP / Hematology | #7 | #11 | | |
| s_confirmed_only | C4 rank 2021-2025 | JP / Infectious diseases | #17 | #15 | | |
| s_confirmed_only | C4 rank 2021-2025 | JP / Ophthalmology | #10 | #7 | | |
| s_no_family | C4 rank 2021-2025 | JP / Allergy, immunology & rheumatology | #9 | #7 | | |
| s_all_journals | C5 China overtaking (3-y) | CN>JP / General & GI surgery | overtaken 2024 | overtaken 2021 | | |
| s_greater_china | C5 China overtaking (3-y) | CN>JP / Diabetes & endocrinology | overtaken 2015 | overtaken 2011 | | |
| s_greater_china | C5 China overtaking (3-y) | CN>JP / Gastroenterology & hepatology | overtaken 2015 | overtaken 2012 | | |
| s_greater_china | C5 China overtaking (3-y) | CN>JP / Infectious diseases | overtaken 2010 | overtaken 2005 | | |
| s_greater_china | C5 China overtaking (3-y) | CN>JP / Nephrology | overtaken 2023 | overtaken 2015 | | |
| s_greater_china | C5 China overtaking (3-y) | CN>JP / Neurology | overtaken 2019 | overtaken 2016 | | |
| s_greater_china | C5 China overtaking (3-y) | CN>JP / Nuclear medicine | overtaken 2019 | overtaken 2016 | | |
| s_greater_china | C5 China overtaking (3-y) | CN>JP / Obstetrics & gynecology | overtaken 2010 | overtaken 2006 | | |
| s_greater_china | C5 China overtaking (3-y) | CN>JP / Ophthalmology | overtaken 2017 | overtaken 2008 | | |
| s_greater_china | C5 China overtaking (3-y) | CN>JP / Pediatrics | overtaken 2024 | overtaken 2004 | | |
| s_greater_china | C5 China overtaking (3-y) | CN>JP / Respiratory medicine | overtaken 2016 | overtaken 2012 | | |
| s_greater_china | C5 China overtaking (3-y) | CN>JP / Urology | overtaken 2022 | overtaken 2016 | | |
| s_greater_china | C5 China overtaking (3-y) | CN>JP / All 24 specialties (pooled) | overtaken 2017 | overtaken 2013 | | |
| s_confirmed_only | C5 China overtaking (3-y) | CN>JP / Ophthalmology | overtaken 2017 | overtaken 2022 | | |
| d_recent_2020_2024 | C2 relative change classification | JP / Ophthalmology | decrease (−38%) | no clear change (−31%) | classification changed | |
| s_D0 | C2 relative change classification | JP / Gastroenterology & hepatology | decrease (−61%) | increase (+11%) | classification changed | |
| s_confirmed_only | C2 relative change classification | JP / Infectious diseases | decrease (−36%) | no clear change (+60%) | classification changed | |
| s_confirmed_only | C2 relative change classification | JP / Ophthalmology | decrease (−38%) | no clear change (−37%) | classification changed | |
| d_recent_2020_2024 | C2 relative change classification | NL / All 24 specialties (pooled) | no clear change (+4%) | increase (+6%) | classification changed | |
| d_field_mean | C2 relative change classification | CA / All 24 specialties (pooled) | decrease (−6%) | no clear change (+5%) | classification changed | |
| d_field_mean | C2 relative change classification | ES / All 24 specialties (pooled) | no clear change (−1%) | increase (+9%) | classification changed | |
| d_field_mean | C2 relative change classification | FR / All 24 specialties (pooled) | decrease (−14%) | no clear change (−4%) | classification changed | |
| d_field_mean | C2 relative change classification | NL / All 24 specialties (pooled) | no clear change (+4%) | increase (+13%) | classification changed | |

| scenario | conclusion | unit | main | scenario_value | note | near 35%/60% threshold |
|---|---|---|---|---|---|---|
| s_D0 | C2 relative change classification | NL / All 24 specialties (pooled) | no clear change (+4%) | decrease (−5%) | classification changed | |
| s_confirmed_only | C2 relative change classification | CA / All 24 specialties (pooled) | decrease (−6%) | no clear change (−4%) | classification changed | |
| s_confirmed_only | C2 relative change classification | NL / All 24 specialties (pooled) | no clear change (+4%) | increase (+10%) | classification changed | |
| s_no_family | C2 relative change classification | NL / All 24 specialties (pooled) | no clear change (+4%) | increase (+5%) | classification changed | |
| s_D0 | C7 HHI change | Anesthesiology | decrease (−0.0257) | increase (+0.0286) | classification changed | |
| s_D0 | C7 HHI change | Dermatology | no clear change (+0.0065) | increase (+0.0739) | classification changed | |
| s_epub_year | C7 HHI change | Hematology | decrease (−0.0120) | no clear change (−0.0089) | classification changed | |
| s_all_journals | C7 HHI change | Hematology | decrease (−0.0120) | increase (+0.0365) | classification changed | |
| s_greater_china | C7 HHI change | Hematology | decrease (−0.0120) | no clear change (−0.0110) | classification changed | |
| s_confirmed_only | C7 HHI change | Hematology | decrease (−0.0120) | no clear change (+0.0089) | classification changed | |
| s_confirmed_only | C7 HHI change | Ophthalmology | decrease (−0.1178) | no clear change (+0.0074) | classification changed | |
| s_no_family | C7 HHI change | Neurosurgery | increase (+0.0300) | no clear change (+0.0155) | classification changed | |

Scenario definitions are given in Supplementary Text S3, Section 5. The 375 units of C2 are the 360 country-specialty pairs and the 15 pooled values. For s_D0, the 40 classification changes in C2 are 39 of the 360 pairs and 1 of the 15 pooled values. s_greater_china merges CN, HK, MO and TW, so China's overtaking years move earlier by construction (C5).

### Table S11. Leave-one-journal-out by specialty (post hoc)

**Post hoc analysis** (not in the pre-specified analysis plan; Supplementary Text S3, Section 6). Within each specialty, each journal lineage of the main basket was removed in turn and the relative change of the share from 1996–2000 to 2021–2025 was recomputed. Countries (as in Fig. S4B), chosen by rule: Japan (largest decrease of the 24-specialty pooled relative change); China (largest increase of the 24-specialty pooled relative change); United States (most articles).

| Specialty | Country | Lineages | Articles 1996–2000 → 2021–2025 | Relative change, all lineages [classification] | Range with one lineage removed | Most influential lineage removed | Without it [classification] | Δ log ratio | Sets changing the classification |
|---|---|---|---|---|---|---|---|---|---|
| Allergy, immunology & rheumatology | Japan | 4 | 348 → 135 | −64.7% [decrease] | −65.6% to −63.6% | Arthritis Care Res (Hoboken) | −63.6% [decrease] | +0.03 | 0/4 |
| Allergy, immunology & rheumatology | China | 4 | 2 → 293 † | +13,238% [increase] | +8,875% to n.e. | J Allergy Clin Immunol | n.e. [increase, corrected] | +1.01 | 0/4 |
| Allergy, immunology & rheumatology | United States | 4 | 1037 → 1523 | +33.7% [increase] | +24.2% to +59.9% | Arthritis Care Res (Hoboken) | +59.9% [increase] | +0.18 | 0/4 |
| Anesthesiology | Japan | 2 | 279 → 19 | −83.5% [decrease] | −86.9% to −80.7% | Br J Anaesth | −86.9% [decrease] | −0.23 | 0/2 |
| Anesthesiology | China | 2 | 3 → 133 † | +10,638% [increase] | +5,104% to n.e. | Br J Anaesth | n.e. [increase, corrected] | +1.02 | 0/2 |
| Anesthesiology | United States | 2 | 878 → 338 | −6.8% [no clear change] | −16.5% to +353.5% | Anesthesiology | +353.5% [increase] | +1.58 | 2/2 |
| Cardiology | Japan | 3 | 551 → 41 | −81.6% [decrease] | −84.4% to −74.8% | J Am Coll Cardiol | −74.8% [decrease] | +0.32 | 0/3 |
| Cardiology | China | 3 | 4 → 225 † | +13,773% [increase] | +8,617% to +23,204% | J Am Coll Cardiol | +23,204% [increase] | +0.52 | 0/3 |
| Cardiology | United States | 3 | 3023 → 1103 | −10.0% [decrease] | −20.4% to +0.4% | J Am Coll Cardiol | −20.4% [decrease] | −0.12 | 2/3 |
| Dermatology | Japan | 3 | 315 → 88 | −60.3% [decrease] | −79.3% to −45.4% | J Invest Dermatol | −79.3% [decrease] | −0.65 | 0/3 |
| Dermatology | China | 3 | 2 → 256 † | +18,083% [increase] | +13,308% to +26,550% | Br J Dermatol | +26,550% [increase] | +0.38 | 0/3 |
| Dermatology | United States | 3 | 980 → 777 | +12.6% [increase] | −3.4% to +42.3% | J Invest Dermatol | +42.3% [increase] | +0.23 | 2/3 |
| Diabetes & endocrinology | Japan | 4 | 452 → 150 | −62.9% [decrease] | −82.5% to −57.6% | J Clin Endocrinol Metab | −82.5% [decrease] | −0.75 | 0/4 |
| Diabetes & endocrinology | China | 4 | 8 → 633 † | +8,739% [increase] | +2,979% to +12,576% | J Clin Endocrinol Metab | +2,979% [increase] | −1.05 | 0/4 |
| Diabetes & endocrinology | United States | 4 | 1814 → 1462 | −10.0% [decrease] | −21.6% to +24.8% | J Clin Endocrinol Metab | +24.8% [increase] | +0.33 | 1/4 |
| Diagnostic radiology | Japan | 3 | 318 → 167 | −54.8% [decrease] | −65.2% to −51.4% | Eur Radiol | −65.2% [decrease] | −0.26 | 0/3 |
| Diagnostic radiology | China | 3 | 7 → 1498 † | +18,320% [increase] | +7,894% to +29,172% | Eur Radiol | +7,894% [increase] | −0.83 | 0/3 |
| Diagnostic radiology | United States | 3 | 2417 → 1079 | −61.6% [decrease] | −69.7% to −25.4% | Eur Radiol | −25.4% [decrease] | +0.66 | 0/3 |
| Emergency medicine | Japan | 2 | 1 → 15 † | +1,466% [increase] | +381.5% to n.e. | Emerg Med J | +381.5% [no clear change] | −1.18 | 2/2 |
| Emergency medicine | China | 2 | 0 → 6 † | n.e. [no clear change, corrected] | n.e. to n.e. | Emerg Med J | n.e. [no clear change, corrected] | −1.04 | 0/2 |
| Emergency medicine | United States | 2 | 562 → 356 | −33.8% [decrease] | −13.3% to +938.5% | Ann Emerg Med | +938.5% [increase] | +2.75 | 1/2 |
| Gastroenterology & hepatology | Japan | 6 | 923 → 220 | −61.4% [decrease] | −79.0% to −47.4% | Gastrointest Endosc | −79.0% [decrease] | −0.61 | 0/6 |
| Gastroenterology & hepatology | China | 6 | 9 → 706 † | +12,611% [increase] | +11,155% to +16,336% | Endoscopy | +16,336% [increase] | +0.26 | 0/6 |
| Gastroenterology & hepatology | United States | 6 | 1740 → 1284 | +19.6% [increase] | +10.0% to +29.3% | J Hepatol | +10.0% [increase] | −0.08 | 0/6 |
| Hematology | Japan | 2 | 662 → 131 | −59.7% [decrease] | −75.9% to −43.3% | Br J Haematol | −75.9% [decrease] | −0.52 | 0/2 |
| Hematology | China | 2 | 8 → 344 † | +8,667% [increase] | +5,015% to +15,286% | Blood | +15,286% [increase] | +0.56 | 0/2 |
| Hematology | United States | 2 | 2543 → 1223 | −1.9% [no clear change] | +3.0% to +67.0% | Blood | +67.0% [increase] | +0.53 | 1/2 |
| Infectious diseases | Japan | 3 | 84 → 87 | −36.3% [decrease] | −42.4% to −17.0% | J Infect Dis | −17.0% [no clear change] | +0.26 | 2/3 |
| Infectious diseases | China | 3 | 7 → 284 † | +2,394% [increase] | +2,021% to +4,295% | J Infect Dis | +4,295% [increase] | +0.57 | 0/3 |
| Infectious diseases | United States | 3 | 2183 → 3132 | −11.8% [decrease] | −28.7% to +5.1% | Clin Infect Dis | −28.7% [decrease] | −0.21 | 1/3 |
| Nephrology | Japan | 3 | 400 → 117 | −42.4% [decrease] | −57.7% to −31.0% | Nephrol Dial Transplant | −57.7% [decrease] | −0.31 | 0/3 |

| Specialty | Country | Lineages | Articles 1996–2000 → 2021–2025 | Relative change, all lineages [classification] | Range with one lineage removed | Most influential lineage removed | Without it [classification] | Δ log ratio | Sets changing the classification |
|---|---|---|---|---|---|---|---|---|---|
| Nephrology | China | 3 | 8 → 198 † | +4,774% [increase] | +3,534% to +9,585% | Kidney Int | +9,585% [increase] | +0.69 | 0/3 |
| Nephrology | United States | 3 | 1275 → 648 | +0.1% [no clear change] | −18.3% to +31.3% | Kidney Int | +31.3% [increase] | +0.27 | 2/3 |
| Neurology | Japan | 3 | 224 → 74 | −70.4% [decrease] | −73.3% to −65.8% | Ann Neurol | −65.8% [decrease] | +0.14 | 0/3 |
| Neurology | China | 3 | 4 → 255 † | +5,618% [increase] | +4,416% to +10,361% | Neurology | +10,361% [increase] | +0.60 | 0/3 |
| Neurology | United States | 3 | 1801 → 1726 | −14.0% [decrease] | −14.9% to +0.5% | Neurology | +0.5% [no clear change] | +0.16 | 1/3 |
| Neurosurgery | Japan | 3 | 427 → 459 | −54.3% [decrease] | −61.3% to −51.1% | J Neurosurg | −61.3% [decrease] | −0.17 | 0/3 |
| Neurosurgery | China | 3 | 14 → 487 | +1,379% [increase] | +990.2% to +2,383% | J Neurosurg | +2,383% [increase] | +0.52 | 0/3 |
| Neurosurgery | United States | 3 | 1147 → 3069 | +13.7% [increase] | +11.8% to +17.8% | Neurosurgery | +17.8% [increase] | +0.04 | 0/3 |
| Nuclear medicine | Japan | 2 | 343 → 53 | −87.2% [decrease] | −91.4% to −81.0% | J Nucl Med | −81.0% [decrease] | +0.39 | 0/2 |
| Nuclear medicine | China | 2 | 6 → 574 † | +7,811% [increase] | +3,074% to +8,050% | Eur J Nucl Med Mol Imaging | +3,074% [increase] | −0.91 | 0/2 |
| Nuclear medicine | United States | 2 | 618 → 561 | −24.9% [decrease] | −3.2% to +3.1% | J Nucl Med | +3.1% [no clear change] | +0.32 | 2/2 |
| Obstetrics & gynecology | Japan | 3 | 132 → 21 | −73.0% [decrease] | −80.1% to −60.4% | Obstet Gynecol | −60.4% [decrease] | +0.38 | 0/3 |
| Obstetrics & gynecology | China | 3 | 3 → 129 † | +7,202% [increase] | +5,465% to +9,188% | BJOG | +5,465% [increase] | −0.27 | 0/3 |
| Obstetrics & gynecology | United States | 3 | 2696 → 1544 | −2.8% [no clear change] | −19.5% to +14.4% | Obstet Gynecol | −19.5% [decrease] | −0.19 | 3/3 |
| Medical oncology | Japan | 2 | 64 → 47 | +7.5% [no clear change] | +3.5% to +17.8% | J Clin Oncol | +17.8% [no clear change] | +0.09 | 0/2 |
| Medical oncology | China | 2 | 0 → 85 † | n.e. [increase, corrected] | n.e. to n.e. | J Clin Oncol | n.e. [increase, corrected] | −1.12 | 0/2 |
| Medical oncology | United States | 2 | 1156 → 921 | +16.6% [increase] | +0.7% to +121.2% | J Clin Oncol | +121.2% [increase] | +0.64 | 1/2 |
| Ophthalmology | Japan | 2 | 60 → 45 | −37.9% [decrease] | −36.8% to −12.8% | Ophthalmology | −12.8% [no clear change] | +0.34 | 2/2 |
| Ophthalmology | China | 2 | 6 → 218 † | +2,906% [increase] | +1,080% to n.e. | Ophthalmology | n.e. [increase, corrected] | +1.35 | 0/2 |
| Ophthalmology | United States | 2 | 724 → 482 | −44.9% [decrease] | +1.0% to +101.7% | Ophthalmology | +101.7% [increase] | +1.30 | 2/2 |
| Orthopaedics | Japan | 4 | 190 → 243 | −30.2% [decrease] | −43.5% to +6.5% | Bone Joint J | +6.5% [no clear change] | +0.42 | 1/4 |
| Orthopaedics | China | 4 | 2 → 373 † | +10,081% [increase] | +7,409% to n.e. | Bone Joint J | n.e. [increase, corrected] | +1.07 | 0/4 |
| Orthopaedics | United States | 4 | 1386 → 2298 | −9.5% [decrease] | −25.7% to −1.2% | Bone Joint J | −25.7% [decrease] | −0.20 | 3/4 |
| Pediatrics | Japan | 2 | 30 → 9 † | −67.1% [decrease] | −78.9% to −37.8% | Pediatrics | −37.8% [no clear change] | +0.64 | 1/2 |
| Pediatrics | China | 2 | 2 → 9 † | +393.6% [increase] | +310.6% to +501.1% | Arch Dis Child | +501.1% [no clear change] | +0.20 | 2/2 |
| Pediatrics | United States | 2 | 1261 → 1399 | +21.7% [increase] | +11.2% to +48.3% | Pediatrics | +48.3% [no clear change] | +0.20 | 1/2 |
| Psychiatry | Japan | 3 | 66 → 8 † | −69.3% [decrease] | −85.8% to +0.9% | Biol Psychiatry | +0.9% [no clear change] | +1.19 | 1/3 |
| Psychiatry | China | 3 | 4 → 90 † | +5,600% [increase] | +2,322% to +8,176% | Biol Psychiatry | +2,322% [increase] | −0.86 | 0/3 |
| Psychiatry | United States | 3 | 1666 → 468 | −28.8% [decrease] | −40.3% to −21.4% | Biol Psychiatry | −40.3% [decrease] | −0.18 | 0/3 |
| Radiation oncology | Japan | 2 | 161 → 82 | −53.7% [decrease] | −59.6% to −25.3% | Int J Radiat Oncol Biol Phys | −25.3% [no clear change] | +0.48 | 1/2 |
| Radiation oncology | China | 2 | 10 → 410 | +3,630% [increase] | +2,325% to +10,974% | Int J Radiat Oncol Biol Phys | +10,974% [increase] | +1.09 | 0/2 |
| Radiation oncology | United States | 2 | 1245 → 976 | −28.7% [decrease] | −11.5% to +26.2% | Int J Radiat Oncol Biol Phys | +26.2% [increase] | +0.57 | 1/2 |
| Respiratory medicine | Japan | 4 | 490 → 57 | −71.9% [decrease] | −74.1% to −66.7% | Am J Respir Crit Care Med | −66.7% [decrease] | +0.17 | 0/4 |
| Respiratory medicine | China | 4 | 10 → 150 | +3,522% [increase] | +2,693% to +4,798% | Am J Respir Crit Care Med | +4,798% [increase] | +0.30 | 0/4 |
| Respiratory medicine | United States | 4 | 2095 → 1002 | +15.5% [increase] | +5.9% to +23.5% | Eur Respir J | +5.9% [no clear change] | −0.09 | 1/4 |
| General & GI surgery | Japan | 2 | 160 → 99 | −48.8% [decrease] | −57.8% to −46.4% | Annals of Surgery | −57.8% [decrease] | −0.19 | 0/2 |
| General & GI surgery | China | 2 | 0 → 108 † | n.e. [increase, corrected] | n.e. to n.e. | British Journal of Surgery | n.e. [increase, corrected] | −0.84 | 0/2 |

| Specialty | Country | Lineages | Articles 1996–2000 → 2021–2025 | Relative change, all lineages [classification] | Range with one lineage removed | Most influential lineage removed | Without it [classification] | Δ log ratio | Sets changing the classification |
|---|---|---|---|---|---|---|---|---|---|
| General & GI surgery | United States | 2 | 558 → 1113 | +65.0% [increase] | −11.1% to +70.8% | British Journal of Surgery | −11.1% [decrease] | −0.62 | 1/2 |
| Urology | Japan | 2 | 311 → 12 | −86.1% [decrease] | −97.4% to −79.3% | J Urol | −97.4% [decrease] | −1.68 | 0/2 |
| Urology | China | 2 | 1 → 37 † | +13,249% [increase] | +8,817% to n.e. | J Urol | n.e. [increase, corrected] | −0.61 | 0/2 |
| Urology | United States | 2 | 2045 → 722 | +27.4% [increase] | +21.8% to +690.1% | J Urol | +690.1% [increase] | +1.83 | 0/2 |

Judgment: decrease / increase / no clear change by the Katz 95% CI of the share ratio. Most influential lineage: the one whose removal changed the log share ratio most (Δ log ratio, natural log). In specialties with two lineages, removing one leaves a single lineage. n.e.: not estimable (no article of the country in 1996–2000 in the remaining journals); the classification shown for such cells (marked corrected) is exploratory, from the Haldane–Anscombe-corrected ratio, and a set is counted as changing the classification only when its classification differs from that of the full basket on the same basis. † fewer than 10 articles in a period. The classification changed in at least one set in 26 of 72 specialty × country cells. Among the 48 cells that are not sparse in the full basket, the largest absolute Δ log ratio over the sets had a median of 0.31, and the classification changed in at least one set in 22 cells (Japan 4/21, United States 18/24, China 0/3). For the 24 specialties pooled, the largest absolute Δ log ratio was 0.02 to 0.05 for 13 of the 15 major countries and 0.14 and 0.15 for China and South Korea.

#### Table S12. Comparison with citation-based indicators: iCite coverage, agreement of the two definitions of top-RCR articles, country ratios under alternative definitions and periods, and the journal-level gradient

Pre-specified analysis plan fixed October 4, 2026 prior to NIH iCite retrieval on October 4, 2026 (Supplementary Text S4). Primary definition: RCR in the top tenth within specialty × publication year of this article set (ties fractional); secondary definition: NIH percentile ≥ 90.

**(A) iCite coverage of the main analysis set by period.**

| Period | Articles | With RCR in iCite | % |
| --- | --- | --- | --- |
| 1996-2000 | 94,656 | 94,656 | 100.0 |
| 2001-2005 | 104,092 | 104,092 | 100.0 |
| 2006-2010 | 103,511 | 103,511 | 100.0 |
| 2011-2015 | 96,953 | 96,953 | 100.0 |
| 2016-2020 | 82,719 | 82,719 | 100.0 |
| 2021-2025 | 78,228 | 71,222 | 91.0 |

**(B) Agreement between the two definitions of top-RCR articles, articles published ≤2021.**

| Unit | Articles | Top-RCR articles (primary) | NIH percentile ≥ 90 (secondary) | Both | Agreement (%) | κ | % with NIH percentile ≥ 90 |
| --- | --- | --- | --- | --- | --- | --- | --- |
| All 24 specialties | 499,966 | 50,281 | 87,186 | 48,879 | 92.1 | 0.67 | 17.4 |
| Allergy, immunology & rheumatology | 26,990 | 2,708 | 4,610 | 2,708 | 93.0 | 0.70 | 17.1 |
| Anesthesiology | 10,684 | 1,080 | 1,452 | 1,068 | 96.3 | 0.82 | 13.6 |
| Cardiology | 28,910 | 2,901 | 9,393 | 2,901 | 77.5 | 0.38 | 32.5 |
| Dermatology | 16,588 | 1,670 | 1,599 | 1,503 | 98.4 | 0.91 | 9.6 |
| Diabetes & endocrinology | 35,705 | 3,581 | 5,078 | 3,581 | 95.8 | 0.80 | 14.2 |
| Diagnostic radiology | 27,606 | 2,774 | 3,614 | 2,732 | 96.7 | 0.84 | 13.1 |
| Emergency medicine | 5,606 | 573 | 439 | 429 | 97.3 | 0.83 | 7.8 |
| Gastroenterology & hepatology | 32,737 | 3,285 | 7,460 | 3,285 | 87.2 | 0.55 | 22.8 |
| Hematology | 31,701 | 3,181 | 4,088 | 3,127 | 96.8 | 0.84 | 12.9 |
| Infectious diseases | 28,056 | 2,816 | 3,323 | 2,765 | 97.8 | 0.89 | 11.8 |
| Nephrology | 21,727 | 2,186 | 2,848 | 2,162 | 96.7 | 0.84 | 13.1 |
| Neurology | 22,623 | 2,277 | 6,530 | 2,277 | 81.2 | 0.43 | 28.9 |
| Neurosurgery | 22,997 | 2,310 | 2,680 | 2,069 | 96.3 | 0.81 | 11.7 |
| Nuclear medicine | 11,382 | 1,151 | 1,107 | 999 | 97.7 | 0.87 | 9.7 |
| Obstetrics & gynecology | 22,044 | 2,217 | 2,553 | 2,200 | 98.3 | 0.91 | 11.6 |
| Medical oncology | 17,056 | 1,718 | 5,117 | 1,718 | 80.1 | 0.41 | 30.0 |
| Ophthalmology | 10,369 | 1,051 | 1,992 | 1,051 | 90.9 | 0.64 | 19.2 |
| Orthopaedics | 23,223 | 2,335 | 5,685 | 2,335 | 85.6 | 0.51 | 24.5 |
| Pediatrics | 15,837 | 1,593 | 2,956 | 1,593 | 91.4 | 0.66 | 18.7 |
| Psychiatry | 12,596 | 1,273 | 3,528 | 1,273 | 82.1 | 0.45 | 28.0 |
| Radiation oncology | 18,250 | 1,838 | 1,526 | 1,485 | 97.8 | 0.87 | 8.4 |
| Respiratory medicine | 26,911 | 2,705 | 5,033 | 2,705 | 91.3 | 0.65 | 18.7 |
| General & GI surgery | 10,780 | 1,088 | 2,605 | 1,088 | 85.9 | 0.52 | 24.2 |
| Urology | 19,588 | 1,970 | 1,970 | 1,825 | 98.5 | 0.92 | 10.1 |
| 1996-2000 | 94,656 | 9,520 | 15,856 | 9,298 | 92.8 | 0.69 | 16.8 |
| 2001-2005 | 104,092 | 10,467 | 17,588 | 10,197 | 92.6 | 0.69 | 16.9 |
| 2006-2010 | 103,511 | 10,405 | 17,884 | 10,133 | 92.2 | 0.68 | 17.3 |
| 2011-2015 | 96,953 | 9,747 | 17,371 | 9,515 | 91.7 | 0.66 | 17.9 |
| 2016-2020 | 82,719 | 8,330 | 15,343 | 8,029 | 90.8 | 0.63 | 18.5 |
| 2021 | 18,035 | 1,812 | 3,144 | 1,707 | 91.5 | 0.64 | 17.4 |

**(C) Ratio of the top-RCR share to the SFJ share, 24 specialties pooled, 15 major countries (approximate 95% CI by the delta method, with fractional weights treated as counts), under the primary and secondary definitions for articles published through 2021, and under the primary definition for articles published through 2023.** The two rank columns give the ranks of the 15 major countries by the SFJ share and by the top-RCR share on which the first ratio column is based. Rows are ordered by that ratio.

| Country | Rank by SFJ share (primary definition, ≤2021) | Rank by top-RCR share (primary definition, ≤2021) | Primary definition, ≤2021 | Secondary definition, ≤2021 | Primary definition, ≤2023 |
| --- | --- | --- | --- | --- | --- |
| United States | 1 | 1 | 1.20 (1.19–1.21) | 1.17 (1.16–1.17) | 1.19 (1.18–1.21) |
| Australia | 9 | 9 | 1.06 (1.01–1.12) | 1.06 (1.02–1.10) | 1.05 (1.00–1.10) |
| Canada | 8 | 6 | 1.04 (1.00–1.08) | 1.06 (1.03–1.09) | 1.03 (0.99–1.07) |
| France | 5 | 4 | 1.03 (0.99–1.07) | 1.02 (0.99–1.05) | 1.02 (0.99–1.06) |
| Switzerland | 14 | 13 | 1.01 (0.95–1.08) | 1.00 (0.95–1.05) | 1.02 (0.96–1.09) |
| Denmark | 15 | 14 | 1.01 (0.94–1.08) | 0.95 (0.90–1.00) | 1.00 (0.94–1.08) |
| Netherlands | 6 | 5 | 0.92 (0.88–0.96) | 0.94 (0.91–0.96) | 0.92 (0.89–0.96) |
| Germany | 3 | 3 | 0.92 (0.89–0.95) | 0.93 (0.91–0.96) | 0.93 (0.90–0.96) |
| United Kingdom | 2 | 2 | 0.92 (0.89–0.94) | 0.98 (0.96–1.00) | 0.92 (0.89–0.94) |
| China | 10 | 10 | 0.90 (0.85–0.96) | 0.92 (0.88–0.97) | 0.93 (0.88–0.98) |
| Italy | 7 | 7 | 0.90 (0.86–0.94) | 0.93 (0.91–0.96) | 0.91 (0.87–0.95) |
| Sweden | 12 | 11 | 0.90 (0.84–0.95) | 0.96 (0.91–1.00) | 0.91 (0.85–0.97) |
| Spain | 11 | 12 | 0.86 (0.80–0.91) | 0.93 (0.89–0.98) | 0.86 (0.81–0.92) |
| South Korea | 13 | 15 | 0.69 (0.64–0.74) | 0.71 (0.68–0.75) | 0.69 (0.64–0.74) |
| Japan | 4 | 8 | 0.58 (0.55–0.61) | 0.62 (0.60–0.65) | 0.58 (0.56–0.61) |

**(D) Percentage of top-RCR articles by decile of the journal-level metric (24 specialties pooled, articles ≤2021).** In the two RCR columns, deciles are formed within each specialty from the per-article leave-one-out journal-year mean RCR, so articles from the same journal-year can fall into different deciles. In the JIF columns, articles are grouped by the journal's 2025 JIF, either within each specialty or across all specialties as indicated in the column headings, and the outcome is the primary binary top-RCR status. The percentages, the agreement in (B), and $\eta^2$ in (E) use the binary top-RCR indicator that includes every article tied at the cutoff, whereas the country shares in (C) use the fractional weights. Individual JIF values (2025 JIF from JCR Year 2025) are not reproduced under the provider's terms of use.

| Decile | Journal-year mean RCR (leave-one-out), primary definition | Journal-year mean RCR (leave-one-out), secondary definition | JIF 2025, deciles within specialty | JIF 2025, deciles pooled over specialties (post hoc) |
| --- | --- | --- | --- | --- |
| 1 | 4.5 | 7.8 | 7.4 | 6.6 |
| 2 | 5.5 | 9.5 | 4.8 | 10.4 |
| 3 | 7.2 | 11.8 | 9.2 | 9.0 |
| 4 | 9.7 | 15.5 | 11.3 | 9.3 |
| 5 | 9.3 | 15.7 | 8.2 | 8.9 |
| 6 | 11.1 | 18.6 | 12.0 | 9.7 |
| 7 | 11.7 | 19.6 | 12.0 | 10.2 |
| 8 | 14.0 | 23.3 | 10.9 | 13.2 |
| 9 | 13.1 | 23.8 | 13.1 | 12.6 |
| 10 | 14.5 | 28.6 | 5.5 | 10.9 |

**(E) Proportion of variance explained ($\eta^2$) by specialty × year, journal × year, and journal.**

| Outcome | Grouping | $\eta^2$ | Articles |
| --- | --- | --- | --- |
| Top-RCR status, primary definition (binary) | Specialty × year | 0.000 | 499,966 |
| Top-RCR status, primary definition (binary) | Journal × year | 0.026 | 499,966 |
| Top-RCR status, primary definition (binary) | Journal | 0.019 | 499,966 |
| ln(RCR + 0.01) (continuous) | Specialty × year | 0.076 | 499,966 |
| ln(RCR + 0.01) (continuous) | Journal × year | 0.144 | 499,966 |
| ln(RCR + 0.01) (continuous) | Journal | 0.111 | 499,966 |
| Top-RCR status, secondary definition (binary) | Specialty × year | 0.046 | 499,966 |
| Top-RCR status, secondary definition (binary) | Journal × year | 0.082 | 499,966 |
| Top-RCR status, secondary definition (binary) | Journal | 0.063 | 499,966 |

#### Table S13. The JIF-top basket: composition and comparison with the society flagship basket

Selected from JCR Year 2025 (SCIE) under rules R1–R7 of Supplementary Text S5 without discretionary exclusions. Individual JIF values are not reproduced under the provider's terms of use.

**(A) Composition: the five journals with the highest JIF in each specialty.** 120 rows, 117 distinct journals; 46 are society flagship journals of the same specialty, 1 is a sensitivity-only journal, and 70 were newly retrieved.

| Specialty | Rank by JIF | Journal | In SFJ basket | NI | Currently in MEDLINE |
|---|---|---|---|---|---|
| Allergy, immunology & rheumatology | 1 | Lancet Rheumatology | No | N | Y |
| Allergy, immunology & rheumatology | 2 | ANNALS OF THE RHEUMATIC DISEASES | Yes (same specialty) | Y | Y |
| Allergy, immunology & rheumatology | 3 | JOURNAL OF ALLERGY AND CLINICAL IMMUNOLOGY | Yes (same specialty) | Y | Y |
| Allergy, immunology & rheumatology | 4 | ALLERGY | Yes (same specialty) | N | Y |
| Allergy, immunology & rheumatology | 5 | Arthritis & Rheumatology | Yes (same specialty) | Y | Y |
| Anesthesiology | 1 | BRITISH JOURNAL OF ANAESTHESIA | Yes (same specialty) | N | Y |
| Anesthesiology | 2 | ANESTHESIOLOGY | Yes (same specialty) | Y | Y |
| Anesthesiology | 3 | EUROPEAN JOURNAL OF ANAESTHESIOLOGY | No | N | Y |
| Anesthesiology | 4 | ANAESTHESIA | No | N | Y |
| Anesthesiology | 5 | Journal of Clinical Anesthesia | No | N | Y |
| Cardiology | 1 | EUROPEAN HEART JOURNAL | Yes (same specialty) | Y | Y |
| Cardiology | 2 | CIRCULATION | Yes (same specialty) | Y | Y |
| Cardiology | 3 | JACC-Journal of the American College of Cardiology | Yes (same specialty) | N | Y |
| Cardiology | 4 | JACC-Cardiovascular Imaging | No | N | Y |
| Cardiology | 5 | CIRCULATION RESEARCH | No | N | Y |
| Dermatology | 1 | JOURNAL OF THE AMERICAN ACADEMY OF DERMATOLOGY | Yes (same specialty) | Y | Y |
| Dermatology | 2 | JAMA Dermatology | No | N | Y |
| Dermatology | 3 | JOURNAL OF THE EUROPEAN ACADEMY OF DERMATOLOGY AND VENEREOLOGY | No | N | Y |
| Dermatology | 4 | BRITISH JOURNAL OF DERMATOLOGY | Yes (same specialty) | N | Y |
| Dermatology | 5 | JOURNAL OF INVESTIGATIVE DERMATOLOGY | Yes (same specialty) | N | Y |
| Diabetes & endocrinology | 1 | Cell Metabolism | No | N | Y |
| Diabetes & endocrinology | 2 | Lancet Diabetes & Endocrinology | No | Y | Y |
| Diabetes & endocrinology | 3 | Nature Metabolism | No | N | Y |
| Diabetes & endocrinology | 4 | DIABETES CARE | Yes (same specialty) | Y | Y |
| Diabetes & endocrinology | 5 | METABOLISM-CLINICAL AND EXPERIMENTAL | No | N | Y |
| Diagnostic radiology | 1 | Radiology-Artificial Intelligence | No | N | Y |
| Diagnostic radiology | 2 | JACC-Cardiovascular Imaging | No | N | Y |
| Diagnostic radiology | 3 | RADIOLOGY | Yes (same specialty) | Y | Y |
| Diagnostic radiology | 4 | MEDICAL IMAGE ANALYSIS | No | N | Y |
| Diagnostic radiology | 5 | IEEE TRANSACTIONS ON MEDICAL IMAGING | No | N | Y |
| Emergency medicine | 1 | World Journal of Emergency Surgery | No | N | Y |
| Emergency medicine | 2 | ANNALS OF EMERGENCY MEDICINE | Yes (same specialty) | Y | Y |
| Emergency medicine | 3 | RESUSCITATION | No | N | Y |
| Emergency medicine | 4 | Scandinavian Journal of Trauma Resuscitation & Emergency Medicine | No | N | Y |
| Emergency medicine | 5 | ACADEMIC EMERGENCY MEDICINE | No | N | Y |
| Gastroenterology & hepatology | 1 | JOURNAL OF HEPATOLOGY | Yes (same specialty) | Y | Y |
| Gastroenterology & hepatology | 2 | Lancet Gastroenterology & Hepatology | No | N | Y |
| Gastroenterology & hepatology | 3 | Gastroenterology | Yes (same specialty) | Y | Y |
| Gastroenterology & hepatology | 4 | GUT | Yes (same specialty) | Y | Y |
| Gastroenterology & hepatology | 5 | Clinical and Molecular Hepatology | No | N | Y |
| General & GI surgery | 1 | JAMA Surgery | No | Y | Y |
| General & GI surgery | 2 | BJS-British Journal of Surgery | Yes (same specialty) | N | Y |
| General & GI surgery | 3 | EUROPEAN JOURNAL OF VASCULAR AND ENDOVASCULAR SURGERY | No | N | Y |
| General & GI surgery | 4 | World Journal of Emergency Surgery | No | N | Y |
| General & GI surgery | 5 | ANNALS OF SURGERY | Yes (same specialty) | Y | Y |
| Hematology | 1 | BLOOD | Yes (same specialty) | Y | Y |
| Hematology | 2 | Lancet Haematology | No | N | Y |
| Hematology | 3 | CIRCULATION RESEARCH | No | N | Y |
| Hematology | 4 | Blood Cancer Journal | No | N | Y |
| Hematology | 5 | AMERICAN JOURNAL OF HEMATOLOGY | No | N | Y |
| Infectious diseases | 1 | LANCET INFECTIOUS DISEASES | No | N | Y |
| Infectious diseases | 2 | Lancet Microbe | No | N | Y |
| Infectious diseases | 3 | Lancet HIV | No | N | Y |
| Infectious diseases | 4 | JOURNAL OF INFECTION | No | N | Y |
| Infectious diseases | 5 | CLINICAL MICROBIOLOGY AND INFECTION | Yes (same specialty) | N | Y |
| Medical oncology | 1 | ANNALS OF ONCOLOGY | Yes (same specialty) | N | Y |
| Medical oncology | 2 | CANCER CELL | No | N | Y |
| Medical oncology | 3 | JOURNAL OF CLINICAL ONCOLOGY | Yes (same specialty) | Y | Y |
| Medical oncology | 4 | Molecular Cancer | No | N | Y |
| Medical oncology | 5 | LANCET ONCOLOGY | No | Y | Y |
| Nephrology | 1 | KIDNEY INTERNATIONAL | Yes (same specialty) | Y | Y |
| Nephrology | 2 | JOURNAL OF THE AMERICAN SOCIETY OF NEPHROLOGY | Yes (same specialty) | Y | Y |
| Nephrology | 3 | AMERICAN JOURNAL OF KIDNEY DISEASES | No | N | Y |
| Nephrology | 4 | NEPHROLOGY DIALYSIS TRANSPLANTATION | Yes (same specialty) | N | Y |
| Nephrology | 5 | Clinical Journal of the American Society of Nephrology | No | N | Y |
| Neurology | 1 | LANCET NEUROLOGY | No | Y | Y |
| Neurology | 2 | JAMA Neurology | No | N | Y |
| Neurology | 3 | NEURO-ONCOLOGY | Sensitivity-only journal | N | Y |
| Neurology | 4 | Alzheimers & Dementia | No | N | Y |
| Neurology | 5 | BRAIN | Yes (same specialty) | Y | Y |
| Neurosurgery | 1 | JOURNAL OF NEUROLOGY NEUROSURGERY AND PSYCHIATRY | No | N | Y |

| Specialty | Rank by JIF | Journal | In SFJ basket | NI | Currently in MEDLINE |
|---|---|---|---|---|---|
| Neurosurgery | 2 | JOURNAL OF NEUROSURGERY-SPINE | Yes (same specialty) | N | Y |
| Neurosurgery | 3 | JOURNAL OF NEUROSURGERY | Yes (same specialty) | N | Y |
| Neurosurgery | 4 | NEUROSURGERY | Yes (same specialty) | N | Y |
| Neurosurgery | 5 | Neurosurgical Focus | No | N | Y |
| Nuclear medicine | 1 | JOURNAL OF NUCLEAR MEDICINE | Yes (same specialty) | N | Y |
| Nuclear medicine | 2 | CLINICAL NUCLEAR MEDICINE | No | N | Y |
| Nuclear medicine | 3 | EUROPEAN JOURNAL OF NUCLEAR MEDICINE AND MOLECULAR IMAGING | Yes (same specialty) | N | Y |
| Nuclear medicine | 4 | NUCLEAR MEDICINE AND BIOLOGY | No | N | Y |
| Nuclear medicine | 5 | PHYSICS IN MEDICINE AND BIOLOGY | No | N | Y |
| Obstetrics & gynecology | 1 | FERTILITY AND STERILITY | No | N | Y |
| Obstetrics & gynecology | 2 | AMERICAN JOURNAL OF OBSTETRICS AND GYNECOLOGY | Yes (same specialty) | Y | Y |
| Obstetrics & gynecology | 3 | HUMAN REPRODUCTION | No | Y | Y |
| Obstetrics & gynecology | 4 | BEST PRACTICE & RESEARCH CLINICAL OBSTETRICS & GYNAECOLOGY | No | N | Y |
| Obstetrics & gynecology | 5 | INTERNATIONAL JOURNAL OF GYNECOLOGICAL CANCER | No | N | Y |
| Ophthalmology | 1 | OPHTHALMOLOGY | Yes (same specialty) | Y | Y |
| Ophthalmology | 2 | JAMA Ophthalmology | No | N | Y |
| Ophthalmology | 3 | Asia-Pacific Journal of Ophthalmology | No | N | Y |
| Ophthalmology | 4 | Ocular Surface | No | N | Y |
| Ophthalmology | 5 | INVESTIGATIVE OPHTHALMOLOGY & VISUAL SCIENCE | No | N | Y |
| Orthopaedics | 1 | Osteoarthritis and Cartilage | No | N | Y |
| Orthopaedics | 2 | ARTHROSCOPY-THE JOURNAL OF ARTHROSCOPIC AND RELATED SURGERY | No | N | Y |
| Orthopaedics | 3 | KNEE SURGERY SPORTS TRAUMATOLOGY ARTHROSCOPY | No | N | Y |
| Orthopaedics | 4 | AMERICAN JOURNAL OF SPORTS MEDICINE | Yes (same specialty) | N | Y |
| Orthopaedics | 5 | Spine Journal | No | N | Y |
| Pediatrics | 1 | JAMA Pediatrics | No | Y | Y |
| Pediatrics | 2 | Lancet Child & Adolescent Health | No | N | Y |
| Pediatrics | 3 | JOURNAL OF THE AMERICAN ACADEMY OF CHILD AND ADOLESCENT PSYCHIATRY | No | Y | Y |
| Pediatrics | 4 | World Journal of Pediatrics | No | N | Y |
| Pediatrics | 5 | PEDIATRICS | Yes (same specialty) | Y | Y |
| Psychiatry | 1 | Lancet Psychiatry | No | Y | Y |
| Psychiatry | 2 | JAMA Psychiatry | No | Y | Y |
| Psychiatry | 3 | AMERICAN JOURNAL OF PSYCHIATRY | Yes (same specialty) | N | Y |
| Psychiatry | 4 | MOLECULAR PSYCHIATRY | No | N | Y |
| Psychiatry | 5 | Biological Psychiatry | Yes (same specialty) | N | Y |
| Radiation oncology | 1 | INTERNATIONAL JOURNAL OF RADIATION ONCOLOGY BIOLOGY PHYSICS | Yes (same specialty) | N | Y |
| Radiation oncology | 2 | RADIOTHERAPY AND ONCOLOGY | Yes (same specialty) | N | Y |
| Radiation oncology | 3 | Japanese Journal of Radiology | No | N | Y |
| Radiation oncology | 4 | Practical Radiation Oncology | No | N | Y |
| Radiation oncology | 5 | Radiation Oncology | No | N | Y |
| Respiratory medicine | 1 | Lancet Respiratory Medicine | No | N | Y |
| Respiratory medicine | 2 | EUROPEAN RESPIRATORY JOURNAL | Yes (same specialty) | N | Y |
| Respiratory medicine | 3 | Journal of Thoracic Oncology | No | N | Y |
| Respiratory medicine | 4 | AMERICAN JOURNAL OF RESPIRATORY AND CRITICAL CARE MEDICINE | Yes (same specialty) | Y | Y |
| Respiratory medicine | 5 | CHEST | Yes (same specialty) | Y | Y |
| Urology | 1 | EUROPEAN UROLOGY | Yes (same specialty) | Y | Y |
| Urology | 2 | JOURNAL OF UROLOGY | Yes (same specialty) | N | Y |
| Urology | 3 | European Urology Oncology | No | N | Y |
| Urology | 4 | PROSTATE CANCER AND PROSTATIC DISEASES | No | N | Y |
| Urology | 5 | European Urology Focus | No | N | Y |

**(B) Agreement of the ranks of the 15 major countries between the two baskets, by specialty.** Reference only: fewer than 3 JIF-top journals with original articles or fewer than 500 articles in 1996–2000 (pre-specified rule). Blank cells in the last column denote No.

| Specialty | Spearman $\rho$ of country ranks, 1996–2025 (95% CI) | Early basket small (reference only) |
|---|---|---|
| Allergy, immunology & rheumatology | 0.99 (0.97–1.00) | |
| Anesthesiology | 0.96 (0.87–0.99) | |
| Cardiology | 0.96 (0.88–0.99) | |
| Dermatology | 0.94 (0.81–0.98) | |
| Diabetes & endocrinology | 0.66 (0.22–0.87) | Yes |
| Diagnostic radiology | 0.88 (0.66–0.96) | |
| Emergency medicine | 0.54 (0.03–0.82) | |
| Gastroenterology & hepatology | 0.96 (0.89–0.99) | |
| General & GI surgery | 0.95 (0.86–0.98) | |
| Hematology | 0.97 (0.92–0.99) | |
| Infectious diseases | 0.75 (0.39–0.91) | Yes |
| Medical oncology | 0.92 (0.77–0.97) | Yes |
| Nephrology | 0.98 (0.94–0.99) | |
| Neurology | 0.91 (0.76–0.97) | Yes |
| Neurosurgery | 0.86 (0.63–0.95) | |
| Nuclear medicine | 0.92 (0.77–0.97) | |

| **Specialty** | **Spearman ρ of country ranks, 1996–2025 (95% CI)** | **Early basket small (reference only)** |
|---|---|---|
| Obstetrics & gynecology | 0.71 (0.31–0.90) | |
| Ophthalmology | 0.94 (0.81–0.98) | Yes |
| Orthopaedics | 0.84 (0.57–0.94) | |
| Pediatrics | 0.80 (0.48–0.93) | Yes |
| Psychiatry | 0.94 (0.81–0.98) | |
| Radiation oncology | 0.94 (0.83–0.98) | Yes |
| Respiratory medicine | 0.96 (0.88–0.99) | |
| Urology | 0.97 (0.92–0.99) | |

The same comparison for the 24 specialties pooled, by period. Top-5 overlap is the proportion of the five top-ranked countries of one basket that are also among the five top-ranked countries of the other. The interval is not estimable when the two rank orders are identical.

| **Period** | **Spearman ρ of the pooled ranks (95% CI)** | **Kendall τ_b** | **Top-5 overlap** |
|---|---|---|---|
| 1996–2000 | 0.99 (0.98–1.00) | 0.96 | 0.8 |
| 2021–2025 | 0.99 (0.96–1.00) | 0.94 | 1.0 |
| 1996–2025 | 1.00 (not estimable) | 1.00 | 1.0 |

**(C) Ratio of the share in the JIF-top basket to the share in the SFJ basket, 1996–2025, by specialty and country (Fig. S4A).** Bold: 95% CI excludes 1. † early basket small.

| **Specialty** | **US** | **GB** | **DE** | **JP** | **FR** | **NL** | **IT** | **CA** | **CN** | **AU** | **KR** | **ES** | **SE** | **CH** | **DK** |
|---|---|---|---|---|---|---|---|---|---|---|---|---|---|---|---|
| Allergy, immunology & rheumatology | **0.84** | 1.04 | **1.17** | 0.98 | 1.08 | 1.02 | **1.11** | **0.75** | **1.28** | 0.94 | 1.15 | **1.14** | **1.15** | 1.12 | **1.19** |
| Anesthesiology | **0.80** | **1.35** | 0.98 | **0.90** | **0.80** | **0.87** | **1.22** | **0.75** | **1.14** | 1.04 | **1.34** | 1.15 | **0.84** | 0.95 | 0.91 |
| Cardiology | **1.05** | 0.98 | 0.98 | 1.00 | 0.96 | **0.91** | **0.89** | 1.01 | **1.35** | 1.02 | 1.09 | 0.96 | **0.87** | 0.92 | **0.88** |
| Dermatology | **0.92** | **0.84** | 1.04 | **0.83** | **1.15** | 1.01 | **1.26** | 0.93 | 1.03 | 0.93 | 1.03 | **1.37** | 0.94 | 1.00 | 1.11 |
| Diabetes & endocrinology † | **1.38** | **0.74** | **0.74** | **1.48** | **0.63** | **0.59** | **0.56** | **1.29** | **1.49** | **0.90** | **1.59** | 0.92 | **0.65** | **0.78** | **0.62** |
| Diagnostic radiology | **1.20** | **1.73** | **0.71** | **0.67** | 1.02 | **1.14** | **0.65** | **1.60** | **0.78** | **2.27** | **0.61** | 1.07 | **0.67** | **0.85** | **2.54** |
| Emergency medicine | **1.16** | **0.18** | **3.52** | **3.10** | **1.60** | 1.08 | **1.98** | 1.06 | **2.05** | **0.51** | **1.65** | 1.11 | **8.78** | **1.82** | **5.23** |
| Gastroenterology & hepatology | **0.83** | **1.39** | **1.06** | **0.77** | **1.19** | 1.07 | 1.06 | **1.15** | **0.90** | **1.12** | 1.00 | **1.12** | **1.40** | 1.14 | **1.32** |
| General & GI surgery | **0.89** | 1.00 | 1.09 | **0.82** | 1.00 | 1.05 | **1.38** | 0.89 | **1.21** | 0.92 | 0.87 | 0.98 | 1.10 | 0.94 | **1.25** |
| Hematology | **1.20** | **0.65** | 0.97 | **0.93** | **0.89** | **0.84** | **0.81** | **1.10** | **1.20** | **0.87** | **1.33** | **0.86** | **0.73** | 0.91 | **0.69** |
| Infectious diseases † | **0.24** | **2.35** | **1.43** | 1.01 | **1.61** | **1.33** | **2.00** | **0.49** | **2.15** | 1.13 | **1.96** | **2.41** | **1.51** | **1.38** | **1.74** |
| Medical oncology † | **0.98** | 1.07 | 0.95 | 0.95 | **0.89** | **0.90** | **0.86** | 0.92 | **3.75** | 1.04 | 0.99 | 1.00 | 0.93 | 0.95 | 0.89 |
| Nephrology | **1.18** | **0.90** | **0.82** | **0.92** | **0.88** | **0.89** | 0.95 | **1.24** | 0.91 | 1.04 | 0.97 | **0.88** | **0.88** | **0.83** | **0.83** |
| Neurology † | 0.98 | **1.25** | 1.06 | **0.61** | 1.02 | **0.83** | **0.71** | **0.90** | **2.32** | 0.96 | **0.81** | 0.98 | **1.48** | 0.99 | 0.95 |
| Neurosurgery | 1.00 | **2.33** | **0.88** | **0.91** | **1.13** | **1.67** | **1.21** | 1.02 | **0.79** | **2.09** | **0.77** | 0.89 | **0.87** | **0.77** | **0.74** |
| Nuclear medicine | **1.17** | **1.45** | **0.73** | **0.82** | **0.81** | **0.73** | **0.72** | **2.21** | **1.26** | **1.22** | 1.00 | 1.14 | 1.00 | **0.77** | **0.73** |
| Obstetrics & gynecology | **0.65** | **0.66** | **2.49** | **2.61** | **1.53** | **1.28** | **2.50** | **0.88** | **3.71** | **1.14** | **2.99** | **3.73** | **0.88** | 0.87 | **1.67** |
| Ophthalmology † | **1.39** | **0.35** | **1.49** | **1.59** | **1.26** | **1.17** | **0.65** | **1.25** | **1.52** | **1.18** | **0.86** | 0.92 | 1.21 | **1.42** | **1.76** |
| Orthopaedics | **0.85** | **0.33** | **1.55** | **1.11** | **1.73** | **1.18** | **2.26** | **0.75** | **1.49** | 0.99 | **1.70** | **2.55** | **1.32** | 0.99 | **1.43** |
| Pediatrics † | **1.21** | **0.26** | 1.07 | 0.87 | **0.71** | 0.92 | **0.71** | **1.19** | **6.73** | **0.71** | **1.72** | 0.96 | 1.01 | 0.82 | 1.03 |
| Psychiatry | **1.10** | **0.50** | **1.22** | **1.26** | **1.37** | **0.82** | 1.12 | 1.08 | **2.07** | 0.96 | **1.52** | 0.89 | **1.25** | **1.34** | 1.07 |
| Radiation oncology † | **0.91** | **0.83** | **1.14** | **1.78** | **0.90** | **0.83** | 1.03 | **0.88** | **1.61** | 0.93 | **1.15** | 0.92 | 0.93 | 1.08 | **0.80** |
| Respiratory medicine | **1.11** | **0.69** | 1.02 | **1.21** | 1.03 | 0.94 | 1.06 | 0.99 | **1.50** | **0.87** | **1.39** | 0.95 | **0.87** | 1.00 | **0.85** |
| Urology | **0.97** | **1.15** | 1.03 | 0.94 | 1.01 | 1.04 | **1.10** | 1.02 | 1.11 | **1.23** | 0.97 | 1.01 | 1.01 | 1.03 | 0.98 |

**(D) Journals that appear in only one basket (comparison plan scenario C2).** The 46 overlapping journals (and the sensitivity-only journal) were removed from both sides, leaving the journals only in the JIF-top basket against the lineages only in the SFJ basket.

| **Period** | **Spearman ρ of the pooled ranks (95% CI)** | **Kendall τ_b** | **Top-5 overlap** |
|---|---|---|---|
| 1996-2000 | 0.98 (0.95–0.99) | 0.92 | 1.0 |
| 2021-2025 | 0.96 (0.88–0.99) | 0.85 | 0.8 |
| 1996-2025 | 0.94 (0.82–0.98) | 0.85 | 0.8 |

| **Country** | **Ratio of the share in JIF-only journals to the share in SFJ-only lineages, 1996–2025 (95% CI)** |
|---|---|
| United States | 1.04 (1.03–1.05) |
| United Kingdom | 0.65 (0.64–0.66) |
| Germany | 0.99 (0.97–1.02) |
| Japan | 1.13 (1.09–1.16) |
| France | 0.91 (0.88–0.94) |
| Netherlands | 0.90 (0.87–0.92) |
| Italy | 0.88 (0.85–0.90) |
| Canada | 1.13 (1.10–1.17) |
| China | 1.58 (1.54–1.63) |
| Australia | 1.03 (0.99–1.07) |
| South Korea | 1.02 (0.98–1.06) |
| Spain | 1.07 (1.02–1.11) |
| Sweden | 0.97 (0.93–1.02) |
| Switzerland | 0.86 (0.81–0.90) |
| Denmark | 0.88 (0.84–0.92) |

**(E) Agreement of the relative change from 1996–2000 to 2021–2025 between the two baskets (pre-specified in the comparison plan).** The table counts the pairs of the 15 major countries and the specialties in which the country has at least 10 articles in each period in both baskets. In each basket, the relative change was classified by its 95% CI as a decrease, an increase, or no clear change, as in the main analysis. ρ is the Spearman correlation of the log ratios of the two baskets. Specialties with a small early basket are those of (B), and the number in parentheses is the number of specialties with at least one pair. C1 is the main comparison, C2 the comparison of (D), and S1 and S2 the two sensitivity versions of Supplementary Text S5, Section 4.

| Comparison | Specialties | Pairs | Same classification, n (%) | ρ |
| --- | --- | --- | --- | --- |
| C1 (main) | All (24) | 303 | 208 (68.6) | 0.78 |
| C1 (main) | Excluding small early basket (17) | 217 | 160 (73.7) | 0.85 |
| C2 (journals in only one basket) | All (12) | 88 | 41 (46.6) | 0.34 |
| C2 (journals in only one basket) | Excluding small early basket (2) | 25 | 12 (48.0) | 0.69 |
| S1 (sensitivity) | All (24) | 304 | 211 (69.4) | 0.78 |
| S1 (sensitivity) | Excluding small early basket (17) | 218 | 163 (74.8) | 0.86 |
| S2 (sensitivity) | All (24) | 300 | 225 (75.0) | 0.84 |
| S2 (sensitivity) | Excluding small early basket (16) | 204 | 157 (77.0) | 0.86 |

Classifications in the main comparison (C1). Rows give the classification in the SFJ basket and columns that in the JIF-top basket. Each cell gives the number of pairs over all specialties, with the number after excluding specialties with a small early basket in parentheses.

| Classification in the SFJ basket | Decrease (JIF-top) | No clear change (JIF-top) | Increase (JIF-top) |
| --- | --- | --- | --- |
| Decrease | 80 (61) | 24 (14) | 5 (1) |
| No clear change | 25 (14) | 72 (51) | 17 (15) |
| Increase | 3 (0) | 21 (13) | 56 (48) |

#### Table S14. SFJ share of the 15 major countries within the journals of US societies and within the journals of European or UK societies (post hoc)

**Post hoc analysis** (not in the pre-specified analysis plan; Supplementary Text S3, Section 6). The 69 lineages of the main basket were grouped by the region of the designating society recorded in the journal ledger (legal ownership was not a criterion; Table S2): 39 lineages of US societies (including North American and US-based international societies) and 29 lineages of European or UK societies. The journal of an international society (Kidney Int) was set aside. Shares are pooled over the 24 specialties. Relative change is from 1996–2000 to 2021–2025 with Katz 95% CIs and the classification rule of the main analysis.

**(A) Shares and 30-year relative change by group.**

| Country | US societies, share 1996–2000, % | US societies, share 2021–2025, % | US societies, relative change, % (95% CI) | US societies, classification | European or UK societies, share 1996–2000, % | European or UK societies, share 2021–2025, % | European or UK societies, relative change, % (95% CI) | European or UK societies, classification |
|---|---|---|---|---|---|---|---|---|
| United States | 51.3 | 50.4 | −2 (−3 to −1) | decrease | 6.9 | 14.7 | 114 (103 to 126) | increase |
| United Kingdom | 4.8 | 4.0 | −17 (−22 to −13) | decrease | 25.0 | 13.1 | −48 (−50 to −46) | decrease |
| Germany | 5.4 | 4.0 | −25 (−29 to −21) | decrease | 8.7 | 7.3 | −16 (−21 to −11) | decrease |
| Japan | 7.1 | 3.0 | −58 (−60 to −55) | decrease | 8.1 | 3.1 | −61 (−64 to −58) | decrease |
| France | 4.1 | 3.2 | −22 (−26 to −17) | decrease | 6.4 | 5.6 | −12 (−18 to −6) | decrease |
| Netherlands | 3.3 | 3.0 | −6 (−12 to −0.2) | decrease | 5.5 | 5.8 | 6 (−2 to 13) | no clear change |
| Italy | 4.0 | 2.2 | −45 (−48 to −41) | decrease | 6.9 | 4.4 | −37 (−41 to −32) | decrease |
| Canada | 4.5 | 4.0 | −10 (−15 to −5) | decrease | 2.1 | 2.8 | 32 (18 to 47) | increase |
| China | 0.1 | 7.4 | 5464 (4410 to 6764) | increase | 0.1 | 13.8 | 13710 (9223 to 20357) | increase |
| Australia | 1.6 | 2.3 | 44 (33 to 57) | increase | 2.7 | 2.9 | 8 (−2 to 20) | no clear change |
| South Korea | 0.6 | 2.5 | 295 (254 to 341) | increase | 0.5 | 3.3 | 512 (411 to 633) | increase |
| Spain | 1.5 | 1.4 | −7 (−15 to 3) | no clear change | 3.1 | 2.8 | −8 (−17 to 1) | no clear change |
| Sweden | 1.6 | 1.3 | −17 (−25 to −9) | decrease | 4.2 | 2.3 | −44 (−49 to −38) | decrease |
| Switzerland | 1.2 | 1.4 | 21 (10 to 34) | increase | 2.0 | 2.5 | 22 (9 to 37) | increase |
| Denmark | 0.7 | 1.5 | 107 (84 to 131) | increase | 2.2 | 2.5 | 13 (1 to 26) | increase |

**(B) Full-period shares and the ratio between the two groups.** The ratio is the share in the journals of US societies divided by the share in the journals of European or UK societies, 1996–2025, with a Katz 95% CI (the two article sets are disjoint).

| Country | Share 1996–2025 in the journals of US societies, % | Share 1996–2025 in the journals of European or UK societies, % | Ratio, US-society to European or UK-society journals (95% CI) | Same classification of the 30-year change in both groups |
|---|---|---|---|---|
| United States | 49.6 | 11.7 | 4.24 (4.18 to 4.29) | no |
| United Kingdom | 5.0 | 17.2 | 0.29 (0.28 to 0.29) | yes |
| Germany | 5.2 | 8.9 | 0.58 (0.57 to 0.59) | yes |
| Japan | 4.8 | 5.2 | 0.94 (0.91 to 0.96) | yes |
| France | 3.7 | 6.1 | 0.61 (0.60 to 0.63) | yes |
| Netherlands | 3.5 | 6.4 | 0.54 (0.53 to 0.56) | no |
| Italy | 3.3 | 5.8 | 0.57 (0.56 to 0.59) | yes |
| Canada | 4.3 | 2.7 | 1.56 (1.51 to 1.61) | no |
| China | 2.3 | 4.3 | 0.54 (0.52 to 0.56) | yes |
| Australia | 2.2 | 3.0 | 0.73 (0.71 to 0.76) | no |
| South Korea | 1.8 | 2.4 | 0.75 (0.72 to 0.78) | yes |
| Spain | 1.5 | 3.0 | 0.50 (0.48 to 0.52) | yes |
| Sweden | 1.4 | 3.1 | 0.46 (0.44 to 0.47) | yes |
| Switzerland | 1.4 | 2.3 | 0.59 (0.57 to 0.62) | yes |
| Denmark | 1.0 | 2.3 | 0.45 (0.43 to 0.47) | yes |

#### Table S15. Composition of publication types by country (post hoc)

**Post hoc analysis** (not in the pre-specified analysis plan; Supplementary Text S3, Section 6). Publication types are those recorded in PubMed (an article may carry several). "Any clinical trial" is the union of Randomized Controlled Trial, all Clinical Trial types (phases I–IV, controlled, pragmatic, and others), and Equivalence Trial, and therefore includes the RCT column. Proportions are among the original articles of the main analysis with an assigned country.

**(A) Proportions among articles published in 1996–2021 (the publication period used for the citation comparison in Section 4.3) and the ratio of Fig. 4B.**

| Country | Articles, 1996–2021 | Randomized controlled trial, % (95% CI) | Any clinical trial, % | Multicenter study, % | Observational study, % | Comparative study, % | Ratio of the top-RCR share to the SFJ share, 1996–2021 (95% CI) |
| --- | --- | --- | --- | --- | --- | --- | --- |
| United States | 189,295 | 9.0 (8.9 to 9.2) | 14.5 | 8.1 | 1.1 | 13.8 | 1.20 (1.19 to 1.21) |
| United Kingdom | 43,740 | 11.4 (11.1 to 11.7) | 15.8 | 9.0 | 1.8 | 12.5 | 0.92 (0.89 to 0.94) |
| Germany | 31,985 | 9.1 (8.8 to 9.4) | 16.2 | 8.2 | 1.1 | 15.0 | 0.92 (0.89 to 0.95) |
| Japan | 25,957 | 4.5 (4.2 to 4.7) | 9.5 | 4.1 | 0.8 | 13.1 | 0.58 (0.55 to 0.61) |
| France | 22,254 | 8.9 (8.5 to 9.2) | 15.7 | 13.6 | 2.2 | 13.5 | 1.03 (0.99 to 1.07) |
| Netherlands | 21,900 | 13.3 (12.8 to 13.7) | 19.3 | 11.6 | 1.8 | 14.2 | 0.92 (0.88 to 0.96) |
| Italy | 20,849 | 10.4 (10.0 to 10.9) | 19.1 | 11.0 | 1.6 | 13.9 | 0.90 (0.86 to 0.94) |
| Canada | 19,079 | 11.7 (11.2 to 12.1) | 16.8 | 9.2 | 1.2 | 15.0 | 1.04 (1.00 to 1.08) |
| China | 10,084 | 6.6 (6.1 to 7.1) | 9.8 | 5.5 | 1.8 | 8.0 | 0.90 (0.85 to 0.96) |
| Australia | 12,017 | 12.8 (12.2 to 13.4) | 17.2 | 8.2 | 2.0 | 12.6 | 1.06 (1.01 to 1.12) |
| South Korea | 9,423 | 6.7 (6.3 to 7.3) | 10.8 | 4.7 | 1.7 | 15.5 | 0.69 (0.64 to 0.74) |
| Spain | 9,815 | 9.4 (8.9 to 10.0) | 15.5 | 12.1 | 3.0 | 12.7 | 0.86 (0.80 to 0.91) |
| Sweden | 9,660 | 12.2 (11.6 to 12.9) | 16.7 | 8.2 | 1.8 | 14.0 | 0.90 (0.84 to 0.95) |
| Switzerland | 8,066 | 10.4 (9.7 to 11.0) | 16.3 | 8.2 | 1.7 | 15.1 | 1.01 (0.95 to 1.08) |
| Denmark | 6,584 | 17.6 (16.7 to 18.5) | 22.7 | 8.2 | 2.5 | 12.3 | 1.01 (0.94 to 1.08) |
| All countries (world) | 495,312 | 9.9 (9.8 to 10.0) | 15.4 | 8.3 | 1.4 | 13.7 | |

**(B) Rank correlation of each proportion with the log2 ratio of the top-RCR share to the SFJ share (15 major countries).**

| Publication type | Spearman ρ with log2 ratio across the 15 countries (95% CI) |
| --- | --- |
| Randomized controlled trial | 0.37 (−0.18 to 0.74) |
| Any clinical trial | 0.39 (−0.15 to 0.75) |
| Multicenter study | 0.19 (−0.36 to 0.64) |
| Observational study | 0.07 (−0.45 to 0.57) |
| Comparative study | 0.004 (−0.51 to 0.51) |

**(C) Proportions in the early and recent periods (all articles of the main analysis).**

| Country | RCT 1996–2000, % | RCT 2021–2025, % | Multicenter 1996–2000, % | Multicenter 2021–2025, % |
| --- | --- | --- | --- | --- |
| United States | 8.7 | 8.3 | 4.8 | 9.6 |
| United Kingdom | 11.5 | 11.1 | 3.7 | 11.7 |
| Germany | 7.9 | 8.5 | 4.3 | 12.3 |
| Japan | 3.4 | 7.1 | 1.1 | 11.9 |
| France | 8.5 | 9.2 | 7.3 | 18.2 |
| Netherlands | 12.1 | 11.7 | 5.7 | 17.0 |
| Italy | 10.5 | 7.7 | 5.7 | 18.1 |
| Canada | 12.0 | 10.5 | 4.9 | 11.9 |
| China | 12.5 | 7.0 | 3.3 | 10.1 |
| Australia | 10.5 | 14.4 | 3.2 | 12.2 |
| South Korea | 4.5 | 7.6 | 0.5 | 8.9 |
| Spain | 8.0 | 11.4 | 4.8 | 17.9 |
| Sweden | 12.4 | 7.7 | 4.1 | 9.2 |
| Switzerland | 10.7 | 9.1 | 4.4 | 11.1 |
| Denmark | 19.2 | 15.9 | 4.7 | 8.7 |
| All countries (world) | 9.5 | 9.3 | 4.3 | 11.2 |

#### Table S16. Agreement of relative changes, association with cell size, and discrimination of the journal metric for top-RCR status (post hoc)

**Post hoc analysis** (not in the pre-specified analysis plan; Supplementary Text S3, Section 6). All panels use the primary comparison set (articles published in 1996–2021 with an RCR). The journal metric is the leave-one-out mean RCR of the journal-year (Section 3.7), ranked into deciles within each specialty. AUC is the area under the ROC curve (Mann–Whitney) of the metric for binary top-RCR status. Individual JIF values are not reproduced under the provider's terms of use.

**(A) Agreement of the relative changes of the SFJ share and the top-RCR share, and association with cell size.** Cells are country-specialty pairs of the 15 major countries. Relative changes are from 1996–2000 to 2016–2020 (the last complete 5-year pool within the publication period used for the citation comparison). The third column gives a 95% CI (Fisher z for Spearman $\rho$, treating the cells as independent) or, for the rows marked median, the range over specialties; the 360-cell and 325-cell correlations include repeated countries and within-specialty sum constraints, which the Fisher-z interval does not account for. The Fisher-z intervals are therefore nominal intervals under an independence approximation, and the same limitation applies to the relative-change comparison over the 124 pairs.

| Quantity | Value | 95% CI or range | n |
|---|---|---|---|
| Spearman $\rho$ of relative change 1996–2000 to 2016–2020, SFJ share versus top-RCR share (cells non-sparse in both periods) | 0.540 | 0.402 to 0.654 | 124 |
| sign agreement of the two relative changes (same cells) | 0.726 | | 124 |
| Pearson r of log ratios (same cells) | 0.542 | | 124 |
| median over specialties (≥5 usable countries) of the Spearman $\rho$ of relative changes | 0.633 | −0.214 to 0.900 | 15 |
| Spearman $\rho$ of log SFJ share versus log2 ratio (top-RCR share over SFJ share), 1996–2021, non-sparse cells | 0.083 | −0.026 to 0.190 | 325 |
| Spearman $\rho$ of log J versus log2 ratio (top-RCR share over SFJ share), same cells | 0.077 | −0.032 to 0.184 | 325 |
| Spearman $\rho$ of SFJ share versus top-RCR share, 1996–2021, non-sparse cells | 0.924 | 0.906 to 0.938 | 325 |
| Spearman $\rho$ of SFJ share versus top-RCR share, 1996–2021, all 360 cells | 0.934 | 0.920 to 0.946 | 360 |
| within-specialty Spearman $\rho$ of country ranks (15 major countries, 1996–2021): min, Q1, median, Q3, max | 0.903 | 0.754 to 0.982 (Q1 0.868, Q3 0.940) | 24 |
| specialties with within-specialty $\rho \geq 0.90$ | 12 | | 24 |
| within-specialty Spearman $\rho$, all countries with J≥50 (1996–2021): median (min, max) | 0.923 | 0.735 to 0.978 | 24 |

**(B) Journal-decile risk ratio and AUC.** The AUC uses the raw leave-one-out journal-year mean RCR as the score, pooled over specialties for the pooled row and within each specialty for the specialty rows. The JIF row uses the 2025 JIF from the 2026 release of the JCR as the journal metric (one value per journal for all years).

| Level | Definition of top-RCR articles | Top-RCR articles in the lowest decile, % | Top-RCR articles in the highest decile, % | Risk ratio, highest vs lowest decile (95% CI for the pooled rows, min to max over specialties for the specialty rows) | AUC of the journal metric for top-RCR status (min to max over specialties for the specialty rows) |
|---|---|---|---|---|---|
| ALL (24 specialties pooled, within-specialty deciles) | primary (top tenth by RCR within specialty and year) | 4.5 | 14.5 | 3.20 (3.06 to 3.35) | 0.596 |
| specialties: median (min, max) of RR | primary (top tenth by RCR within specialty and year) | | | 3.87 (0.97 to 21.65) | 0.616 (0.503–0.701) |
| ALL (24 specialties pooled, within-specialty deciles) | secondary (NIH percentile ≥ 90) | 7.8 | 28.6 | 3.67 (3.55 to 3.80) | 0.699 |
| specialties: median (min, max) of RR | secondary (NIH percentile ≥ 90) | | | 4.30 (1.35 to 23.29) | 0.631 (0.547–0.721) |
| ALL, JIF 2025 as the journal metric (within-specialty deciles) | primary (top tenth by RCR within specialty and year) | 7.4 | 5.5 | 0.75 (0.69 to 0.82) | 0.544 (JIF) |

**(C) JIF at the lineage level.**

| Quantity | Value | n |
|---|---|---|
| specialties in which the highest-JIF lineage has the highest top-RCR proportion | 13 | 24 |
| specialties with only two lineages | 10 | 24 |
| share of articles (≤2021, with RCR) in specialties with only two lineages | 0.303 | 499966 |
| Spearman $\rho$ of within-specialty JIF rank vs within-specialty top-RCR proportion rank over the 69 lineages | 0.522 | 69 |
| median over specialties of Spearman $\rho$ (JIF vs top-RCR proportion across lineages; specialties with ≥3 lineages) | 0.550 | 14 |

**(D) By specialty (primary definition, journal-year metric).**

| Specialty | Lineages | Articles | Proportion, lowest decile, % | Proportion, highest decile, % | Risk ratio | AUC |
|---|---|---|---|---|---|---|
| Allergy, immunology & rheumatology | 4 | 26,990 | 2.9 | 13.8 | 4.71 | 0.615 |
| Anesthesiology | 2 | 10,684 | 7.9 | 8.7 | 1.11 | 0.527 |
| Cardiology | 3 | 28,910 | 3.5 | 10.5 | 3.05 | 0.558 |
| Dermatology | 3 | 16,588 | 9.5 | 14.7 | 1.55 | 0.557 |
| Diabetes & endocrinology | 4 | 35,705 | 2.9 | 17.3 | 5.95 | 0.624 |
| Diagnostic radiology | 3 | 27,606 | 4.3 | 17.7 | 4.07 | 0.664 |
| Emergency medicine | 2 | 5,606 | 1.2 | 13.0 | 10.41 | 0.701 |
| Gastroenterology & hepatology | 6 | 32,737 | 3.4 | 16.2 | 4.82 | 0.636 |

| **Specialty** | **Lineages** | **Articles** | **Proportion, lowest decile, %** | **Proportion, highest decile, %** | **Risk ratio** | **AUC** |
|---|---|---|---|---|---|---|
| Hematology | 2 | 31,701 | 3.0 | 12.3 | 4.05 | 0.583 |
| Infectious diseases | 3 | 28,056 | 4.0 | 13.3 | 3.33 | 0.617 |
| Nephrology | 3 | 21,727 | 4.5 | 16.7 | 3.69 | 0.630 |
| Neurology | 3 | 22,623 | 10.7 | 14.8 | 1.39 | 0.570 |
| Neurosurgery | 3 | 22,997 | 2.8 | 11.7 | 4.14 | 0.569 |
| Nuclear medicine | 2 | 11,382 | 8.7 | 8.4 | 0.97 | 0.516 |
| Obstetrics & gynecology | 3 | 22,044 | 8.1 | 12.3 | 1.51 | 0.540 |
| Medical oncology | 2 | 17,056 | 1.7 | 10.6 | 6.24 | 0.629 |
| Ophthalmology | 2 | 10,369 | 0.9 | 18.8 | 21.65 | 0.683 |
| Orthopaedics | 4 | 23,223 | 1.1 | 16.0 | 14.83 | 0.659 |
| Pediatrics | 2 | 15,837 | 1.6 | 10.8 | 6.57 | 0.571 |
| Psychiatry | 3 | 12,596 | 4.5 | 16.5 | 3.65 | 0.613 |
| Radiation oncology | 2 | 18,250 | 8.5 | 10.7 | 1.26 | 0.503 |
| Respiratory medicine | 4 | 26,911 | 6.7 | 17.9 | 2.66 | 0.617 |
| General & GI surgery | 2 | 10,780 | 4.0 | 14.4 | 3.60 | 0.647 |
| Urology | 2 | 19,588 | 4.3 | 23.8 | 5.56 | 0.638 |

#### Table S17. Temporal agreement across 5-year periods and split-half reliability of the SFJ share (post hoc)

**Post hoc analysis** (not in the pre-specified analysis plan; Supplementary Text S3, Section 6). ICC is the intraclass correlation of the 15 major countries (targets) across the six 5-year pools (raters), computed on log shares with the Haldane–Anscombe correction and on competition ranks; ICC(2,1) measures absolute agreement and ICC(3,1) consistency. The log transformation compresses but does not remove differences in country size, so a high ICC or split-half correlation reflects the persistence of country differences over time or across lineages and is not a size-independent measurement property. Split-half: the lineages of each specialty were divided into two non-empty subsets (every partition when there were at most 200, otherwise 200 random partitions; one partition for specialties with two lineages), the 1996–2025 shares of the 15 major countries were computed in each half, and the Spearman correlation between halves was corrected by the Spearman–Brown formula. For the pooled row one partition per specialty was drawn in each of 200 replicates and the shares were pooled over the 24 specialties. In the pooled replicates the median overlap of the top five countries was 0.80 (minimum 0.60) and the largest rank difference of any country was 4.

| Specialty | ICC(2,1), log share | ICC(3,1), log share | ICC(2,1), ranks | Cells with fewer than 10 articles (of 90) | Lineages | Splits | Split-half Spearman ρ, median (min–max) | Spearman–Brown, median |
|---|---|---|---|---|---|---|---|---|
| Allergy, immunology & rheumatology | 0.74 | 0.73 | 0.83 | 1 | 4 | 7 | 0.82 (0.50–0.98) | 0.90 |
| Anesthesiology | 0.67 | 0.69 | 0.76 | 1 | 2 | 1 | 0.76 (0.76–0.76) | 0.87 |
| Cardiology | 0.68 | 0.69 | 0.71 | 2 | 3 | 3 | 0.84 (0.61–0.87) | 0.91 |
| Dermatology | 0.73 | 0.72 | 0.77 | 1 | 3 | 3 | 0.71 (0.49–0.75) | 0.83 |
| Diabetes & endocrinology | 0.71 | 0.71 | 0.77 | 1 | 4 | 7 | 0.75 (0.61–0.96) | 0.86 |
| Diagnostic radiology | 0.82 | 0.82 | 0.83 | 3 | 3 | 3 | 0.82 (0.69–0.92) | 0.90 |
| Emergency medicine | 0.73 | 0.84 | 0.76 | 42 | 2 | 1 | 0.70 (0.70–0.70) | 0.82 |
| Gastroenterology & hepatology | 0.69 | 0.68 | 0.80 | 1 | 6 | 31 | 0.89 (0.71–0.95) | 0.94 |
| Hematology | 0.84 | 0.84 | 0.86 | 1 | 2 | 1 | 0.86 (0.86–0.86) | 0.92 |
| Infectious diseases | 0.80 | 0.81 | 0.78 | 2 | 3 | 3 | 0.65 (0.38–0.82) | 0.79 |
| Nephrology | 0.78 | 0.77 | 0.82 | 1 | 3 | 3 | 0.97 (0.92–0.97) | 0.99 |
| Neurology | 0.82 | 0.83 | 0.84 | 1 | 3 | 3 | 0.90 (0.90–0.93) | 0.95 |
| Neurosurgery | 0.87 | 0.87 | 0.81 | 0 | 3 | 3 | 0.89 (0.73–0.92) | 0.94 |
| Nuclear medicine | 0.70 | 0.70 | 0.77 | 2 | 2 | 1 | 0.70 (0.70–0.70) | 0.82 |
| Obstetrics & gynecology | 0.84 | 0.84 | 0.79 | 2 | 3 | 3 | 0.84 (0.72–0.91) | 0.91 |
| Medical oncology | 0.72 | 0.72 | 0.88 | 3 | 2 | 1 | 0.80 (0.80–0.80) | 0.89 |
| Ophthalmology | 0.80 | 0.81 | 0.75 | 10 | 2 | 1 | 0.77 (0.77–0.77) | 0.87 |
| Orthopaedics | 0.81 | 0.81 | 0.78 | 1 | 4 | 7 | 0.84 (0.79–0.93) | 0.91 |
| Pediatrics | 0.93 | 0.94 | 0.89 | 14 | 2 | 1 | 0.91 (0.91–0.91) | 0.95 |
| Psychiatry | 0.83 | 0.84 | 0.77 | 8 | 3 | 3 | 0.77 (0.72–0.90) | 0.87 |
| Radiation oncology | 0.82 | 0.82 | 0.82 | 0 | 2 | 1 | 0.70 (0.70–0.70) | 0.82 |
| Respiratory medicine | 0.79 | 0.78 | 0.80 | 0 | 4 | 7 | 0.82 (0.75–0.95) | 0.90 |
| General & GI surgery | 0.70 | 0.72 | 0.82 | 3 | 2 | 1 | 0.56 (0.56–0.56) | 0.72 |
| Urology | 0.79 | 0.78 | 0.80 | 3 | 2 | 1 | 0.80 (0.80–0.80) | 0.89 |
| 24 specialties pooled | 0.76 | 0.76 | 0.81 | 0 | 69 | 200 | 0.97 (0.93–1.00) | 0.99 |

### Table S18. Sensitivity to the recent publication window and to the indexing status of the 2024–2025 records (post hoc)

**Post hoc analysis** (not in the pre-specified analysis plan; Supplementary Text S3, Section 6). Records for 2022–2025 were retrieved on October 4, 2026, and more than half of those for 2021 in April or May 2026 (Section 3.3). MEDLINE status is the value in the PubMed record at retrieval. The comparison of 2024–2025 with 2021–2023 mixes true change over time with differences in indexing completeness, and the MEDLINE-status restriction does not measure how the same records will change once their indexing is complete.

**(A) Records of the main basket by year.** Proportions in the last six columns are among the original articles of the main analysis.

| Year | Records retrieved (17 types excluded) | With abstract, % | Original articles (main analysis) | MEDLINE status MEDLINE, % | In process or publisher-supplied, % | PubMed-not-MEDLINE, % | RCT, % | Multicenter, % | Country unresolved, % |
|---|---|---|---|---|---|---|---|---|---|
| 2016 | 18,660 | 92.2 | 17,204 | 98.4 | 0.2 | 1.3 | 10.6 | 11.0 | 0.9 |
| 2017 | 17,926 | 91.0 | 16,314 | 99.5 | 0.2 | 0.3 | 10.5 | 12.2 | 0.9 |
| 2018 | 18,051 | 89.8 | 16,201 | 98.7 | 0.5 | 0.8 | 10.1 | 12.6 | 1.2 |
| 2019 | 17,814 | 90.2 | 16,074 | 95.2 | 0.1 | 4.7 | 10.1 | 12.2 | 1.2 |
| 2020 | 19,353 | 87.5 | 16,926 | 95.2 | 0.4 | 4.4 | 9.2 | 12.0 | 1.4 |
| 2021 | 20,549 | 87.8 | 18,035 | 95.6 | 0.6 | 3.8 | 8.5 | 10.8 | 1.4 |
| 2022 | 19,975 | 80.3 | 16,044 | 95.7 | 0.4 | 3.9 | 8.5 | 7.9 | 1.1 |
| 2023 | 20,139 | 77.7 | 15,642 | 98.8 | 0.6 | 0.7 | 8.7 | 8.0 | 0.7 |
| 2024 | 18,332 | 77.3 | 14,179 | 98.5 | 0.9 | 0.6 | 10.0 | 13.2 | 0.7 |
| 2025 | 21,921 | 65.4 | 14,328 | 96.2 | 3.7 | 0.04 | 10.8 | 16.6 | 0.7 |

**(B) Shares of the 15 major countries, 24 specialties pooled, 2024–2025 against 2021–2023.** Change is the ratio of the two shares minus 1 with a Katz 95% CI; the last column repeats the change using only records whose MEDLINE status was MEDLINE.

| Country | Share 2021–2023, % | Share 2024–2025, % | Change, % (95% CI) | Classification | MEDLINE-status records only: change, % (95% CI) |
|---|---|---|---|---|---|
| United States | 38.5 | 36.3 | −6 (−7 to −4) | decrease | −5 (−7 to −3) |
| United Kingdom | 7.4 | 6.7 | −10 (−14 to −5) | decrease | −10 (−15 to −5) |
| Germany | 5.2 | 5.3 | 2 (−4 to 8) | no clear change | 2 (−4 to 9) |
| Japan | 3.2 | 2.9 | −8 (−15 to 0.02) | no clear change | −6 (−13 to 3) |
| France | 4.2 | 4.0 | −4 (−11 to 3) | no clear change | −6 (−13 to 1) |
| Netherlands | 4.0 | 4.0 | 0.3 (−7 to 8) | no clear change | −1 (−8 to 7) |
| Italy | 2.9 | 3.1 | 6 (−2 to 15) | no clear change | 6 (−3 to 15) |
| Canada | 3.6 | 3.6 | −2 (−10 to 5) | no clear change | −2 (−9 to 6) |
| China | 8.7 | 11.4 | 31 (26 to 37) | increase | 30 (24 to 36) |
| Australia | 2.5 | 2.7 | 10 (1 to 20) | increase | 9 (−0.01 to 20) |
| South Korea | 2.7 | 2.8 | 2 (−7 to 11) | no clear change | 2 (−6 to 11) |
| Spain | 1.9 | 1.9 | −1 (−11 to 10) | no clear change | −1 (−11 to 10) |
| Sweden | 1.7 | 1.7 | 4 (−7 to 16) | no clear change | 4 (−7 to 17) |
| Switzerland | 1.8 | 1.8 | 2 (−8 to 14) | no clear change | −0.2 (−11 to 11) |
| Denmark | 1.7 | 2.1 | 22 (10 to 35) | increase | 21 (9 to 35) |

**(C) Classification of the 30-year change when the recent window 2021–2025 is replaced by 2021–2023.**

| Level | Cells | Classification changed | Of which not sparse | Sign of the point estimate changed |
|---|---|---|---|---|
| 24 specialties x 15 countries | 360 | 39 | 36 | 29 |
| 24 specialties pooled, 15 countries | 15 | 0 | 0 | 0 |

**(D) Cells whose classification changed.** Blank cells in the Sparse column denote No.

| Specialty | Country | Relative change to 2021–2025, % | Classification (2021–2025) | Relative change to 2021–2023, % | Classification (2021–2023) | Sparse |
|---|---|---|---|---|---|---|
| Cardiology | Netherlands | −22 | decrease | −10 | no clear change | |
| Cardiology | Canada | 10 | no clear change | 31 | increase | |
| Cardiology | Switzerland | 41 | increase | 34 | no clear change | |
| Dermatology | Sweden | −40 | decrease | −26 | no clear change | |
| Diabetes & endocrinology | Sweden | −20 | decrease | −18 | no clear change | |
| Diagnostic radiology | France | 11 | no clear change | 24 | increase | |
| Diagnostic radiology | Canada | −27 | decrease | −23 | no clear change | |
| Diagnostic radiology | Sweden | −26 | no clear change | −42 | decrease | |
| Emergency medicine | United Kingdom | −20 | decrease | −17 | no clear change | |
| Gastroenterology & hepatology | Canada | −28 | decrease | −22 | no clear change | |
| Hematology | Canada | −23 | decrease | −24 | no clear change | |
| Hematology | Sweden | −33 | decrease | −26 | no clear change | |
| Infectious diseases | Canada | −18 | no clear change | −21 | decrease | |
| Nephrology | Australia | 40 | increase | 35 | no clear change | |
| Nephrology | Sweden | −34 | decrease | −31 | no clear change | |
| Neurology | United Kingdom | −15 | decrease | −11 | no clear change | |

| Specialty | Country | Relative change to 2021–2025, % | Classification (2021–2025) | Relative change to 2021–2023, % | Classification (2021–2023) | Sparse |
| --- | --- | --- | --- | --- | --- | --- |
| Neurosurgery | Canada | −24 | decrease | −20 | no clear change | |
| Neurosurgery | Sweden | −20 | no clear change | −33 | decrease | |
| Nuclear medicine | Canada | −30 | no clear change | −44 | decrease | |
| Nuclear medicine | Spain | −52 | decrease | −36 | no clear change | |
| Nuclear medicine | Sweden | −34 | decrease | −18 | no clear change | |
| Obstetrics & gynecology | Spain | 106 | increase | 76 | no clear change | |
| Obstetrics & gynecology | Denmark | 86 | increase | 60 | no clear change | |
| Medical oncology | Australia | 71 | increase | 53 | no clear change | |
| Medical oncology | Spain | 69 | increase | 50 | no clear change | |
| Medical oncology | Switzerland | −42 | decrease | −32 | no clear change | |
| Ophthalmology | Japan | −38 | decrease | −24 | no clear change | |
| Ophthalmology | Canada | −40 | decrease | −38 | no clear change | |
| Orthopaedics | France | 47 | increase | 13 | no clear change | |
| Orthopaedics | Australia | 41 | increase | 27 | no clear change | |
| Pediatrics | Italy | −47 | decrease | −44 | no clear change | |
| Pediatrics | China | 394 | increase | 244 | no clear change | yes |
| Pediatrics | Denmark | −66 | decrease | −46 | no clear change | yes |
| Psychiatry | Australia | 89 | increase | 60 | no clear change | |
| Psychiatry | Sweden | 86 | increase | 58 | no clear change | |
| Radiation oncology | France | −18 | no clear change | −32 | decrease | |
| Respiratory medicine | Spain | −29 | decrease | −25 | no clear change | |
| General & GI surgery | Italy | 82 | increase | 52 | no clear change | |
| General & GI surgery | Denmark | −26 | no clear change | −60 | decrease | yes |

#### Table S19. Sensitivity to the five general medical journals (post hoc)

**Post hoc analysis** (not in the pre-specified analysis plan; Supplementary Text S3, Section 6). The five general medical journals are outside the SFJ basket (Section 3.2). Their records were retrieved on October 9, 2026 with the same query as the main analysis and processed with the same parsing and country-assignment pipeline. Original articles are records with an abstract, as in the main analysis; because abstract coverage in these journals is uneven in earlier years, counts are sensitive to this definition. The journals were added as a 25th specialty (general medicine) and the pooled results of the 15 major countries were recomputed.

**(A) The five journals.** Home region is the country of the society or publisher that issues the journal (United States or United Kingdom); legal ownership was not examined.

| Journal | Home region | Records retrieved (17 types excluded) | With abstract (original articles) | With abstract, % | Country assigned, % | Original articles 1996–2000 | Original articles 2021–2025 | Share of the home country, 1996–2025, % |
| --- | --- | --- | --- | --- | --- | --- | --- | --- |
| Annals of Internal Medicine | US | 6,883 | 3,596 | 52.2 | 90.1 | 730 | 745 | 70.2 |
| BMJ | UK | 27,272 | 5,892 | 21.6 | 96.6 | 1099 | 814 | 46.6 |
| JAMA | US | 18,459 | 6,557 | 35.5 | 99.1 | 1428 | 884 | 71.8 |
| Lancet | UK | 14,465 | 6,594 | 45.6 | 94.4 | 1412 | 879 | 30.1 |
| New England Journal of Medicine | US | 11,382 | 6,388 | 56.1 | 96.2 | 1107 | 1024 | 55.3 |

**(B) Shares of the 15 major countries within the five journals pooled, and the ratio to the pooled SFJ share (Katz 95% CI; the article sets are disjoint).**

| Country | Share 1996–2000, % | Share 2021–2025, % | Relative change, % (95% CI) | Classification | Share 1996–2025, % | Ratio to the pooled SFJ share, 1996–2025 (95% CI) | Same classification as the pooled SFJ share |
| --- | --- | --- | --- | --- | --- | --- | --- |
| United States | 48.5 | 42.2 | −13 (−17 to −9) | decrease | 45.1 | 1.18 (1.17 to 1.20) | yes |
| United Kingdom | 21.4 | 15.8 | −26 (−32 to −19) | decrease | 19.0 | 2.21 (2.15 to 2.27) | yes |
| Germany | 2.1 | 1.9 | −9 (−31 to 21) | no clear change | 2.3 | 0.37 (0.34 to 0.40) | no |
| Japan | 1.1 | 0.8 | −29 (−53 to 10) | no clear change | 0.8 | 0.16 (0.14 to 0.18) | no |
| France | 2.7 | 3.2 | 18 (−7 to 48) | no clear change | 3.0 | 0.68 (0.63 to 0.72) | no |
| Netherlands | 3.2 | 2.5 | −22 (−39 to −1) | decrease | 3.5 | 0.79 (0.74 to 0.84) | no |
| Italy | 2.6 | 1.3 | −48 (−61 to −29) | decrease | 1.8 | 0.44 (0.40 to 0.48) | yes |
| Canada | 3.7 | 6.2 | 65 (38 to 97) | increase | 4.9 | 1.28 (1.22 to 1.35) | no |
| China | 0.1 | 5.5 | 3766 (1813 to 7712) | increase | 1.6 | 0.56 (0.51 to 0.61) | yes |
| Australia | 1.8 | 3.2 | 77 (37 to 129) | increase | 2.8 | 1.14 (1.07 to 1.23) | yes |
| South Korea | 0.02 | 0.8 | 4637 (550 to 34439) | increase | 0.3 | 0.15 (0.12 to 0.19) | yes |
| Spain | 0.7 | 1.3 | 86 (23 to 179) | increase | 0.9 | 0.44 (0.39 to 0.50) | no |
| Sweden | 1.7 | 1.5 | −10 (−35 to 23) | no clear change | 1.8 | 0.92 (0.84 to 1.01) | no |
| Switzerland | 1.2 | 1.6 | 32 (−6 to 84) | no clear change | 1.6 | 0.95 (0.86 to 1.04) | no |
| Denmark | 1.6 | 2.1 | 30 (−2 to 73) | no clear change | 1.9 | 1.35 (1.24 to 1.48) | no |

**(C) Pooled relative change 1996–2000 to 2021–2025 with 24 specialties (main analysis) and with the general medical journals added as a 25th specialty.** Blank cells in the Changed column denote No.

| Country | 24 specialties: relative change, % (95% CI) | 24: classification | 25 specialties: relative change, % (95% CI) | 25: classification | Changed | Rank 1996–2025, 24 → 25 |
| --- | --- | --- | --- | --- | --- | --- |
| United States | −4 (−5 to −3) | decrease | −5 (−6 to −3) | decrease | | 1 → 1 |
| United Kingdom | −30 (−32 to −27) | decrease | −30 (−32 to −27) | decrease | | 2 → 2 |
| Germany | −18 (−21 to −14) | decrease | −17 (−20 to −14) | decrease | | 3 → 3 |
| Japan | −59 (−61 to −57) | decrease | −58 (−60 to −56) | decrease | | 4 → 4 |
| France | −14 (−17 to −10) | decrease | −12 (−16 to −9) | decrease | | 5 → 5 |
| Netherlands | 4 (−1 to 9) | no clear change | 3 (−1 to 8) | no clear change | | 6 → 6 |
| Italy | −38 (−41 to −35) | decrease | −38 (−41 to −35) | decrease | | 7 → 7 |
| Canada | −6 (−11 to −2) | decrease | −3 (−7 to 2) | no clear change | yes | 8 → 8 |
| China | 7480 (6231 to 8976) | increase | 7262 (6083 to 8664) | increase | | 9 → 9 |
| Australia | 31 (23 to 40) | increase | 34 (26 to 42) | increase | | 10 → 10 |
| South Korea | 361 (320 to 406) | increase | 370 (329 to 416) | increase | | 11 → 13 |
| Spain | −1 (−8 to 6) | no clear change | 1 (−6 to 8) | no clear change | | 12 → 11 |
| Sweden | −27 (−31 to −21) | decrease | −26 (−31 to −21) | decrease | | 13 → 12 |
| Switzerland | 29 (19 to 39) | increase | 29 (20 to 39) | increase | | 14 → 14 |
| Denmark | 64 (51 to 77) | increase | 61 (49 to 74) | increase | | 15 → 15 |

**(D) Rank agreement.**

| **Comparison** | **Period** | **Countries** | **Spearman ρ (95% CI)** | **Top-5 overlap** |
| --- | --- | --- | --- | --- |
| GM basket vs 24 specialties pooled | 1996–2000 | major15 | 0.74 (0.37 to 0.91) | 0.4 |
| 24 vs 25 specialties pooled | 1996–2000 | major15 | 1.00 (0.99 to 1.00) | 1.0 |
| GM basket vs 24 specialties pooled | 2021–2025 | major15 | 0.61 (0.15 to 0.86) | 0.6 |
| 24 vs 25 specialties pooled | 2021–2025 | major15 | 1.00 | 1.0 |
| GM basket vs 24 specialties pooled | 1996–2025 | major15 | 0.56 (0.06 to 0.83) | 0.6 |
| 24 vs 25 specialties pooled | 1996–2025 | major15 | 0.99 (0.97 to 1.00) | 1.0 |
| GM basket vs 24 specialties pooled | 1996–2025 | all countries with ≥50 articles in both baskets (n = 27) | 0.78 (0.57 to 0.90) | |

#### Table S20. Citation comparison in the JIF-top basket and in the union of the society and JIF-top journals (post hoc)

**Post hoc analysis** (not in the pre-specified analysis plan; Supplementary Text S3, Section 6). iCite values for the 70 newly retrieved JIF-top journals (Supplementary Text S5, Section 4) were retrieved on October 9, 2026 (RCR available for 100% of articles published up to 2021). Definitions follow Section 3.7: articles with an abstract published in 1996–2021, top-RCR articles (the top tenth by RCR within specialty and year of each article set, fractional ties), the leave-one-out journal-year mean RCR as the journal metric, and within-specialty deciles. The union counts each article once per specialty (specialty × PMID units). In (B) and (E), the journal groups are defined by journal membership, not by set algebra on PMIDs. Articles of journals in both baskets are counted on the SFJ side (lineages, including predecessor and consolidated titles), whereas the JIF-top basket in (A) counts current titles only; the two JIF-top groups of (B) therefore sum to more than the JIF-top basket of (A) (521,399 against 508,227 articles).

**(A) Journal-level gradient in the three article sets.**

| Article set | Articles | Journal units (lineages for the SFJ basket, current titles for the JIF-top basket) | Top-RCR proportion, lowest decile, % | Highest decile, % | Risk ratio, highest vs lowest (95% CI) | $\eta^2$, journal-year | $\eta^2$, journal | AUC of the journal metric | SD of journal-year mean RCR |
|---|---|---|---|---|---|---|---|---|---|
| SFJ basket (society journals) | 499,966 | 69 | 4.5 | 14.5 | 3.20 (3.06 to 3.35) | 0.026 | 0.019 | 0.596 | 1.23 |
| JIF-top basket | 508,227 | 117 | 3.6 | 16.6 | 4.61 (4.39 to 4.84) | 0.036 | 0.027 | 0.601 | 2.02 |
| Union of SFJ and JIF-top journals | 680,784 | 140 | 2.7 | 18.2 | 6.69 (6.38 to 7.02) | 0.042 | 0.033 | 0.621 | 1.87 |

**(B) Articles of the union by journal group (24 specialties pooled).**

| Journal group | Articles | Share of the union, % | Share of the top-RCR articles, % | Top-RCR proportion, % (95% CI) | Median RCR |
|---|---|---|---|---|---|
| Society journals not in the JIF-top basket | 159,385 | 23.4 | 17.8 | 7.6 (7.5 to 7.8) | 1.53 |
| Journals in both baskets | 340,581 | 50.0 | 59.4 | 11.9 (11.8 to 12.0) | 1.83 |
| JIF-top journals not in the SFJ basket | 180,818 | 26.6 | 22.8 | 8.6 (8.5 to 8.8) | 1.36 |

**(C) Ratio of the top-RCR share to the all-article share of the 15 major countries, 1996–2021, 24 specialties pooled.** Approximate 95% CIs by the delta method with fractional weights treated as counts, as in Table S12.

| Country | SFJ basket (95% CI) | JIF-top basket (95% CI) | Union (95% CI) | All-article share, JIF-top basket, % | Top-RCR share, JIF-top basket, % |
|---|---|---|---|---|---|
| United States | 1.20 (1.19 to 1.21) | 1.16 (1.15 to 1.17) | 1.20 (1.19 to 1.20) | 38.7 | 44.9 |
| United Kingdom | 0.92 (0.89 to 0.94) | 1.02 (0.99 to 1.05) | 0.98 (0.95 to 1.00) | 7.5 | 7.7 |
| Germany | 0.92 (0.89 to 0.95) | 0.99 (0.96 to 1.02) | 0.95 (0.92 to 0.97) | 6.4 | 6.3 |
| Japan | 0.58 (0.55 to 0.61) | 0.57 (0.55 to 0.60) | 0.57 (0.55 to 0.59) | 5.5 | 3.1 |
| France | 1.03 (0.99 to 1.07) | 1.05 (1.01 to 1.09) | 1.04 (1.00 to 1.07) | 4.3 | 4.5 |
| Netherlands | 0.92 (0.88 to 0.96) | 0.98 (0.95 to 1.02) | 0.97 (0.94 to 1.00) | 4.2 | 4.2 |
| Italy | 0.90 (0.86 to 0.94) | 0.94 (0.90 to 0.98) | 0.91 (0.88 to 0.94) | 4.1 | 3.8 |
| Canada | 1.04 (1.00 to 1.08) | 0.99 (0.95 to 1.03) | 1.02 (0.98 to 1.06) | 4.0 | 3.9 |
| China | 0.90 (0.85 to 0.96) | 0.80 (0.75 to 0.85) | 0.81 (0.77 to 0.85) | 2.6 | 2.1 |
| Australia | 1.06 (1.01 to 1.12) | 1.08 (1.03 to 1.14) | 1.07 (1.02 to 1.12) | 2.5 | 2.7 |
| South Korea | 0.69 (0.64 to 0.74) | 0.69 (0.64 to 0.74) | 0.67 (0.63 to 0.71) | 2.0 | 1.3 |
| Spain | 0.86 (0.80 to 0.91) | 0.88 (0.82 to 0.93) | 0.87 (0.82 to 0.92) | 2.0 | 1.8 |
| Sweden | 0.90 (0.84 to 0.95) | 0.88 (0.83 to 0.94) | 0.92 (0.87 to 0.97) | 1.9 | 1.7 |
| Switzerland | 1.01 (0.95 to 1.08) | 1.07 (1.00 to 1.14) | 1.09 (1.03 to 1.15) | 1.5 | 1.6 |
| Denmark | 1.01 (0.94 to 1.08) | 1.11 (1.03 to 1.19) | 1.02 (0.96 to 1.08) | 1.3 | 1.4 |

**(D) Agreement between baskets.**

| Quantity | Value |
|---|---|
| Spearman $\rho$ across the 15 major countries, ratio (top-RCR share / all-article share): SFJ vs JIF-top | 0.89 |
| Spearman $\rho$ across the 15 major countries, all-article share: SFJ vs JIF-top | 0.99 |
| Spearman $\rho$ across the 15 major countries, top-RCR share: SFJ vs JIF-top | 1.00 |
| JIF-top basket: pooled Spearman $\rho$ of SFJ-type share vs top-RCR share over country × specialty cells (1996–2021) | 0.92 |
| JIF-top basket: median within-specialty Spearman $\rho$ (15 major countries, 1996–2021) | 0.89 |

**(E) The union by specialty.**

| Specialty | Articles | Journal units | Society only / both / JIF-top only | Lowest decile, % | Highest decile, % | Risk ratio | $\eta^2$, journal-year | AUC |
|---|---|---|---|---|---|---|---|---|
| Allergy, immunology & rheumatology | 27,098 | 5 | 0 / 26,990 / 108 | 3.0 | 14.3 | 4.85 | 0.024 | 0.615 |
| Anesthesiology | 18,194 | 5 | 0 / 10,684 / 7,510 | 1.5 | 15.3 | 9.96 | 0.043 | 0.653 |
| Cardiology | 35,940 | 5 | 0 / 28,910 / 7,030 | 3.3 | 11.9 | 3.58 | 0.022 | 0.602 |
| Dermatology | 20,814 | 5 | 0 / 16,588 / 4,226 | 4.8 | 16.3 | 3.39 | 0.020 | 0.591 |
| Diabetes & endocrinology | 43,675 | 8 | 27,017 / 8,688 / 7,970 | 1.4 | 30.3 | 22.40 | 0.096 | 0.731 |
| Diagnostic radiology | 35,425 | 7 | 18,010 / 9,596 / 7,819 | 4.0 | 13.5 | 3.36 | 0.043 | 0.652 |
| Emergency medicine | 15,436 | 6 | 2,894 / 2,712 / 9,830 | 3.2 | 20.1 | 6.34 | 0.036 | 0.630 |
| Gastroenterology & hepatology | 33,175 | 8 | 15,747 / 16,990 / 438 | 3.3 | 17.0 | 5.18 | 0.034 | 0.639 |

| Specialty | Articles | Journal units | Society only / both / JIF-top only | Lowest decile, % | Highest decile, % | Risk ratio | $\eta^2$, journal-year | AUC |
|---|---|---|---|---|---|---|---|---|
| Hematology | 41,291 | 6 | 7,801 / 23,900 / 9,590 | 2.2 | 14.4 | 6.55 | 0.032 | 0.633 |
| Infectious diseases | 31,584 | 7 | 23,978 / 4,078 / 3,528 | 3.1 | 21.8 | 6.97 | 0.063 | 0.670 |
| Nephrology | 28,552 | 5 | 0 / 21,727 / 6,825 | 4.6 | 16.0 | 3.45 | 0.025 | 0.610 |
| Neurology | 27,543 | 7 | 17,176 / 5,447 / 4,920 | 4.9 | 22.3 | 4.51 | 0.053 | 0.635 |
| Neurosurgery | 29,210 | 5 | 3,993 / 19,004 / 6,213 | 2.1 | 14.2 | 6.92 | 0.022 | 0.586 |
| Nuclear medicine | 27,194 | 5 | 0 / 11,382 / 15,812 | 1.5 | 19.2 | 13.05 | 0.040 | 0.665 |
| Obstetrics & gynecology | 46,214 | 7 | 11,635 / 10,409 / 24,170 | 1.4 | 14.5 | 10.16 | 0.020 | 0.595 |
| Medical oncology | 22,556 | 5 | 0 / 17,056 / 5,500 | 1.0 | 21.9 | 22.40 | 0.066 | 0.678 |
| Ophthalmology | 29,428 | 6 | 3,924 / 6,445 / 19,059 | 2.7 | 25.0 | 9.33 | 0.069 | 0.703 |
| Orthopaedics | 39,587 | 8 | 17,195 / 6,028 / 16,364 | 2.0 | 18.6 | 9.22 | 0.050 | 0.675 |
| Pediatrics | 20,409 | 6 | 3,714 / 12,123 / 4,572 | 0.9 | 18.7 | 20.10 | 0.035 | 0.617 |
| Psychiatry | 16,721 | 6 | 3,014 / 9,582 / 4,125 | 4.3 | 18.6 | 4.33 | 0.041 | 0.643 |
| Radiation oncology | 22,789 | 5 | 0 / 18,250 / 4,539 | 3.7 | 8.6 | 2.33 | 0.015 | 0.557 |
| Respiratory medicine | 30,021 | 6 | 3,287 / 23,624 / 3,110 | 3.9 | 19.8 | 5.12 | 0.048 | 0.643 |
| General & GI surgery | 16,356 | 5 | 0 / 10,780 / 5,576 | 0.7 | 19.1 | 26.07 | 0.072 | 0.729 |
| Urology | 21,572 | 5 | 0 / 19,588 / 1,984 | 2.7 | 25.8 | 9.60 | 0.047 | 0.657 |

#### Table S21. Dependence of the basket total and of national shares on the definition of an original article (post hoc)

**Post hoc analysis** (not in the pre-specified analysis plan; Supplementary Text S3, Section 6). The main analysis requires an abstract. Records without an abstract that passed the publication-type exclusions were classified by a rule that reads only the title and bibliographic fields. Non-research: the title matches a pattern for replies, corrections, images, quizzes, obituaries, announcements, society notices, and similar items. Research-like: no such pattern, and the record carries a study-design publication type, a research-support publication type, or a grant, or has at least three authors together with at least three pages or at least 10 cited references. Undetermined: all other records. The rule is an approximation and was not used in the main analysis. Panels (A), (B), (C), and (G) count all records whether or not a country was assigned. In (D), the first column counts all records of 1996–2025 and the two period columns count articles assigned to a country. In (E) and (F), totals are articles assigned to a country. Changes compare 1996–2000 with 2021–2025. Of the 1,435 records without an abstract assigned to Japan in 2021–2025, 921 (64%) were in Endoscopy, which publishes many case videos, so the smaller decline of Japan under definitions retaining undetermined records arises mainly from this journal (Japan's pooled relative change was −59% under the main definition, −46% with all records, and −58% with all records excluding abstractless records in Endoscopy).

**(A) Records with and without an abstract by period (all records of the main basket after the publication-type exclusions).**

| Period | Records | With an abstract | With an abstract, % | Without an abstract |
|---|---|---|---|---|
| 1996–2000 | 101,730 | 94,656 | 93.0 | 7,074 |
| 2001–2005 | 109,111 | 104,092 | 95.4 | 5,019 |
| 2006–2010 | 108,170 | 103,511 | 95.7 | 4,659 |
| 2011–2015 | 102,024 | 96,953 | 95.0 | 5,071 |
| 2016–2020 | 91,804 | 82,719 | 90.1 | 9,085 |
| 2021–2025 | 100,916 | 78,228 | 77.5 | 22,688 |

**(B) Characteristics of records with and without an abstract.**

| Record set | Records | Median page span | Two pages or fewer, % | Median number of authors | Single author, % | No affiliation, % | Research-support publication type, % | Study-design publication type, % |
|---|---|---|---|---|---|---|---|---|
| no abstract 1996–2000 | 7,074 | 2 | 48.7 | 2 | 42.2 | 24.9 | 10.2 | 8.2 |
| with abstract 1996–2000 | 94,656 | 6 | 1.5 | 5 | 1.9 | 0.7 | 56.5 | 29.9 |
| no abstract 2001–2005 | 5,019 | 2 | 48.2 | 2 | 40.5 | 24.1 | 12.8 | 9.1 |
| with abstract 2001–2005 | 104,092 | 7 | 1.1 | 6 | 1.4 | 0.4 | 60.3 | 34.6 |
| no abstract 2006–2010 | 4,659 | 3 | 49.1 | 2 | 41.0 | 22.1 | 14.5 | 6.4 |
| with abstract 2006–2010 | 103,511 | 7 | 0.6 | 7 | 1.0 | 0.4 | 64.0 | 33.6 |
| no abstract 2011–2015 | 5,071 | 2 | 50.4 | 2 | 41.8 | 29.0 | 12.3 | 3.4 |
| with abstract 2011–2015 | 96,953 | 8 | 0.7 | 8 | 0.9 | 2.1 | 67.7 | 33.1 |
| no abstract 2016–2020 | 9,085 | 2 | 50.3 | 2 | 35.8 | 23.8 | 12.1 | 2.9 |
| with abstract 2016–2020 | 82,719 | 9 | 1.2 | 9 | 0.9 | 1.1 | 49.6 | 31.7 |
| no abstract 2021–2025 | 22,688 | 2 | 54.1 | 3 | 19.2 | 8.7 | 8.6 | 1.7 |
| with abstract 2021–2025 | 78,228 | 9 | 4.8 | 10 | 0.7 | 0.9 | 48.2 | 25.3 |

**(C) Rule-based classes of the records without an abstract.**

| Period | Records without an abstract | Research-like | Research-like, % | Non-research | Non-research, % | Undetermined | Undetermined, % |
|---|---|---|---|---|---|---|---|
| 1996–2000 | 7,074 | 2,185 | 30.9 | 386 | 5.5 | 4,503 | 63.7 |
| 2001–2005 | 5,019 | 1,775 | 35.4 | 142 | 2.8 | 3,102 | 61.8 |
| 2006–2010 | 4,659 | 1,563 | 33.5 | 172 | 3.7 | 2,924 | 62.8 |
| 2011–2015 | 5,071 | 1,662 | 32.8 | 223 | 4.4 | 3,186 | 62.8 |
| 2016–2020 | 9,085 | 2,942 | 32.4 | 427 | 4.7 | 5,716 | 62.9 |
| 2021–2025 | 22,688 | 8,378 | 36.9 | 1,184 | 5.2 | 13,126 | 57.9 |

**(D) Basket total under four definitions of an original article.**

| Definition | Records, 1996–2025 | Country-assigned, 1996–2000 | Country-assigned, 2021–2025 | Change, % |
|---|---|---|---|---|
| Main analysis (abstract required) | 560,159 | 93,974 | 77,493 | −17.5 |
| Abstract or research-like | 578,664 | 95,941 | 85,762 | −10.6 |
| Abstract, research-like, or undetermined | 611,221 | 99,054 | 97,292 | −1.8 |
| All records (scenario s_D0) | 613,755 | 99,284 | 98,210 | −1.1 |

**(E) Relative change in the share and in the article count of the 15 major countries under the four definitions, 24 specialties pooled.**

| Country | Main: share change, % | Main: count change, % | + research-like: share change, % | + research-like: count change, % | + undetermined: share change, % | + undetermined: count change, % | All records: share change, % | All records: count change, % |
|---|---|---|---|---|---|---|---|---|
| United States | −4 | −21 | −3 | −13 | −5 | −6 | −5 | −6 |
| United Kingdom | −30 | −42 | −29 | −36 | −29 | −31 | −29 | −30 |
| Germany | −18 | −32 | −20 | −28 | −24 | −25 | −24 | −25 |
| Japan | −59 | −66 | −57 | −62 | −46 | −47 | −46 | −47 |
| France | −14 | −29 | −15 | −24 | −15 | −17 | −15 | −16 |
| Netherlands | 4 | −14 | 2 | −9 | −5 | −6 | −5 | −6 |
| Italy | −38 | −49 | −37 | −44 | −27 | −29 | −27 | −28 |
| Canada | −6 | −23 | −6 | −16 | −8 | −10 | −8 | −9 |
| China | 7480 | 6151 | 7499 | 6693 | 7720 | 7581 | 7718 | 7633 |

| Country | Main: share change, % | Main: count change, % | + research-like: share change, % | + research-like: count change, % | + undetermined: share change, % | + undetermined: count change, % | All records: share change, % | All records: count change, % |
|---|---|---|---|---|---|---|---|---|
| Australia | 31 | 8 | 31 | 17 | 28 | 26 | 28 | 26 |
| South Korea | 361 | 280 | 333 | 287 | 299 | 292 | 296 | 292 |
| Spain | −1 | −19 | −2 | −13 | 0.5 | −1 | 1 | −0.5 |
| Sweden | −27 | −39 | −30 | −37 | −35 | −36 | −35 | −36 |
| Switzerland | 29 | 6 | 24 | 11 | 18 | 16 | 18 | 17 |
| Denmark | 64 | 35 | 57 | 40 | 44 | 42 | 44 | 43 |

**(F) Change in the basket total by specialty under the four definitions.**

| Specialty | With an abstract, 1996–2000, % | With an abstract, 2021–2025, % | Main: change in total, % | + research-like: change in total, % | + undetermined: change in total, % | All records: change in total, % |
|---|---|---|---|---|---|---|
| Allergy, immunology & rheumatology | 88.7 | 93.9 | 10 | 7 | 3 | 4 |
| Anesthesiology | 97.9 | 71.4 | −59 | −53 | −43 | −43 |
| Cardiology | 96.1 | 51.2 | −59 | −44 | −24 | −25 |
| Dermatology | 91.7 | 42.7 | −30 | 28 | 52 | 52 |
| Diabetes & endocrinology | 97.7 | 98.0 | −10 | −10 | −11 | −11 |
| Diagnostic radiology | 81.4 | 91.0 | 16 | 6 | 6 | 6 |
| Emergency medicine | 75.9 | 59.7 | −4 | 15 | 37 | 37 |
| Gastroenterology & hepatology | 87.5 | 48.8 | −38 | −22 | 13 | 15 |
| Hematology | 99.0 | 83.9 | −51 | −48 | −44 | −44 |
| Infectious diseases | 85.0 | 91.5 | 63 | 62 | 56 | 53 |
| Nephrology | 93.1 | 75.9 | −49 | −41 | −37 | −37 |
| Neurology | 95.2 | 81.9 | 11 | 14 | 27 | 28 |
| Neurosurgery | 98.3 | 88.3 | 135 | 142 | 159 | 162 |
| Nuclear medicine | 97.7 | 83.8 | 21 | 28 | 37 | 37 |
| Obstetrics & gynecology | 97.1 | 83.0 | −41 | −38 | −35 | −33 |
| Medical oncology | 97.9 | 86.0 | −32 | −27 | −24 | −22 |
| Ophthalmology | 95.7 | 67.7 | 21 | 40 | 74 | 72 |
| Orthopaedics | 96.5 | 91.9 | 83 | 85 | 91 | 91 |
| Pediatrics | 85.2 | 66.7 | −9 | −1 | 15 | 15 |
| Psychiatry | 92.3 | 72.7 | −61 | −59 | −53 | −53 |
| Radiation oncology | 99.4 | 98.1 | 10 | 11 | 12 | 12 |
| Respiratory medicine | 95.0 | 85.3 | −59 | −55 | −54 | −54 |
| General & GI surgery | 84.9 | 71.7 | 21 | 39 | 45 | 44 |
| Urology | 96.5 | 70.0 | −72 | −72 | −72 | −66 |

**(G) Check of the rule-based classes by two language models.** A stratified sample of 600 records without an abstract (100 per period, divided equally among the rule-based classes) was classified independently by two large language models (OpenAI gpt-6-astra and Anthropic Claude Opus). Each model received the journal, year, title, publication types, number of pages, number of authors, number of cited references, and numbers of MeSH headings and grants—without author names, affiliations, or the rule-based class—and ran with tools and web access disabled. The categories were a report of original research, a report of a single patient, image, or technique, another item (reply, correction, editorial, review, news, or similar), and cannot tell. Five sampled records belonging to 2026 print issues outside the 1996–2025 study window were excluded, and sampling weights were recomputed from the final stratum sizes (595 evaluated records). The two models agreed on 91.4% of records ($\kappa$ 0.83). Percentages are weighted to the population of records without an abstract. Records judged to be original research by both models were estimated at 16.1% of records without an abstract (19.5% by either model). In the third table, totals refer to all records whether or not a country was assigned, because the estimate of original research records without an abstract cannot be restricted to country-assigned records (totals therefore differ from the country-assigned totals in (D)). The two percentages represent estimates under two decision rules (both models or either model) rather than confidence bounds, and rest on approximately 33 records per stratum.

| Rule-based class | Sampled records | Original research by both models, % | Original research by either model, % | Single case, image, or technique by both models, % | Other item by both models, % |
|---|---|---|---|---|---|
| Research-like | 196 | 36.2 | 40.8 | 8.2 | 47.1 |
| Non-research | 202 | 1.9 | 2.8 | 6.3 | 90.3 |
| Undetermined | 197 | 5.7 | 8.6 | 24.7 | 58.3 |

| Period | Records without an abstract | Original research by both models, estimated % | Original research by either model, estimated % |
|---|---|---|---|
| 1996–2000 | 7,074 | 19.9 | 30.4 |
| 2001–2005 | 5,019 | 17.4 | 28.6 |
| 2006–2010 | 4,659 | 25.1 | 28.4 |
| 2011–2015 | 5,071 | 9.8 | 11.8 |
| 2016–2020 | 9,085 | 10.7 | 13.6 |
| 2021–2025 | 22,688 | 16.3 | 16.3 |

| Definition | Total, 1996–2000 | Total, 2021–2025 | Change, % |
|---|---|---|---|
| Abstract required (all records, assigned or not) | 94,656 | 78,228 | −17.4 |
| Abstract or original research by both models (estimated) | 96,063 | 81,918 | −14.7 |
| Abstract or original research by either model (estimated) | 96,803 | 81,918 | −15.4 |

#### Table S22. Agreement between the SFJ share and the top-RCR share expected from shared article counts (post hoc)

**Post hoc analysis** (not in the pre-specified analysis plan; Supplementary Text S3, Section 6). Because the SFJ share and top-RCR share count the same underlying articles, they correlate through differences in country volume alone. To obtain the values expected when top-RCR status is independent of country, the primary top-RCR weights were randomly permuted among country-assigned articles within each specialty and publication year (1996–2021), and the statistics of Section 3.7 were recomputed across 1,000 replicates.

**(A) Spearman correlation between the SFJ share and the top-RCR share over the 360 country-specialty pairs.**

| Articles | Country-specialty pairs | Observed $\rho$ | Permutation mean | 2.5th to 97.5th percentile | Minimum to maximum | Replicates |
| --- | --- | --- | --- | --- | --- | --- |
| 495,312 | 360 | 0.934 | 0.987 | 0.984 to 0.989 | 0.982 to 0.991 | 1,000 |

**(B) Ratio of the top-RCR share to the SFJ share of the 15 major countries, 24 specialties pooled.**

| Country | Observed ratio | Permutation mean | 2.5th to 97.5th percentile | Observed ratio outside the range |
| --- | --- | --- | --- | --- |
| United States | 1.20 | 1.00 | 0.99 to 1.01 | yes |
| United Kingdom | 0.92 | 1.00 | 0.98 to 1.02 | yes |
| Germany | 0.92 | 1.00 | 0.97 to 1.03 | yes |
| Japan | 0.58 | 1.00 | 0.97 to 1.04 | yes |
| France | 1.03 | 1.00 | 0.96 to 1.04 | no |
| Netherlands | 0.92 | 1.00 | 0.96 to 1.04 | yes |
| Italy | 0.90 | 1.00 | 0.96 to 1.04 | yes |
| Canada | 1.04 | 1.00 | 0.96 to 1.04 | no |
| China | 0.90 | 1.00 | 0.95 to 1.06 | yes |
| Australia | 1.06 | 1.00 | 0.95 to 1.05 | yes |
| South Korea | 0.69 | 1.00 | 0.94 to 1.06 | yes |
| Spain | 0.86 | 1.00 | 0.94 to 1.07 | yes |
| Sweden | 0.90 | 1.00 | 0.94 to 1.06 | yes |
| Switzerland | 1.01 | 1.00 | 0.94 to 1.06 | no |
| Denmark | 1.01 | 1.00 | 0.93 to 1.08 | no |

#### Table S23. Pooled shares of the 15 major countries by counting method, 2015–2025 (post hoc)

**Post hoc analysis** (not in the pre-specified analysis plan; Supplementary Text S3, Section 6). Shares for the 24 specialties pooled on the common set of 160,792 articles of Section 3.6. Because PubMed records before 2014 usually carry an affiliation for the first author only (Table S3), the comparison was restricted to 2015–2025 articles in journal-years where at least 80% of last authors had an affiliation, excluding records in which an identical multi-institution affiliation list was attached to every author. Under fractional counting, an article with k individual authors assigned to a country allocates 1/k to each author's country. Across the 24 specialties, the within-specialty Kendall $\tau$ of the ranks of the 15 major countries had a median of 0.959 (range 0.886 to 1.000) for first versus last author and 0.971 (range 0.905 to 1.000) for first author versus fractional counting.

| Country | First author, % | Last author, % | Fractional counting over authors with an assigned country, % | Last versus first, relative difference, % | Fractional versus first, relative difference, % |
|---|---|---|---|---|---|
| United States | 37.79 | 38.33 | 38.16 | 1.4 | 1.0 |
| United Kingdom | 7.79 | 8.17 | 7.71 | 4.9 | −1.0 |
| Germany | 5.47 | 5.46 | 5.42 | −0.1 | −1.0 |
| Japan | 3.37 | 3.28 | 3.42 | −2.4 | 1.7 |
| France | 4.32 | 4.46 | 4.33 | 3.1 | 0.1 |
| Netherlands | 4.29 | 4.30 | 4.05 | 0.2 | −5.6 |
| Italy | 3.03 | 2.88 | 3.04 | −4.9 | 0.6 |
| Canada | 3.74 | 3.77 | 3.68 | 0.6 | −1.8 |
| China | 7.19 | 6.81 | 6.82 | −5.2 | −5.1 |
| Australia | 2.70 | 2.76 | 2.65 | 2.3 | −1.8 |
| South Korea | 2.91 | 2.89 | 2.88 | −0.8 | −1.1 |
| Spain | 1.91 | 1.88 | 1.94 | −1.6 | 1.5 |
| Sweden | 1.76 | 1.86 | 1.81 | 6.2 | 2.8 |
| Switzerland | 1.77 | 1.89 | 1.75 | 7.1 | −1.1 |
| Denmark | 1.80 | 1.83 | 1.79 | 1.7 | −0.6 |

#### Table S24. Rank agreement between periods, shares at a fixed specialty composition, records at the end of the study window, and two further checks (post hoc)

**Post hoc analysis** (not in the pre-specified analysis plan; Supplementary Text S3, Section 6). Shares in (A) and (B) are those of the main analysis for the 24 specialties pooled; notes for (C) to (G) are given under each panel heading.

**(A) Pooled SFJ share and rank among the 15 major countries by 5-year period.**

| Country | 1996–2000, % (rank) | 2001–2005, % (rank) | 2006–2010, % (rank) | 2011–2015, % (rank) | 2016–2020, % (rank) | 2021–2025, % (rank) |
|---|---|---|---|---|---|---|
| United States | 39.2 (1) | 37.4 (1) | 37.6 (1) | 38.0 (1) | 38.9 (1) | 37.7 (1) |
| United Kingdom | 10.2 (2) | 9.1 (2) | 8.6 (2) | 8.3 (2) | 8.0 (2) | 7.2 (3) |
| Germany | 6.4 (4) | 7.4 (3) | 7.0 (3) | 6.0 (3) | 5.6 (3) | 5.2 (4) |
| Japan | 7.4 (3) | 6.6 (4) | 4.7 (5) | 4.0 (6) | 3.5 (8) | 3.1 (8) |
| France | 4.7 (6) | 4.5 (6) | 4.4 (7) | 4.5 (5) | 4.4 (6) | 4.1 (5) |
| Netherlands | 3.9 (7) | 4.2 (7) | 4.8 (4) | 4.9 (4) | 4.5 (5) | 4.0 (6) |
| Italy | 4.8 (5) | 4.8 (5) | 4.5 (6) | 3.9 (8) | 3.0 (9) | 3.0 (9) |
| Canada | 3.9 (8) | 3.7 (8) | 3.9 (8) | 4.0 (7) | 4.0 (7) | 3.6 (7) |
| China | 0.1 (15) | 0.3 (15) | 1.4 (14) | 2.9 (9) | 5.1 (4) | 9.7 (2) |
| Australia | 1.9 (10) | 2.3 (9) | 2.5 (9) | 2.8 (11) | 2.8 (11) | 2.5 (11) |
| South Korea | 0.6 (14) | 1.1 (14) | 2.0 (10) | 2.8 (10) | 3.0 (10) | 2.7 (10) |
| Spain | 1.9 (11) | 2.0 (10) | 2.0 (11) | 2.1 (12) | 1.8 (13) | 1.9 (12) |
| Sweden | 2.3 (9) | 2.0 (11) | 1.9 (12) | 1.8 (13) | 1.9 (12) | 1.7 (15) |
| Switzerland | 1.4 (12) | 1.6 (12) | 1.7 (13) | 1.7 (14) | 1.8 (14) | 1.8 (14) |
| Denmark | 1.1 (13) | 1.1 (13) | 1.2 (15) | 1.5 (15) | 1.7 (15) | 1.8 (13) |

**(B) Rank correlation of the pooled shares of the 15 major countries between periods.**

| Period 1 | Period 2 | Adjacent | Spearman $\rho$ | Kendall $\tau$ |
|---|---|---|---|---|
| 1996–2000 | 2001–2005 | yes | 0.986 | 0.943 |
| 1996–2000 | 2006–2010 | no | 0.914 | 0.790 |
| 1996–2000 | 2011–2015 | no | 0.807 | 0.619 |
| 1996–2000 | 2016–2020 | no | 0.632 | 0.524 |
| 1996–2000 | 2021–2025 | no | 0.514 | 0.429 |
| 2001–2005 | 2006–2010 | yes | 0.936 | 0.848 |
| 2001–2005 | 2011–2015 | no | 0.829 | 0.676 |
| 2001–2005 | 2016–2020 | no | 0.650 | 0.543 |
| 2001–2005 | 2021–2025 | no | 0.554 | 0.486 |
| 2006–2010 | 2011–2015 | yes | 0.925 | 0.829 |
| 2006–2010 | 2016–2020 | no | 0.768 | 0.695 |
| 2006–2010 | 2021–2025 | no | 0.657 | 0.600 |
| 2011–2015 | 2016–2020 | yes | 0.939 | 0.867 |
| 2011–2015 | 2021–2025 | no | 0.879 | 0.771 |
| 2016–2020 | 2021–2025 | yes | 0.961 | 0.867 |

**(C) Pooled shares with the specialty composition fixed at 1996–2000.** The share of a country in each specialty in 2021–2025 is weighted by the proportion of the basket total that the specialty had in 1996–2000.

| Country | Share 1996–2000, % | Share 2021–2025, % | Relative change, % | Share 2021–2025 at the 1996–2000 specialty composition, % | Relative change at the 1996–2000 composition, % |
|---|---|---|---|---|---|
| United States | 39.21 | 37.69 | −4 | 37.49 | −4 |
| United Kingdom | 10.19 | 7.18 | −30 | 7.96 | −22 |
| Germany | 6.35 | 5.23 | −18 | 5.25 | −17 |
| Japan | 7.44 | 3.07 | −59 | 2.74 | −63 |
| France | 4.73 | 4.09 | −14 | 4.36 | −8 |
| Netherlands | 3.85 | 4.02 | 4 | 4.04 | 5 |
| Italy | 4.78 | 2.96 | −38 | 3.10 | −35 |
| Canada | 3.85 | 3.61 | −6 | 3.90 | 1 |
| China | 0.13 | 9.68 | 7480 | 9.32 | 7195 |
| Australia | 1.94 | 2.55 | 31 | 2.75 | 41 |
| South Korea | 0.59 | 2.74 | 361 | 2.40 | 303 |
| Spain | 1.93 | 1.91 | −1 | 2.04 | 6 |
| Sweden | 2.30 | 1.69 | −27 | 1.75 | −24 |
| Switzerland | 1.39 | 1.79 | 29 | 1.59 | 14 |
| Denmark | 1.12 | 1.83 | 64 | 2.03 | 81 |

**(D) Records removed by the issue-year window.** The publication-date query of PubMed also matches the electronic publication date, so the queries for the last years returned articles published online in those years in a journal issue dated 2026, which are outside the study window. The rule was applied to every record with an issue date, whether it was retrieved in one year or in two. In the stored records, 0 of the 613,755 records of the main basket lacked an issue date, and the counted year differed from the issue year in 2 records, neither of which had an abstract. The first two columns count all lineages including the journals used only in sensitivity analyses, and the last two the main basket. The flow of the main basket is 704,386 records returned by the yearly searches, 699,812 after these removals, 613,755 after duplicates were removed, 560,159 with an abstract, and 555,030 assigned to a country.

| Publication-date query year | Records removed, all lineages | Of these, with an abstract | Records removed, main basket | Of these, with an abstract (main analysis set) |
|---|---|---|---|---|
| 2023 | 2 | 1 | 2 | 1 |
| 2024 | 104 | 101 | 104 | 101 |
| 2025 | 4,806 | 3,294 | 4,468 | 3,126 |
| Total | 4,912 | 3,396 | 4,574 | 3,228 |

**(E) Records of the main basket by year and MEDLINE citation status at retrieval, 2019–2025.** Records for 2022–2025 were retrieved on October 4, 2026, and most of those for 2019–2021 in April or May 2026 (Section 3.3). Publication types can be supplied by the publisher or assigned at MEDLINE indexing. How far later updates of the records would change their eligibility is not known, and some records will never be indexed for MEDLINE.

| Year | With an abstract, status MEDLINE | With an abstract, other status | Without an abstract, status MEDLINE | Without an abstract, other status |
|---|---|---|---|---|
| 2019 | 15,300 | 774 | 935 | 805 |
| 2020 | 16,113 | 813 | 1,830 | 597 |
| 2021 | 17,238 | 797 | 1,982 | 532 |
| 2022 | 15,353 | 691 | 3,541 | 390 |
| 2023 | 15,447 | 195 | 3,831 | 666 |
| 2024 | 13,960 | 219 | 2,375 | 1,778 |
| 2025 | 13,789 | 539 | 1 | 7,592 |

**(F) Shares with Investigative Ophthalmology & Visual Science added to ophthalmology.** The journal is the official journal of the Association for Research in Vision and Ophthalmology, which was not on the list of candidate societies (Supplementary Text S1, Section 5). It has 1,950 country-assigned articles in 1996–2000 and 2,389 in 2021–2025, counted under the same definitions for the JIF-top basket.

| Scope | Country | Share 1996–2000, main basket, % | Share 2021–2025, main basket, % | Relative change, main basket, % | Share 1996–2000, with the added journal, % | Share 2021–2025, with the added journal, % | Relative change, with the added journal, % |
|---|---|---|---|---|---|---|---|
| Ophthalmology | Japan | 3.56 | 2.21 | −37.9 | 7.34 | 3.82 | −48.0 |
| Ophthalmology | China | 0.36 | 10.69 | 2906 | 0.16 | 20.96 | 12604 |
| Ophthalmology | United States | 42.92 | 23.64 | −44.9 | 50.73 | 26.29 | −48.2 |
| Ophthalmology | United Kingdom | 23.00 | 22.12 | −3.8 | 14.76 | 12.24 | −17.1 |
| Ophthalmology | Germany | 3.38 | 1.72 | −49.2 | 3.79 | 2.73 | −28.0 |
| 24 specialties pooled | Japan | 7.44 | 3.07 | −58.7 | 7.50 | 3.13 | −58.2 |
| 24 specialties pooled | China | 0.13 | 9.68 | 7480 | 0.13 | 10.28 | 8117 |
| 24 specialties pooled | United States | 39.21 | 37.69 | −3.9 | 39.58 | 37.42 | −5.5 |
| 24 specialties pooled | United Kingdom | 10.19 | 7.18 | −29.6 | 10.14 | 7.08 | −30.2 |
| 24 specialties pooled | Germany | 6.35 | 5.23 | −17.7 | 6.31 | 5.18 | −17.9 |

**(G) Japan's pooled share under the least favorable allocation of the articles without an assigned country.** None of the articles without an assigned country in 1996–2000 and all of those in 2021–2025 are taken to be Japanese. The relative change is −46.1% under this allocation and −58.7% in the main analysis. This is a limit conditional on the assigned records, the basket, and the definition of an original article, and it is not a confidence interval.

| Quantity | 1996–2000 | 2021–2025 |
|---|---|---|
| Articles with an abstract | 94,656 | 78,228 |
| Assigned to a country | 93,974 | 77,493 |
| Not assigned | 682 | 735 |
| Assigned to Japan | 6,991 | 2,379 |
| Share of Japan, main analysis, % | 7.44 | 3.07 |
| Share of Japan, least favorable allocation, % | 7.39 | 3.98 |

#### Table S25. Citation level by clinical specialty in the basket, articles of 1996–2021 (post hoc)

**Post hoc analysis** (not in the pre-specified analysis plan; Supplementary Text S3, Section 6). Descriptive tabulation illustrating the variation in citation rates across clinical specialties noted in the Introduction. Articles are the 499,966 original articles of the main analysis published in 1996–2021 (the citation-comparison set of Section 3.7). Citation counts and annual citation rates are from NIH iCite (retrieved October 4, 2026), which counts citations from PubMed-indexed literature. Specialties are ordered by mean citations per article per year, ranging from 2.3 (Emergency medicine) to 10.3 (Medical oncology), a 4.4-fold ratio; these values describe specialty citation environments and are not used in computing the SFJ share.

| Specialty | Articles, 1996–2021 | Citations per article per year, mean | Citations per article per year, median | Citations per article, mean |
| --- | --- | --- | --- | --- |
| Medical oncology | 17,056 | 10.3 | 5.4 | 152 |
| Cardiology | 28,910 | 8.9 | 5.3 | 145 |
| Neurology | 22,623 | 7.2 | 4.9 | 113 |
| Gastroenterology & hepatology | 32,737 | 7.1 | 4.0 | 104 |
| Psychiatry | 12,596 | 6.2 | 4.1 | 108 |
| General & GI surgery | 10,780 | 5.8 | 3.4 | 89 |
| Hematology | 31,701 | 5.5 | 3.4 | 94 |
| Allergy, immunology & rheumatology | 26,990 | 5.5 | 3.5 | 81 |
| Respiratory medicine | 26,911 | 5.2 | 3.1 | 84 |
| Diabetes & endocrinology | 35,705 | 4.7 | 3.0 | 76 |
| Infectious diseases | 28,056 | 4.5 | 2.7 | 62 |
| Nephrology | 21,727 | 4.4 | 2.7 | 71 |
| Pediatrics | 15,837 | 4.4 | 2.7 | 70 |
| Orthopaedics | 23,223 | 4.2 | 2.8 | 63 |
| Ophthalmology | 10,369 | 4.1 | 2.4 | 62 |
| Nuclear medicine | 11,382 | 3.8 | 2.3 | 53 |
| Diagnostic radiology | 27,606 | 3.7 | 2.3 | 54 |
| Dermatology | 16,588 | 3.5 | 2.4 | 54 |
| Anesthesiology | 10,684 | 3.4 | 2.0 | 55 |
| Radiation oncology | 18,250 | 3.3 | 2.2 | 52 |
| Urology | 19,588 | 3.3 | 1.9 | 53 |
| Obstetrics & gynecology | 22,044 | 3.1 | 1.9 | 51 |
| Neurosurgery | 22,997 | 3.0 | 2.0 | 44 |
| Emergency medicine | 5,606 | 2.3 | 1.4 | 35 |
| All 24 specialties | 499,966 | 5.1 | 2.9 | 79 |

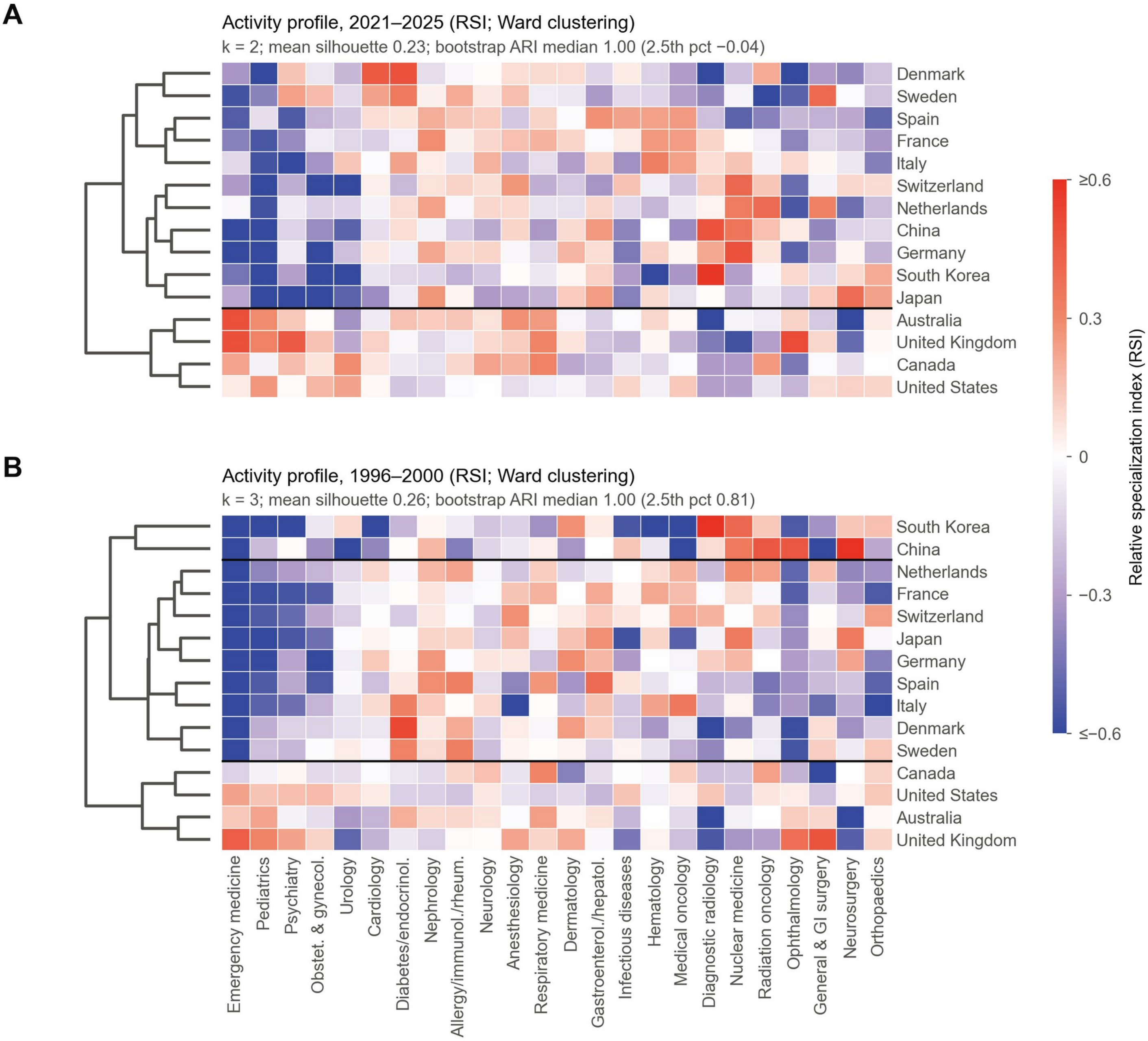


**Fig. S1. Activity profiles of the 15 major countries with Ward clustering.** The relative specialization index is $RSI = (AI - 1)/(AI + 1)$, where the activity index AI is a country's share of a specialty divided by its share of all 24 specialties. Panels show 2021–2025 (A) and 1996–2000 (B). Red indicates relative specialization and indigo relative under-representation. The dendrograms show Ward linkage on the RSI profiles, and horizontal black lines separate the clusters. The number of clusters was chosen by the mean silhouette width ($k = 2$ in 2021–2025 and $k = 3$ in 1996–2000, with mean silhouette 0.23 and 0.26). Cluster stability was assessed by an article-level Poisson bootstrap ($B = 2,000$), with a median adjusted Rand index of 1.00 (95% interval −0.04 to 1.00) in 2021–2025 and 1.00 (0.81 to 1.00) in 1996–2000. Columns follow a Ward clustering of the specialties on the 2021–2025 RSI.

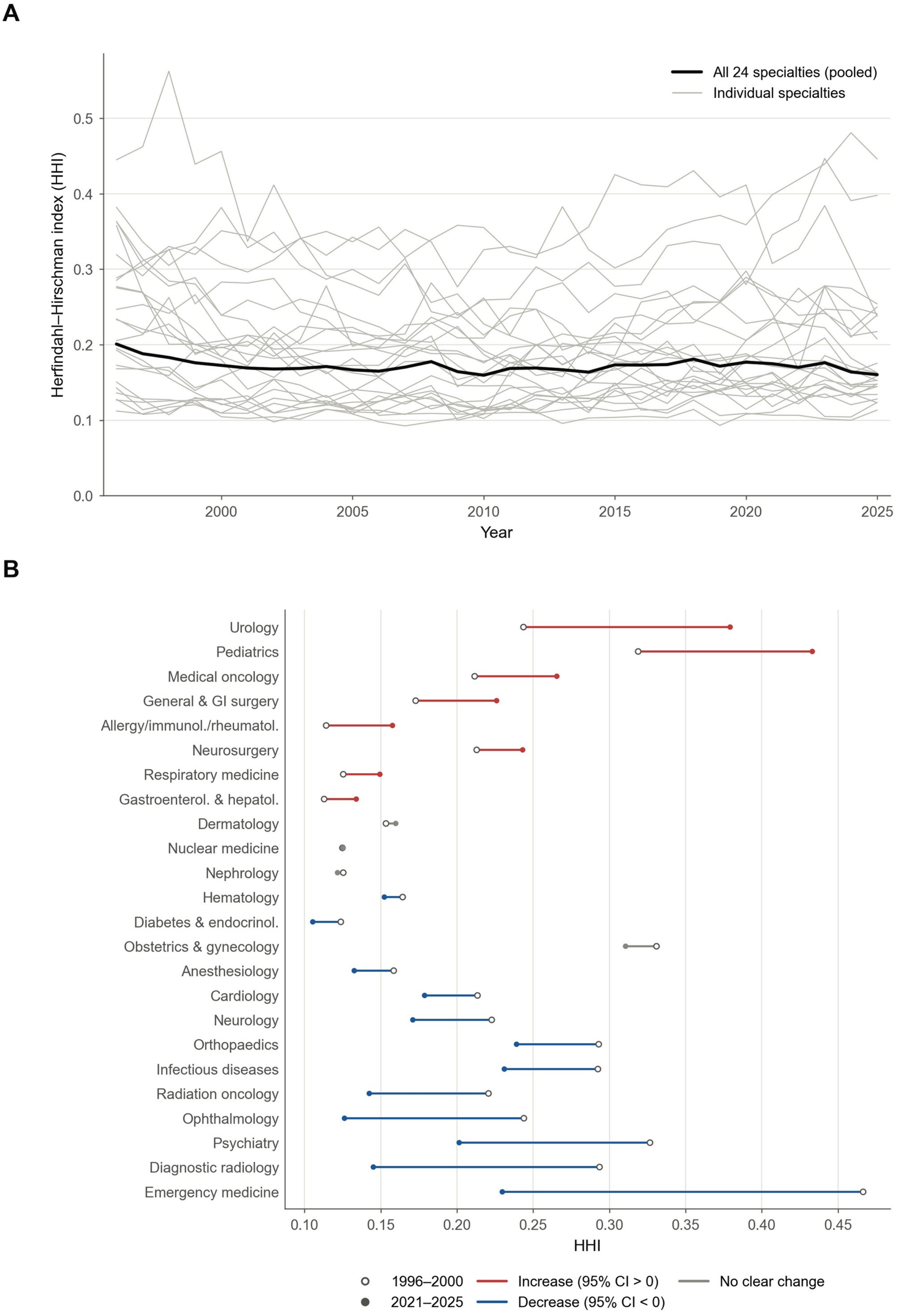

A
Herfindahl–Hirschman index (HHI)
0.5
0.4
0.3
0.2
0.1
0.0
2000
2005
2010
2015
2020
2025
Year
All 24 specialties (pooled)
Individual specialties
B
Urology
Pediatrics
Medical oncology
General & GI surgery
Allergy/immunol./rheumatol.
Neurosurgery
Respiratory medicine
Gastroenterol. & hepatol.
Dermatology
Nuclear medicine
Nephrology
Hematology
Diabetes & endocrinol.
Obstetrics & gynecology
Anesthesiology
Cardiology
Neurology
Orthopaedics
Infectious diseases
Radiation oncology
Ophthalmology
Psychiatry
Diagnostic radiology
Emergency medicine
0.10
0.15
0.20
0.25
0.30
0.35
0.40
0.45
HHI
1996–2000
2021–2025
Increase (95% CI > 0)
Decrease (95% CI < 0)
No clear change

**Fig. S2. Country concentration of the articles in the basket.** (A) Annual Herfindahl-Hirschman index (HHI, the sum of squared country shares) for each specialty (gray) and for the 24 specialties pooled (black). (B) HHI in 1996–2000 (open circles) and 2021–2025 (filled circles) by specialty. Red marks an increase, blue a decrease, and gray no clear change by the 95% bootstrap interval of the difference ($B = 2,000$).

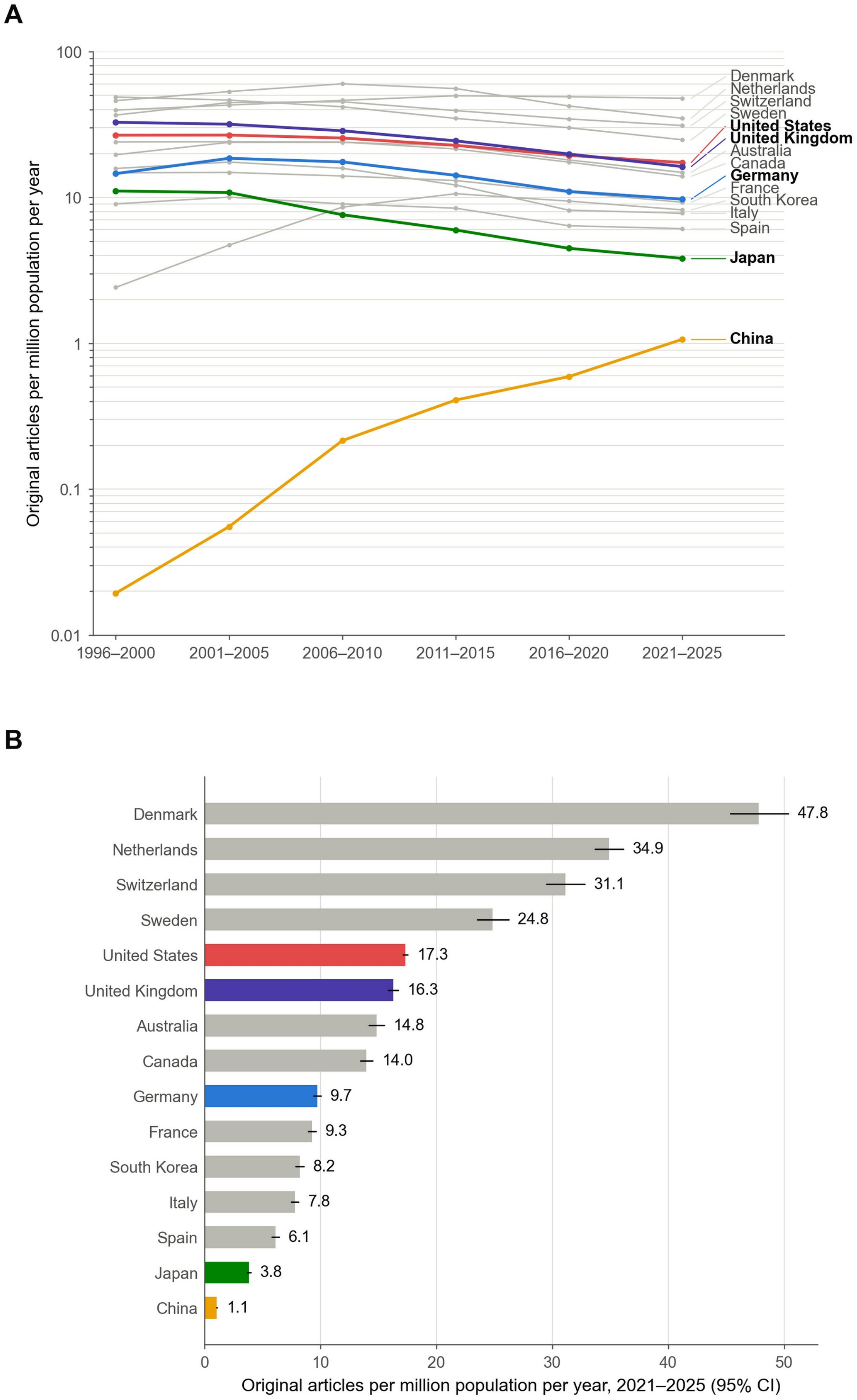

A
Original articles per million population per year
100
10
1
0.1
0.01
1996–2000
2001–2005
2006–2010
2011–2015
2016–2020
2021–2025
Denmark
Netherlands
Switzerland
Sweden
United States
United Kingdom
Australia
Canada
Germany
France
South Korea
Italy
Spain
Japan
China
B
Denmark 47.8
Netherlands 34.9
Switzerland 31.1
Sweden 24.8
United States 17.3
United Kingdom 16.3
Australia 14.8
Canada 14.0
Germany 9.7
France 9.3
South Korea 8.2
Italy 7.8
Spain 6.1
Japan 3.8
China 1.1
0
10
20
30
40
50
Original articles per million population per year, 2021–2025 (95% CI)

**Fig. S3. Articles in the basket per million population.** (A) Original articles per million population per year in the 24 specialties pooled, by 5-year period, for the 15 major countries (log scale). (B) The same for 2021–2025 with exact Poisson 95% confidence intervals (a post hoc addition). Population is from the World Bank World Development Indicators (SP.POP.TOTL, last updated 2026-07-13).

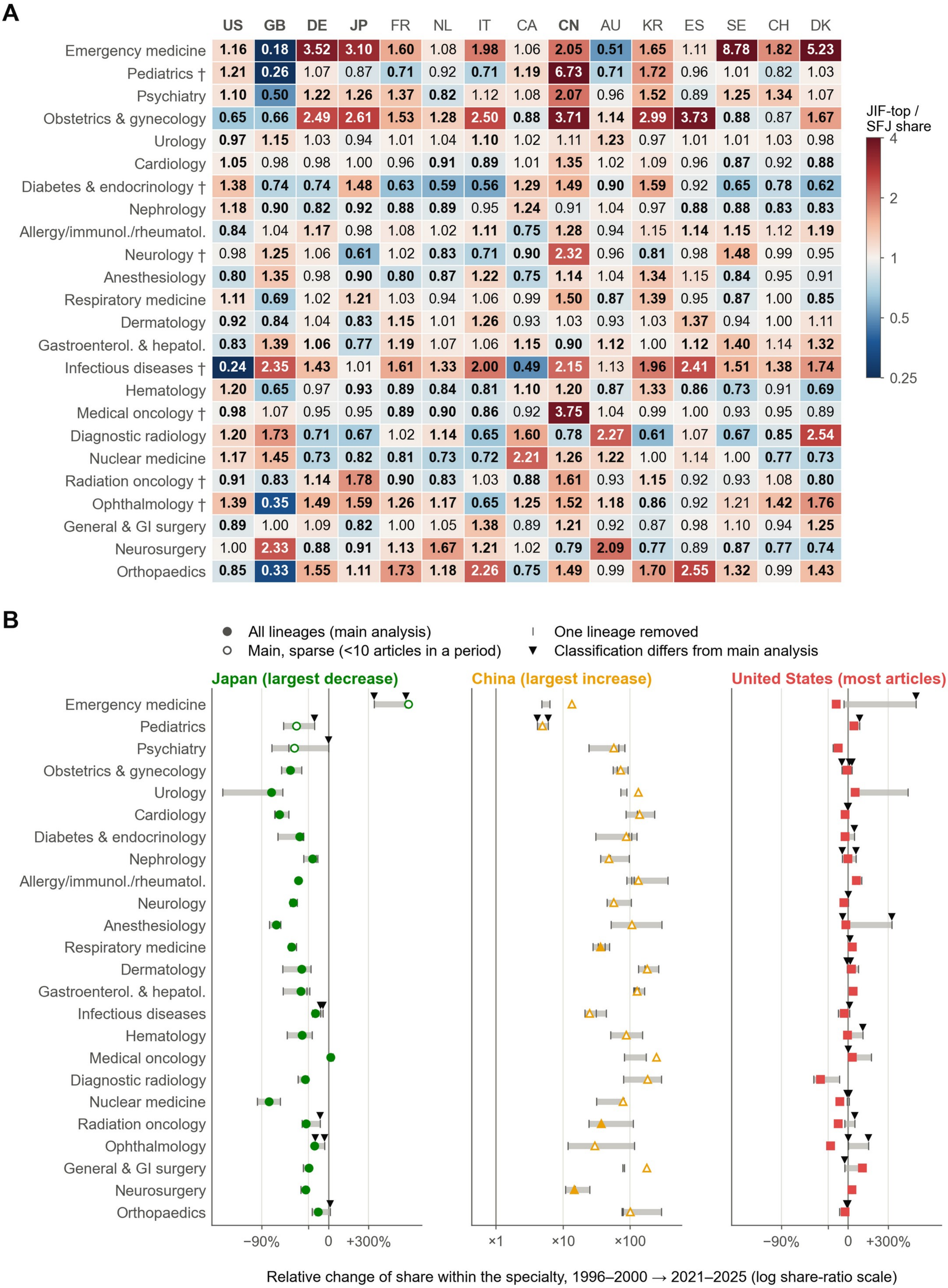

**A**

| | **US** | **GB** | **DE** | **JP** | FR | NL | IT | CA | **CN** | AU | KR | ES | SE | CH | DK |
|---|---|---|---|---|---|---|---|---|---|---|---|---|---|---|---|
| Emergency medicine | **1.16** | **0.18** | **3.52** | **3.10** | **1.60** | 1.08 | **1.98** | 1.06 | **2.05** | **0.51** | **1.65** | 1.11 | **8.78** | **1.82** | **5.23** |
| Pediatrics † | **1.21** | **0.26** | 1.07 | 0.87 | **0.71** | 0.92 | **0.71** | **1.19** | **6.73** | **0.71** | **1.72** | 0.96 | 1.01 | 0.82 | 1.03 |
| Psychiatry | **1.10** | **0.50** | **1.22** | **1.26** | **1.37** | **0.82** | 1.12 | 1.08 | **2.07** | 0.96 | **1.52** | 0.89 | **1.25** | **1.34** | 1.07 |
| Obstetrics & gynecology | **0.65** | **0.66** | **2.49** | **2.61** | **1.53** | **1.28** | **2.50** | **0.88** | **3.71** | **1.14** | **2.99** | **3.73** | **0.88** | 0.87 | **1.67** |
| Urology | **0.97** | **1.15** | 1.03 | 0.94 | 1.01 | 1.04 | **1.10** | 1.02 | 1.11 | **1.23** | 0.97 | 1.01 | 1.01 | 1.03 | 0.98 |
| Cardiology | **1.05** | 0.98 | 0.98 | 1.00 | 0.96 | **0.91** | **0.89** | 1.01 | **1.35** | 1.02 | 1.09 | 0.96 | **0.87** | 0.92 | **0.88** |
| Diabetes & endocrinology † | **1.38** | **0.74** | **0.74** | **1.48** | **0.63** | **0.59** | **0.56** | **1.29** | **1.49** | **0.90** | **1.59** | 0.92 | **0.65** | **0.78** | **0.62** |
| Nephrology | **1.18** | **0.90** | **0.82** | **0.92** | **0.88** | **0.89** | 0.95 | **1.24** | 0.91 | 1.04 | 0.97 | **0.88** | **0.88** | **0.83** | **0.83** |
| Allergy/immunol./rheumatol. | **0.84** | 1.04 | **1.17** | 0.98 | 1.08 | 1.02 | **1.11** | **0.75** | **1.28** | 0.94 | 1.15 | **1.14** | **1.15** | 1.12 | **1.19** |
| Neurology † | 0.98 | **1.25** | 1.06 | **0.61** | 1.02 | **0.83** | **0.71** | **0.90** | **2.32** | 0.96 | **0.81** | 0.98 | **1.48** | 0.99 | 0.95 |
| Anesthesiology | **0.80** | **1.35** | 0.98 | **0.90** | **0.80** | **0.87** | **1.22** | **0.75** | **1.14** | 1.04 | **1.34** | 1.15 | **0.84** | 0.95 | 0.91 |
| Respiratory medicine | **1.11** | **0.69** | 1.02 | **1.21** | 1.03 | 0.94 | 1.06 | 0.99 | **1.50** | **0.87** | **1.39** | 0.95 | **0.87** | 1.00 | **0.85** |
| Dermatology | **0.92** | **0.84** | 1.04 | **0.83** | **1.15** | 1.01 | **1.26** | 0.93 | 1.03 | 0.93 | 1.03 | **1.37** | 0.94 | 1.00 | 1.11 |
| Gastroenterol. & hepatol. | **0.83** | **1.39** | **1.06** | **0.77** | **1.19** | 1.07 | 1.06 | **1.15** | **0.90** | **1.12** | 1.00 | **1.12** | **1.40** | 1.14 | **1.32** |
| Infectious diseases † | **0.24** | **2.35** | **1.43** | 1.01 | **1.61** | **1.33** | **2.00** | **0.49** | **2.15** | 1.13 | **1.96** | **2.41** | **1.51** | **1.38** | **1.74** |
| Hematology | **1.20** | **0.65** | 0.97 | **0.93** | **0.89** | **0.84** | **0.81** | **1.10** | **1.20** | **0.87** | **1.33** | **0.86** | **0.73** | 0.91 | **0.69** |
| Medical oncology † | **0.98** | 1.07 | 0.95 | 0.95 | **0.89** | **0.90** | **0.86** | 0.92 | **3.75** | 1.04 | 0.99 | 1.00 | 0.93 | 0.95 | 0.89 |
| Diagnostic radiology | **1.20** | **1.73** | **0.71** | **0.67** | 1.02 | **1.14** | **0.65** | **1.60** | **0.78** | **2.27** | **0.61** | 1.07 | **0.67** | **0.85** | **2.54** |
| Nuclear medicine | **1.17** | **1.45** | **0.73** | **0.82** | **0.81** | **0.73** | **0.72** | **2.21** | **1.26** | **1.22** | 1.00 | 1.14 | 1.00 | **0.77** | **0.73** |
| Radiation oncology † | **0.91** | **0.83** | **1.14** | **1.78** | **0.90** | **0.83** | 1.03 | **0.88** | **1.61** | 0.93 | **1.15** | 0.92 | 0.93 | 1.08 | **0.80** |
| Ophthalmology † | **1.39** | **0.35** | **1.49** | **1.59** | **1.26** | **1.17** | **0.65** | **1.25** | **1.52** | **1.18** | **0.86** | 0.92 | 1.21 | **1.42** | **1.76** |
| General & GI surgery | **0.89** | 1.00 | 1.09 | **0.82** | 1.00 | 1.05 | **1.38** | 0.89 | **1.21** | 0.92 | 0.87 | 0.98 | 1.10 | 0.94 | **1.25** |
| Neurosurgery | 1.00 | **2.33** | **0.88** | **0.91** | **1.13** | **1.67** | **1.21** | 1.02 | **0.79** | **2.09** | **0.77** | 0.89 | **0.87** | **0.77** | **0.74** |
| Orthopaedics | **0.85** | **0.33** | **1.55** | **1.11** | **1.73** | **1.18** | **2.26** | **0.75** | **1.49** | 0.99 | **1.70** | **2.55** | **1.32** | 0.99 | **1.43** |



**B**

**Fig. S4. Specialty-level detail for Fig. 3.** (A) Ratio of the share in the JIF-top basket to the share in the SFJ basket, 1996–2025, for the 15 major countries (columns) in the 24 specialties (rows, in the order of Fig. S1). Columns are labeled with two-letter country codes, for example GB for the United Kingdom, DE for Germany, CH for Switzerland, and CN for China. Colors encode the log2 ratio, capped at −2 and 2 (ratios of 0.25 and 4), with blue for a smaller share in the JIF-top basket and red for a larger share. The printed values are the uncapped ratios. Bold values have a 95% CI that excludes 1 (239 of 360 pairs). A dagger marks specialties whose early JIF-top basket was small (reference only for early shares and relative changes, while the full-period ratio is shown for all). The JIF-top basket holds the five journals with the highest JIF in each specialty that passed fixed exclusion rules (Supplementary Text S5). It includes basic-science, engineering, two-specialty, and national-society journals. Inclusion of a country's national society journal among the JIF-top journals can raise that country's ratio. In radiation oncology, for example, the Japanese Journal of Radiology is among the five journals (ratio for Japan 1.78). (B) Post hoc leave-one-journal-out analysis within each specialty for three countries chosen by rule. They are Japan (largest decrease of the pooled relative change), China (largest increase of the pooled relative change), and the United States (most articles). Symbols show the relative change of the share from 1996–2000 to 2021–2025 with all lineages (open for sparse pairs, with fewer than 10 articles in either period). Ticks show the value with each lineage of the specialty removed, and the gray bar shows their range. Black downward-pointing triangles mark removals of one lineage after which the classification by the Katz 95% CI differed from that with all lineages. Tick labels show percentage changes for Japan and the United States and share ratios for China. In 26 of the 72 pairs of the three countries and the 24 specialties, the classification changed in at least one removal of a single lineage. Of these, 4 were sparse pairs, and 22 were among the 48 non-sparse pairs (Section 4.2). In the 10 specialties with two lineages, removing one lineage leaves a single lineage, and 14 of the 26 pairs were in these specialties. The classification changed for two or more of the three countries in pediatrics, radiation oncology, emergency medicine, infectious diseases, orthopaedics, and ophthalmology. The most influential lineage for each specialty and country is listed in Table S11. Relative changes are drawn on a logarithmic share-ratio scale, with the Haldane-Anscombe correction where a period count is zero (such pairs carry an exploratory classification, Table S11).
